# Universal proteome-scale protein structure alignment with ICARUS2

**DOI:** 10.64898/2026.12.22.776190

**Authors:** Gabriel Cretin, Yasser Mohseni Behbahani, Tatiana Galochkina, Jean-Christophe Gelly

## Abstract

Databases such as the AlphaFold Database and ESM Atlas hold hundreds of millions of protein models, requiring fast structural comparison. Rapid search tools treat chains as rigid and collinear, missing conformational motions, circular permutations and domain swaps, whereas alternatives are task-specific. Here we present ICARUS2, a general method that splits proteins into compact rigid units and assembles them in any order when added bodies exceed chance. Without task-specific options, ICARUS2 matches or significantly outperforms specialized tools. Pairwise alignment takes 20 ms and recovers 85% of residue pairs on swapped domains (+20 percentage points over next best method). On 546,000 Swiss-Prot models, default indexed search reaches 72% sensitivity (+8.4 to +13.4 percentage points over LoL-align and Foldseek) with better calibrated E-values, and general sparse UPGMA tree reranking lifts every tested aligner (+2 to +18 percentage points across five benchmarks), bringing ICARUS2 to 91% on unseen folds (+1.8 to +13.9 percentage points over tree-reranked LoL-align, Foldseek and Reseek). Multiple alignment scales to 100,000 chains in <90 s (>8-fold faster, 21-33-fold less memory than FoldMason), and complex search recalls 99.8% across 239,000 assemblies in 10-fold less memory than Foldseek-Multimer.

## MAIN

Prediction of protein structures has made comparison of three-dimensional (3D) models routine in functional annotation^1–4^. More than 214 million predicted models fill the AlphaFold Protein Structure Database (AFDB)^2^, alongside over 617 million metagenomic structures in the ESM Metagenomic Atlas^3^ and 1.1 billion models in the ESM Atlas^4^. Clustering of these repositories links remote families of proteins that sequence comparison leaves separate^5^. Because folds diverge far more slowly than sequences of amino acids, 3D alignment is the primary approach to detect distant homologs, locate active sites and trace rearrangements of domains. At proteome scale, a search engine must combine remote-homology sensitivity, calibrated E-values, accurate residue alignments and high speed^6,7^.

Most structure aligners assume that homologous proteins superpose as a single rigid body in conserved sequence order. Yet domains reorient during functional cycles including kinase lid closure^8^, allosteric T-to-R transitions^9,10^, chaperonin chamber closure^11,12^, motor powerstrokes^13^ and gating of mechanosensitive channels^14^, as well as upon ligand binding^15^. Evolution also introduces insertions, swaps of domains and circular permutations^16,17^. Rigid tools such as TM-align^18^, US-align^19^ and DALI^20^ fit one coordinate transformation and leave displaced or reordered segments unaligned. Flexible aligners such as FATCAT^21^, KPAX^22^ and flexible US-align permit backbone hinges yet enforce sequence collinearity and inflate scores between unrelated folds. Fast database tools including Foldseek^6^ (with LoL-align^7^) and Reseek^23^ encode local geometry in one-dimensional (1D) alphabets, which requires collinearity and biases E-values^23,24^. Edgar and Sahakyan showed that shared secondary-structure compositions produce heavy, fold-class-dependent score tails that cause Gumbel extreme-value models to underestimate false-positive rates by orders of magnitude^24^. For protein families, FoldMason^25^ scales progressive multiple alignment to hundreds of thousands of structures yet omits reordered segments.

Our initial ICARUS prototype^26^ addressed circular permutations and movements of domains via Protein Peeling^27,28^, which partitions a chain into compact Protein Units (PUs) for independent alignment, but wrapper scripts took seconds to minutes per pair.

Here we present ICARUS2, an open-source Rust suite and web server built on one unified engine (Fig. 1). Five commands support pairwise alignment (icarus align), indexed proteome search (icarus search), database clustering (icarus cluster), consensus multiple structure alignment (icarus msa) and alignment of multimeric complexes (icarus multimer). Aligning a typical pair takes about 20 ms on a single CPU core, compared with seconds to minutes for the first version. We evaluated ICARUS2 on 13 pairwise benchmarks spanning sequential, flexible, circularly permuted and domain-swapped structures, and in searches of up to 546,000 AlphaFold models and 239,000 multimeric assemblies. The web server also provides precomputed all-against-all searches of the Protein Data Bank, Swiss-Prot and 46 reference proteomes, plus cross-database searches of those proteomes against the Protein Data Bank and Swiss-Prot.

**Fig. 1.**
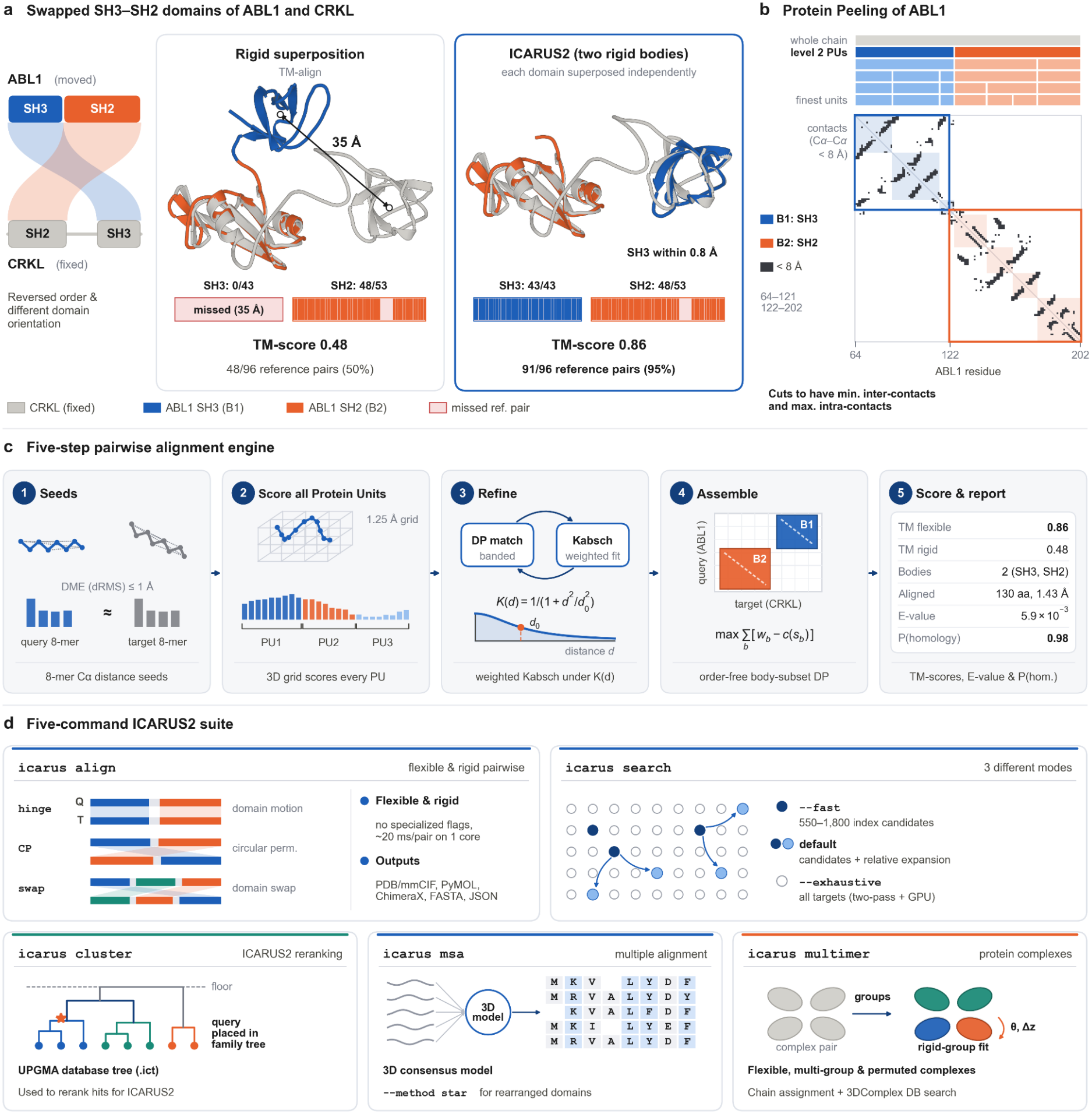
Alignment of protein structures as independent rigid bodies and the five-command ICARUS2 suite. **a**, Swapped SH3 and SH2 domains of human ABL1 and CRKL occur in opposite sequence order (left) and distinct orientations in AlphaFold models. Rigid superposition (TM-align, middle) aligns SH2 (48 of 53 pairs) yet leaves ABL1 SH3 35 Å from its partner (0 of 43 SH3 pairs; 48 of 96 curated pairs overall, 50%). ICARUS2 (right) splits ABL1 into B1 (residues 64-121) and B2 (122-202), places the SH3 centroids 0.8 Å apart and recovers 91 of 96 pairs (95%). Barcodes below mark recovered (blue or orange) and missed (pink) pairs; CRKL (grey) is fixed and TM-scores are normalized by ABL1 length. **b**, Six-level Protein Peeling hierarchy of ABL1 (top) and symmetric Cα contact map (<8 Å, bottom) with finest units shaded, B1 and B2 outlined and cuts minimizing inter-unit relative to intra-unit contacts. **c**, Five steps of the pairwise engine (Online Methods): 8-residue Cα seeds with internal distance matrix error (DME, or dRMS)^30,31^ ≤1 Å, single-pass 1.25-Å grid scoring across all PUs, alternating banded dynamic programming and kernel-weighted Kabsch refinement, and order-free body assembly with empirical chance penalties. The ABL1-CRKL summary reports flexible TM-score 0.86, rigid TM-score 0.48, 130 aligned residues at 1.43 Å root-mean-square deviation (RMSD), *E* = 5.9 × 10^−3^ and *P*(homology) = 0.98. **d**, Five commands built on the engine: icarus align, icarus search, icarus cluster (unweighted pair group method with arithmetic mean (UPGMA) trees for sensitive reranking), icarus msa and icarus multimer.

## Results

### Rigid alignment

ICARUS2 compares each pair of structures in both directions and outputs optimal rigid and multi-body superpositions, TM-scores^29^, a calibrated rigid-superposition E-value and a homology probability (Fig. 1 and Online Methods). Protein Peeling recursively divides each chain into compact PUs that minimize inter-unit contacts and maximize intra-unit contacts (Fig. 1b). Eight-residue Cα distance seeds^30,31^ are scored across all PUs in one pass on a 1.25-Å 3D grid and refined by kernel-weighted Kabsch superposition. Exact dynamic programming then assembles non-overlapping units in any order whenever separate superpositions exceed an empirical per-body chance penalty (Fig. 1c and Online Methods). Single-domain and collinear pairs do not clear that penalty and remain intact as one rigid body.

We evaluated 14 pairwise methods uniformly from their superposed 3D coordinates across four classical sequential and non-trivial benchmarks (Fig. 2a, Extended Data Fig. 1, Supplementary Table 1 and Online Methods). On 135 sequential HOMSTRAD^32^ pairs, ICARUS2 leads all 14 tools at 91.3%. Differences from flexible FATCAT (91.0%), flexible KPAX (90.9%), LoL-align (90.5%), rigid KPAX (90.2%, +1.1 percentage points [pp], Benjamini-Hochberg-adjusted paired sign-flip *q* = 0.057) and rigid FATCAT (89.6%) are not statistically significant. Mean gains over TM-align and US-align (both 90.2%, +1.2 pp, *q* = 0.048), Foldseek (90.0%, +1.3 pp, *q* = 0.048), TM-align -cp (90.0%, +1.4 pp, *q* = 0.028), DALI (87.8%, +3.5 pp, *q* = 0.028) and Reseek (86.5%, +4.9 pp, *q* = 5.2 × 10^−4^) are statistically significant under paired sign-flip permutation tests. On sequential MALIDUP^33^ (241 pairs) and MALISAM^34^ (130 pairs), ICARUS2 recovers 84.2% and 57.7%, matching rigid KPAX (85.9% and 62.0%), LoL-align (85.4% and 57.0%), TM-align and US-align (83.7% and 59.6%) and Foldseek TM-align mode (83.2% and 61.4%). Both values significantly exceed Foldseek (80.6% and 44.9%, +3.6 pp and +12.8 pp; *q* = 0.018 and 0.0015), DALI on MALIDUP (73.0%, +11.2 pp, *q* = 4.2 × 10^−4^) and Reseek (59.3% and 15.1%, +24.9 pp and +42.6 pp, *q* ≤ 4.0 × 10^−15^). On SISYPHUS^35^ (108 pairs), ICARUS2 recovers 79.1% and matches flexible or rigid KPAX (80.0% and 79.0%), flexible FATCAT (76.0%), Foldseek (74.7%) and LoL-align (73.7%, +5.4 pp, paired sign-flip *P* = 0.055, Wilcoxon *P* = 0.22) statistically. It significantly surpasses TM-align -cp (72.7%, +6.4 pp, *q* = 0.020), TM-align and US-align (70.7%, +8.4 pp, *q* = 0.0062), DALI (70.5%, +8.6 pp, *q* = 0.027), rigid FATCAT (69.7%, +9.4 pp, *q* = 0.0071), Foldseek TM-align mode (68.2%, +10.9 pp, *q* = 0.0034) and Reseek (50.5%, +28.6 pp, *q* = 4.2 × 10^−10^). Median single-core CPU runtime is 19.5 ms on RIPC^36^ and 17.0 ms on SISY, running 1.4- to 11-fold faster than TM-align, US-align, LoL-align, KPAX and FATCAT.

**Fig. 2.**
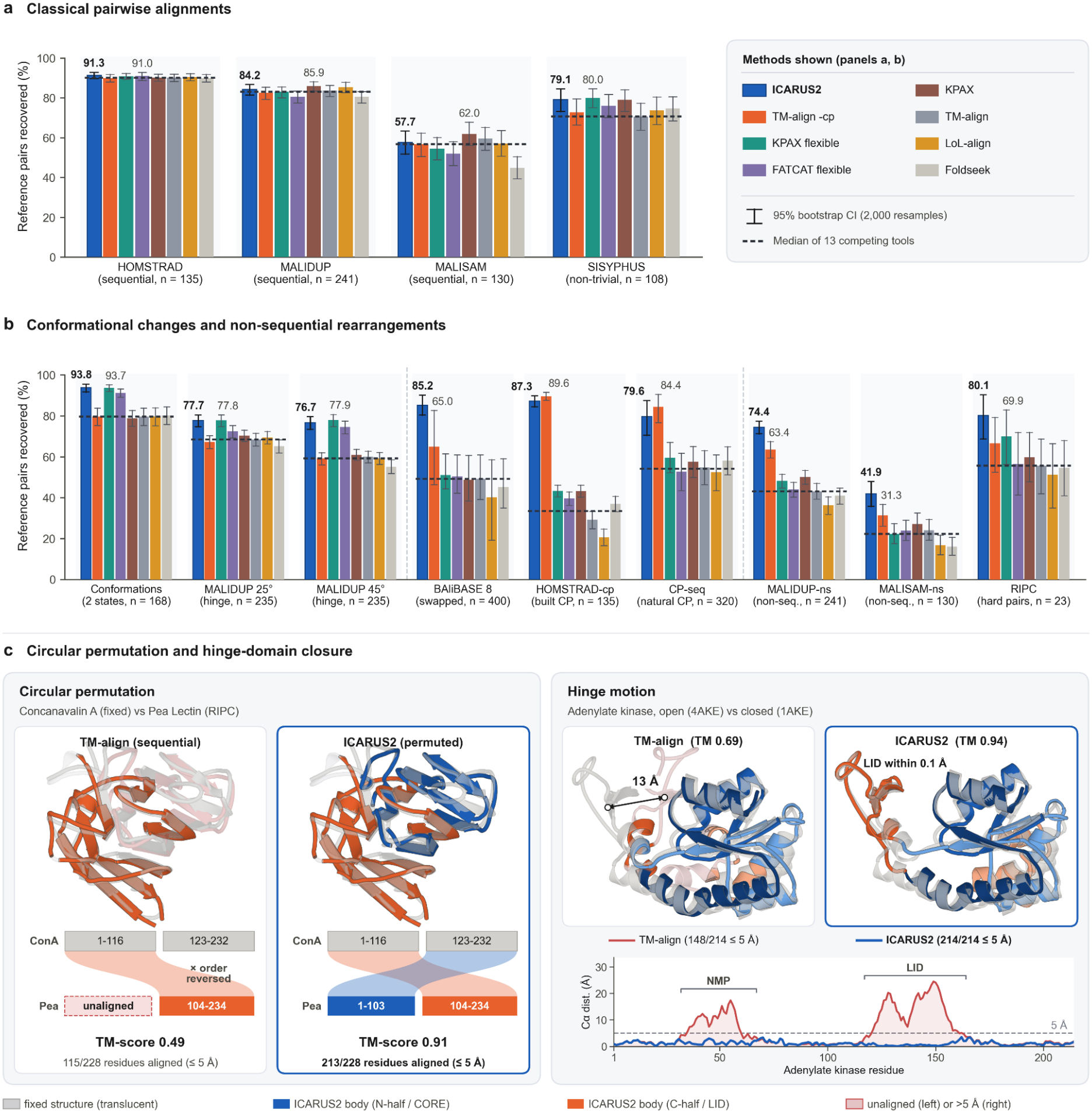
Pairwise alignment accuracy across classical, conformational and non-sequential benchmarks. **a**,**b**, Mean percentage of curated reference residue pairs recovered from 3D superpositions (TM-align -cp superposed from its reported permutation point; Online Methods), plotted as vertical bars with 95% percentile bootstrap confidence intervals (CIs, 2,000 resamples; paired nonparametric tests with Benjamini-Hochberg FDR control in text). ICARUS2 appears first beside TM-align -cp, flexible KPAX, flexible FATCAT, rigid KPAX, TM-align, LoL-align and Foldseek; dashed lines mark the median of all 13 competing tools (all 14 methods appear in Extended Data Fig. 1 and Supplementary Table 1). Four classical sets appear in **a**: sequential HOMSTRAD (*n* = 135 families), MALIDUP (*n* = 241 pairs), MALISAM (*n* = 130) and non-trivial SISYPHUS (*n* = 108). Nine conformational and rearranged sets appear in **b**: two-state conformations (*n* = 168 pairs across 39 proteins), MALIDUP bent by 25° and 45° (*n* = 235 each), domain-swapped BAliBASE reference 8 (*n* = 400 pairs, 5 families), synthetic HOMSTRAD-cp (*n* = 135), natural CP-seq (*n* = 320, 48 families), non-sequential MALIDUP-ns (*n* = 241), MALISAM-ns (*n* = 130) and RIPC (*n* = 23). **c**, Superpositions against fixed targets (grey). Left, concanavalin A and pea lectin (RIPC): rigid TM-align aligns one half (115 of 228 residues ≤5 Å, TM-score 0.49), whereas ICARUS2 aligns both permuted halves (213 of 228, TM-score 0.91). Right, open (4AKE) versus closed (1AKE) adenylate kinase: rigid TM-align (TM-score 0.69, 148 of 214 ≤5 Å, 86.0% sequence identity over 179 aligned pairs) leaves the LID domain 13 Å off, whereas five-body ICARUS2 (TM-score 0.94) places the LID centroid within 0.1 Å and aligns all 214 of 214 residues within 5 Å at 100% sequence identity.

Overall, on classical rigid alignments, ICARUS2 matches or surpasses specialized rigid aligners under one default mode without per-task flags, adding +6.4 to +28.6 pp significantly higher reference recovery on non-trivial SISYPHUS pairs (and +5.4 pp over LoL-align, not statistically significant) at 1.4- to 2.6-fold lower single-core runtime than TM-align, US-align, LoL-align and Foldseek TM-align mode.

### Flexible alignment

Multi-body assembly resolves large conformational movements and non-sequential rearrangements missed by rigid or collinear aligners. On swapped SH3-SH2 domains of human ABL1 and CRKL, ICARUS2 recovers 95% of curated pairs (+45 pp over rigid superposition at 50%; 91 versus 48 of 96 pairs; Fig. 1a). We evaluated nine conformational, hinge and rearrangement benchmarks (Fig. 2b), four held out from selection of parameters. Across 39 two-state conformational proteins (168 pairs) from the Protein Data Bank (PDB)^37^, ICARUS2 recovers 93.8% from 3D superpositions, with no statistically significant difference from flexible KPAX (93.7%). It achieves significantly higher recovery than flexible FATCAT (91.3%, +2.5 pp, *q* = 0.0016), US-align -mm 7 (83.0%, +10.8 pp, *q* = 3.1 × 10^−6^) and all rigid 3D superpositions (70.8-80.3%, +13.5 to +23.0 pp, *q* ≤ 9.7 × 10^−7^; unsuperposed sequence output of LoL-align reaches 94.3%, not significantly different from ICARUS2, Supplementary Table 1). On open versus closed adenylate kinase (4AKE versus 1AKE), five-body ICARUS2 aligns all 214 of 214 residues within 5 Å at 100% sequence identity (TM-score 0.94), whereas rigid TM-align (TM-score 0.69) aligns 179 pairs at 86.0% sequence identity owing to shifted residue pairings across the displaced LID and NMP domains (Fig. 2c). On MALIDUP pairs bent synthetically by 25° and 45° (235 pairs each), ICARUS2 (77.7% and 76.7%) shows no significant difference from flexible KPAX (77.8% and 77.9%), surpasses flexible FATCAT at 25° (72.4%, +5.3 pp, *q* = 1.2 × 10^−5^; tied at 45°, 74.5%) and leads all remaining tools by +7.3 to +42.0 pp (all *q* ≤ 5.0 × 10^−9^). On domain-swapped BAliBASE reference 8^38^ (400 pairs across *n* = 5 families, where the minimum achievable two-sided nonparametric *P*-value is 2/2^5^ = 0.0625), ICARUS2 achieves the highest mean recovery at 85.2% versus TM-align -cp (65.0%, +20.3 pp; higher in 3 of 5 families, exact Wilcoxon *P* = 0.31, sign-flip *P* = 0.25), and exceeds flexible KPAX (51.1%, +34.1 pp), flexible FATCAT (50.4%, +34.8 pp), LoL-align (40.2%, +45.1 pp) and all remaining collinear aligners across all 5 of 5 families (exact *P* = 0.0625). Without any permutation flag, ICARUS2 recovers 87.3% on synthetic HOMSTRAD-cp (135 pairs) and 79.6% on natural CP-seq permutations from CPDB^39^ (320 pairs, 48 families). Both values significantly exceed all 12 collinear tools (+44.0 to +76.6 pp on HOMSTRAD-cp, *q* ≤ 2.3 × 10^−23^, and +20.0 to +36.8 pp on CP-seq, *q* ≤ 1.6 × 10^−5^); against dedicated TM-align -cp, ICARUS2 shows no significant difference on CP-seq (84.4%) and is 2.3 pp lower on HOMSTRAD-cp (89.6%, Wilcoxon *q* = 0.0014). Non-sequential MALIDUP-ns (241 pairs) and MALISAM-ns (130 pairs)^40^ are led by ICARUS2 at 74.4% and 41.9%, significantly surpassing TM-align -cp (63.4% and 31.3%, +11.0 pp and +10.7 pp, *q* = 1.3 × 10^−9^ and 0.0030) and all other methods. On RIPC (23 pairs), ICARUS2 reaches 80.1%, tied statistically with flexible KPAX (69.9%) and higher than the other 12 tools (21.3-66.5%, +13.6 to +58.8 pp; statistically significant against all 12 under exact sign-flip permutation, *q* ≤ 0.038, with TM-align -cp borderline under Wilcoxon at *P* = 0.055; Fig. 2b,c, Extended Data Fig. 1 and Extended Data Fig. 2).

Analogous repeat proteins were evaluated on 1,189 held-out pairs sharing a RepeatsDB^41^ topology across SCOPe^42^ superfamilies, where the benchmark counts only repeat units superposed in sequential order (Online Methods). ICARUS2 recovers 85.3% overall. Across 708 same-fold pairs (89.4%), it matches flexible FATCAT (89.7%) and flexible KPAX (89.3%) statistically and achieves a statistically significant lead over flexible FATCAT (*P* = 8.0 × 10^−4^) and flexible KPAX (*P* = 0.045, structure-clustered bootstrap) on TIM barrels (matched statistically with TM-align -cp, TM-align, US-align and DALI; Supplementary Fig. 1 and Supplementary Table 2). The 481 cross-fold pairs consist mainly of symmetric β-propellers with unequal blade counts; order-independent assembly superposes blades out of sequence order in 88 pairs (versus ≤18 for sequential tools) and therefore scores 79.2% under sequential rules (11.6 pp below flexible FATCAT at 90.8%, *q* = 3.2 × 10^−24^). Across five held-out cryo-electron microscopy and X-ray pairs of very large single-chain proteins (1,498-4,534 residues) on one CPU core (Extended Data Fig. 3 and Supplementary Table 3), ICARUS2 finished in 13.9 s total (1.3-6.0 s each) and 32-173 MB of memory (RAM). Multi-body fits raised shorter-chain TM-scores over rigid fits via genuine sequential domain motions on PRP8 (0.883 to 0.974, +0.091, 76° RNaseH swing, 1.7 s) and Piezo2 versus Piezo1 (0.667 to 0.810, +0.143, 33° cap tilt, connected longer-chain TM-score 0.656 versus 0.560 rigid, 1.3 s), and via a three-body non-sequential HEAT-solenoid placement on the remote PIKK kinases DNA-PKcs versus ATM (0.482 to 0.610, +0.127, 2.5 s; ICARUS2’s connectivity diagnostic flags the displaced M-HEAT body as non-sequential with connected longer-chain TM-score 0.365 equal to the rigid fit, whereas collinear US-align -mm 7 attains a sequential three-segment score of 0.607 in 48.9 s). Mouse versus human RNF213 (9,063 combined residues) completed in 6.0 s (TM-score 0.875), whereas DALI aborted above 320 secondary-structure elements, TM-align exceeded 600 s (>125-fold slower overall), FATCAT took 1,003 s (72-fold slower, 2.29 GB RAM) and US-align -mm 7 took 376 s (27-fold slower).

Across all nine conformational and rearrangement benchmarks, ICARUS2 averages 77.4% reference-pair recovery under one default setting. It outpaces flexible KPAX (60.4%, +17.0 pp), flexible FATCAT (56.2%, +21.2 pp), TM-align -cp (67.4%, +10.0 pp) and LoL-align (47.3%, +30.1 pp), and aligns giant single-chain proteins up to 4,500 residues 27- to >125-fold faster than competing aligners.

### Standard database search

We evaluated standard database search across three distinct query-target regimes: domain-versus-domain, chain-versus-chain and mixed domain-or-chain queries against full-length proteomes (Online Methods). For domain-versus-domain searches, we tested three independent domain sets: PDB-test-5k (5,544 PDB domains restricted to folds excluded throughout ICARUS2 development, plus a 300-query subset for slower aligners), AF-dom-test-8k (8,000 held-out AlphaFold domains spanning general Swiss-Prot folds) and post-2025 PDB-2025 (1,877 ECOD^43^ domains released after all methods’ training cutoffs and a 300-query subset). For chain-versus-chain searches, we tested AF-test-2k (2,000 held-out full-length AlphaFold chains across general Swiss-Prot folds, including multi-domain proteins). For proteome-scale searches of mixed domain and full-chain queries against full-length chains, we tested Foldseek’s 200-query AlphaFold pool (100 domains and 100 chains against 99,204 annotated Swiss-Prot chains) and full Swiss-Prot (49 domains and 50 chains against all 546,223 models). Sensitivity is the fraction of homologs ranked before the first false positive, averaged over queries^6,7^.

### Domain-versus-domain search

On PDB-test-5k (4,830 queries), all-pairs ICARUS2 (--exhaustive, 0.844) and indexed icarus search (0.845, aligning only 11.8% of all possible pairs) match raw LoL-align (0.843) and surpass LoL-align probability (0.828, +1.6 pp, cluster *P* = 0.027), Reseek (0.732, +11.1 pp) and Foldseek (0.728, +11.6 pp; all *q* ≤ 1.7 × 10^−13^, cluster *P* ≤ 0.027; Fig. 3a and Extended Data Fig. 4). On the 300-query PDB-test-5k subset (261 queries), ICARUS2 (0.806 default, 0.804 all-pairs) matches LoL-align (0.803) and outperforms DALI across queries (0.767, +3.7 pp all-pairs and +4.0 pp default, *q* = 0.032; tied across fold groups, cluster *P* = 0.13). It also achieves significantly higher sensitivity than rigid KPAX (0.752, +5.2 pp, *q* = 1.0 × 10^−4^), TM-align (0.702, +10.2 pp), Foldseek (0.696, +10.8 pp), Reseek (0.693, +11.1 pp), US-align -mm 7 (0.533, +27.1 pp) and flexible KPAX (0.252, +55.2 pp). ICARUS2 holds a statistically significant lead over all tools on AF-dom-test-8k (0.797 all-pairs, 0.796 default versus 0.776 for LoL-align, +2.1 pp, *q* = 2.4 × 10^−29^, cluster *P* = 2.0 × 10^−4^; Reseek 0.711, +8.5 pp; and Foldseek 0.707, +9.0 pp; unchanged on the 6,189 strictly disjoint domains excluding all unlabelled development overlap at 0.794 default versus 0.775 for LoL-align, +2.0 pp, Supplementary Table 4) and overall on PDB-2025 (0.428 versus 0.415 for LoL-align, +1.3 pp, *q* = 4.9 × 10^−5^, and 0.307 for Foldseek, +12.1 pp; tied on agreed labels at 0.724 versus 0.719, Extended Data Fig. 6 and Supplementary Fig. 2).

**Fig. 3.**
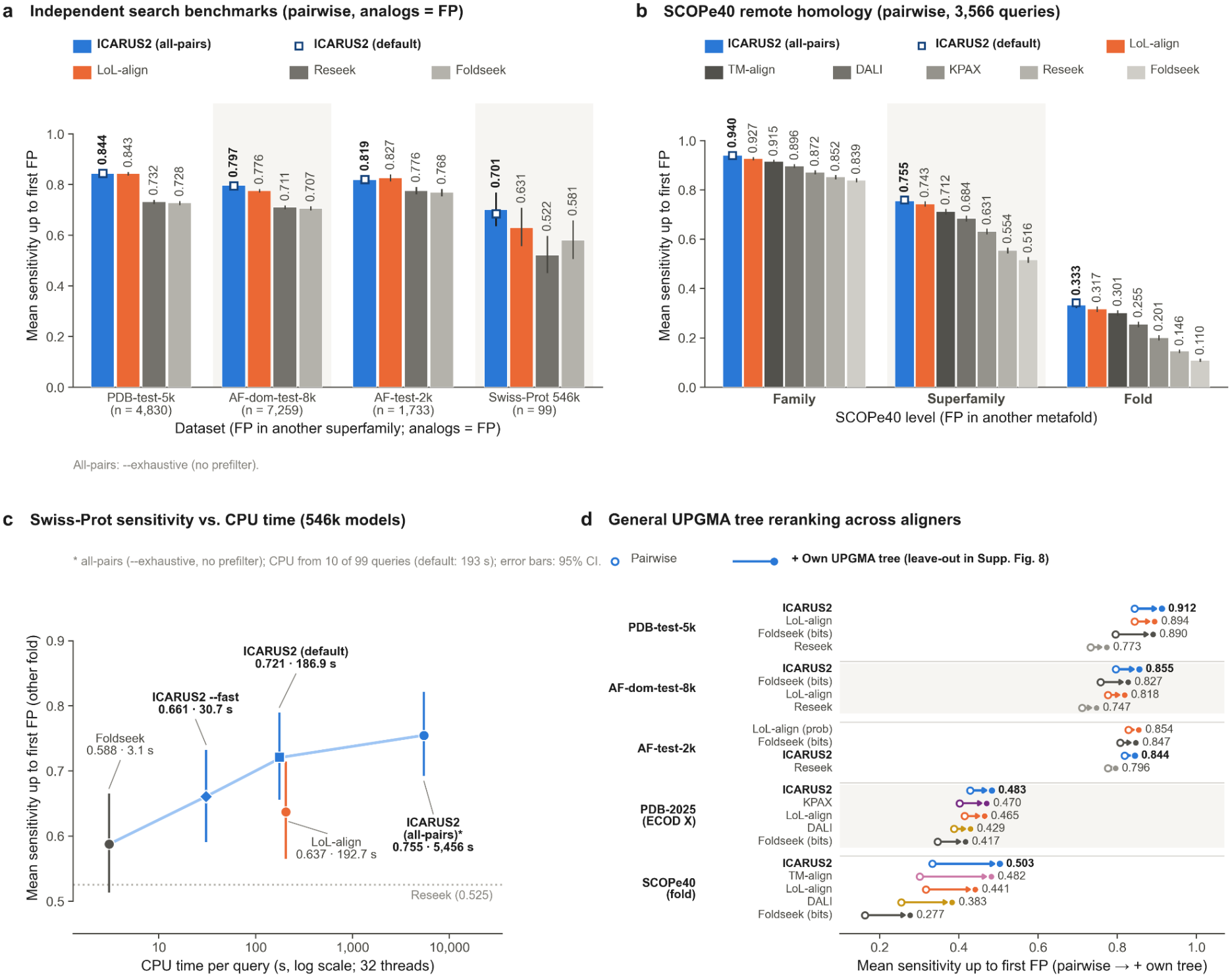
Pairwise remote homology search, proteome-scale speed and general UPGMA tree reranking. Sensitivity is the fraction of true homologs ranked before the first false positive (Online Methods; paired nonparametric tests with Benjamini-Hochberg FDR control in text). **a**, Strictly pairwise mean sensitivity and 95% bootstrap CIs (2,000 resamples) under one uniform false-positive rule (non-homologous same-fold analogs counted as false positives) across the four independent benchmarks: PDB-test-5k (*n* = 4,830 queries, 238 fold groups), AF-dom-test-8k (*n* = 7,259, 497 groups), AF-test-2k (*n* = 1,733, 282 groups) and full Swiss-Prot (*n* = 99 queries against 546,223 models, 99,204 annotated targets), comparing unfiltered ICARUS2 (all-pairs) (--exhaustive), indexed ICARUS2 (default) (open squares), LoL-align, Reseek and Foldseek without database-tree reranking. Residues with predicted local distance difference test (pLDDT) < 70 are masked on AlphaFold sets. **b**, Strictly pairwise mean sensitivity and 95% bootstrap CIs on SCOPe40 (*n* = 3,566 against 11,211 domains; consensus metafold rule) across eight tools (with indexed ICARUS2 (default) shown as open squares). **c**, Swiss-Prot search (*n* = 99 queries against 546,223 models): mean sensitivity (other-fold rule; 95% bootstrap CI) versus mean CPU time per query on 32 threads (Intel Xeon w5-3435X) for pairwise ICARUS2 modes (--fast, default and --exhaustive) alongside LoL-align (192.7 CPU-seconds per query), Foldseek and Reseek (dashed line, 0.525), with the Pareto frontier (--exhaustive timed on *n* = 10 queries). **d**, General UPGMA family-tree reranking across all five all-against-all benchmarks (PDB-test-5k, AF-dom-test-8k, AF-test-2k, PDB-2025 ECOD X-group and SCOPe40 consensus metafold fold level): paired shifts from strictly pairwise scores (open circles) to each aligner’s own UPGMA tree (filled circles) across ICARUS2, LoL-align, Foldseek (bit score), TM-align, DALI, KPAX and Reseek (external held-out queries and full breakdown in Supplementary Fig. 8).

### Chain-versus-chain search

On AF-test-2k, default icarus search (0.821) matches LoL-align (0.827; all-pairs 0.819 is 0.8 pp lower across queries yet tied across fold groups, cluster *P* = 0.11; unchanged on the 1,522 strictly disjoint chains at 0.816 versus 0.822, with null overlap-versus-disjoint retention bias, Mann-Whitney *P* = 0.36 on AF-test-2k and *P* = 0.77 on AF-dom-test-8k, Supplementary Table 4) and significantly exceeds Reseek (0.776, +4.5 pp) and Foldseek (0.768, +5.3 pp; both *q* ≤ 2.6 × 10^−30^, cluster *P* = 2.0 × 10^−5^; Fig. 3a and Extended Data Fig. 5). In mixed queries against Foldseek’s 200-query AlphaFold pool (0.695), ICARUS2 matches raw LoL-align (0.704) and DALI (0.681), surpasses Foldseek (+1.2 pp, *q* = 1.6 × 10^−6^), TM-align (+1.8 pp, *q* = 2.0 × 10^−5^) and Reseek (+5.2 pp, *q* = 2.0 × 10^−17^), and trails KPAX and LoL-align probability by 0.8-1.5 pp (Extended Data Fig. 7).

### Full-proteome search

Across all 546,223 Swiss-Prot models, --fast (median 1,221 candidates) and default icarus search (median 3,309, mean 3,528 candidates) retain 67.1% and 75.4% of true homologs. Default icarus search significantly exceeds sensitivity-tuned Foldseek (-s 9.5 -e inf --max-seqs 4000, median 4,000, mean 3,973 candidates; 65.5% retention, +9.8 pp, *q* = 2.3 × 10^−7^, cluster *P* = 8.2 × 10^−4^), while --fast statistically matches sensitivity-tuned Foldseek (+1.6 pp, *q* = 0.50) at roughly one-third the candidates and significantly exceeds default Foldseek (59.9%, +7.2 pp, *q* = 6.3 × 10^−4^); standalone prefiltering runs in 3.2 s and 1.5 GB RAM versus 5.1 s and 3.0 GB for Foldseek (Extended Data Fig. 8). On 32 threads, Swiss-Prot search reaches 0.661 in 30.7 CPU-seconds (--fast, 3.64 GB RAM) and 0.721 in 187 CPU-seconds (default, 4.08 GB RAM). Default icarus search simultaneously outperforms LoL-align (0.637 in 193 CPU-seconds and 6.50 GB RAM) in sensitivity (+8.4 pp under the other-fold rule, *q* = 1.4 × 10^−5^, cluster *P* = 0.014; +5.5 pp when same-fold analogs count as false positives, 0.686 versus 0.631, *q* = 0.0099), CPU time and memory (37% less RAM), and significantly exceeds Foldseek (0.588 in 3.1 CPU-seconds, +13.4 pp, *q* = 1.2 × 10^−8^) and Reseek (0.525, +19.6 pp, *q* = 3.0 × 10^−13^). Meanwhile, --fast statistically matches LoL-align (+2.4 pp other-fold, *q* = 0.27; +0.9 pp analog-as-false-positive, 0.640 versus 0.631, *q* = 0.94) in 6.3-fold less CPU time and 1.8-fold less RAM while still significantly outperforming Foldseek (+7.3 pp, *q* = 0.0020) and Reseek (+13.5 pp, *q* = 3.5 × 10^−11^), and --exhaustive reaches 0.755 (0.701 analog-as-false-positive) at 29-fold higher CPU cost than default (Fig. 3a,c, Extended Data Fig. 5c, Supplementary Table 4 and Supplementary Note 8).

### Two-pass exhaustive screening

Cuts SCOPe40 CPU time 1.79-fold with ≤0.33 pp sensitivity change (≤0.0033 absolute across all levels; Supplementary Note 8 and Supplementary Fig. 3).

In practical database screening, indexed icarus search recovers 18.2k of 71.1k annotated Swiss-Prot homologs (25.6%) before the first false positive (+4.9k pairs or +6.9 pp over LoL-align at 13.3k, Wilcoxon *P* = 4.8 × 10^−7^, and +7.3k or +10.3 pp over Foldseek at 10.8k), while --fast matches LoL-align (13.2k or 18.6% versus 13.3k or 18.7%, *P* = 0.39) in one-sixth of the CPU time. Across PDB-test-5k, AF-dom-test-8k and AF-test-2k, default indexed search recovers 388k of 577k homolog pairs (67.3%; +84k pairs or +14.6 pp over Foldseek at 304k, and +83k or +14.4 pp over Reseek at 305k). Sharded 3D indexing extends this coordinate-based search to repositories exceeding 116 million structures within 4.4 GB of RAM, making high-sensitivity screening practical across multi-proteome and metagenomic collections without a 1D structural-alphabet prefilter.

### Remote homology and analogy

Raw flexible scores degrade search specificity because extra degrees of freedom inflate matches to unrelated folds: switching KPAX to flexible mode lowers SCOPe40 superfamily sensitivity by 52.0 pp, from 0.631 to 0.111 (a 5.7-fold drop; Supplementary Note 3). ICARUS2 avoids this drop by decoupling flexible superposition from homology log-odds ranking (Online Methods). On SCOPe40 (3,566 queries against 11,211 domains)^7^, under the consensus metafold rule^44^ and merged 4- to 8-bladed β-propellers, cross-fold hits within a shared metafold count as neutral (Online Methods). Pairwise ICARUS2 surpasses every competitor at family, superfamily and fold levels, reaching 0.940, 0.755 and 0.333 versus 0.927, 0.743 and 0.317 for LoL-align (+1.3, +1.2 and +1.6 pp, all *q* ≤ 7.9 × 10^−8^) and 0.839, 0.516 and 0.110 for Foldseek (+10.1, +23.9 and +22.3 pp; all statistically significant; Fig. 3b). Weighting SCOP fold groups equally, so that rare and populous folds contribute identically, keeps pairwise ICARUS2 significantly above Foldseek, Reseek, DALI, TM-align and KPAX at all three levels, with no significant difference from LoL-align (Supplementary Fig. 4 and Supplementary Table 4). Under the strict SCOP fold criterion, which counts any hit outside the query’s own SCOP fold as a false positive, pairwise ICARUS2 (0.923, 0.694 and 0.221) exceeds LoL-align at the family level (0.913, +0.9 pp, *q* = 1.2 × 10^−9^), matches LoL-align statistically at the superfamily (0.694) and fold (0.226) levels (1.0 pp below LoL-align probability at the fold level, 0.231, *q* = 1.4 × 10^−5^) and holds a statistically significant lead over all other tools throughout (Extended Data Fig. 9). On the 250-query SCOP40 sample, pairwise ICARUS2 achieves significantly higher sensitivity than LoL-align at the superfamily level (+3.6 pp; 0.908 versus 0.872, *q* = 3.2 × 10^−5^), matches it at family and fold levels and significantly leads Foldseek, Reseek, DALI and TM-align at all levels (Supplementary Figs. 5 and 6).

For repeatedly queried databases, icarus cluster builds a sparse UPGMA family tree once (80-115 alignments per entry; 5.0 CPU-hours on SCOPe40; 43.3 million alignments on 546,223 Swiss-Prot models) and clustered 5,402,308 viral models of BFVD v3 into 445,078 families (461.0 million alignments) in 11 h on Jean Zay HPC (6,573 core-hours). Reranking hits by the mean of direct and branch similarity defines ICARUS2 (sensitive) and requires only sparse pairwise similarity scores plus a random-pair background floor; it is therefore a general database-level post-processing layer rather than an ICARUS2-exclusive score, exposed directly for any aligner via icarus cluster --from-scores and icarus rerank. Applying the identical UPGMA tree-reranking algorithm to competing aligners across all five all-against-all benchmarks lifts every method substantially (all within-method query lifts *q* ≤ 3.2 × 10^−4^; Fig. 3d, Supplementary Fig. 8 and Supplementary Table 4): on PDB-test-5k, sensitivity rises by +3.4 to +11.2 pp across tools, with ICARUS2 + tree leading at 0.912 versus 0.890-0.894 for two-stage LoL-align + tree (+1.8 to +2.2 pp, *q* ≤ 1.6 × 10^−38^, cluster *P* ≤ 7.0 × 10^−4^), 0.891 for two-stage exhaustive bit-score Foldseek + tree (+2.2 pp across queries, *q* = 9.7 × 10^−63^, tied across fold groups, cluster *P* = 0.24), 0.810-0.832 for default Foldseek + tree (+8.0 to +10.2 pp, cluster *P* = 2.0 × 10^−5^) and 0.773 for Reseek + tree (+13.9 pp, cluster *P* = 2.0 × 10^−5^); on AF-dom-test-8k, all tools gain +3.6 to +9.1 pp, with ICARUS2 + tree leading every competitor across both queries and fold groups at 0.855 (0.859 one-stage) versus 0.827 for exhaustive bit-score Foldseek + tree (+2.8 pp, *q* = 5.1 × 10^−65^, cluster *P* = 0.0030), 0.818 for LoL-align + tree (+3.7 pp, *q* = 9.7 × 10^−118^, cluster *P* = 2.0 × 10^−4^) and 0.748 for Reseek + tree (+10.8 pp); on PDB-2025, all eight competing tools gain +2.9 to +7.4 pp, with ICARUS2 + tree leading at 0.483 ECOD X-group (0.485 one-stage; 0.760-0.769 agreed labels) versus 0.470 and 0.756 for KPAX + tree (+1.3 pp across queries, *P* = 0.0040, cluster tie *P* = 0.14; agreed labels tied, *P* = 0.98), 0.459-0.465 and 0.745-0.749 for LoL-align + tree (+1.9 to +2.4 pp, *q* ≤ 2.0 × 10^−7^, cluster *P* ≤ 0.023), 0.429 for DALI + tree, 0.417 for exhaustive bit-score Foldseek + tree, 0.408 for TM-align + tree, 0.351 for Reseek + tree and 0.273 for US-align -mm 7 + tree; and on full 11,211-domain SCOPe40 (consensus metafolds), fold sensitivity jumps by +7.0 to +18.1 pp across full-graph competitors, with ICARUS2 + tree ranking first at 0.960, 0.842 and 0.503 across family, superfamily and fold levels (group-weighted fold 0.415; strict SCOP fold 0.391), decisively ahead of LoL-align + tree (0.943-0.952, 0.817-0.819 and 0.434-0.441; +6.2 to +7.0 pp at the fold level, *q* ≤ 7.1 × 10^−70^, cluster *P* ≤ 0.0062; weighted fold 0.329-0.346, *q* ≤ 0.0023), DALI + tree (0.925, 0.796 and 0.383; +12.0 pp, cluster *P* = 0.0011) and Foldseek + tree (0.183-0.277 fold), while TM-align + tree (0.956, 0.839 and 0.482; +18.1 pp over pairwise TM-align; weighted fold 0.409) trails across queries (+2.2 pp, *P* = 3.9 × 10^−15^) yet is statistically indistinguishable at the SCOP fold-group cluster (*P* = 0.20) and equal-group weighted fold (*P* = 0.73) levels. On AF-test-2k full-length chains, where pairwise LoL-align slightly exceeds pairwise ICARUS2, tree reranking preserves that ordering: LoL-align (probability) + tree (0.854) surpasses ICARUS2 + tree (0.844) across queries (−1.0 pp, *P* = 1.8 × 10^−4^) while tying across fold groups (cluster *P* = 0.22), and raw LoL-align + tree (0.847) and exhaustive bit-score Foldseek + tree (0.847) tie ICARUS2 + tree at both levels (*P* ≥ 0.14, cluster *P* ≥ 0.75). To test whether tree reranking remains robust when query structures are absent during tree construction, we randomly held out 15%, 15% and 25% of structures within each CATH^45^ fold group of PDB-test-5k, AF-dom-test-8k and AF-test-2k (plus 20% of PDB-2025 and SCOPe40), rebuilt each reduced database tree for every aligner from the remaining structures alone, and searched the excluded structures as novel external queries (726, 1,083, 437, 365 and 689 scored queries, respectively; Online Methods). External UPGMA placement recovers nearly all in-tree gains across every aligner: ICARUS2 + tree retains first place on held-out PDB-test-5k (0.928 versus 0.912-0.914 for LoL-align + tree, +1.4 to +1.5 pp, cluster *P* ≤ 0.014), AF-dom-test-8k (0.860, 0.865 one-stage, versus 0.829 for exhaustive bit-score Foldseek + tree and 0.820 for LoL-align + tree, +3.1 to +4.1 pp, cluster *P* ≤ 5.8 × 10^−4^), PDB-2025 (0.531 versus 0.522 for KPAX + tree, tied at *P* = 0.42, and 0.507-0.512 for LoL-align + tree, +1.9 to +2.4 pp, *P* ≤ 0.044) and SCOPe40 fold level under consensus metafolds (0.473 versus 0.446 for TM-align + tree, weighted fold 0.397 versus 0.391, *P* = 0.65, and 0.421-0.437 for LoL-align + tree; strict SCOP fold 0.351 versus 0.354 for two-stage LoL-align + tree, tied), while matching LoL-align + tree and Foldseek + tree statistically on held-out AF-test-2k (0.832, 0.839 one-stage, versus 0.826-0.836, *P* ≥ 0.11, cluster *P* ≥ 0.50; Supplementary Note 7 and Supplementary Table 11). On full Swiss-Prot (546,223 models), indexed sensitivity is bounded primarily by candidate prefiltering: adding the 546k tree lifts default ICARUS2 by +1.1 pp (0.721 to 0.732; exhaustive 0.755 to 0.772, +1.8 pp), and transferring ICARUS2’s precomputed tree to unsupervised quantile-mapped competitor scores yields comparable +0.3 to +1.6 pp gains (LoL-align 0.637 to 0.640, Foldseek 0.592 to 0.595, Reseek 0.525 to 0.540; ICARUS2 (default) + tree leads all cross-tree competitors by +9.2 to +19.2 pp under the other-fold rule and +6.4 to +16.2 pp under the analog-as-false-positive rule, all cluster *P* ≤ 0.019), confirming that ICARUS2’s proteome-scale advantage arises from 3D coordinate indexing and pairwise homology scoring. In a 48-query Swiss-Prot discovery scan (Supplementary Note 10), human Rh proteins and the Kidd urea transporter (UT-B) ranked all 152 prokaryotic NqrB and RnfD subunits (150 of 152 for RhD) ahead of every outside family despite extreme sequence divergence (3.5-17.2% pairwise sequence identity, median 10%; rigid TM-score 0.52-0.54). Although ECOD^43^ groups these transporters into a single homologous superfamily, sequence- and profile-based databases including InterPro^46^, Pfam clans, Gene3D and SUPERFAMILY annotate no shared entry linking NqrB and RnfD to Rh or urea transporters, and Foldseek retrieved only 3-75 of the 152 subunits.

In practical terms, UPGMA tree reranking substantially expands the total number of true homologs recovered before the first false positive across every structural aligner. Across PDB-test-5k, AF-dom-test-8k and AF-test-2k (576,782 total homologous pairs), own-tree reranking lifts ICARUS2 from 385k (66.7%) to 451k pairs (78.2%; +66k pairs or +11.5 pp), LoL-align from 389k (67.5%) to 437k (75.8%; +48k), exhaustive bit-score Foldseek from 335k (58.1%) to 412k (71.5%; +77k), default Foldseek from 304k (52.7%) to 364k (63.2%; +61k) and Reseek from 305k (52.9%) to 338k (58.6%; +33k), leaving tree-reranked ICARUS2 ahead by +14k pairs (+2.5 pp) over tree-reranked LoL-align and +39k to +87k (+6.8 to +15.1 pp) over tree-reranked Foldseek. On SCOPe40 (3,566 queries; metafold rule), tree reranking lifts family and superfamily recovery from 138k to 158k of 181k pairs (87.5%) for ICARUS2, matching tree-reranked TM-align (159k, 87.7%) and exceeding tree-reranked LoL-align (153k-155k, 84.5-85.9%), DALI (148k, 81.8%) and Foldseek (114k-140k, 62.9-77.2%); at the remote fold level (380k pairs), tree-reranked ICARUS2 recovers 226k matches (59.5%; +60k over pairwise ICARUS2), leading tree-reranked TM-align (211k, 55.4%; +16k or +4.1 pp), LoL-align (200k-202k, 52.7-53.3%; +24k-26k or +6.2-6.8 pp), DALI (168k, 44.1%) and Foldseek (73k-124k, 19.2-32.7%). On Swiss-Prot (71.1k annotated homologous pairs across 99 queries), the pairwise 3D index drives the practical gain: default indexed ICARUS2 recovers 18.2k homologs (25.6%; 24.7k or 34.8% with exhaustive search plus tree) compared with 13.3k (18.7%; 13.8k cross-tree) for LoL-align, 10.8k (15.2%; 10.9k cross-tree) for Foldseek and 9.2k (13.0%; 9.4k cross-tree) for Reseek.

### Statistical significance

Trustworthy statistical significance is essential for automated proteome annotation, where a single E-value cutoff must control false positives without manual curation. We found that the score tail of unrelated pairs depends strongly on their secondary-structure composition rather than on chain length alone. The null model of ICARUS2 therefore predicts bounded log-barrier quantiles and a generalized Pareto tail from both chain lengths and both chains’ helix and strand fractions, which halves out-of-group calibration error relative to length alone (Supplementary Note 4). Homology log-odds then separates homologs from chance secondary-structure matches, and Edgar and Sahakyan^24^ independently reached the same compositional conclusion in a recent study. Across 19.8 million comparisons (200 AlphaFold queries against 99,204 annotated Swiss-Prot models), observed-to-expected false-positive ratios stay near unity across four orders of magnitude, at 0.49, 0.88, 0.73 and 1.04 from *E* ≤ 10 to *E* ≤ 0.01 (Fig. 4a and Supplementary Table 6). At *E* ≤ 1, 85 false positives occur against 96.3 expected, with two short α-helical queries (37 and 54 residues) accounting for 68 of the 85. On the same queries, Foldseek underestimates false positives 18- to 61-fold^24^, whereas Reseek is strongly conservative (0.003 at *E* ≤ 10 and zero below) under its SCOP40 calibration and 1,500-candidate prefilter. On experimental structures, ICARUS2 likewise remains near unity on post-2025 PDB-2025 (1.39 and 0.70 at *E* ≤ 1 and *E* ≤ 10, versus 13.2 and 13.8 for Foldseek and 0.56 and 0.25 for Reseek). It achieves comparable calibration on SCOP40 (1.89 and 1.28, versus 81 and 60 for Foldseek and 0.53 and 0.45 for Reseek).

**Fig. 4.**
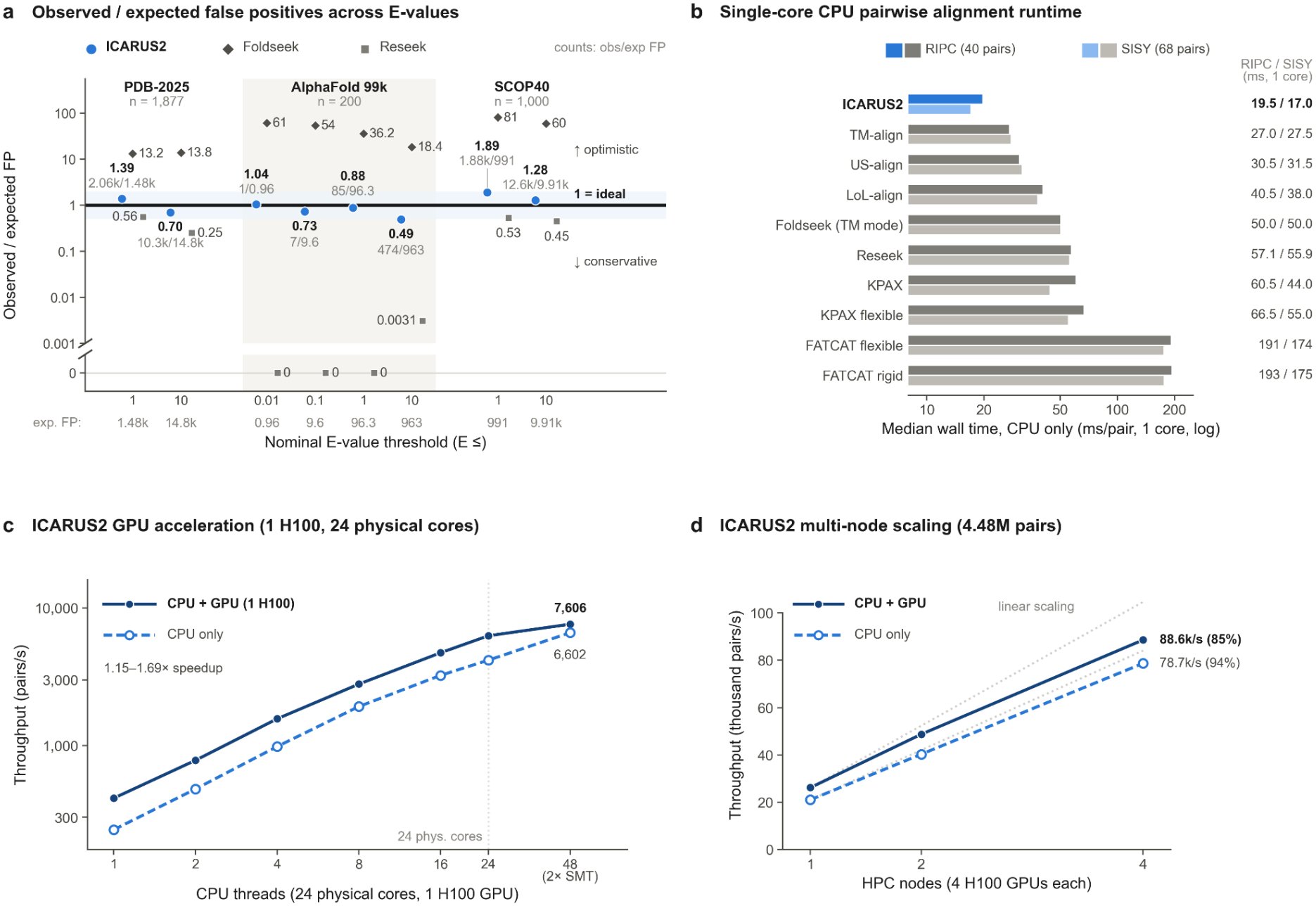
E-value calibration, single-core CPU speed and multi-node GPU scaling. **a**, Ratios of observed to expected false positives at nominal E-value cutoffs (1 matches expectation; shaded band 0.5-2.0) on PDB-2025 (*n* = 1,877 ECOD domains), AlphaFold models (*n* = 200 queries against 99,204 targets, --exhaustive) and SCOP40 (*n* = 1,000 against 11,211; 12 queries <32 residues skipped by Reseek). Labels report ICARUS2 observed/expected counts above total expected false positives (95% query bootstrap CIs in Supplementary Table 6). On AlphaFold 99k at *E* ≤ 10, 195 of 200 ICARUS2 queries (97.5%, including 179 with zero false positives, versus 32 of 200 for Foldseek) incur at most 2× expected false positives; exact Reseek zeros plot on the broken strip below 10^−3^. **b**, Single-core CPU median wall-clock time per pair including start-up and I/O on an Intel Xeon w5-3435X across *n* = 108 pairs (40 RIPC, 68 SISY^36^) for nine aligners including LoL-align. **c**, Throughput (pairs/s) versus threads on a quarter HPC node (24 Intel Xeon Platinum 8468 cores, 48 threads, one NVIDIA H100 GPU; *n* = 56,055 SCOPe40 pairs), peaking at 7,606 pairs/s with GPU versus 6,602 pairs/s on CPUs. **d**, Multi-node scaling of 4.48 million pairs across 1, 2 and 4 HPC nodes (--parts; 96 cores and four H100 GPUs per node), reaching 88,594 pairs/s (50.6 s, 85% efficiency) with GPUs and 78,703 pairs/s (57.0 s, 94% efficiency) on CPUs.

Composition-conditioned E-values thus make a single significance cutoff reliable across both predicted and experimental databases. Pooled empirical false-positive ratios stay near unity (0.49- to 1.89-fold across every benchmark, with 95% bootstrap CIs straddling 1.0 on AlphaFold). At *E* ≤ 10 on AlphaFold, 97.5% of queries (195 of 200) incur at most twice the expected false positives (179 queries with zero false positives, 11 below 0.5×, 5 within 0.5-2× and only 5 exceeding 2×; three short chains under 60 residues generate 395 of the 474 total false positives), compared with 16.0% (32 of 200) for Foldseek, where 84.0% of queries (168 of 200) exceed twofold expectation and pooled false positives are inflated 13- to 81-fold.

### Scaling

In single-core CPU benchmarks across 108 RIPC and SISY pairs, ICARUS2 runs in a median of 19.5 and 17.0 ms wall time, outpacing TM-align and US-align (27-32 ms), LoL-align (40.5 and 38.0 ms), Foldseek TM-align mode (50 ms), KPAX (44-67 ms) and FATCAT (174-193 ms; Fig. 4b). Across 16,680 batched AlphaFold candidate pairs on 32 threads, ICARUS2 likewise runs 1.8-fold faster than LoL-align (27.5 versus 49.4 CPU-ms per pair) and 11- to 40-fold faster than TM-align, KPAX, US-align, DALI and FATCAT (Supplementary Note 8).

An NVIDIA H100 graphics processing unit (GPU) backend accelerates a 24-core CPU high-performance computing (HPC) node 1.15- to 1.69-fold (Fig. 4c), and --parts scales 4.48 million alignments across multiple nodes. On four HPC nodes it scales to 51 s with GPUs and 57 s on CPUs (85% and 94% efficiency; Fig. 4d).

ICARUS2 thus delivers flexible, order-independent 3D alignment 1.4- to 11-fold faster than rigid and flexible competitors on a single CPU core while scaling near-linearly to 88k pairs/s across 4-GPU HPC nodes and 116-million-structure sharded indexes.

### Multiple structure alignment

On held-out test splits of HOMSTRAD (576 families), MALIDUP (114) and MALISAM (63) plus all 106 SISYPHUS families, default icarus msa achieves the highest sum-of-pairs reference recovery of any method (Fig. 5a and Supplementary Table 7). It reaches 93.0% on HOMSTRAD (+3.0 pp over refined FoldMason, 90.0%, *q* = 1.0 × 10^−45^), 90.2% and 72.9% on MALIDUP and MALISAM (+6.0 pp and +11.1 pp over US-align -mm 4, 84.2% and 61.8%, *q* = 5.0 × 10^−11^ and 0.0021) and 82.7% on SISYPHUS (+4.0 pp over mTM-align^47^, 78.7%, *q* = 1.5 × 10^−7^, and +13.5 pp over refined FoldMason, 69.2%, *q* = 6.1 × 10^−13^). Under superposition-free multiple-alignment local distance difference test (MSA-LDDT)^25,48^, ICARUS2 (0.736 and 0.555) matches refined FoldMason (0.734 and 0.549) statistically on HOMSTRAD and MALIDUP. It is significantly higher on MALISAM (0.417 versus 0.405, +0.012, *q* = 0.0016) and 0.026 lower on SISYPHUS (0.453 versus 0.479, *q* = 1.1 × 10^−6^). It is also significantly above US-align -mm 4 and mTM-align on all four sets (+0.030 to +0.105; Fig. 5b). Order-independent --method star recovers 83.3% on HOMSTRAD-cp (significantly exceeding all collinear tools at 14.9-37.4%, +45.9 to +68.4 pp, *q* ≤ 3.1 × 10^−23^) and 84.6% on BAliBASE reference 8 (higher than every collinear tool at 34.2-51.4%, +33.2 to +50.4 pp, across all 5 of 5 families; exact two-sided *P* = 0.0625 due to *n* = 5; Fig. 5c). icarus msa aligns 10,000 structures in 9.8 s (5.0-fold faster than FoldMason, 49.0 s) and 100,000 structures in 32.3-86.9 s and 0.29-0.52 GB RAM versus 278-718 s and 9.5-10.8 GB for pre-clustered FoldMason (Fig. 5d,e). On 15 HOMSTRAD protein kinases, icarus msa accurately aligns both the N- and C-terminal lobes at 86.0% recovery versus 77.3% for FoldMason (+8.7 pp) and 76.4% for US-align -mm 4 (+9.6 pp; Fig. 5f). On circularly permuted bacterial and eukaryotic glutathione synthetases^49^, --method star recovers 96% of permuted-segment pairs missed completely by collinear tools (Fig. 5g).

**Fig. 5.**
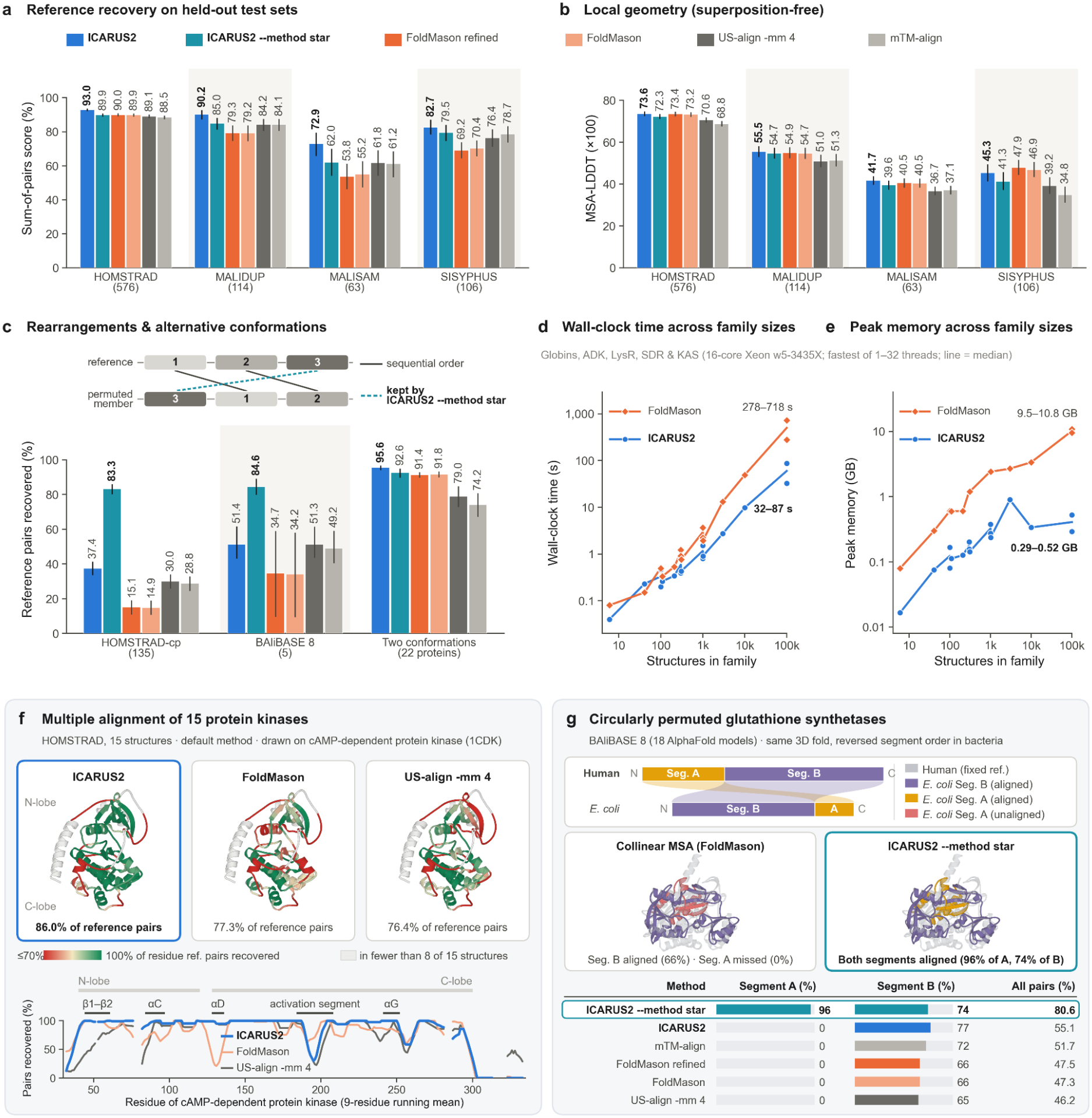
Accuracy and scalability of multiple structural alignment. **a**,**b**, Family-mean reference-pair recovery (sum-of-pairs %, **a**) and superposition-free local distance consistency (MSA-LDDT ×100, **b**; Supplementary Table 7) with 95% bootstrap CIs (2,000 resamples; paired nonparametric tests with Benjamini-Hochberg FDR control in text) across held-out HOMSTRAD (*n* = 576 families, 2,016 structures), MALIDUP (*n* = 114), MALISAM (*n* = 63) and SISYPHUS (*n* = 106, 1,355 structures), comparing default icarus msa, --method star, refined and default FoldMason, US-align -mm 4 and mTM-align. **c**, Mean recovery (95% bootstrap CIs) on rearranged HOMSTRAD-cp (*n* = 135), BAliBASE reference 8 (*n* = 5) and two-state conformations (*n* = 22 proteins, 44 sets). **d**,**e**, Wall-clock time (**d**) and peak RAM (**e**) across five families spanning *n* = 6 to 100,000 structures on a 16-core Intel Xeon w5-3435X, showing individual families as dots and five-family medians as lines (faster of default and pre-clustered FoldMason). **f**, Alignment of 15 HOMSTRAD protein kinases mapped onto cAMP-dependent protein kinase (1CDK, 9-residue running mean of recovered reference pairs from red ≤70% to green 100%, cream at 85%; off-white, <8 structures present). ICARUS2 recovers 86.0% versus 77.3% for FoldMason (+8.7 pp, retaining αC and αD) and 76.4% for US-align -mm 4 (+9.6 pp, retaining β1-β2), while refined FoldMason leads in the activation segment (85.9% versus 77.2%) and MSA-LDDT (0.552 versus 0.538). **g**, Circularly permuted human and *Escherichia coli* glutathione synthetases^49^ (BAliBASE reference 8, *n* = 18 AlphaFold models): top, reversed order of segments A and B; middle, 3D superpositions onto fixed human enzyme (grey) showing collinear FoldMason missing segment A (red, 0%) versus --method star aligning both segments (amber and purple, 96% of A); bottom, segment and overall recovery (80.6% versus 46.2-55.1%).

Overall, icarus msa leads every held-out family benchmark (+3.0 to +19.1 pp over refined FoldMason and +3.8 to +11.8 pp over US-align -mm 4 and mTM-align), resolves non-sequential family rearrangements (+33.2 to +68.4 pp) via --method star, and scales to 100,000 structures 8.3- to 8.6-fold faster than FoldMason in 21- to 33-fold less memory.

### Multimeric complexes alignment

Icarus multimer aligns general multimeric assemblies without prior knowledge of chain correspondence or conformational state, always reporting a whole-complex single-body superposition alongside any automatically detected multi-group subdivision (Online Methods). Evaluated by its whole-complex single-body superposition across 765 Foldseek-Multimer^50^ benchmark pairs (2-12 chains) and 216 heteromers, ICARUS2 reaches complex TM-score ≥ 0.65 on 98.2% and 88.4% of pairs (98.5% of 931 and 89.3% of 244 up to 24 chains), matching US-align^19^ (98.2% and 88.4%, no statistically significant difference). It surpasses Foldseek-Multimer TM-align mode on heteromers (85.6%, +2.8 pp, exact McNemar *P* = 0.031, Benjamini-Hochberg *q* = 0.047; +2.9 pp across all 244 heteromers, *P* = 0.016; tied at 97.8% on 765 pairs) and default Foldseek-Multimer on both sets (96.9% and 84.7%, +1.3 pp and +3.7 pp, McNemar *P* = 0.0020 and 0.0078; Fig. 6e). On a single CPU core, aligning 100 benchmark pairs (2-12 chains) takes 18.3 s, running 54-fold faster than US-align (995 s), 4.9-fold faster than Foldseek-Multimer TM-align mode (90.4 s) and at the same speed as default Foldseek-Multimer (18.0 s). Only 1.3% of ICARUS2 alignments fall more than 0.01 TM-score below US-align, compared with 83.4% for default Foldseek-Multimer. On 32 threads across all 238,965 biological assemblies of 3DComplex V7^51^ (677 queries, 72,373 reference pairs), icarus multimer recalls 99.8% of reference pairs (72,232 pairs, zero missed queries) in 19.7 min and 2.76 GB RAM without pre-clustering, whereas clustered Foldseek-Multimer recalls 98.9% (71,547 pairs, 31.9 min, 27.4 GB RAM, 10-fold more memory) and unclustered Foldseek-Multimer recalls 61.6% (44,616 pairs, 12.2 min), each missing five queries (Fig. 6e). When complexes undergo quaternary conformational changes, icarus multimer automatically detects multi-group motions in 24 of 29 curated conformational and rearranged complex pairs (22 reaching TM-score ≥ 0.92; mean TM-score 0.947 versus 0.851 for rigid US-align, +0.095, Wilcoxon *P* = 1.1 × 10^−5^, 199-fold faster overall at 9.5 s versus 1,889 s) and reports a screw-axis rotation and slide for each rigid group of subunits. Screw parameters agree within 2° on all five literature cases, including haemoglobin (13.0°), chorismate mutase (11.3°) and aspartate transcarbamoylase (10.0° and 10.5 Å on catalytic trimers, 14.6° on regulatory chains versus 10-12°, 11-12 Å and 15°^9,10^; +0.101 TM-score and +73.1 pp residue pairs within 5 Å over US-align, 95-fold faster; Fig. 6a). Multi-group fitting also resolves 16-subunit closure in group II chaperonin^11^ (+0.272 TM-score and +67.8 pp within 5 Å over US-align, 280-fold faster; Foldseek-Multimer maps only 2 of 16 chains) and seven-subunit apical domain motion in GroEL and GroEL-GroES^12^ (+0.105 TM-score and +11.5 pp within 5 Å over US-align, 207-fold faster; Foldseek-Multimer maps 7 of 14 chains; Fig. 6b,c), while permuted chain scoring on hexamers CcmK2^52^ and PduU^53^ raises TM-score by +0.136 (0.682 to 0.818) in 0.01 s (Fig. 6d). Overall, icarus multimer outperforms existing complex aligners in both accuracy and speed: it matches US-align quality 54- to 280-fold faster, recovers +685 to +27,616 more homologous assemblies than Foldseek-Multimer on 3DComplex V7 in 10-fold less RAM, and automatically resolves quaternary domain motions and circular permutations.

**Fig. 6.**
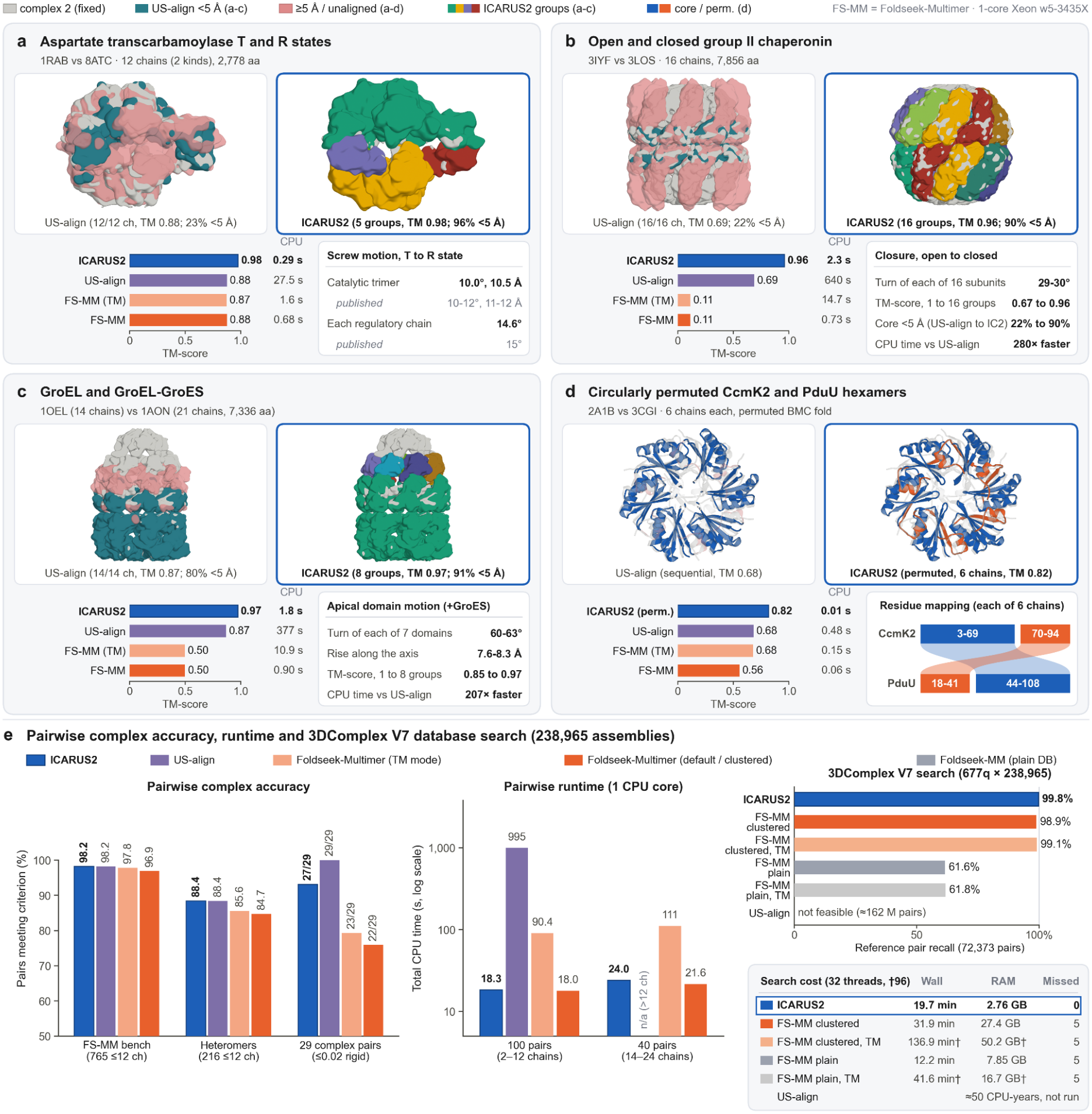
Rigid, multi-group, circularly permuted and database-scale alignment of multimeric protein complexes. Case studies (**a**-**d**) compare rigid US-align (-mm 1, left; aligned residue pairs ≥5 Å in pink) with ICARUS2 (right) on one core; mini bar charts also include Foldseek-Multimer (FS-MM). **a**, Aspartate transcarbamoylase T and R states (1RAB versus 8ATC, 12 chains, 2,778 residues): US-align (12/12 chains, TM-score 0.875, 23.0% of aligned pairs <5 Å, 27.5 s) versus five rigid groups in ICARUS2 (0.977, +0.101 TM-score, 96.0% <5 Å, +73.1 pp, 0.29 s, 95-fold faster; single-body 0.87; FS-MM 0.88 in 0.68 s); catalytic trimers rotate 10.0° and slide 10.5 Å (14.6° on regulatory chains), matching literature^9,10^. **b**, Open and closed group II chaperonin (3IYF versus 3LOS, 16 chains, 7,856 residues^11^): US-align (16/16 chains, TM-score 0.689, 22.1% <5 Å, 640 s) versus 16 groups in ICARUS2 (0.961, +0.272 TM-score, 90.0% <5 Å, +67.8 pp, 2.3 s, 280-fold faster; single-body 0.67; FS-MM maps 2/16 chains at 0.11 in 0.73 s; 29-30° turn). **c**, GroEL and GroEL-GroES (1OEL, 14 chains, versus 1AON, 21 chains, 7,336 residues^12^): US-align (14/14 chains, TM-score 0.869, 79.6% <5 Å, 377 s) versus eight groups in ICARUS2 (0.973, +0.105 TM-score, 91.1% <5 Å, +11.5 pp, 1.8 s, 207-fold faster; single-body 0.85; FS-MM maps 7/14 chains at 0.50 in 0.90 s; apical domains rotate 60-63° and rise 7.6-8.3 Å). **d**, Circularly permuted hexamers CcmK2 (2A1B^52^) and PduU (3CGI^53^, six chains each): sequential US-align (0.682, 86.6% <5 Å, 0.48 s; rigid ICARUS2 0.68, FS-MM 0.56) misses permuted arms (residues 81-94, pink), whereas permuted ICARUS2 (0.818, +0.136 TM-score, 94.3% <5 Å, 0.01 s) aligns 528 pairs at 1.82 Å median Cα distance. **e**, Pairs with TM-score ≥ 0.65 (*n* = 765 Foldseek-Multimer pairs, *n* = 216 heteromers ≤12 chains; *n* = 931 and *n* = 244 up to 24 chains: 98.5% and 89.3% for ICARUS2; *n* = 29 conformational and rearranged complex pairs within 0.02 single-body TM-score, 22 ≥0.92 with rigid groups), single-core CPU time (*n* = 100 and *n* = 40 pairs) and 3DComplex V7 search (*n* = 677 against 238,965 assemblies, 32 threads; † FS-MM TM mode, 96 threads; US-align not run, ≈50 CPU-years).

Across all 28 monomer benchmarks (Extended Data Fig. 10), ICARUS2 ranks first on 15 and within 2 points of the leader on 9 more (24 of 28) under one default configuration. Even on its lowest-ranking test (sequential scoring of unequal-blade β-propellers), it stays within 11.6 pp of the top method, whereas every competing tool drops by at least 20.3 pp in one or more regimes.

### Web server

We deployed an interactive web server running ICARUS2 (version 2.21.0) (https://dsimb.inserm.fr/ICARUS2). It exposes pairwise and batch alignment (up to 20 targets), consensus or star multiple alignment (up to 500 chains) and comparison of complexes across 250,651 PDB biological assemblies. Monomer search spans 49 indexed and tree-clustered databases totaling 7,022,165 structures (full PDB, AFDB v6 Swiss-Prot, BFVD v3 viral structures and 46 reference proteomes). Precomputed all-against-all searches within the PDB, Swiss-Prot and 46 reference proteomes, plus cross-database searches of those proteomes against the PDB and Swiss-Prot, return instantly at default settings. These 140 downloadable archives cover 2.56 million unique query-database searches (>5 billion unique protein pairs; >7 billion stored alignments) alongside all 49 compiled databases, family trees, Protein Units and 48 family multiple-alignment files. Inputs accept PDB, AFDB and ESM Metagenomic Atlas identifiers, uploaded PDB or mmCIF files (with automatic pLDDT masking on predicted models) and free-text queries resolved via RCSB and UniProt. Result pages combine PDBe Mol* 3D superpositions, rigid-group motion interpolation, 2D alignment canvases and PyMOL or ChimeraX exports with mode-specific biological annotations (Supplementary Fig. 7). Search views integrate daily-refreshed RCSB and UniProtKB names and organisms, per-residue query conservation profiles and one-click forwarding of selected hits to multiple or batch alignment. Users can also filter search hits interactively by UniProtKB functional terms (Enzyme Commission activities, Gene Ontology annotations, keywords and protein families) and by NCBI Taxonomy lineages. Pairwise, multiple and complex views report Protein Peeling unit hierarchies, inter-body rotation angles and junction checks, bound ligands, TM-score versus sequence-identity trees, ESPript conservation shading, subunit screw axes and inter-chain interface contact changes. Programmatic access is served via a REST endpoint (/api/v1) and a stateless HTTP Model Context Protocol (MCP) server (https://www.dsimb.inserm.fr/ICARUS2/api/mcp) exposing 12 tools for automated workflows and artificial intelligence (AI) agents (Code availability).

## Discussion

Current state-of-the-art tools for routine protein structure comparison treat protein chains as rigid and collinear, and specialized flexible or permutation modes either enforce conserved sequence order or require manual flags beforehand. Existing methods are also split across separate task-specific tools, with distinct programs required for pairwise alignment, proteome search, clustering, multiple alignment and complex comparison. Yet in homologous proteins, domain movements often co-occur with insertions, domain swaps and circular permutations that are unknown prior to screening. ICARUS2 unifies pairwise alignment, database search, clustering, multiple alignment and multimeric comparison automatically within one default engine. Each placed Protein Unit is penalized by its expected score on unrelated folds, so chains remain a single rigid body when collinear and divide only when independent superpositions improve the fit beyond chance. In database searches, hits are ordered by a learned log-odds of homology instead of raw multi-body coordinate scores, which prevents flexible degrees of freedom from inflating false positives. The 3D index and composition-conditioned rigid null model address two further limits of 1D structural alphabets: rearranged or distant homologs are not discarded during collinear prefiltering, and shared compositions of secondary structure no longer distort E-values.

Because ICARUS2 operates on 3D coordinates instead of a 1D structural alphabet, initial scans across hundreds of millions of models remain slower than Foldseek (Supplementary Note 12). That runtime cost, however, allows ICARUS2 to retain distant and rearranged homologs that 1D prefilters discard. On Swiss-Prot, default icarus search achieves +8.4 pp higher sensitivity than LoL-align (0.721 versus 0.637, *q* = 1.4 × 10^−5^, Supplementary Table 4) while using slightly less CPU time (187 versus 193 CPU-seconds per query) and 37% less memory (4.08 versus 6.50 GB), and outperforms Foldseek by +13.4 pp before any tree reranking. When speed matters most, --fast statistically matches LoL-align (0.661 in 30.7 CPU-seconds) in one-sixth of the CPU time. A precomputed family tree of a database likewise requires 80-115 alignments per entry (∼227 CPU-hours of alignment for all 546,223 Swiss-Prot models, comparable in scale to running Foldseek-prefiltered LoL-align on the same neighbour graph, while Foldseek itself builds an all-against-all neighbour graph even faster). Because UPGMA family-tree reranking operates solely on sparse pairwise similarity scores and a random-pair floor, it represents a general database-level post-processing layer (exposed natively for any structural aligner’s score table through icarus cluster --from-scores and icarus rerank) that substantially improves every tested tool (+2 to +18 pp across all five all-against-all benchmarks, both in-tree and on unseen held-out queries). Even under strictly symmetric tree-versus-tree comparison, combining this layer with ICARUS2’s calibrated pairwise homology score yields the highest sensitivity on four of five all-against-all benchmarks (PDB-test-5k, AF-dom-test-8k, PDB-2025 and SCOPe40, keeping +1.4 to +4.1 pp leads over tree-reranked LoL-align on held-out domain queries while matching tree-reranked TM-align across SCOPe40 fold groups), trailing tree-reranked LoL-align only on full-length AlphaFold chains (AF-test-2k, where pairwise LoL-align also holds a slight edge).

We also chose to run ICARUS2 with the same default parameters on every input, without asking users to select task-specific options beforehand. That choice inevitably costs a lack of a few percent in performance on benchmarks tailored to one specific case. Without a database tree, pairwise ranking ties with LoL-align on group-weighted SCOPe40 and trails KPAX and LoL-align probability by 0.8-1.5 pp on Foldseek’s 200-query AlphaFold pool of candidates. Every method in that AlphaFold test reranks collinear hits preselected by Foldseek, whereas we regularized our homology score across fold-disjoint splits without fold-specific calibration so it generalizes to unfiltered 3D searches across whole proteomes and unseen folds. On cross-fold β-propellers with unequal numbers of blades, order-independent placement is 11.6 pp below flexible FATCAT under sequential-order evaluation because it pairs whichever symmetric blades match closest in 3D, a freedom needed to detect swaps of domains. Likewise, TM-align -cp is 2.3 pp ahead on synthetic circular permutations, the single-cut case it was designed for. ICARUS2 assumes no particular rearrangement; it performs comparably on natural permutations and better on more complex ones. In icarus msa, we kept default consensus templates sequential to avoid conflicting orders of segments and achieve linear scaling to 100,000 chains, while --method star handles rearranged families. Below 60 residues and in bundles of transmembrane helices, sparse tertiary contacts blur convergence and homology^24^. Instead of penalizing local motif matches and missing domains embedded in multi-domain proteins, ICARUS2 retains them and flags borderline E-values. Finally, icarus multimer stores full coordinates on 3DComplex V7 (13.1 versus 3.7 GB for Foldseek-Multimer), a deliberate disk trade-off to avoid pre-clustering, reduce RAM tenfold (2.76 versus 27.4 GB) and reach 99.8% recall. Its one-to-one assignment of whole chains keeps screening of complexes fast and yields well-defined rotation-and-slide (screw) axes for quaternary subunit motions, while inter-chain swaps of domains and complex-level E-values remain future extensions of the same framework.

So far, large-scale surveys of rearrangements have focused on circular permutations^54^. Order-independent alignment with ICARUS2 makes it possible to survey domain swaps, insertions and multimeric complexes systematically. Because large domain movements are often conserved across homologous families^55^, homologs solved in different states can trace conformational cycles. ICARUS2 recovers structural similarity even between strongly divergent conformers, as seen in the adenylate kinase family (Fig. 2c)^56^. Although the AlphaFold Database^2^ and ESM Atlas^4^ store a single predicted model per sequence, distant homologs within the same family often adopt alternative conformations and shed light on the provenance of the proteins previously isolated in the structural space.

## Online Methods

### Overview and implementation

This work describes ICARUS2, written in Rust without external runtime dependencies. The icarus command-line suite provides twelve subcommands (icarus align, pairs, search, createdb, index, prefilter, cluster, rerank, msa, multimer, peel and score) for local PDB or mmCIF files and compiled databases. Seven subcommands (icarus align, search, prefilter, msa, peel, score and createdb) also fetch structures by identifier: the AlphaFold Database entry for a UniProt accession, the ESM Metagenomic Atlas model for an MGnify identifier or the RCSB mmCIF file for a PDB code. Alongside monomer alignment, search and multiple alignment, icarus multimer aligns multimeric complexes by grouping symmetry copies, assigning chains with the Hungarian algorithm, decomposing motions into rigid subunit groups and searching indexed complex databases (see below).

For each structure, the parser reads the sequence of amino acids, Cα coordinates, and backbone N, C and O coordinates for assignment of secondary structure. Secondary structure is assigned by a built-in implementation of the Kabsch and Sander DSSP algorithm^57^ whenever more than 50% of residues have complete backbone N, C and O atoms. Otherwise, it is assigned from five-residue Cα geometry by matching the six non-adjacent pairwise Cα-Cα distances across residues *i* − 2 to *i* + 2 against ideal α-helical and β-strand spans as in TM-align^18^. Every chain is prepared once by computing secondary structure and the hierarchy of Protein Units. For database searches, icarus createdb writes annotations, coordinates and sequences into a compact binary database file (.icdb) tagged with an FNV-1a content checksum linking indices and trees to that exact build for traceability and reproducibility. To save disk space, the 28 internal Cα-Cα distances of each 8-residue seed window are recomputed at load time. When --min-plddt T is supplied, predicted residues with pLDDT below *T* are removed before computing secondary structure and Protein Units, and *T* is saved in the header of the database so AlphaFold queries apply the same filter by default. Because only the moved chain is partitioned into Protein Units, icarus align, icarus pairs and icarus search run in both directions, partitioning and moving each chain in turn onto its fixed partner. Each reported alignment (flexible, rigid and connected) comes from the higher-scoring direction. Complete pseudocode, constants, derivations and a compact summary table of mathematical symbols appear in Supplementary Note 2 and Supplementary Notes 4-9.

### Scores

All coordinate superpositions and alignment scores operate on Cα atoms, using one 3D Cα position in Ångströms (Å) per residue. When a candidate superposition places an aligned query-target residue pair at Euclidean Cα-Cα distance *d* (in Å), its similarity weight is given by the Lorentzian TM-score kernel^29^,

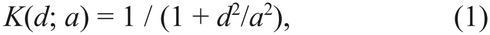

where *a* > 0 is the distance scale (in Å) at which *K* drops to 1/2. The kernel equals 1 at *d* = 0 and approaches 0 when *d* ≫ *a*. Unlike unweighted root-mean-square deviation (RMSD), which squares large distances, equation (1) bounds the weight of distant pairs so unaligned loops or displaced domains do not pull the fit off the conserved core. For a reference chain of *L* residues, the standard TM-score scale is *d*_0_(*L*) = max(0.5, 1.24(*L* − 15)^1/3^ − 1.8) Å (0.5 Å when *L* ≤ 21). Growing *d*_0_(*L*) with *L* accounts for larger spatial tolerances in larger folds and keeps the expected TM-score of unrelated proteins (∼0.17) independent of chain length^29^. In flexible alignment, the moved query (length *L*_q_) is partitioned into non-overlapping rigid bodies indexed by *b* and superposed onto the fixed target (length *L*_t_). For each body *b*, *A*_b_ denotes its aligned residue index pairs (*i*, *j*), *x*_i_ and *y*_j_ are the query and target Cα coordinates, and the 3 × 3 proper rotation matrix *R*_b_ (det *R*_b_ = +1) with 3D translation vector *t*_b_ maps *x*_i_ to *R*_b_*x*_i_ + *t*_b_. The flexible TM-score is then

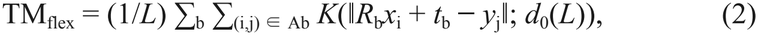

where ǁ·ǁ denotes 3D Euclidean distance. Evaluating the same sum under a single whole-chain transformation (*R*, *t*) defines the unnormalized rigid kernel sum *S* = ∑_(i,j) ∈ A_ *K*(ǁ*Rx*_i_ + *t* − *y*_j_ǁ; *d*_0_(*L*)) and the rigid TM-score TM_rigid_ = *S*/*L*. By default, optimization sets *L* to the shorter chain length *L*_min_ = min(*L*_q_, *L*_t_) so partial domain matches are not penalized by unaligned flanking regions, whereas output reports normalize by either chain and E-values use *S* evaluated at *d*_0_(*L*_min_). ICARUS2 also reports a connected TM-score, TM_conn_, to measure collinear flexible similarity without non-sequential rearrangements. TM_conn_ sums the highest-scoring sequence-ordered subset of placed query bodies whose aligned core junctions stay compatible with a continuous backbone, selected by kernel sum minus per-body chance penalties (unaligned insertions do not break connectivity; Supplementary Note 2, Supplementary Equation (16)). It is normalized by *L*_max_ = max(*L*_q_, *L*_t_) at scale *d*_0_(*L*_max_) so it never falls below the longer-chain rigid TM-score. Whereas final scoring and weighted Kabsch superpositions set *a* = *d*_0_(*L*) in equation (1), two intermediate search steps substitute task-specific scales derived from *d*_0_(*L*_min_). During iterative refinement, dynamic-programming residue pairing uses a wider capture scale, *d*_s_ = min(max(*d*_0_(*L*_min_) + 0.8, 4.5), 8) Å (as in TM-align^18^), so homologous residues still 4-8 Å apart under an approximate initial seed transformation score above the gap penalty and converge onto the correct residue pairing. Conversely, initial 3D voxel-grid seed screening uses a narrower clamped scale, *a*_g_ = min(max(*d*_0_(*L*_min_), 2), 5) Å: the 2-Å floor absorbs the ≤1.13-Å voxel quantization error on short chains, while the 5-Å ceiling prevents loose 6-8 Å chance contacts on large targets from inflating order-free grid sums.

### Protein Units

To identify candidate rigid domains before alignment, chains of 30 or more residues are divided recursively by Protein Peeling^27,28^ into compact contiguous segments termed Protein Units (PUs). Chains shorter than 30 residues remain one PU. A hard distance threshold can flip under small coordinate shifts, so each residue pair at 3D Cα-Cα distance *d* receives a smooth logistic contact probability *p*(*d*) = 1/{1 + exp[(*d* − 6 Å)/1.5 Å]}. This contact weight equals 1/2 at 6 Å and approaches 0 at long range. Storing the resulting *L* × *L* contact matrix as a two-dimensional prefix-sum table returns the contact sum between any two sequence segments in *O*(1) time. A candidate single cut splits a PU into two contiguous segments with internal contact sums *a* and *b* and cross-contact sum *c* between them, scored by the partition index

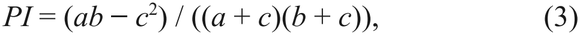

which equals 1 when the two segments share no cross-contacts (*c* = 0) and drops to 0 or below whenever cross-contacts match or exceed internal packing (*ab* ≤ *c*^2^). An inserted domain embedded inside a host domain cannot be isolated by one cut alone. Candidate double cuts therefore excise a central segment between N- and C-terminal flanks and evaluate equation (3) after pooling both flanks into one discontinuous unit (Supplementary Note 2, Supplementary Equation (2)). At each step, the algorithm executes whichever single or double cut gives the largest *PI* > 0 across current PUs, while forbidding cuts inside α-helices or β-strands shorter than eight residues. Single cuts keep at least 15 residues per side, whereas double cuts keep at least 15 residues in the N-terminal flank and central segment and at least 7 residues in the C-terminal flank. Partitioning stops when no positive cut remains, when a cut would exceed 12 PUs, after 63 cuts, or when the mutual-information compaction index exceeds 98 (Supplementary Note 2, Supplementary Equation (3)). Retained levels of the hierarchy contain up to *n*_leaf_ ≤ 10 terminal leaf PUs (at most 2*n*_leaf_ − 1 ≤ 19 tree nodes), and every node from the full chain down to the leaves is a candidate rigid body. Assigning one bit to each of the *n*_leaf_ ≤ 10 leaves represents every tree node as a 10-bit mask of the leaves it spans. Candidate bodies or partial multi-body assemblies share no query residues whenever the bitwise AND of their masks is zero.

### Seeds and grid scoring

In both comparison directions, alignment starts by detecting short local fragments of the moved query (length *L*_q_) and fixed target (length *L*_t_) with matching 3D backbone geometry. Because internal Cα-Cα distances within a fragment are invariant to 3D rotation and translation, 8-residue windows can be compared before fitting any 3D transformation. Query windows are tested at a two-residue stride against all 8-residue target windows. Four long-span internal distances (residue pairs 1-8, 1-5, 4-8 and 3-7) must first agree within 3 Å, and the root-mean-square difference across all 28 internal Cα-Cα distances (distance matrix error, DME, or dRMS)^30,31^ must not exceed 1 Å. Consecutive matches along the same query-target diagonal merge into one gapless seed block, and up to *N*_s_ = 1,500 blocks are kept from longest to shortest. To distribute seeds across the query, the *L*_q_-residue chain is partitioned into ⌊*L*_q_/10⌋ + 1 contiguous 10-residue start bins, and at most max(8, ⌊2*N*_s_/(⌊*L*_q_/10⌋ + 1)⌋) blocks may start in any bin. Here *N*_s_/(⌊*L*_q_/10⌋ + 1) is the uniform share of the *N*_s_ seed budget per bin, the factor of 2 lets conserved segments retain up to twice the average seed density while stopping repetitive domains or long helices from monopolizing the budget, and the floor of 8 preserves local seeds on chains longer than 3,740 residues. Each retained seed block pairs an equal-length contiguous segment of query and target Cα atoms, and unweighted least-squares superposition^58^ of that paired segment yields one candidate rigid transformation (*R*, *t*) comprising a 3 × 3 rotation matrix *R* and 3D translation vector *t* (or a pure centroid-aligning translation with *R* = *I* if no block matches).

To test whether a local seed transformation (*R*, *t*) brings whole domains or PUs into spatial superposition, (*R*, *t*) is applied to every query Cα coordinate *x*_k_ (*k* = 1, …, *L*_q_) to produce transformed coordinates *x*′_k_ = *Rx*_k_ + *t* in the target’s coordinate frame. Measuring exact distances from every transformed query residue to all *L*_t_ target Cα atoms across *N*_s_ seeds would cost *O*(*N*_s_*L*_q_*L*_t_) operations. Instead, the fixed target is embedded once beforehand in a regular 3D lattice of 1.25-Å cubic voxels padded out to 7.5 Å around its Cα atoms. Every voxel within 7.5 Å pre-stores the index of the closest target Cα atom and its distance from the voxel centre, rounded to the nearest 0.1 Å, while outer voxels score zero. Under each seed (*R*, *t*), every transformed query atom *x*′_k_ rounds its coordinates to the enclosing voxel to retrieve in *O*(1) time the approximate nearest-target distance *δ*_k_ (error ≤ (√3/2) × 1.25 + 0.05 ≈ 1.13 Å) and its tabulated kernel score *K*(*δ*_k_; *a*_g_) at grid scale *a*_g_. Query residues are sampled at stride 1 (weight *w* = 1) for *L*_q_ ≤ 200 and stride 2 (*w* = 2) for *L*_q_ > 200. Accumulating one running prefix sum *P*_k_ = ∑_j≤k_ *wK*(*δ*_j_; *a*_g_) along the transformed query (*P*_0_ = 0) gives the voxel-grid score of any PU *u* spanning query residues *s* to *e* in *O*(1) time as

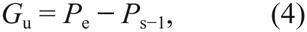

so a single pass along the transformed query evaluates equation (4) simultaneously for the full chain and every node across all levels of the PU hierarchy. Because voxel lookups measure 3D proximity to the nearest target atom without enforcing target sequence order or one-to-one residue pairing, *G*_u_ is used solely to shortlist candidate placements for refinement. Shorter PUs admit more alternative placements on the target and cost less to refine. Each PU *u* of length *L*_u_ therefore keeps an initial pool of 3*n*_u_ top grid-ranked seeds, where *n*_u_ = round{*β* clamp[(*L*_q_/*L*_u_)^1/2^, 1, 4]} with *β* = 3 (*β* = 4 for the full chain). Scanning this pool from highest to lowest *G*_u_, up to *n*_u_ spatially distinct placements are selected after skipping seeds whose transformed first, middle and last PU residues all fall within 3 Å of an already chosen placement, and up to two placements inherited from the parent PU are added.

### Refinement

Each shortlisted 3D placement (*R*, *t*) of a PU undergoes up to four refinement rounds that alternate sequence-ordered residue pairing with weighted 3D superposition. Refinement stops early if fewer than three residue pairs align or if the raw kernel sum at *d*_0_(*L*_min_) rises by less than 0.2%. At a fixed pose (*R*, *t*), dynamic programming aligns the transformed PU to the target using pair scores *K*(*d*; *d*_s_), a −0.6 gap-opening penalty and zero penalty for gap extensions or unaligned termini, as in TM-align^18^. Zero extension and terminal penalties let long unaligned loops or flanking target domains be skipped without pulling the local domain fit off course. To avoid quadratic matrix fills across distant regions of a large target, round 1 restricts the target to the span between the first and last target residues within 7 Å of the transformed PU on the voxel grid, padded by 8 flanking residues on each side. Full dynamic programming runs up to 6,000 matrix cells. Larger matrices restrict evaluation to a ±20-residue band around the longest strictly increasing subsequence of nearest-target voxel indices in round 1, and to ±14 residues around the current alignment in rounds 2-4. Holding the resulting aligned residue pairs (*x*_i_, *y*_i_) fixed, the PU’s rotation *R* and translation *t* are updated by up to three weighted least-squares steps,

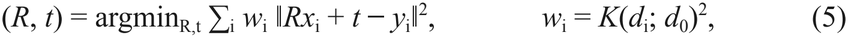

where *x*_i_ and *y*_i_ are the query and target Cα coordinates of aligned pair *i*, *d*_i_ is their 3D distance before the update, and *w*_i_ = *K*(*d*_i_; *d*_0_)^2^ is the squared kernel weight at *d*_0_ = *d*_0_(*L*_min_). Squaring *K* matches the negative derivative of *K*(*d*; *d*_0_) with respect to *d*^2^. Because *K* is convex and strictly decreasing in *d*^2^, minimizing equation (5) forms a majorize-minimize (or minorize-maximize) update that can never decrease ∑_i_ *K*(*d*_i_; *d*_0_) on fixed residue pairs, while downweighting poorly superposed loop pairs as *w*_i_ ∝ *d*_i_^−4^ (Supplementary Note 2, Supplementary Equation (9)). Optimal rotations *R* are solved in closed form via Horn’s unit-quaternion method^58^, finding the largest eigenvalue of the symmetric 4 × 4 quaternion matrix by Newton iteration on its characteristic polynomial as in QCP^59^. Each converged placement records its raw kernel sum at *d*_0_(*L*_min_) and its target core interval, defined between the first and last target residues aligned within 4 Å. Placements redundant with a higher-scoring placement of the same PU (central residue within 2 Å and relative rotation below 0.2 rad) or scoring below half of that PU’s best raw score are discarded.

### Assembly and per-body chance penalty

From the pool of refined placements across all PUs, multi-body assembly selects rigid bodies whose PUs are disjoint on the query and whose core intervals do not overlap on the target. Selected bodies may appear in any order along the target chain. Maximizing raw kernel sums alone would over-fragment unrelated proteins, because short segments can always find close local matches on a large target by chance. Assembly therefore maximizes the summed raw kernel score minus a per-body chance penalty equal to the median raw score that an *s*-residue body reaches on an unrelated fold, capped at 0.95 per residue:

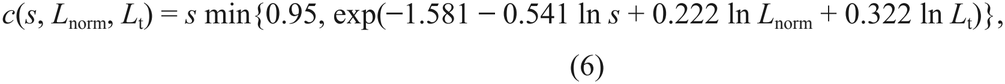

Here *s* is the query residue count of the placed PU and *L*_norm_ is the normalization length setting *d*_0_(*L*_norm_) (*L*_norm_ = *L*_min_ = min(*L*_q_, *L*_t_) by default). The target length *L*_t_ governs how many random 3D placements exist, and the 0.95*s* cap keeps the penalty below the maximum kernel score of 1 per residue. Coefficients of equation (6) were fitted by median quantile regression^60^ on per-residue raw scores from unpenalized assemblies across 3,000 cross-fold domain pairs of SCOP40. At fixed *L*_norm_ and *L*_t_, the uncapped chance score per residue decays with body size as *s*^−0.541^, so the total penalty of one body grows sublinearly as *s* × *s*^−0.541^ = *s*^0.459^. Because *s*^0.459^ is strictly concave, splitting a contiguous region of length *s*_1_ + *s*_2_ into two bodies of lengths *s*_1_ and *s*_2_ always raises the total penalty (*c*(*s*_1_) + *c*(*s*_2_) > *c*(*s*_1_ + *s*_2_)). Collinear chains therefore remain a single rigid body automatically, and extra bodies are kept only when domain motions or rearrangements gain more raw score than that extra cost. To solve the assembly, all *P* candidate placements *i* = 1, …, *P* are sorted by the right endpoint of their target core interval. Let *L*_uᵢ_ be the PU length of placement *i* (setting *s* = *L*_uᵢ_ in equation (6)), *μ*_i_ its 10-bit query leaf mask, *w*_i_ its raw kernel sum at *d*_0_(*L*_norm_), and *p*(*i*) the count of earlier placements whose target core interval ends strictly before placement *i*’s target core interval begins. For *k* bodies (*k* ≤ 6) covering query leaf mask *M*, the optimal net score *f*_i_(*k*, *M*) across placements 1, …, *i* satisfies

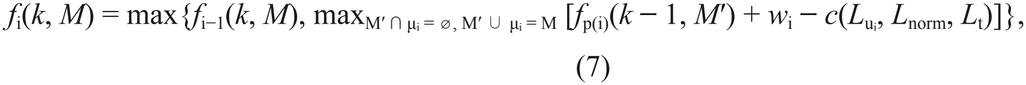

with base case *f*_0_(0, ⌀) = 0. In equation (7), the first branch skips placement *i*, while the second branch adds placement *i* onto the best target-disjoint (*k* − 1)-body state *f*_p(i)_(*k* − 1, *M*′) over any prior query mask *M*′ disjoint from *μ*_i_ (*M*′ ∩ *μ*_i_ = ⌀, *M*′ ∪ *μ*_i_ = *M*). Because target non-overlap is enforced along sorted target intervals via *p*(*i*) whereas query non-overlap is tracked through unordered bitmasks *M*, query bodies can assemble in any order along the target. This bitmask formulation recovers circular permutations and domain swaps directly without specialized flags. Selected bodies whose transformations (*R*, *t*) agree within 3 Å root-mean-square displacement across their combined query coordinates (such as two halves of a host domain split by an insertion) merge transitively into one rigid group sharing a single transformation and a single penalty *c*(∑ *L*_uᵢ_, *L*_norm_, *L*_t_). Because that merged penalty is smaller than the sum of standalone penalties, two discontinuous halves may exceed their penalty only once grouped. Equation (7) is therefore solved once under standalone penalties and once for each of up to three distinct anchor transformations chosen from top whole-chain placements and top placements of the root’s primary child PUs separated by ≥3 Å RMSD. Under each anchor, every PU is also evaluated at that fixed pose using the linear marginal cost *L*_uᵢ_[*c*(*L*_q_, *L*_norm_, *L*_t_) − *c*(*L*_q_ − 1, *L*_norm_, *L*_t_)] of joining a shared group, and all resulting assemblies are rescored under the exact grouped objective (Supplementary Note 2). A unit penalty weight (1.0× the median chance score, tested across 0.3-2.0) and the pre-specified 3-Å merging tolerance (checked against 2 and 4 Å) were validated on the standard development benchmarks (RIPC, SISYPHUS, MALIDUP, MALISAM and their non-sequential and hinge-bent sets; Supplementary Table 8 and Supplementary Note 2, Supplementary Table 9).

### Finalization and outputs

To build a single residue-level alignment from the selected bodies, unplaced linker or terminal query residues join their adjacent placed body, and the transformed 3D coordinates of all placed query bodies are concatenated in their order along the target into one composite query trace. Ordering this composite trace along the target lets standard collinear dynamic programming extract one-to-one residue pairings even across circularly permuted or domain-swapped segments. Residue correspondences and group poses are then finalized by alternating gap-free 3D dynamic programming (maximizing ∑ *K*(*d*; *d*_0_)) against the target with weighted least-squares updates (equation (5)) of each rigid group. In multi-body solutions, each body is next tested against target residues unassigned to other bodies for a higher-scoring placement, and boundaries between adjacent query bodies shift by up to ±12 residues whenever doing so raises the kernel sum. In parallel, the top single-body placement of the intact chain undergoes the same finalization to supply TM_rigid_ and the rigid raw kernel sum *S*. Supported output formats comprise plain text, TSV, JSON, FASTA, Stockholm, BLAST M8, superposed PDB files and PyMOL or ChimeraX viewer scripts, reporting rigid, connected and flexible TM-scores, body boundaries and transformations, residue alignments, sequence identity, E-values and homology probabilities.

### E-values

Statistical significance is reported as an E-value *E* = *D* × *P*(*S* ≥ *s*), the expected number of unrelated structures in a *D*-entry database reaching a rigid raw kernel sum *S* at least as large as the observed score *s* by chance. Separate null models of identical form are calibrated for pairwise rigid alignments, pairwise connected alignments, MSA seed pairs and MSA consensus templates. Unlike unbounded sequence-alignment scores, *S* cannot exceed the shorter chain length (0 < *S* ≤ min(*L*_1_, *L*_2_), because each pair contributes *K* ≤ 1), which compresses upper tails near min(*L*_1_, *L*_2_). ICARUS2 therefore maps the normalized ratio *u* = *S*/*L*_min,eff_ onto [0, ∞) via the log-barrier transform *T*(*u*) = −ln max(1 − *u*, 10^−4^), where the 10^−4^ floor prevents numerical divergence as *u* → 1. Here *L*_min,eff_ = max(min(*L*_1_, *L*_2_), *L*_floor_) clamps short peptides at the lowest length-spline knot (*L*_floor_ = 33 residues for global pairwise alignments and MSA seed pairs, and 41 for MSA templates, the 1st percentile of ≥30-residue training pairs) so clamped basis predictions remain stable below 30 residues. Because two unrelated all-α or all-β proteins align much higher by chance than α-against-β pairs of the same length, conditional quantiles of ln *T* at 18 survival probabilities *α* ∈ {0.99, …, 0.005} are predicted from both chain lengths (*L*_1_, *L*_2_) and both chains’ Cα-derived helix and strand fractions (*h*_1_, *e*_1_, *h*_2_, *e*_2_):

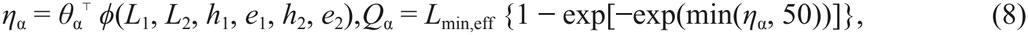

where *ϕ*(*L*_1_, *L*_2_, *h*_1_, *e*_1_, *h*_2_, *e*_2_) combines tensor-product natural cubic splines in clamped log-lengths (ln *L*_1_, ln *L*_2_) with linear, quadratic and cross-product terms in (*h*_1_, *e*_1_, *h*_2_, *e*_2_) and their products with mean-centred log-lengths (64 basis terms for symmetric chain pairs and 78 for asymmetric member-to-template MSA fits; Supplementary Note 4). At each survival level *α*, *θ*_α_ is the fitted regression weight vector and *η*_α_ is the predicted ln *T* quantile (capped at 50 for floating-point safety). Inverting ln *T*(*Q*_α_/*L*_min,eff_) = *η*_α_ yields the predicted raw-score quantile *Q*_α_ ∈ (0, *L*_min,eff_) exceeded by a fraction *α* of unrelated pairs. Sorting the 18 quantiles *Q*_α_ at every query-target point enforces monotonicity; below *Q*_0.99_, *P* = 1, and between adjacent quantiles (*Q*_0.99_ to *Q*_0.01_), ln *P*(*S* ≥ *s*) is interpolated linearly in *s*. Above the top-1% quantile *Q*_0.01_ (*α* = 0.01), peaks-over-threshold extreme-value theory models the standardized log-barrier excess *y* = max{0, [*T*(*s*/*L*_min,eff_) − *T*(*Q*_0.01_/*L*_min,eff_)] / *Δ*} with a generalized Pareto distribution^61^,

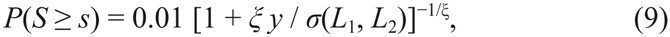

where *Δ* scales the excess by the local log-barrier spacing *T*(*Q*_0.01_/*L*_min,eff_) − *T*(*Q*_0.10_/*L*_min,eff_) between the top-1% and top-10% quantiles (floored at a model-specific fraction of *T*(*Q*_0.01_/*L*_min,eff_)). The scale *σ*(*L*_1_, *L*_2_) varies linearly with mean-centred log-lengths, and *ξ* is the tail shape parameter. Equation (9) reduces to an exponential tail 0.01 exp(−*y*/*σ*) when *ξ* = 0; fitted shapes are exponential (*ξ* = 0) for pairwise rigid alignments and MSA seed pairs, and slightly heavy-tailed (*ξ* = 0.0118 and 0.0238) for pairwise connected alignments and MSA templates (Supplementary Note 4 and Supplementary Table 10). An empirical recalibration table *g*(*p*) compiled on held-out fold groups corrects residual tail variation on unseen fold classes: ICARUS2 reports max(*p*, *g*(*p*)) inside the table (which never lowers *p*) and multiplies equation (9) by the boundary ratio *g*(*p*_end_)/*p*_end_ beyond it. Unrelated training pairs were chosen strictly from structural and sequence classifications without filtering on alignment score. Both structures carried annotations in at least two of CATH^45^, SCOP and ECOD^43^, shared no fold-level group in any classification, showed no detectable sequence similarity and belonged to no shared Pfam family or clan^46^, covering PDB structures of 30-2,700 residues and AlphaFold models masked below pLDDT 70. High-scoring unrelated folds were retained deliberately: on held-out fold groups, the 2.3% of unrelated pairs reaching TM-align TM-score ≥ 0.5 account for 46% of all false positives at *P* ≤ 0.01, so omitting them would underestimate tail false-positive rates roughly twofold. Pairs outside the fitted length range (36-867 residues for pairwise models) or beyond the recalibration table receive explicit range or tail warning flags.

### Probability of homology

E-values measure how often unrelated folds reach a rigid score *S*, whereas database hit ranking must combine rigid significance with flexible multi-body fit without letting extra degrees of freedom or shared secondary structure inflate scores. Hits are therefore ranked by a learned log-odds of homology over a vector *f* = (*f*_1_, …, *f*_34_) of 34 alignment features organized into three complementary groups. Seventeen global descriptors summarize whole-alignment quality: rigid and connected null-model log-P values (evaluated from a fixed linear-tail null model decoupled from output E-values so E-value recalibration never alters hit rankings), rigid and flexible TM-scores, sequence identities, coverages, core RMSD, chain lengths, residue fractions within fixed Å cutoffs, and body and gap counts. Nine local 3D packing descriptors quantify conserved intra-chain contacts across three sequence-separation bands (6 features) and aligned spatial neighbours (3 features). Eight asymmetric partial-domain descriptors normalized by the shorter chain detect single domains embedded inside larger multi-domain targets via shorter-chain TM-scores, flexible-minus-rigid TM-score gain, shorter-chain contact conservation and medium- or long-range contact density in the aligned core. Each sub-model predicts homology event H via a generalized additive logistic regression^62^,

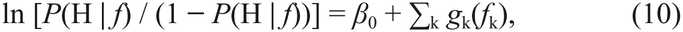

where *P*(H | *f*) in equation (10) is the modelled homology score, *β*_0_ is an intercept and each *g*_k_(*f*_k_) is a one-dimensional natural cubic spline fitted to feature *f*_k_. High-confidence hits are ordered by a strict 26-feature head *ℓ*_s_ trained to separate true homologs from both unrelated folds and non-homologous same-fold analogs. In the twilight zone where strict homology signal weakens (*ℓ*_s_ < −2), a smooth logistic weight *ω*(*ℓ*_s_) transitions toward a 34-feature fold-aware score *ℓ*_t_ so distant same-fold matches still rank above unrelated folds:

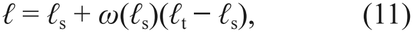

where *ω*(*ℓ*_s_) = {1 + exp[(*ℓ*_s_ + 2)/0.6]}^−1^ in equation (11) stays near 0 for confident hits (*ℓ*_s_ ≫ −2, where *ℓ* ≈ *ℓ*_s_), passes 1/2 at *ℓ*_s_ = −2, and approaches 1 at low scores. The twilight-zone predictor *ℓ*_t_ = min{ln[exp(*η*_A_) + exp(*η*_H_)] − 1.2, *ℓ*_s_ + 1.8} combines linear predictors *η*_A_ (same-fold analogs) and *η*_H_ (remote homologs) from a three-class multinomial regression against unrelated folds, capping *ℓ*_t_ − *ℓ*_s_ at +1.8 so fold similarity alone never overtakes confident homologs (Supplementary Note 5). All models were trained by ridge-regularized fold-grouped five-fold cross-validation on 19,574 PDB domains strictly free of SCOPe40 (<40% sequence identity over ≥80% coverage to every SCOPe40 domain); homologs shared conflict-free superfamily annotations across SCOP, CATH or ECOD, and analogs shared fold annotations agreed upon by at least two databases. Extended structures without tertiary packing, such as lone α-helices or coiled coils, can superpose closely without common ancestry. Defining an internal 3D contact as two Cα atoms <8 Å apart separated by ≥6 sequence positions, a tertiary-contact gate checks whether both chains contain internal contacts yet preserve fewer than *m*_1_ = 0.05 shared contacts per aligned residue pair (1 per 20 pairs; short alignments unable to span ≥6 residues are exempt). Below 0.05, a linear weight *g*_gate_ = min(1, max(0, 1 − *m*_1_/0.05)) blends *ℓ* into a sequence-only fallback model trained on 535,974 low-contact pairs against background identity *p*_0_ = 0.07297 (measured across 4,000,000 unrelated pairs; Supplementary Note 5). Shorter-chain log-lengths below the lowest spline knot are clamped at that knot to prevent linear extrapolation on short peptides, and because borderline pairs were upweighted during fitting, *P*(H | *f*) = 1/(1 + *e*^−ℓ^) is used strictly to order hits rather than as a calibrated posterior (five-fold cross-validated cumulative and leave-one-group-out feature ablations and out-of-distribution low-contact checks appear in Supplementary Note 5).

### Database search

ICARUS search provides three indexed search modes plus an unfiltered exhaustive mode. Fast mode (--fast) aligns the top 550-1,800 index candidates per query in one pass. Default mode follows index prefiltering with two rounds of stepping-stone expansion across precomputed index neighbours (termed neighbour lending in Supplementary Note 7), and sensitive mode (ICARUS2 (sensitive), matching the web server) reranks hits with a precomputed database family tree built once via icarus cluster, and icarus rerank applies the same tree-reranking step to any pairwise hit table without requiring a compiled database. For unfiltered all-against-all benchmarking, --exhaustive bypasses the index and screens every database entry with a two-pass alignment filter. The first pass runs a fast reduced alignment (two refinement rounds, ≤750 seeds at stride 2, base pool of two placements per PU, one anchor, no body refit and one finalized assembly; Supplementary Note 8). A second pass runs full four-round alignment only when first-pass homology log-odds reaches *ℓ* ≥ −5 (or when <3 residue pairs aligned), which skips ∼94% of unrelated pairs (retaining 5.5% on 200 SCOPe40 queries and 5.7% on full SCOPe40). Searches under --fast and --pairs (and --single-pass in exhaustive mode) run one full pass, whereas default search applies the two-pass filter to lower-confidence prefilter candidates.

#### Index

To prefilter millions of structures in 3D without collapsing chains into a collinear 1D alphabet, icarus index builds a two-stage inverted constellation index (.icx, optionally sharded via --shard-size) adapting Shazam-style audio constellation hashing^63^ to rotation-invariant internal protein geometry^64^. Stage 1 summarizes each chain by tertiary-contact landmarks (*i*, *j*), defined as strict local minima of its Cα-Cα distance matrix with sequence separation *j* − *i* ≥ 6 and *d*_ij_ < 9 Å that lie below all eight surrounding matrix cells. Each landmark pairs with nearby landmarks whose contact midpoints lie within 18 Å (up to 22 nearest partners on database entries and 32 on queries, excluding adjacent minima |Δ*i*| ≤ 2, |Δ*j*| ≤ 2 along the same contact ridge) to form four-residue 3D motifs. Each landmark pair packs 13 quantized rotation-invariant descriptors into a 32-bit hash key: three-state secondary structures of the four residues, two contact and four cross-contact distances, sequential chain order, signed tetrahedral volume (chirality set to zero within ±2 Å^3^ for nearly planar quartets), coarse sequence-separation bins and backbone direction cosines. Because exact sequence separations are omitted, keys stay invariant across loop insertions. To preserve recall on short or contact-poor chains, Stage 1 also indexes 0.42-weighted single-position local backbone keys (four-residue α-helical face or β-strand side patterns paired with 9-residue Cα geometry, plus 5- or 3-residue contiguous motifs). Ubiquitous keys occurring in more than max(round(0.025*D*), 100) entries (∼2.5% of a *D*-entry database) are omitted, and remaining keys carry inverse-document-frequency weights *w*(*κ*) = ln[*D*/df(*κ*)] for df(*κ*) entries holding key *κ* (voting parameters fixed on half A of the AlphaFold development set; Supplementary Note 6). Each shared key *κ* between query (*i*, *j*) and target *T* (*i*′, *j*′) casts vote *w*(*κ*) into an 8 × 8-residue 2D offset bin (⌊(*i*′ − *i*)/8⌋, ⌊(*j*′ − *j*)/8⌋): unlike 1D diagonal voting, voting in the 2D offset plane keeps tertiary contacts bridging two core elements in a single peak even when an insertion shifts the loop length between them. Coarse 9-bit target anchor bins saturate at 511 for residues ≥4,096 up to the 65,535-residue prefilter ceiling without wrapping or error, while Stage 2 and Stage 3 operate on full unclamped coordinates (Supplementary Note 6). Finding the four highest-scoring non-overlapping 3 × 3 bin blocks *w*_1_ ≥ *w*_2_ ≥ *w*_3_ ≥ *w*_4_ on target *T* (centres at Chebyshev distance ≥ 3 bins) and estimating random background clutter from the third and fourth peaks as *b*_bg_ = (*w*_3_ + *w*_4_)/2 yields the Stage-1 score

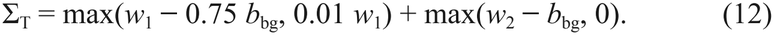

In equation (12), collinear or loop-inserted homologs concentrate votes into *w*_1_, circular permutations and domain swaps split signal across *w*_1_ and *w*_2_, and random collisions scatter across the offset plane and cancel against *b*_bg_. Top Stage-1 targets advance to Stage 2, a fast 3D verification pass executed from compressed data inside .icx (1/16-Å quantized Cα coordinates, residue identities and secondary-structure fractions). Stage 2 fits up to six fast rigid superpositions seeded from the top Stage-1 offset peaks and chains matched landmarks by sparse dynamic programming permitting either one circular permutation or one two-body hinge split, scoring 3D coordinate fit, sequence similarity and Stage-1 excess over *b*_bg_. Before candidate output, 4-mer amino-acid MinHash deduplication caps near-identical database copies within the top half of the ranked list so redundant entries do not displace distant homologs. In --fast mode, the top 550-1,100 Stage-2 targets (scaled with database size *D*) plus every further target scoring ≥0.62 in Stage 2, up to 1,800 per query, enter full alignment.

#### Default search level

At the default level, icarus search follows direct Stage-2 prefiltering (Round 0) with two rounds of iterative neighbour expansion^65,66^ so distant superfamily relatives beyond direct hash recall are reached through intermediate homologs. Every Round-0 and neighbour-expansion quota grows linearly with database size *D* up to *D* = 100,000 structures and sublinearly as √*D* above, subject to small-database floors. Round 0 aligns a guaranteed top Stage-2 quota (260 up to *D* = 32,500, reaching 800 at 100,000) plus all additional targets above Stage-2 score 0.58 up to a cap (360 up to 24,000; 1,500 at 100,000). In each expansion round, already-aligned hits with longer-chain rigid TM-score > 0.4 act as stepping stones by proposing their own precomputed top-100 index neighbours. Up to 40 contributing hits per round (*D* ≤ 47,000; 85 at 100,000) are stratified across rigid TM-score bands for diversity and chosen greedily by the number of unseen targets they add; proposed candidates are ranked by weighted votes and capped per query at 300 (*D* ≤ 40,000; 750 at 100,000 in round 1, scaled to 65% in round 2). Lower-confidence candidates (Round-0 Stage-2 score < 0.50, or neighbour-proposed targets with <3 votes and weight < 0.22) are screened first by Pass 1 of the two-pass filter and realigned in full when log-odds reaches −5 (quotas set solely on development data; Supplementary Note 7).

#### Database tree

ICARUS cluster DB.icdb builds a hierarchical similarity tree (DB.ict, format icarus-tree-2) across a database without quadratic all-against-all alignments. Every entry is aligned against its top 100 index candidates, and 3,000 random pairs set a baseline floor at the median log-odds of unrelated structures. Clustering proceeds in two average-linkage (UPGMA) stages. First, mutually covering pairs (both chain-normalized flexible TM-scores ≥ 0.5) are linked and merged by average linkage over measured pairs into families while mean inter-group log-odds stays ≥8; each family chooses the member with highest mean internal log-odds as its representative. Second, families are compared via single alignments of their representatives (weighted by the product of both family sizes, counting uncompared family pairs at the floor) and merged by UPGMA down to the floor, joining remaining clusters at the floor so merge heights decrease monotonically toward the root without inversions. When DB.ict is supplied to icarus search, each hit *t* of query *q* receives the score tree(*q*, *t*) = [*ℓ*(*q*, *t*) + *T*(*q*, *t*)]/2, averaging direct pairwise log-odds *ℓ*(*q*, *t*) with clade merge similarity *T*(*q*, *t*). For a query already inside the tree, *T*(*q*, *t*) is the log-odds merge height of the lowest common ancestor of *q* and *t*; an external query is placed where UPGMA would graft it from its measured hit scores (counting unaligned targets at its lowest measured score capped at the floor). Tree reranking alters neither alignments nor E-values and is used strictly to order hits. Because tree construction and reranking consume only sparse pairwise similarity scores and the random-pair floor, the same post-processing layer applies directly to any structural aligner via icarus cluster --from-scores (accepting plain or gzipped tab-separated score files with configurable --score-col, --top-k, --sym, --floor and optional two-stage --fam-thresh and --cov-col parameters, while filtering sentinel values such as NaN, inf and INT32_MIN bitscores) and icarus rerank (scoring external queries via UPGMA grafting by default or in-tree queries via --in-tree against any .ict file without requiring an .icdb archive). We evaluated this identical algorithm symmetrically across competing aligners on all five all-against-all benchmarks (PDB-test-5k, AF-dom-test-8k, AF-test-2k, PDB-2025 and full 11,211-domain SCOPe40, both in-tree and under stratified leave-out) and via unsupervised quantile-calibrated cross-tree transfer on full Swiss-Prot (Fig. 3d, Supplementary Fig. 8, Supplementary Tables 4 and 11 and Supplementary Note 8; 100-candidate budget and family threshold 8 chosen on 3,203 domains held out of ∼14,800 development domains, Supplementary Note 7).

#### GPUs and distributed execution

When compiled with the optional gpu feature and run with ICARUS_GPU=1, icarus search offloads 3D voxel-grid seed scoring and iterative PU refinement to NVIDIA GPUs via custom Rust CUDA kernels (cuda-oxide; default ICARUS_GPU_PARTS=refine, while final composite-trace dynamic programming runs on the CPU). Because these kernels preserve the exact floating-point operation order of the CPU implementation with fused multiply-add (FMA) disabled, intermediate placements and output tables match CPU runs numerically across every non-runtime column (verified across all single- and multi-node GPU benchmarks). For multi-process and multi-node execution, --parts N divides searches and icarus cluster alignments into cost-balanced slices claimed atomically on a shared filesystem. Workers coordinate through 30-s heartbeats, 300-s self-release if filesystem contact drops and 600-s reassignment of stalled slices, merging completed slices into an output identical in content and row order to a single-process run.

### Multiple alignment

#### Consensus method (default)

From *n* input structures, icarus msa constructs a 3D-and-sequence consensus template using *n*_seed_ seed chains: all chains are used when *n* ≤ 64 (*n*_seed_ = *n*), whereas larger inputs select *n*_seed_ = 16 diverse seeds by farthest-first traversal on 64-hash amino-acid 3-mer MinHash sketches^67^. All *n*_seed_(*n*_seed_ − 1)/2 seed pairs are aligned with the flexible pairwise engine by moving the longer seed onto the shorter in the shorter chain’s principal-axes frame, followed by dynamic-programming refinement. Template construction starts from the central seed maximizing summed partner-normalized TM-score across the other seeds and merges remaining seeds in decreasing order of coverage, placing aligned residues into existing columns and opening new columns for unaligned residues. When *n* > 64, low-occupancy columns present in fewer than ⌈*n*_seed_/2⌉ = 8 seeds are pruned whenever at least 10 columns remain. Each template column *p* stores its unweighted amino-acid frequency profile together with the 3D centroid *c*_p_ of its *n*_p_ superposed seed residues,

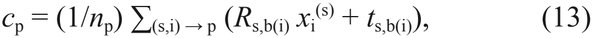

where (*s*, *i*) → *p* in equation (13) denotes each seed *s* and residue *i* assigned to column *p*, *x*_i_^(s)^ is that residue’s original Cα coordinate, and (*R*_s,b(i)_, *t*_s,b(i)_) is the transformation of its assigned rigid body *b*(*i*) into the consensus frame. Seed-to-template alignments are refined by triplet consistency voting (reinforcing matches supported transitively through third seeds) during growth and one template-rebuild pass. When *n* > 64 and single-linkage clustering of seeds at TM-score ≥ 0.5 yields multiple fold clusters, the largest cluster forms the primary template; weakly fitted chains (member-normalized TM-score < 0.5) can seed secondary templates aligned once onto the primary model, and chains below 0.8 fit join whichever template maximizes chance-penalized net score (Supplementary Note 9, Supplementary Equation (52)). Every input chain is next aligned onto its assigned template (in both directions if shorter-chain TM-score < 0.6) via up to three dynamic-programming passes with a −0.6 gap-opening penalty over the composite score *s*_ij_ = *K*(*d*_ij_; *d*_0_) + (*w*/4)*B̄*_j_(*a*_i_) + 3Λ_ij_. Here *K*(*d*_ij_; *d*_0_) scores 3D proximity from transformed residue *i* to column centroid *c*_j_ at shorter-length *d*_0_; *B̄*_j_(*a*_i_) is the mean BLOSUM62 score^68^ of amino acid *a*_i_ against column *j*’s seed profile weighted by *w* ∈ [0.1, 0.2] (linear in mean first-pass BLOSUM62 score clamped to [0, 1]); and Λ_ij_ is the superposition-free 15-Å pair LDDT (Supplementary Note 9, Supplementary Equations (53)-(55)). Flexible multi-body template placement supersedes rigid placement only when *F*_flex_ − *F*_rigid_ > 1.3 max(0, *C*_flex_ − *C*_rigid_) for summed chance penalties *C* (Supplementary Equation (56)). Template positions define the final core columns (with unaligned insertions stacked between columns), requiring *n*_seed_(*n*_seed_ − 1)/2 seed-pair alignments, 2*n*_seed_ − 1 growth and polish alignments, and one template alignment per input chain (plus reverse passes below TM-score 0.6). Each structure receives a Bonferroni-adjusted E-value from its smallest leave-self-out rigid P-value (against another seed or a template excluding that chain) multiplied by *n* times the number of tests (Supplementary Notes 4 and 9); sets above 10,000 structures stream in batches of 4,096, and distributed runs use --split, --part and --join.

#### Star method

Because consensus columns follow one sequential order, families with circular permutations or domain swaps can be aligned under --method star. Star mode picks a central medoid chain maximizing summed partner-normalized flexible TM-scores (computed with fast one-directional alignments across all pairs up to 1,000 chains, or against a deterministic 1,000-chain sample on larger inputs). Every chain is then aligned independently onto the fixed medoid with the order-independent pairwise engine, and pairwise correspondences are projected onto the medoid sequence (merging insertions within 10 Å) to preserve non-sequential domain alignments.

### Multimeric alignment

#### Chain preparation and symmetry deduplication

ICARUS multimer reads protein chains with at least three Cα atoms. Multi-MODEL biological assemblies are read in full when --all-models is set. Within each complex, chains sharing an identical amino-acid sequence and ≤1.0 Å Cα RMSD with an earlier chain are marked as symmetry copies. Protein Peeling and monomer pairwise alignments run once on unique representative chains and map onto every symmetry copy through its copy-to-representative transformation, while final complex scores evaluate exact coordinates across every chain. Subunits differing only by terminal disorder are likewise grouped transitively by single-linkage clustering over identical sequences or exact contiguous overlaps covering ≥90% of the longer chain (including prefix-to-suffix overlaps).

#### Rigid complex superposition, quaternary groups and circular permutations

Each aligned pair of representative chains contributes its rigid and multi-body PU placements both as full order-independent alignments and as longest collinear subsets. Because all chains of a rigid complex share one 3D coordinate frame, any monomer or domain transformation defines a candidate superposition (*R*, *t*) for the entire complex. Candidate poses are prescreened on one aligned residue pair in four (or one in 32 above 64 candidates); under each pose, all chain-pair kernel sums are evaluated at whole-complex scale *d*_0_(*L*_norm_) (with *L*_norm_ the total residue count of the smaller complex), and the Hungarian algorithm finds the optimal one-to-one chain assignment. The top three whole-complex poses undergo up to eight rounds of Hungarian assignment and reweighted least-squares superposition, followed by up to twelve rounds of gap-free dynamic programming on paired chains whose bounding spheres lie within 8 Å. Because *d*_0_(*L*_norm_) grows large on multi-chain assemblies (for example, 8.4 Å at 574 residues and 13.8 Å at 2,000 residues), a subunit group rotating by 10°-15° still scores nearly in full under *d*_0_(*L*_norm_), masking real quaternary movements. To resolve domain and quaternary motions, icarus multimer re-evaluates sequential subunit alignments at a fixed monomer-scale *d*_0_ = 3.65 Å and opens separate rigid subunit groups greedily whenever an independent transformation of a chain subset raises the 3.65-Å kernel sum beyond the fixed-scale chance penalty *s* min{0.95, exp(0.0713 − 0.5433 ln *s* + 0.2055 ln *L*_t_)} (matching equation (6) with ln *L*_norm_ absorbed into the intercept at constant *d*_0_). For each rigid subunit group, the output reports the Chasles screw-axis rotation angle (degrees), axial translation (Å) and centre-of-mass shift (Å); when order-independent placements detect circularly permuted subunits, permuted complex TM-scores (tm1_perm and tm2_perm) are reported beside sequential scores.

#### Complex database search

ICARUS createdb --complexes compiles chains into a standard .icdb database paired with an assembly manifest (.icm) verified against the database’s FNV-1a checksum; inside .icx, symmetry-duplicate chains omit Stage-1 hash postings to avoid redundant hits while keeping coordinates for alignment. Each unique subunit of the query complex is searched once through the prefilter across assemblies meeting --min-chains (default 2), and each target complex sums its best per-subunit scores weighted by query subunit stoichiometry. Up to 3,000 top candidate assemblies are aligned in decreasing prefilter order, stopping after 150 consecutive candidates fail to reach max(TM_1_, TM_2_) ≥ 0.5 across at least two paired chains, and reporting all assemblies reaching that cutoff (with multi-group motion decomposition enabled via --groups).

### Benchmarks

#### Pairwise alignment

Five pairwise benchmarks were held out strictly from parameter selection: classical sequential HOMSTRAD^32^ (135 unpermuted domain pairs matching the families of HOMSTRAD-cp), BAliBASE reference 8^38^ (5 families, 400 pairs of two-domain proteins with swapped domain orders), 39 two-state conformational proteins from PDBe-KB^37^ (168 pairs), HOMSTRAD-cp (135 synthetically permuted homolog pairs constructed in-house from HOMSTRAD) and CP-seq (natural circular permutations from CPDB^39^, 48 families, 320 pairs). Standard development benchmarks used to choose the chance-penalty multiplier and verify the 3-Å merge tolerance comprised RIPC^36^ (40 pairs, 23 with curated reference alignments), SISYPHUS^35^ (108 pairs), MALIDUP^33^ (241 pairs), MALISAM^34^ (130 pairs), non-sequential MALIDUP-ns (241 pairs) and MALISAM-ns (130 pairs) from the MICAN benchmark^40^, and MALIDUP pairs bent synthetically by 25° and 45° in-house (235 pairs each). Because aligners apply different internal distance thresholds when printing text alignments, we scored all methods uniformly from their superposed 3D query coordinates (deformed coordinates for flexible aligners, target-ordered placed bodies for ICARUS2, and coordinates reordered at the reported cut point for TM-align -cp) using identical gap-free dynamic programming on Cα atoms. Accuracy was defined as the percentage of curated reference residue pairs recovered, counting missing outputs as zero; native printed sequence-alignment accuracy was also recorded whenever it differed from 3D coordinate extraction (Supplementary Table 1).

#### Repeat proteins

From PDB chains of RepeatsDB^41^, we selected one representative repeat region carrying at least three repeat units per combination of RepeatsDB topology and SCOPe 2.08 superfamily (135 regions). We formed all 1,189 cross-superfamily pairs sharing a repeat topology: 708 pairs inside the same SCOPe fold and 481 pairs sharing only the topology across distinct folds. Because analogous repeats have no curated residue-by-residue reference alignments, accuracy was defined as the fraction of repeat units in the shorter array superposed one-to-one onto distinct partner units (≥50% of unit residues within 5 Å) in sequential order. Cyclic shifts were permitted on closed ring architectures.

#### Giant single-chain proteins

Five experimental single-chain pairs spanning 1,498 to 4,534 resolved Cα residues were curated from the PDB and held out from all selection of parameters. Three pairs exceed 2,790 residues per chain: mouse versus human E3 ligase RNF213 (9T8H chain B, 4,534 residues, versus 9G09 chain A, 4,529 residues), human kinases DNA-PKcs versus ATM (7SU3 chain A, 3,802 residues, versus 7NI5 chain A, 2,791 residues), and human dynein-2 pre-powerstroke versus *Dictyostelium* dynein-1 post-powerstroke (4RH7 chain A, 3,005 residues, versus 3VKG chain A, 2,954 residues). Two further pairs span 1,498 to 2,250 residues: human versus yeast spliceosomal PRP8 (6QDV chain A, 2,250 residues, versus 5LJ3 chain A, 1,922 residues) and curved mouse Piezo2 versus flattened mouse Piezo1 (6KG7 chain A, 1,817 residues, versus 7WLU chain A, 1,498 residues). Each chain was extracted from its mmCIF file into a standardized single-chain PDB file (chain A, canonical amino acids only, alternate location A, fewer than 37,000 heavy atoms and zero unknown residues). Thirteen methods were pinned via taskset to dedicated physical cores on an idle 20-core workstation (62 GiB RAM). The suite comprised ICARUS2, TM-align 20220412, rigid and -mm 7 US-align 20260920 and Reseek 3.01 (-sensitive -stats fold -threads 1). Foldseek commit 463739e ran in 3Di+AA, TM-align and LoL-align modes (--exhaustive-search 1 -e inf --threads 1). Also included were DaliLite v5 (with relative --dat ./DAT paths to respect its 80-character path limit), rigid and flexible KPAX 5.1.3, and rigid (-r) and flexible (default) FATCAT 2.0. Single-core CPU time and peak resident memory were recorded via /usr/bin/time -v under a 600-s per-pair timeout. Every superposed output was scored uniformly with icarus score --len min(L_q, L_t) for shorter-chain TM-score, aligned length, residue pairs within 5 Å and core RMSD.

#### Multiple alignment

Families of HOMSTRAD^32^, MALIDUP and MALISAM were split by family name into development and test sets before the consensus aligner was run on any test family (576, 114 and 63 test families). Later refinements for large families (>32 structures, tuned on development splits and expanded HOMSTRAD sets) together with single-precision storage of coordinates affected only seven SISYPHUS families among the test sets and shifted mean recovery on HOMSTRAD by less than 0.01 percentage points. Supplementary Note 9 documents these departures from a strict hold-out and protein-level overlaps across sets. Quality of alignments was measured by sum-of-pairs recovery (percentage of curated reference pairs of residues aligned in the same column) and MSA-LDDT^25,48^ (superposition-free agreement of Cα distances within 15 Å across 0.5-, 1-, 2- and 4-Å cutoffs, matching msa2lddt in FoldMason). Rearrangement sets comprised HOMSTRAD-cp (*n* = 135 families), BAliBASE reference 8 (*n* = 5 families) and the two-conformation protein sets (*n* = 22 proteins, 44 sets).

#### Database search

Because classical SCOP divides certain homologous architectures (such as 4- to 8-bladed β-propellers, SCOP folds b.66-b.70) into separate folds by repeat count, we evaluated SCOPe40^42^ (SCOPe 2.01 clustered at 40% sequence identity; 11,211 domains, 3,566 queries having family, superfamily and fold relatives) with the LoL-align benchmark scripts^7^ under both strict per-fold SCOP boundaries and a consensus metafold rule. Starting from the 420 consensus metafolds shared across SCOP, CATH and DALI^44^, merging folds b.66-b.70 as in the HHblits benchmark^69^ yielded 417 groups spanning 545 SCOP folds, with remaining folds kept as singletons. Under the metafold rule (applied identically across all tools on 6 November 2026), hits to another SCOP fold inside the same metafold count as neutral rather than false positives when scoring family, superfamily and fold sensitivity, mirroring how standard scripts treat cross-superfamily hits within one fold as neutral at the superfamily level; a fourth metafold sensitivity level spans 2,369 queries across 17 multi-fold metafolds. Strict per-fold SCOP metrics (counting every hit outside the query’s exact SCOP fold as a false positive) are reported alongside, and passing an empty metafold table reproduces the unmodified scripts. The 250-query SCOP40 sample compares 250 queries having superfamily relatives in SCOP classes a-d against up to 60 same-fold domains plus 250 random other-fold domains. On post-2025 PDB-2025, 1,877 ECOD domains from entries released on or after 1 January 2025 (after the training cutoffs of all tested methods) were searched all-against-all (plus a 300-query subset for slower aligners), counting shared ECOD H-groups as true positives and distinct X-groups as false positives. On the AlphaFold candidate-reranking set (100 full chains and 100 domains searched against 99,204 annotated Swiss-Prot models^7^), every program reranked the identical pool of up to 2,000 candidates per query proposed by Foldseek (-s 9.5 -e 10 --max-seqs 2000).

#### Independent test datasets

Three held-out test datasets were frozen on 21 October 2026 with SHA-256 checksums across all coordinates and annotations, and the complete evaluation protocol (binary checksum, datasets, label definitions, metrics, bootstrap scheme, baseline commands and omitted high-cost runs) was hashed before initial execution (Supplementary Notes 1 and 11). PDB-test-5k comprises 5,544 PDB domains from folds excluded from every stage of ICARUS2 development, annotated in CATH, SCOPe and ECOD and sharing <40% sequence identity with all development domains (4,830 queries with ≥1 relative, plus a 300-query subset, 261 with a relative, for slower coordinate aligners). AF-dom-test-8k comprises 8,000 domains (7,259 with a relative) and AF-test-2k comprises 2,000 full-length chains (1,733 with a relative) from Swiss-Prot AlphaFold models with pLDDT < 70 residues masked across all methods (via --mask-bfactor-threshold 70 in Foldseek). A post-evaluation check found that an unlabelled 100,000-model Swiss-Prot pool used while tuning default icarus search candidate quotas (checking retention of high-TM-score pairwise hits without consulting homology labels) had excluded the 200-query AlphaFold benchmark yet overlapped 478 of the 2,000 AF-test-2k chains and parent models of 1,805 of the 8,000 AF-dom-test-8k domains (1,315 distinct models), plus 5 development queries from the same protein as an AF-dom-test-8k entry. Because no test labels entered that unlabelled retention check, --exhaustive ICARUS2 and all competing tools were unaffected, although for default indexed search alone AF-dom-test-8k and AF-test-2k are not strictly disjoint from unlabelled development structures (Supplementary Note 1); re-evaluating strictly disjoint subsets excluding all overlapping models and development query proteins (1,522 AF-test-2k chains and 6,189 AF-dom-test-8k domains) confirms unchanged rankings and null retention bias (Supplementary Table 4 and Supplementary Note 8). All three test sets were searched all-against-all under unmodified default parameters (and with each dataset’s icarus cluster tree as ICARUS2 (sensitive)), while LoL-align realigned Foldseek -s 9.5 -e inf --max-seqs 2000 candidates on AF-dom-test-8k and AF-test-2k and -s 9.5 -e inf --max-seqs 4000 candidates on Swiss-Prot. True positives share a conflict-free superfamily or homology label across classifications, false positives belong to different superfamilies in at least two classifications (counting non-homologous same-fold analogs as false positives), and remaining pairs are neutral. For symmetric tree-reranking comparisons across all five all-against-all benchmarks (PDB-test-5k, AF-dom-test-8k, AF-test-2k, PDB-2025 and SCOPe40), every competing aligner was evaluated under the exact UPGMA algorithm (CANDIDATES = 100 symmetrized neighbours per entry and RANDOM_PAIRS = 3,000 deterministic pairs for the background floor, testing both one-stage and two-stage family clustering and natural score scales including raw LoL-score, logit probability and Foldseek bitscore, with self-hits retained during in-tree placement and excluded in leave-out). To test external queries absent from tree construction, stratified random subsets within each fold group (15% of PDB-test-5k and AF-dom-test-8k, 25% of AF-test-2k, and 20% of PDB-2025 and SCOPe40) were held out, each reduced database tree was rebuilt for every aligner without the held-out structures, and held-out queries retaining homologs (726, 1,083, 437, 365 and 689 queries, respectively) were searched against the reduced trees. For full-proteome Swiss-Prot search, half B of the 200-query AlphaFold set (99 queries with an annotated homolog; inspected four times during index design without parameter fitting) was searched against all 546,223 models and scored over the 99,204 annotated targets under both different-fold and analog-as-false-positive rules, using LoL-align as the primary reference alongside unsupervised quantile-mapped cross-tree transfer of the 546k Swiss-Prot tree (Supplementary Table 4, Supplementary Note 8 and evaluation logs archived in Data availability).

#### Multimer alignment and search

Pairwise complex alignment was evaluated by the fraction of pairs reaching query-normalized whole-complex TM-score ≥ 0.65 across the Foldseek-Multimer^50^ benchmark (931 pairs, of which 765 have 2-12 chains and were aligned by US-align) and 244 homologous heteromer pairs (216 with ≤12 chains). Quaternary conformational motions and subunit rearrangements were evaluated on 29 complex pairs curated in-house from the PDB and literature (25 two-state conformational complexes plus four homologous or rearranged complex pairs including the circularly permuted bacterial microcompartment hexamers CcmK2 and PduU). Single-core runtimes were timed sequentially across 100 pairs of 2-12 chains and 40 pairs of 14-24 chains on an Intel Xeon w5-3435X workstation. Complex database search queried 677 benchmark assemblies on 32 threads against all 238,965 biological assemblies of 3DComplex V7^51^ (544,745 chains), measuring recall over the 72,373 non-self QSalign reference pairs reaching smaller-complex TM-score ≥ 0.65.

#### Evaluation metrics

Search sensitivity is evaluated per query *q* as the fraction of its true annotated homolog set *R*_q_ ranked ahead of its highest-ranked false positive *f*_q_,

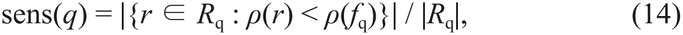

where |*R*_q_| in equation (14) is the total number of true homologs of query *q* in the database, *ρ*(*r*) is the 1-based rank of homolog *r* ∈ *R*_q_ under each program’s recommended ranking score (Supplementary Table 12), and *ρ*(*f*_q_) is the rank of the first false positive *f*_q_, averaged across queries. Exact score ties with *f*_q_ receive weight 1/2, except on SCOP benchmarks where ties are broken in favour of the false positive to match published evaluation scripts; macro-averaged precision-recall curves and areas follow ref. 6. Agreement between E-values and empirical false positives at threshold *E* ≤ *x* is measured as total observed false positives across queries divided by total expected false positives (*x* multiplied by the fraction of unrelated database entries per query, summed over queries).

### Statistics

All uncertainty intervals are 95% percentile bootstrap confidence intervals^70^ from 2,000 resamples over the independent sampling unit of each benchmark: pairs, families or proteins for pairwise and multiple alignments, queries for database searches, and both queries and fold groups on the independent test datasets so one large fold cannot dominate significance. Formal hypothesis testing between methods uses two-sided paired tests on identical sampled units: paired sign-flip permutation tests on the mean difference (exact 2*^m^* enumeration for *m* ≤ 16 nonzero differences, 50,000 Monte Carlo flips otherwise) together with two-sided Wilcoxon signed-rank tests for continuous metrics, exact two-sided McNemar tests for binary complex-alignment pass rates (TM-score ≥ 0.65), and cluster-level sign-flip randomization and cluster bootstrap on fold groups (independent search and Swiss-Prot benchmarks) or structures within topology (RepeatsDB). Within each benchmark panel, *P*-values across competitor comparisons against ICARUS2 are controlled for multiplicity at false discovery rate (FDR) < 0.05 using the Benjamini-Hochberg procedure (*q*); full exact *P*-values, Benjamini-Hochberg *q*-values, Holm-Bonferroni family-wise adjusted *P*-values and 95% bootstrap CIs across all 1,762 comparisons are provided in Supplementary_Tables.xlsx (worksheet Paired_Pvalues_FDR). Benchmarks with only *n* = 5 independent families (BAliBASE reference 8) cannot reach two-sided nonparametric significance (minimum achievable *P* = 2/2^5^ = 0.0625) and are reported descriptively alongside per-family win counts.

### Programs compared

We compared ICARUS2 with ten reference programs using the command lines and recommended ranking scores listed in Supplementary Table 12. Tested versions were LoL-align, Foldseek and Foldseek-Multimer (commit 463739e, in default 3Di+AA, TM-align, exhaustive and --cluster-search 1 modes), Reseek 3.01 (-search -sensitive -stats fold), DaliLite v5, TM-align 20220412 (default and -cp) and US-align 20260920 (default rigid, -mm 7 flexible, -mm 4 multiple and -mm 1 -ter 0 multimer). The remaining tools were KPAX 5.1.3 (executable kpax5.1.3.x64, whose startup header prints version 5.0.5; rigid and -flex), FATCAT 2.0^21,71^ (C++ GodzikLab/FATCAT-dist commit ef787fe; default flexible with -q and rigid with -r), FoldMason commit dd3c235 (default, pre-clustered and refined with --refine-iters 1000) and mTM-align 20220104. On SCOPe40, outputs of DALI and TM-align came from the Foldseek benchmark archive distributed by the LoL-align authors; for the full 11,211-domain tree-reranking comparison, all 11,211 domains were likewise scored with Foldseek (commit 463739e) and top-120 Foldseek prefilter neighbours plus 3,000 random pairs of non-query domains were aligned with LoL-align (516,798 pairs) so every competitor’s UPGMA tree spanned the complete database (Reseek used its existing 3,550-query graph as a lower bound). For PDB-2025, 48 cryo-EM domains with coordinates ≥1,000 Å were rigidly translated to their minimum coordinate corner (xyz - min(xyz), an exact Euclidean isometry) before running unmodified FATCAT 2.0 because its whitespace-delimited sscanf parser in Prot.C otherwise misreads abutting fixed-width PDB coordinate columns (no other benchmark contained coordinates ≥1,000 Å). In the 32-worker AlphaFold timing benchmark (Supplementary Note 8), peak resident memory for multi-process drivers (FATCAT 2.0, TM-align, US-align and KPAX) reflects the largest single worker process rather than an aggregate process pool.

### Hardware

Experiments ran on a 40-thread workstation (NVIDIA RTX A5000 GPU) and Jean Zay HPC nodes (IDRIS, France, each equipped with 96 physical Intel Xeon Platinum 8468 cores, 192 threads via 2× simultaneous multithreading and four NVIDIA H100 80-GB GPUs). Every runtime comparison across programs used identical hardware. Single-core pairwise alignments, searches of databases, prefiltering and scaling of multiple alignment were timed sequentially on one dedicated Intel Xeon w5-3435X machine (16 cores, 32 threads). GPU and multi-node scaling benchmarks ran on four-H100 HPC nodes, pairing each GPU run with a CPU-only run on the same node. Thread scaling used a quarter-node slice of 24 physical cores (48 threads via 2× SMT) with one H100 GPU, and multi-node scaling used full 96-core (192-thread) nodes.

## Use of AI-assisted technologies

Large language models (Claude, Gemini) were used under the supervision of the authors during code development, analysis of data and editing of the manuscript. The authors verified all code, results and text and take full responsibility for the content.

## Reporting summary

Further information on research design is available in the Nature Portfolio Reporting Summary linked to this article and in Supplementary Note 11.

## Data availability

Precomputed ICARUS2 (version 2.21.0) databases and search archives are publicly available with SHA-256 digests (SHA256SUMS) from the ICARUS2 downloads portal (https://www.dsimb.inserm.fr/ICARUS2/downloads). These resources comprise 49 compiled monomer databases of 7,022,165 structures (.icdb, .ict trees of families and .clusters.tsv assignments) and the compiled database of 250,651 PDB biological assemblies (.icdb and .icm). The same portal distributes 140 all-against-all and cross-database search archives across 2.56 million searches of queries against databases (.tsv.gz), 49 tables of Protein Units (.units.tsv.gz) and 48 archives of family multiple alignments (.msa.sqlite). All benchmark datasets with structural annotations and SHA-256 checksums, together with the specification of the pre-registered evaluation and raw outputs of all compared programs, are archived on Zenodo (https://doi.org/10.5281/zenodo.25542587). That Zenodo archive also holds the anti-leakage and evaluation logs, tables of consensus metafolds, leave-out splits and value tables of figures. It includes the held-out search sets PDB-test-5k, AF-dom-test-8k, AF-test-2k and PDB-2025, alongside HOMSTRAD-cp and 25°- and 45°-bent MALIDUP. It further contains the 1,189 cross-superfamily pairs of RepeatsDB, the five pairs of giant single-chain proteins, the 244 pairs of homologous heteromers and the 29 pairs of two-state or rearranged complexes. External databases of structures, sequences and annotations used in this work are the PDB (https://www.rcsb.org), PDBe-KB (https://www.ebi.ac.uk/pdbe-kb), the AlphaFold Protein Structure Database v6 (https://alphafold.ebi.ac.uk), the ESM Metagenomic Atlas and ESM Atlas (https://esmatlas.com), BFVD v3 (https://bfvd.foldseek.com), UniProtKB/Swiss-Prot (https://www.uniprot.org), NCBI Taxonomy (https://www.ncbi.nlm.nih.gov/taxonomy) and Gene Ontology (https://geneontology.org). Structural classifications and domain annotations come from SCOPe 2.01 and 2.08 (https://scop.berkeley.edu), ECOD (http://prodata.swmed.edu/ecod), CATH (https://www.cathdb.info), InterPro (Pfam, Gene3D and SUPERFAMILY; https://www.ebi.ac.uk/interpro) and RepeatsDB (https://repeatsdb.org). External alignment benchmarks come from HOMSTRAD (https://homstrad.mizuguchilab.org), MALIDUP (http://prodata.swmed.edu/malidup), MALISAM (http://prodata.swmed.edu/malisam), BAliBASE (https://www.lbgi.fr/balibase), 3DComplex V7 and the Foldseek-Multimer archive (https://doi.org/10.5281/zenodo.13121434), the SCOPe40 and AlphaFold benchmark sets of Foldseek and LoL-align, SISYPHUS, RIPC, CPDB and the non-sequential sets of MICAN (MALIDUP-ns and MALISAM-ns). Monomer and family case studies analyse PDB entries 1AKE, 4AKE, 1CDK, 1NLS, 2BQP, 1NKL, 1QDM, 1NW5, 2ADM, 1QJS, 6U9Q and 8THO, as well as AlphaFold DB models for UniProt accessions P00519, P46109, P0AF28 and P0DMC7. Giant single-chain, multimeric and supplementary case studies analyse PDB entries 9T8H, 9G09, 7SU3, 7NI5, 4RH7, 3VKG, 6QDV, 5LJ3, 6KG7, 7WLU, 1RAB, 8ATC, 3IYF, 3LOS, 1OEL, 1AON, 2A1B, 3CGI, 1HHO, 4HHB, 2XE7, 2WZB, 4PYP and 4ZW9. Complete lists of identifiers for all benchmark pairs, families and assemblies appear in the benchmark archive and Supplementary Tables 1-12 (Supplementary_Tables.xlsx). Source data are provided with this paper.

## Code availability

ICARUS2 (version 2.21.0) is released as open-source software under the GNU General Public License v3.0 or later (https://github.com/DSIMB/ICARUS2; [archival DOI to be added upon acceptance]). The package compiles with Cargo (Rust ≥ 1.89) and provides prebuilt binaries for Linux (x86_64 and ARM64) and macOS (ARM64). The codebase implements icarus align, icarus pairs, icarus search, icarus createdb, icarus index, icarus prefilter, icarus cluster, icarus rerank, icarus msa, icarus multimer, icarus peel and icarus score, with optional GPU acceleration (cuda-oxide, CUDA ≥ 13.0 build headers, driver ≥ 580) on NVIDIA GPUs of compute capability ≥ 7.5. The interactive web server supporting all five workflows across 49 indexed, tree-clustered monomer databases (7,022,165 structures) and 250,651 biological assemblies is freely accessible (https://www.dsimb.inserm.fr/ICARUS2/) and maintained by the DSIMB bioinformatics team (INSERM U1134). It exposes an HTTP REST API (/api/v1) and a stateless Streamable HTTP MCP server (/api/mcp) providing 12 tools (service_info, list_databases, search_structures, lookup_structure, submit_job, get_job, cancel_job, get_result, get_hits, list_files, read_file and list_downloads). Scripts reproducing all data figures (excluding live web-server screenshots in Supplementary Fig. 7) and tables are included in the repository.

## Acknowledgements

We thank Université Paris Cité, Université de la Réunion and INSERM UMR_S 1134 (BIGR, DSIMB team) for institutional infrastructure and support.

## Author contributions

J.-C.G. and G.C. conceived the study and designed the methodology. G.C. developed the software, web server and databases, performed the benchmarks and analyses, and prepared the figures. Y.M.B., T.G. and J.-C.G. interpreted the data. G.C. wrote the manuscript with input from all authors. J.-C.G. supervised the project. All authors approved the final manuscript.

## Extended Data

**Extended Data Fig. 1.**
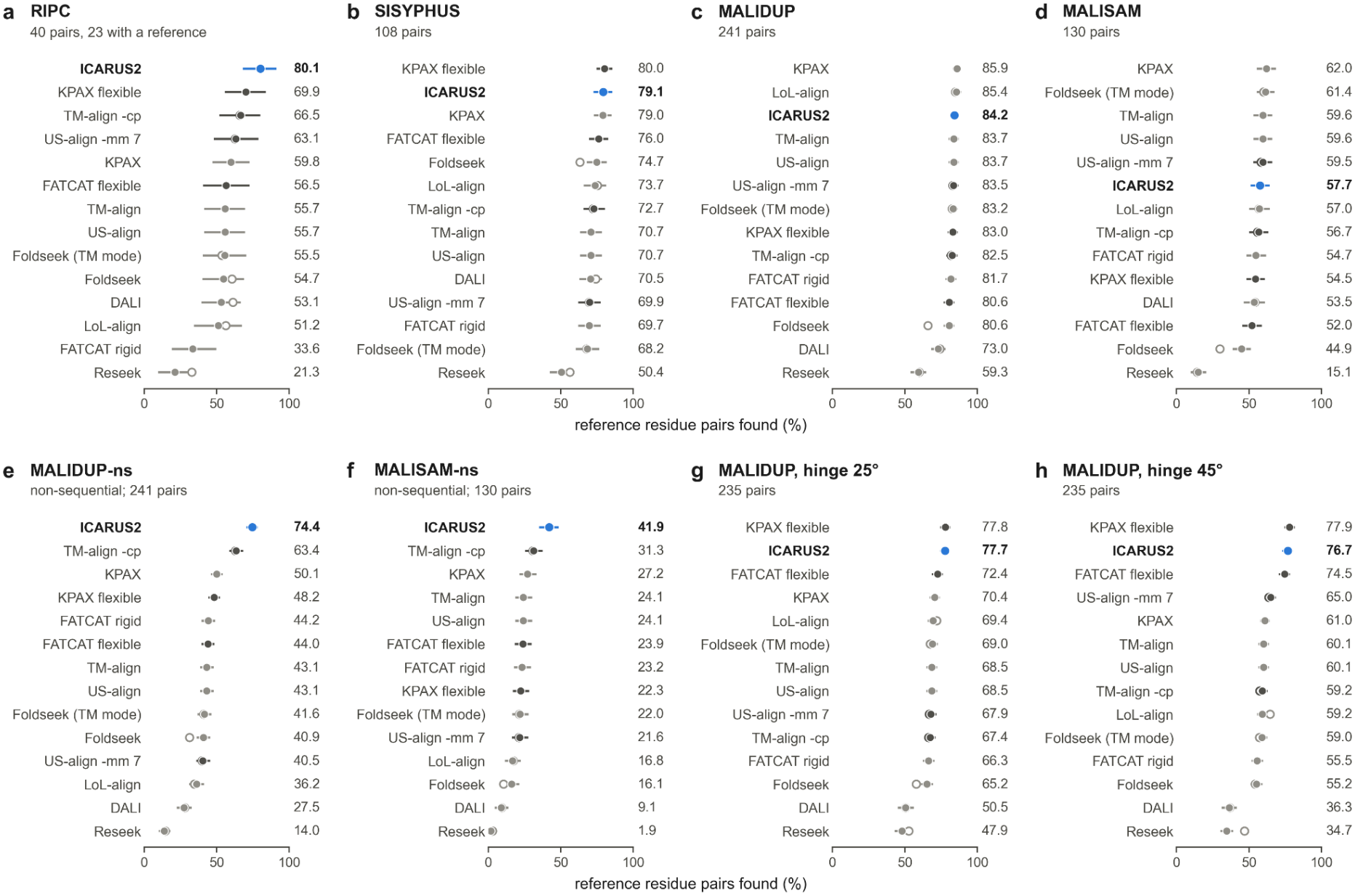
Pairwise alignment accuracy on the standard benchmarks. Plotting conventions follow Fig. 2. Standard benchmarks shown are RIPC (*n* = 40 pairs, 23 with curated reference alignments, **a**), SISYPHUS (*n* = 108, **b**), MALIDUP (*n* = 241, **c**), MALISAM (*n* = 130, **d**), non-sequential MALIDUP-ns (*n* = 241, **e**) and MALISAM-ns (*n* = 130, **f**), and synthetic hinge-bent MALIDUP at 25° and 45° (*n* = 235 each, **g**,**h**). These sets guided selection of the per-body chance-penalty weight and verification of the 3-Å merging threshold. Filled circles denote means from 3D superpositions, horizontal bars mark 95% percentile bootstrap CIs (2,000 resamples; paired nonparametric tests in text), and open circles mark native sequence-alignment accuracy.

**Extended Data Fig. 2.**
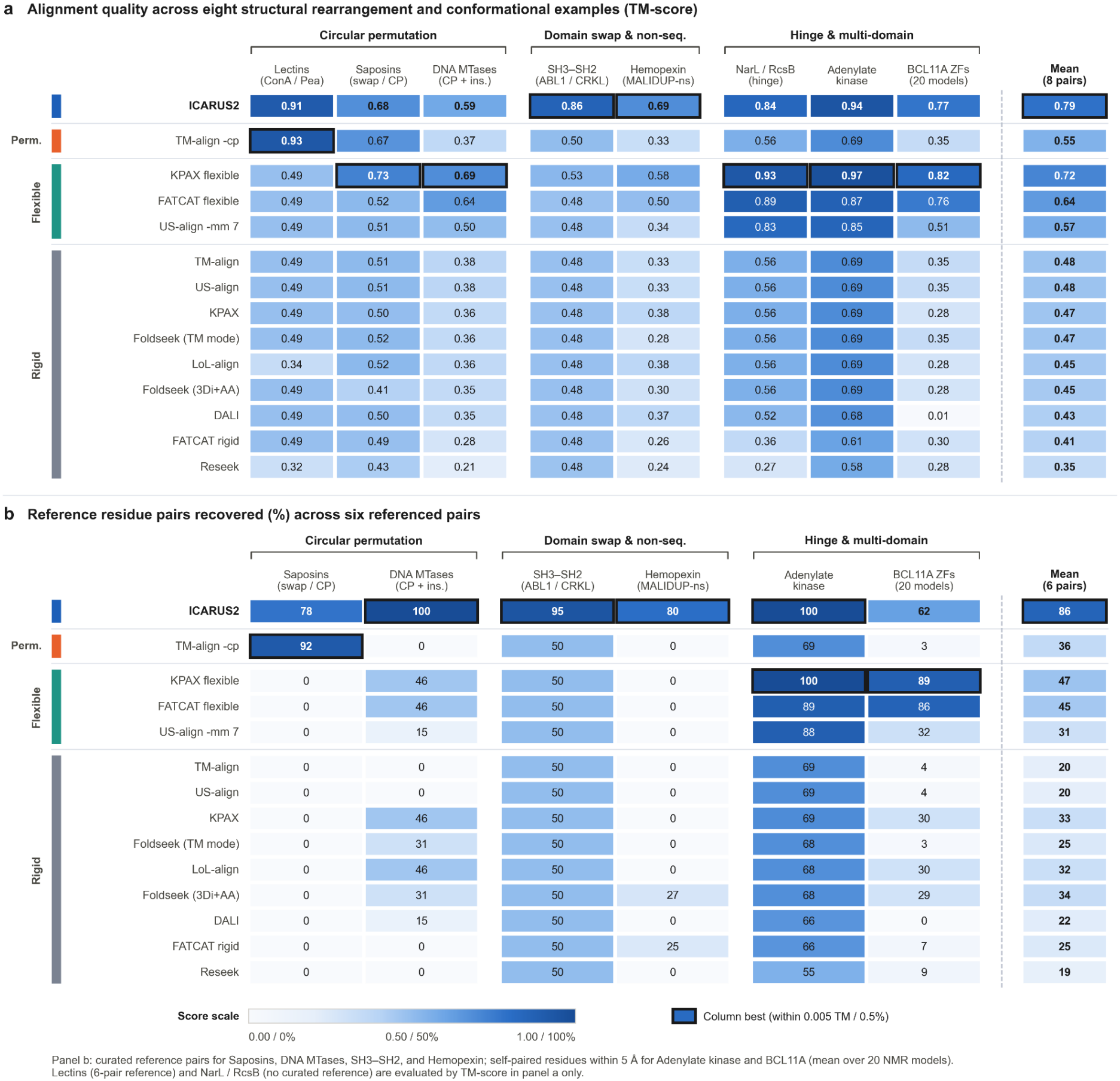
Alignment quality and reference-pair recovery across eight challenging structure pairs. Matrix heatmaps of 14 methods across eight structure pairs plus an eight-pair (**a**) or six-pair (**b**) mean column, grouped into ICARUS2, circular-permutation TM-align -cp, three flexible aligners and nine rigid aligners. Circular permutations comprise concanavalin A and pea lectin (evaluated in **a** only), two saposins and DNA methyltransferases M.RsrI and M.TaqI. Domain swaps and non-sequential rearrangements comprise human ABL1 and CRKL SH3-SH2 domains (Fig. 1a) and a ten-segment permuted hemopexin domain from MALIDUP-ns. Hinge and multi-domain motions comprise NarL and RcsB (**a** only), open and closed adenylate kinases and BCL11A zinc fingers ZF4-6 averaged across *n* = 20 NMR conformers versus DNA-bound crystal. Bold cell borders mark column maxima within 0.005 TM-score or 0.5% recovery. **a**, Shorter-chain TM-score across all eight pairs (ICARUS2 mean 0.79 versus 0.72 for flexible KPAX, 0.64 for flexible FATCAT, 0.57 for US-align -mm 7, 0.55 for TM-align -cp and 0.35-0.48 for rigid tools). **b**, Reference residue pairs recovered (%) across the six pairs with references (self-pairing ≤5 Å for adenylate kinase and BCL11A; ICARUS2 mean 86% versus 47% for flexible KPAX, 45% for flexible FATCAT and 36% for TM-align -cp).

**Extended Data Fig. 3.**
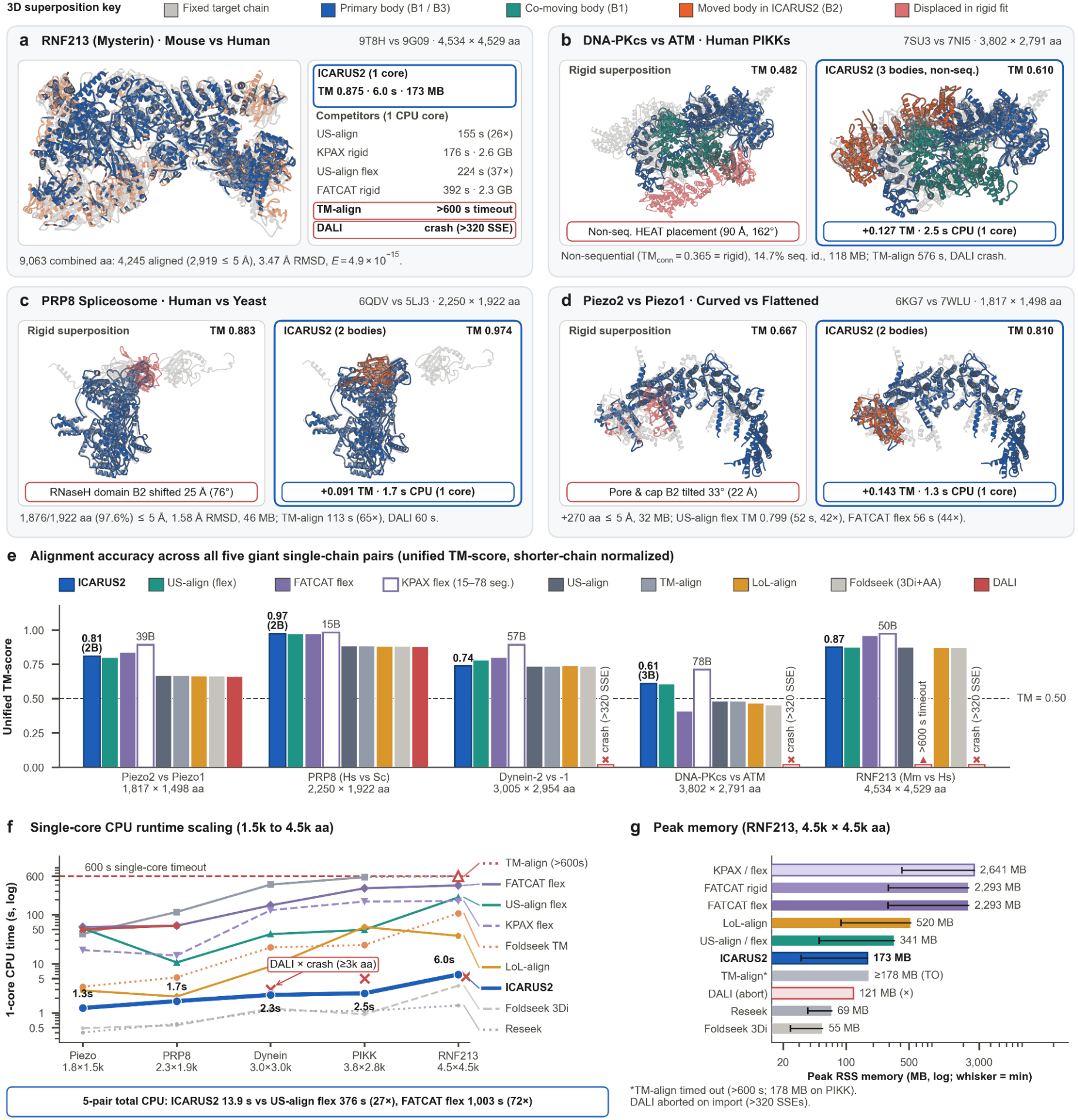
Flexible alignment of giant single-chain proteins up to 4,534 residues. Five held-out cryo-electron microscopy and X-ray pairs of 1,498 to 4,534 resolved Cα residues (*n* = 5; Supplementary Table 3) were aligned on one physical CPU core under a 600-s timeout. **a**, Mouse (9T8H chain B, 4,534 residues) versus human (9G09 chain A, 4,529 residues, grey) RNF213: ICARUS2 aligns 4,245 residues (TM-score 0.875, *E* = 4.9 × 10^−15^) in 6.0 s and 173 MB RAM (26- to >99-fold faster than US-align, KPAX, FATCAT and timed-out TM-align; DALI aborts above 320 secondary-structure elements). **b**, Remote PIKK kinases DNA-PKcs (7SU3, 3,802 residues) and ATM (7NI5, 2,791 residues): three-body ICARUS2 lifts shorter-chain TM-score from 0.482 (rigid, left) to 0.610 (+0.127, right) in 2.5 s by superposing the conserved C-terminal FAT-kinase-FATC core together with a non-sequential placement of the DNA-PKcs M-HEAT cradle (residues 1166-1982, 90 Å / 162° transformation, marked non_sequential with connected longer-chain TM-score 0.365 equal to rigid) onto ATM’s N-terminal HEAT repeats (residues 3-618). **c**, Human (6QDV, 2,250 residues) and yeast (5LJ3, 1,922 residues) spliceosomal PRP8: two-body ICARUS2 resolves a 76° RNaseH-domain swing and raises TM-score from 0.883 to 0.974 (+0.091) in 1.7 s. **d**, Mouse Piezo2 (6KG7, 1,817 residues) and Piezo1 (7WLU, 1,498 residues): two-body ICARUS2 resolves a 33° cap tilt and raises TM-score from 0.667 to 0.810 (+0.143) in 1.3 s. **e**, Shorter-chain TM-scores scored uniformly via icarus score across all five pairs including human dynein-2 (4RH7) versus *Dictyostelium* dynein-1 (3VKG), with body counts above multi-body bars and dashed line at TM-score 0.50. **f**, Single-core CPU runtime (log scale; ICARUS2 total 13.9 s versus 376 s for US-align -mm 7 and 1,003 s for flexible FATCAT). **g**, Peak RAM on RNF213 (bars) with five-pair minima (whiskers).

**Extended Data Fig. 4.**
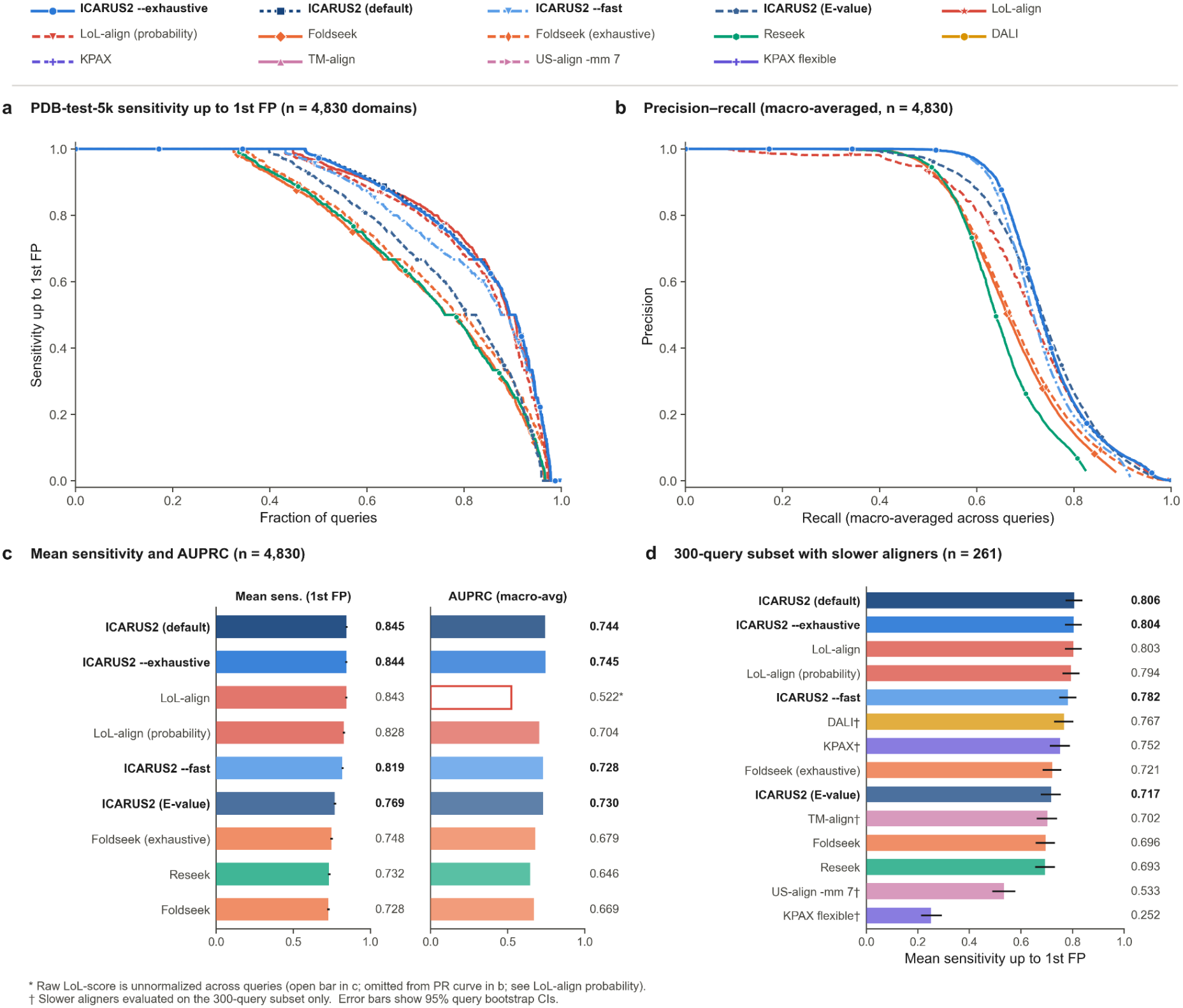
Strictly pairwise independent evaluation on PDB domains from unseen folds (PDB-test-5k). All-against-all pairwise search of 5,544 PDB domains from folds excluded throughout development (*n* = 4,830 queries with a homolog; paired nonparametric tests in text; symmetric UPGMA tree-reranking comparisons are shown in Fig. 3d and Supplementary Fig. 8). **a**, Sorted per-query sensitivity up to the first false positive (*n* = 4,830; default icarus search mean 0.845, --exhaustive 0.844, LoL-align 0.843). **b**, Macro-averaged precision-recall curves under one global threshold (area under the precision-recall curve (AUPRC): 0.745 for --exhaustive, 0.744 for default icarus search and 0.704 for LoL-align probability; raw LoL-scores depend on query length and are omitted). **c**, Mean sensitivity (left) and macro-averaged AUPRC (right) with 95% query bootstrap CIs (*n* = 4,830; open bar marks unnormalized raw LoL-score AUPRC 0.522). Default icarus search (0.845) shows no significant difference from --exhaustive (0.844) across queries or the 238 fold groups. **d**, Ranked mean sensitivity (95% query bootstrap CIs) on the 300-query subset (*n* = 261 with a homolog), adding five slower aligners (daggers).

**Extended Data Fig. 5.**
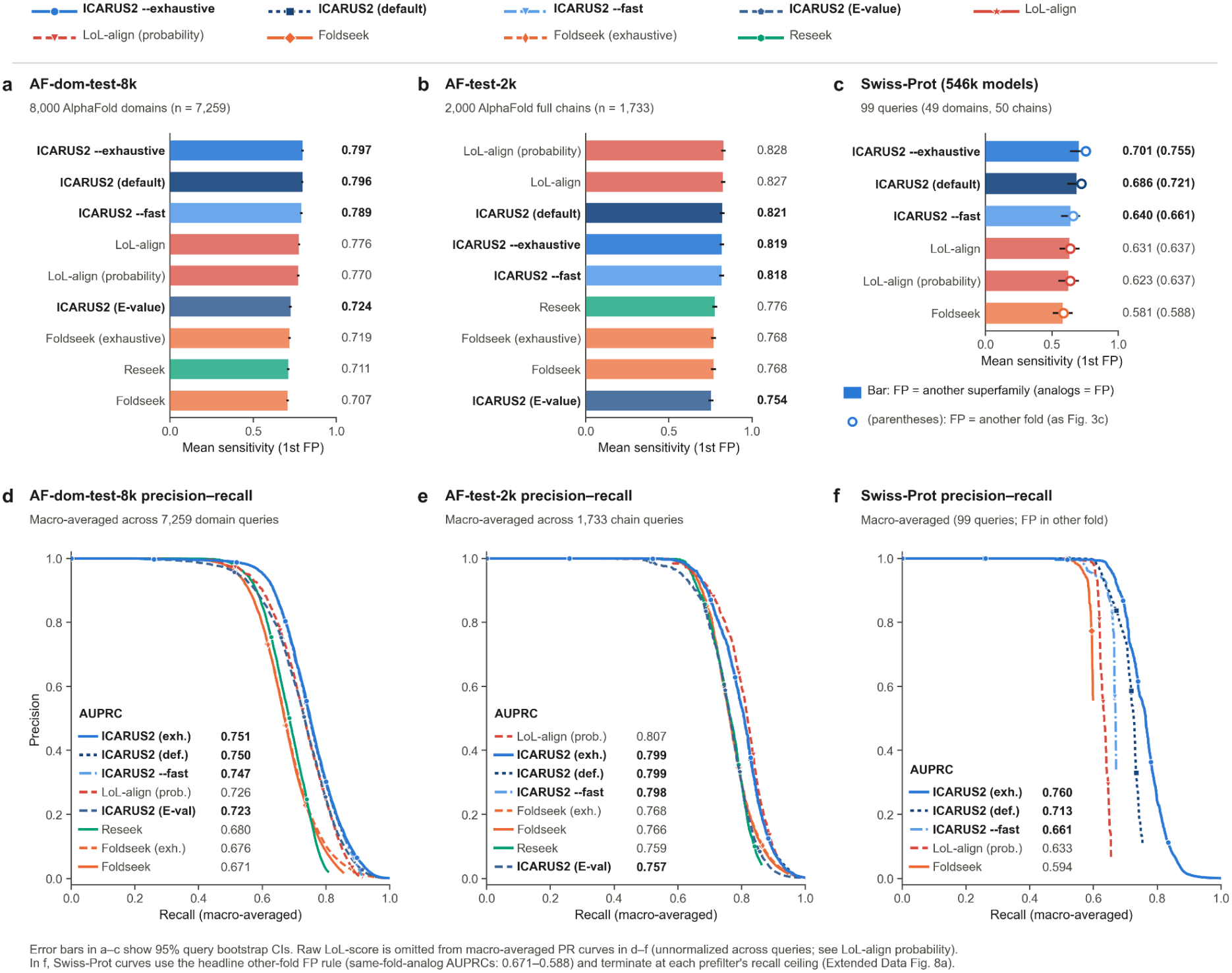
Strictly pairwise independent evaluation on held-out AlphaFold models (AF-dom-test-8k and AF-test-2k) and full Swiss-Prot search. Top panels (**a**-**c**) show strictly pairwise mean sensitivity up to the first false positive with 95% query bootstrap CIs (2,000 resamples; paired nonparametric tests in text; symmetric tree-reranking comparisons in Fig. 3d and Supplementary Fig. 8), and bottom panels (**d**-**f**) show macro-averaged precision-recall curves and AUPRC values. **a**,**d**, AF-dom-test-8k (8,000 AlphaFold domains, *n* = 7,259 with a homolog; sensitivity 0.797 for --exhaustive, 0.796 for default and 0.776 for LoL-align). **b**,**e**, AF-test-2k (2,000 full-length AlphaFold chains, *n* = 1,733 with a homolog; sensitivity 0.828 for LoL-align probability, 0.827 for LoL-align, 0.821 for default and 0.819 for --exhaustive). **c**,**f**, Proteome-scale search of *n* = 99 AlphaFold queries (49 domains, 50 chains) against 546,223 Swiss-Prot models scored over 99,204 annotated targets (LoL-align sensitivity 0.631 analog-as-false-positive, 0.637 other-fold; LoL-align probability AUPRC 0.633 versus 0.713 for default and 0.760 for --exhaustive ICARUS2). In **a**, **b** and filled bars of **c**, same-fold non-homologous analogs count as false positives; open circles and parenthesized values in **c** and curves in **f** define false positives as other folds (recall ceilings in **f** match prefilter retention in Extended Data Fig. 8a). Residues with pLDDT < 70 are masked for all tools.

**Extended Data Fig. 6.**
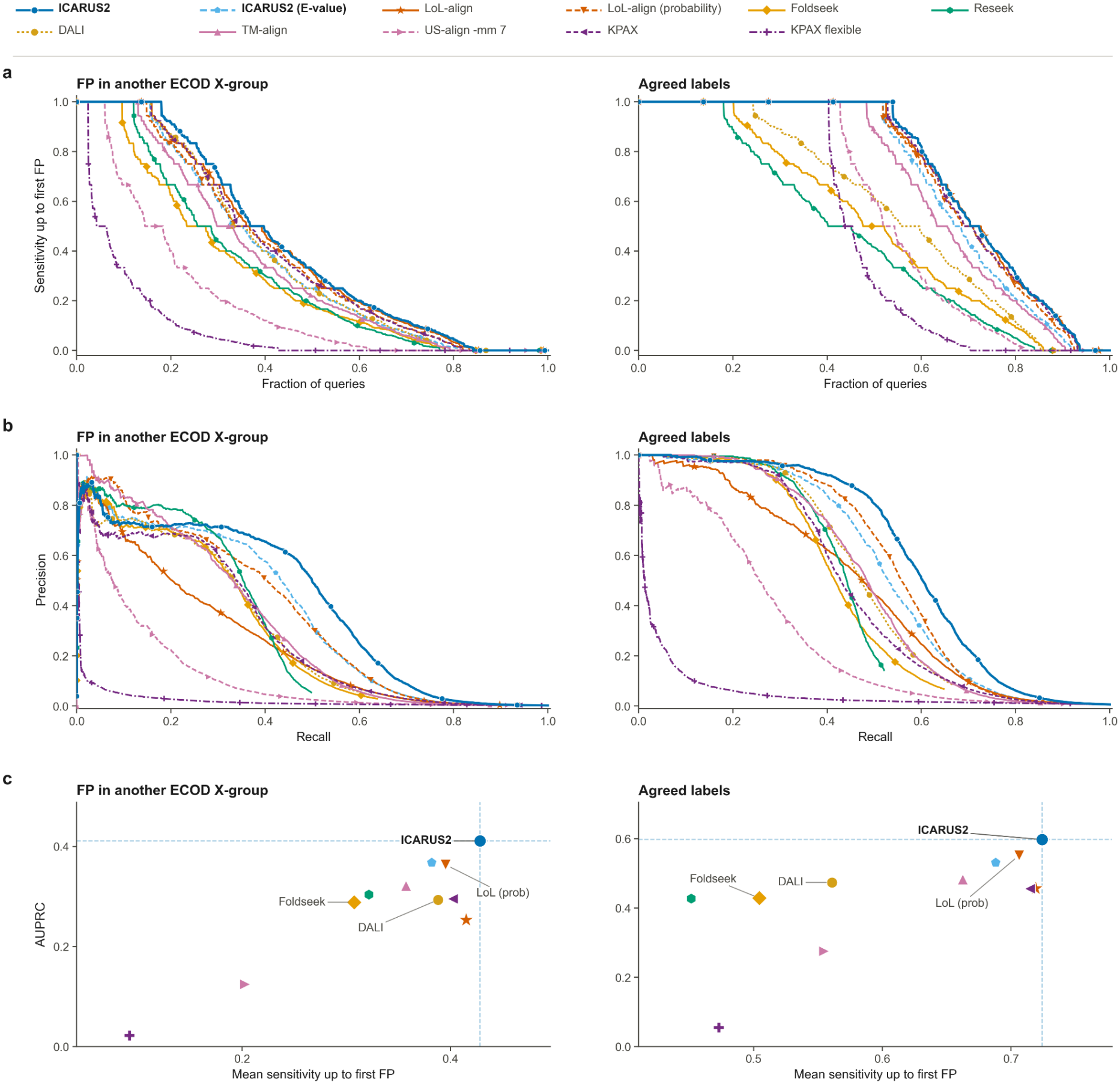
Strictly pairwise homology search on post-2025 PDB domains (PDB-2025). All-against-all pairwise comparison of 1,877 ECOD domains from PDB entries released from 2025 onwards (*n* = 1,610 queries with a homolog, and *n* = 1,591 under agreed CATH, SCOP and ECOD annotations). True positives share an ECOD H-group on a distinct PDB chain, and false positives belong to a different ECOD X-group. Panels show sorted per-query sensitivity up to the first false positive (**a**), macro-averaged precision-recall curves (**b**) and AUPRC versus mean sensitivity (**c**; dashed crosshairs mark pairwise ICARUS2 at sensitivity 0.428 and AUPRC 0.411 overall, and 0.724 and 0.598 on agreed labels). Pairwise ICARUS2 significantly outperforms LoL-align across all domains (0.428 versus 0.415, +1.3 pp, *q* = 4.9 × 10^−5^) and is tied statistically on agreed-label pairs (0.724 versus 0.719). Symmetric UPGMA tree-reranking comparisons across all tools are shown in Fig. 3d and Supplementary Fig. 8; Supplementary Fig. 2 reports the 300-query subset including FATCAT.

**Extended Data Fig. 7.**
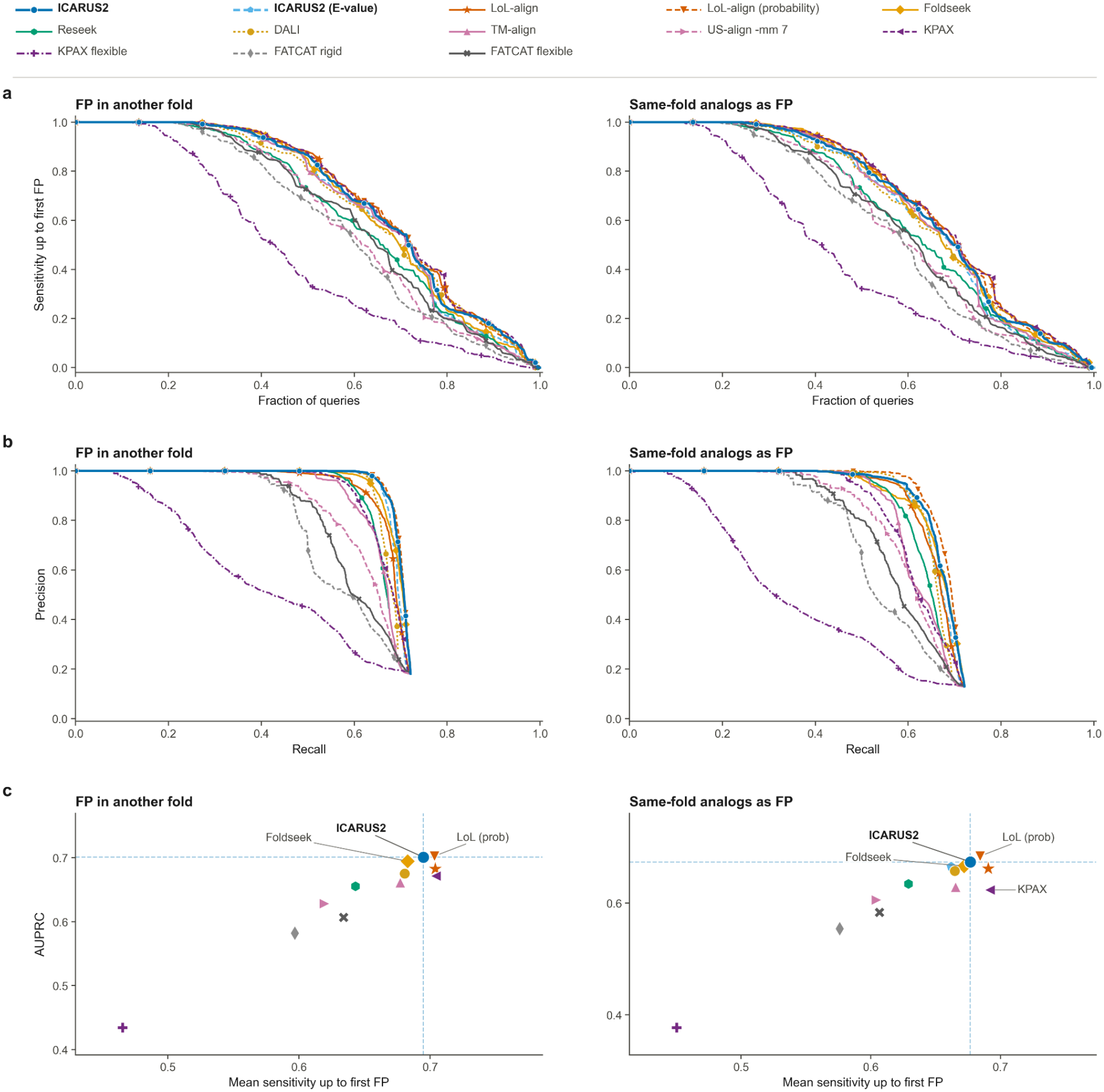
Reranking of Foldseek candidates on AlphaFold queries. Search of 200 queries (100 full-length chains and 100 domains, *n* = 199 with a homolog) against 99,204 annotated Swiss-Prot AlphaFold models, where every program reranks the identical 166,796 candidate pairs proposed by Foldseek (up to 2,000 per query, 0.72 mean homolog recall ceiling). False positives are defined either as other folds (left) or as other superfamilies including non-homologous same-fold analogs (right), following Extended Data Fig. 6 across sorted per-query sensitivity (**a**), macro-averaged precision-recall curves (**b**) and AUPRC versus mean sensitivity with dashed crosshairs on ICARUS2 (**c**). Under the different-fold rule (paired nonparametric tests), pairwise ICARUS2 (0.695) shows no significant difference from LoL-align (0.704) or DALI (0.681), significantly exceeds Foldseek (0.683, +1.2 pp), TM-align (0.677, +1.7 pp) and Reseek (0.643, +5.2 pp), and trails KPAX (0.704, −1.0 pp) and LoL-align probability (0.703, −0.8 pp). When same-fold analogs count as false positives, ICARUS2 (0.677) matches LoL-align probability (0.684), Foldseek (0.672), TM-align (0.665) and DALI (0.665) statistically and trails KPAX (0.692, −1.5 pp) and LoL-align (0.691, −1.4 pp).

**Extended Data Fig. 8.**
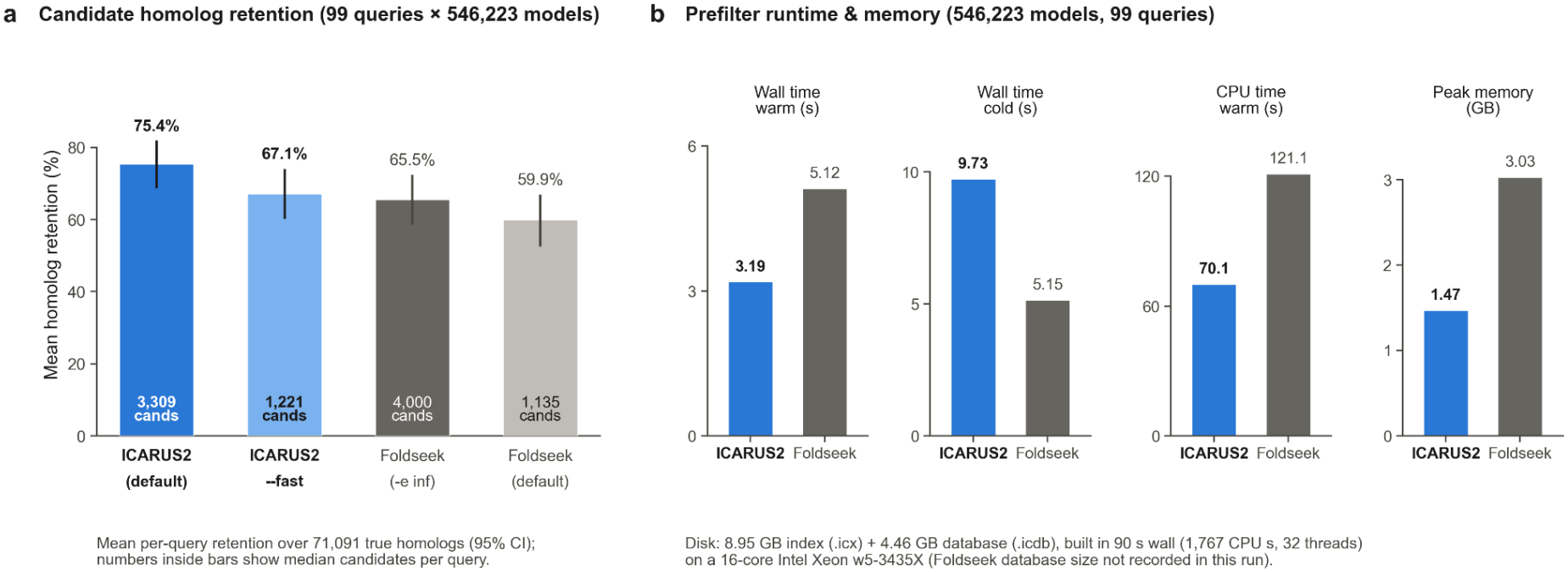
Homolog retention and prefiltering resources of the ICARUS2 constellation index and Foldseek. Evaluation of *n* = 99 AlphaFold queries against all 546,223 Swiss-Prot models on a dedicated 16-core (32-thread) Intel Xeon w5-3435X. **a**, Mean per-query retention of true homologs across 99,204 annotated targets with 95% percentile bootstrap CIs (2,000 resamples; paired nonparametric tests). Default icarus search retains 75.4% at a median of 3,309 candidates (+9.8 pp over Foldseek -s 9.5 -e inf --max-seqs 4000 at 65.5%, *q* = 2.3 × 10^−7^, and +15.5 pp over default Foldseek at 59.9%, *q* = 2.4 × 10^−10^), while --fast retains 67.1% at a median of 1,221 candidates (statistically matching Foldseek -e inf, +1.6 pp, *q* = 0.50, and +7.2 pp over default Foldseek at 1,135 candidates, *q* = 6.3 × 10^−4^). **b**, Standalone prefiltering runtime and peak RAM: cached in RAM, ICARUS2 runs in 3.19 s wall time (70.1 CPU-seconds, 1.47 GB RAM) versus 5.12 s (121.1 CPU-seconds, 3.03 GB RAM) for Foldseek (-s 9.5 --max-seqs 4000; uncached disk read: 9.73 versus 5.15 s; index size 8.95 GB .icx plus 4.46 GB .icdb, built in 90 s).

**Extended Data Fig. 9.**
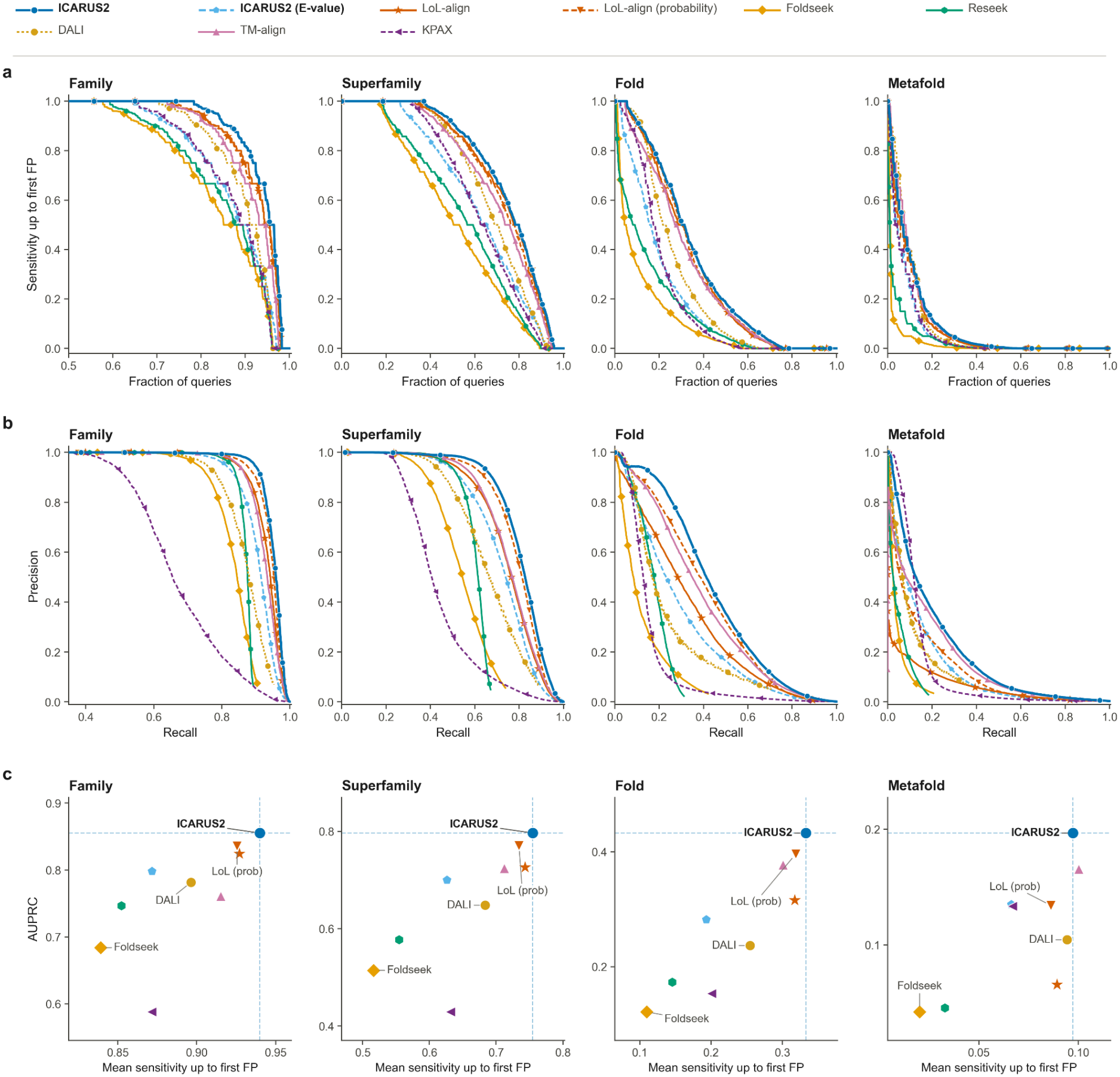
Strictly pairwise evaluation on the SCOPe40 benchmark under the consensus metafold rule. All *n* = 3,566 SCOPe40 domains possessing family, superfamily and fold relatives were searched pairwise against all 11,211 domains; false positives belong to another consensus metafold after merging 4- to 8-bladed β-propellers (SCOP folds b.66-b.70; *n* = 2,369 queries at the fourth metafold level). Panels show sorted per-query sensitivity (**a**), macro-averaged precision-recall curves (**b**; flexible KPAX omitted for scale at 0.347, 0.111 and 0.015) and AUPRC versus mean sensitivity (**c**; dashed crosshairs mark pairwise ICARUS2 at 0.940, 0.755, 0.333 and 0.097). Under standard per-fold SCOP boundaries, pairwise ICARUS2 reaches 0.923, 0.694 and 0.221 versus 0.913, 0.694 and 0.226 for LoL-align, while equal fold-group weighting yields no significant difference between pairwise ICARUS2 and LoL-align (Supplementary Fig. 4 and Supplementary Table 4; symmetric UPGMA tree-reranking comparisons on full SCOPe40 are shown in Fig. 3d and Supplementary Fig. 8).

**Extended Data Fig. 10.**
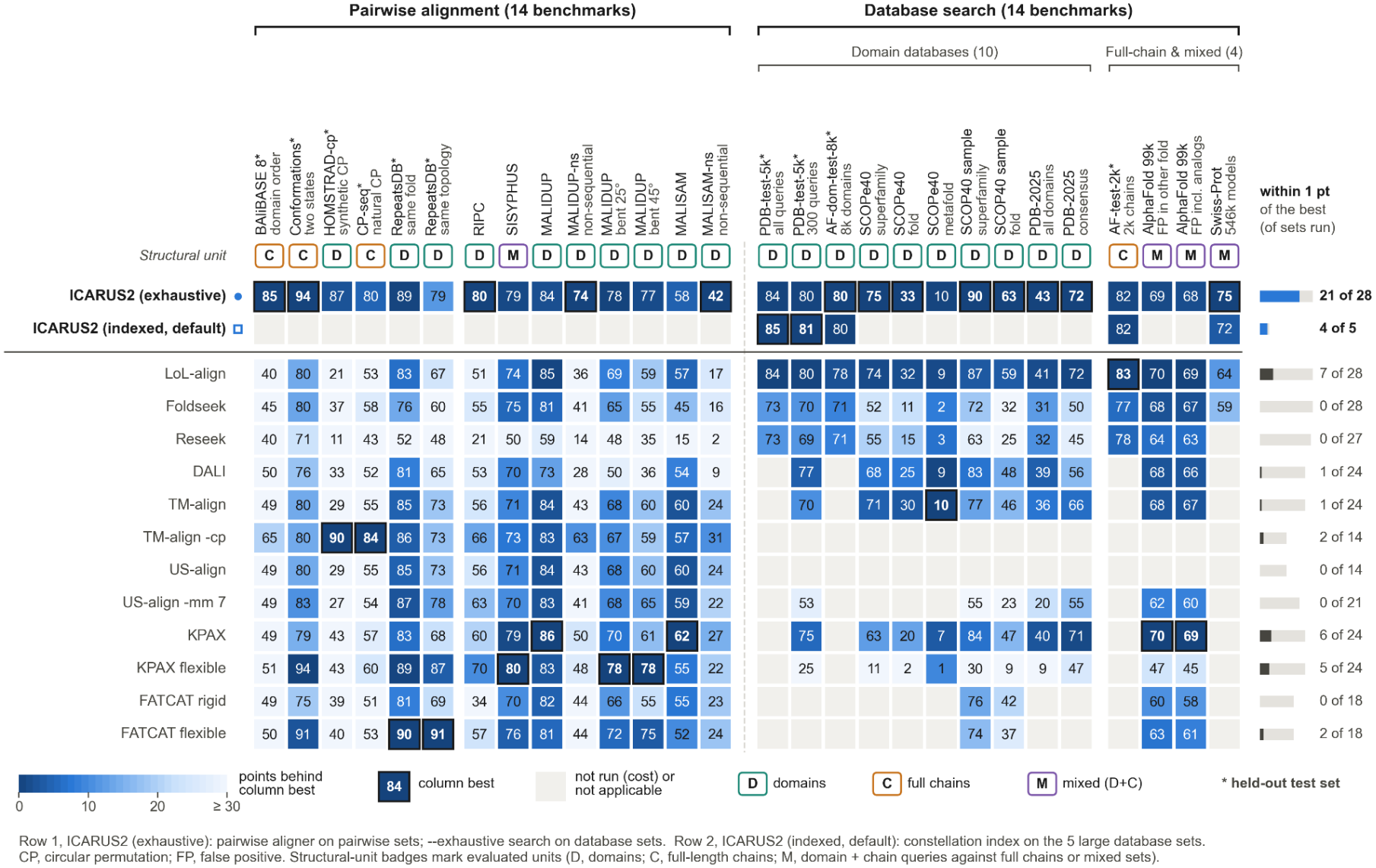
Overview of accuracy across 28 pairwise-alignment, repeat-protein and database-search benchmarks. Matrix of 15 method configurations (rows) across 14 pairwise-alignment benchmarks (left: 12 curated reference-pair recovery sets in % plus same-fold, *n* = 708, and cross-fold, *n* = 481, RepeatsDB repeat-unit sets) and 14 database-search benchmarks (right: mean sensitivity up to the first false positive ×100 across 10 domain and 4 full-chain or mixed sets). Asterisks mark held-out test benchmarks excluded from parameter selection, and top badges classify benchmarks into domains (D), full-length chains (C) or mixed (M). Cell shading tracks distance behind the column leader (bold borders mark column maxima within 1 point; blank cells, omitted or inapplicable runs). Row 1 (ICARUS2 (exhaustive)) reports pairwise alignment and --exhaustive search (first or within 1 point on 21 of 28 sets, versus 7 of 28 for LoL-align), and Row 2 (ICARUS2 (indexed, default)) reports default indexed icarus search on the five large search benchmarks (4 of 5 within 1 point).

## References

1. Jumper, J. et al. Highly accurate protein structure prediction with AlphaFold. Nature 596, 583–589 (2021).

2. Varadi, M. et al. AlphaFold Protein Structure Database in 2024: providing structure coverage for over 214 million protein sequences. Nucleic Acids Res. 52, D368–D375 (2024).

3. Lin, Z. et al. Evolutionary-scale prediction of atomic-level protein structure with a language model. Science 379, 1123–1130 (2023).

4. Candido, S. et al. Language modeling materializes a world model of protein biology. Preprint at *bioRxiv* 10.64898/2026.06.03.729735 (2026).

5. Barrio-Hernandez, I. et al. Clustering predicted structures at the scale of the known protein universe. Nature 622, 637–645 (2023).

6. van Kempen, M. et al. Fast and accurate protein structure search with Foldseek. Nat. Biotechnol. 42, 243–246 (2024).

7. Reifenrath, L. et al. LoL-align: sensitive and fast probabilistic protein structure alignment. Nat. Methods 10.1038/s41592-026-03249-w (2026).

8. Müller, C. W., Schlauderer, G. J., Reinstein, J. & Schulz, G. E. Adenylate kinase motions during catalysis: an energetic counterweight balancing substrate binding. Structure 4, 147–156 (1996).

9. Ke, H.-M., Lipscomb, W. N., Cho, Y. & Honzatko, R. B. Complex of *N*-phosphonacetyl-L-aspartate with aspartate carbamoyltransferase: X-ray refinement, analysis of conformational changes and catalytic and allosteric mechanisms. J. Mol. Biol. 204, 725–747 (1988).

10. Lipscomb, W. N. & Kantrowitz, E. R. Structure and mechanisms of *Escherichia coli* aspartate transcarbamoylase. Acc. Chem. Res. 45, 444–453 (2012).

11. Zhang, J. et al. Mechanism of folding chamber closure in a group II chaperonin. Nature 463, 379–383 (2010).

12. Xu, Z., Horwich, A. L. & Sigler, P. B. The crystal structure of the asymmetric GroEL-GroES-(ADP)_7_ chaperonin complex. Nature 388, 741–750 (1997).

13. Schmidt, H., Zalyte, R., Urnavicius, L. & Carter, A. P. Structure of human cytoplasmic dynein-2 primed for its power stroke. Nature 518, 435–438 (2015).

14. Yang, X. et al. Structure deformation and curvature sensing of PIEZO1 in lipid membranes. Nature 604, 377–383 (2022).

15. Gerstein, M., Lesk, A. M. & Chothia, C. Structural mechanisms for domain movements in proteins. Biochemistry 33, 6739–6749 (1994).

16. Weiner, J. & Bornberg-Bauer, E. Evolution of circular permutations in multidomain proteins. Mol. Biol. Evol. 23, 734–743 (2006).

17. Bliven, S. & Prlić, A. Circular permutation in proteins. PLoS Comput. Biol. 8, e1002445 (2012).

18. Zhang, Y. & Skolnick, J. TM-align: a protein structure alignment algorithm based on the TM-score. Nucleic Acids Res. 33, 2302–2309 (2005).

19. Zhang, C., Shine, M., Pyle, A. M. & Zhang, Y. US-align: universal structure alignments of proteins, nucleic acids, and macromolecular complexes. Nat. Methods 19, 1109–1115 (2022).

20. Holm, L. Dali server: structural unification of protein families. Nucleic Acids Res. 50, W210–W215 (2022).

21. Ye, Y. & Godzik, A. Flexible structure alignment by chaining aligned fragment pairs allowing twists. Bioinformatics 19, ii246–ii255 (2003).

22. Ritchie, D. W., Ghoorah, A. W., Mavridis, L. & Venkatraman, V. Fast protein structure alignment using Gaussian overlap scoring of backbone peaks. Bioinformatics 28, 1274–1281 (2012).

23. Edgar, R. C. Protein structure alignment by Reseek improves sensitivity to remote homologs. Bioinformatics 40, btae687 (2024).

24. Edgar, R. C. & Sahakyan, H. Statistical significance of protein structure alignments. Nat. Commun. 10.1038/s41467-026-79924-5 (2026).

25. Gilchrist, C. L. M., Mirdita, M. & Steinegger, M. Multiple protein structure alignment at scale with FoldMason. Science 391, 485–488 (2026).

26. Cretin, G. et al. ICARUS: flexible protein structural alignment based on Protein Units. Bioinformatics 39, btad459 (2023).

27. Gelly, J.-C., de Brevern, A. G. & Hazout, S. ‘Protein Peeling’: an approach for splitting a 3D protein structure into compact fragments. Bioinformatics 22, 129–133 (2006).

28. Gelly, J.-C. & de Brevern, A. G. Protein Peeling 3D: new tools for analyzing protein structures. Bioinformatics 27, 132–133 (2011).

29. Zhang, Y. & Skolnick, J. Scoring function for automated assessment of protein structure template quality. Proteins 57, 702–710 (2004).

30. Levitt, M. Molecular dynamics of native protein. II. Analysis and nature of motion. J. Mol. Biol. 168, 621–657 (1983).

31. Havel, T. F. The sampling properties of some distance geometry algorithms applied to unconstrained polypeptide chains: a study of 1830 independently computed conformations. Biopolymers 29, 1565–1585 (1990).

32. Mizuguchi, K., Deane, C. M., Blundell, T. L. & Overington, J. P. HOMSTRAD: a database of protein structure alignments for homologous families. Protein Sci. 7, 2469–2471 (1998).

33. Cheng, H., Kim, B.-H. & Grishin, N. V. MALIDUP: a database of manually constructed structure alignments for duplicated domain pairs. Proteins 70, 1162–1166 (2008).

34. Cheng, H., Kim, B.-H. & Grishin, N. V. MALISAM: a database of structurally analogous motifs in proteins. Nucleic Acids Res. 36, D211–D217 (2008).

35. Andreeva, A., Prlić, A., Hubbard, T. J. P. & Murzin, A. G. SISYPHUS: structural alignments for proteins with non-trivial relationships. Nucleic Acids Res. 35, D253–D259 (2007).

36. Mayr, G., Domingues, F. S. & Lackner, P. Comparative analysis of protein structure alignments. BMC Struct. Biol. 7, 50 (2007).

37. Ellaway, J. I. J. et al. Identifying protein conformational states in the Protein Data Bank: toward unlocking the potential of integrative dynamics studies. Struct. Dyn. 11, 034701 (2024).

38. Bahr, A., Thompson, J. D., Thierry, J.-C. & Poch, O. BAliBASE (Benchmark Alignment dataBASE): enhancements for repeats, transmembrane sequences and circular permutations. Nucleic Acids Res. 29, 323–326 (2001).

39. Lo, W.-C., Lee, C.-C., Lee, C.-Y. & Lyu, P.-C. CPDB: a database of circular permutation in proteins. Nucleic Acids Res. 37, D328–D332 (2009).

40. Minami, S., Sawada, K. & Chikenji, G. MICAN: a protein structure alignment algorithm that can handle multiple-chains, inverse alignments, Cα only models, alternative alignments, and non-sequential alignments. BMC Bioinformatics 14, 24 (2013).

41. Clementel, D., et al. RepeatsDB in 2025: expanding annotations of structured tandem repeats proteins on AlphaFoldDB. Nucleic Acids Res. 53, D575–D581 (2025).

42. Fox, N. K., Brenner, S. E. & Chandonia, J.-M. SCOPe: Structural Classification of Proteins - extended, integrating SCOP and ASTRAL data and classification of new structures. Nucleic Acids Res. 42, D304–D309 (2014).

43. Cheng, H. et al. ECOD: an evolutionary classification of protein domains. PLoS Comput. Biol. 10, e1003926 (2014).

44. Ghouzam, Y., Postic, G., de Brevern, A. G. & Gelly, J.-C. Improving protein fold recognition with hybrid profiles combining sequence and structure evolution. Bioinformatics 31, 3782–3789 (2015).

45. Sillitoe, I. et al. CATH: increased structural coverage of functional space. Nucleic Acids Res. 49, D266–D273 (2021).

46. Paysan-Lafosse, T., et al. InterPro in 2022. Nucleic Acids Res. 51, D418–D427 (2023).

47. Dong, R., Peng, Z., Zhang, Y. & Yang, J. mTM-align: an algorithm for fast and accurate multiple protein structure alignment. Bioinformatics 34, 1719–1725 (2018).

48. Mariani, V., Biasini, M., Barbato, A. & Schwede, T. lDDT: a local superposition-free score for comparing protein structures and models using distance difference tests. Bioinformatics 29, 2722–2728 (2013).

49. Polekhina, G., Board, P. G., Gali, R. R., Rossjohn, J. & Parker, M. W. Molecular basis of glutathione synthetase deficiency and a rare gene permutation event. EMBO J. 18, 3204–3213 (1999).

50. Kim, W. et al. Rapid and sensitive protein complex alignment with Foldseek-Multimer. Nat. Methods 22, 469–472 (2025).

51. Levy, E. D., Pereira-Leal, J. B., Chothia, C. & Teichmann, S. A. 3D Complex: a structural classification of protein complexes. PLoS Comput. Biol. 2, e155 (2006).

52. Kerfeld, C. A. et al. Protein structures forming the shell of primitive bacterial organelles. Science 309, 936–938 (2005).

53. Crowley, C. S., Sawaya, M. R., Bobik, T. A. & Yeates, T. O. Structure of the PduU shell protein from the Pdu microcompartment of *Salmonella*. Structure 16, 1324–1332 (2008).

54. Kolodziej, A. R., Abulnaga, S. M. & Ovchinnikov, S. Systematic discovery of circular permutations across the protein universe using CIRPIN. Proc. Natl Acad. Sci. USA 123, e2605178123 (2026).

55. Iyer, M., Jaroszewski, L., Sedova, M. & Godzik, A. What the Protein Data Bank tells us about the evolutionary conservation of protein conformational diversity. Protein Sci. 31, e4325 (2022).

56. Vonrhein, C., Schlauderer, G. J. & Schulz, G. E. Movie of the structural changes during a catalytic cycle of nucleoside monophosphate kinases. Structure 3, 483–490 (1995).

57. Kabsch, W. & Sander, C. Dictionary of protein secondary structure: pattern recognition of hydrogen-bonded and geometrical features. Biopolymers 22, 2577–2637 (1983).

58. Horn, B. K. P. Closed-form solution of absolute orientation using unit quaternions. J. Opt. Soc. Am. A 4, 629–642 (1987).

59. Theobald, D. L. Rapid calculation of RMSDs using a quaternion-based characteristic polynomial. Acta Crystallogr. A 61, 478–480 (2005).

60. Koenker, R. & Bassett, G. Regression quantiles. Econometrica 46, 33–50 (1978).

61. Pickands, J. Statistical inference using extreme order statistics. Ann. Stat. 3, 119–131 (1975).

62. Wood, S. N. Generalized Additive Models: An Introduction with R 2nd edn (Chapman and Hall/CRC, 2017).

63. Wang, A. An industrial-strength audio search algorithm. In Proc. 4th International Conference on Music Information Retrieval 7–13 (ISMIR, 2003).

64. Nussinov, R. & Wolfson, H. J. Efficient detection of three-dimensional structural motifs in biological macromolecules by computer vision techniques. Proc. Natl Acad. Sci. USA 88, 10495–10499 (1991).

65. Park, J., Teichmann, S. A., Hubbard, T. & Chothia, C. Intermediate sequences increase the detection of homology between sequences. J. Mol. Biol. 273, 349–354 (1997).

66. Altschul, S. F. et al. Gapped BLAST and PSI-BLAST: a new generation of protein database search programs. Nucleic Acids Res. 25, 3389–3402 (1997).

67. Broder, A. Z. On the resemblance and containment of documents. In Proc. Compression and Complexity of Sequences 21–29 (IEEE, 1997).

68. Henikoff, S. & Henikoff, J. G. Amino acid substitution matrices from protein blocks. Proc. Natl Acad. Sci. USA 89, 10915-10919 (1992).

69. Remmert, M., Biegert, A., Hauser, A. & Söding, J. HHblits: lightning-fast iterative protein sequence searching by HMM-HMM alignment. Nat. Methods 9, 173–175 (2012).

70. Efron, B. & Tibshirani, R. J. An Introduction to the Bootstrap (Chapman & Hall/CRC, 1993).

71. Li, Z., Jaroszewski, L., Iyer, M., Sedova, M. & Godzik, A. FATCAT 2.0: towards a better understanding of the structural diversity of proteins. Nucleic Acids Res. 48, W60–W64 (2020).

