## Supplementary Information for "Universal proteome-scale protein structure alignment with ICARUS2"

[1]Université Paris Cité and Université de la Réunion, INSERM, EFS, BIGR U1134, DSIMB Bioinformatics Team, F-75015 Paris, France. ✉ e-mail: jean-christophe.gelly@u-pariscite.fr, gabriel.cretin@u-pariscite.fr

All results, commands, algorithms and equations below correspond to ICARUS2 (v2.21.0).

### Contents

Supplementary Note 1 | Benchmark design and separation of training and evaluation data

Supplementary Note 2 | The pairwise engine

Supplementary Note 3 | Why a flexible score must not rank a search

Supplementary Note 4 | E-values

Supplementary Note 5 | The probability of homology

Supplementary Note 6 | The index

Supplementary Note 7 | Default search level and database family tree

Supplementary Note 8 | Speed, GPUs and distributed execution

Supplementary Note 9 | Multiple alignment

Supplementary Note 10 | Worked pairs and proteome-scale screen

Supplementary Note 11 | Reproducibility and benchmark separation

Supplementary Note 12 | Limitations

Supplementary Figures 1-8

Supplementary Tables 1-12 (Supplementary Tables 6, 8 and 12 inline; Supplementary Tables 9-11 inline in Supplementary Notes 2, 4 and 7; multi-page Supplementary Tables 1-5 and 7 plus Paired_Pvalues_FDR in Supplementary_Tables.xlsx)

### Supplementary Note 1 | Benchmark design and separation of training and evaluation data

To avoid overstating accuracy through overlap of training and evaluation sets, we recorded the exact role of every dataset across ICARUS2 and competing methods (Supplementary Table 8). Benchmarks fall into three disjoint categories. Held-out test sets contributed zero parameters or design choices. Standard development sets were used only to fit the per-body chance-penalty multiplier and verify the 3-Å body-merging threshold. Community and model-selection sets either entered the development of competing tools or guided selection among candidate models of the probability of homology.

#### Independent test datasets

We constructed three held-out benchmarks of database search excluded from all parameter fitting and selection of models. PDB-test-5k comprises 5,544 experimental domains from PDB folds absent throughout the development of ICARUS2 (4,830 queries with at least one homolog, plus a 300-query subset of 261 queries with a homolog on which slower coordinate aligners also ran). Every domain carries curated annotations in CATH, SCOPe and ECOD, excludes all domains and parent chains of SCOP40, and shares <40% sequence identity with any domain of the training pool or AlphaFold benchmark query. Two complementary test sets drawn from AlphaFold models of Swiss-Prot cover 8,000 domains (AF-dom-test-8k, 7,259 with a homolog) and 2,000 full-length chains (AF-test-2k, 1,733 with a homolog).

True positives are pairs sharing an annotation at the superfamily or homology level without disagreement across classifications. False positives are pairs placed in different superfamilies by at least two classifications, so non-homologous analogs of the same fold count as false positives. Confidence intervals use 2,000 bootstrap resamples across queries and across fold groups. Because of runtime (~99 CPU-hours on the 300-query subset alone), FATCAT was omitted on PDB-test-5k, AF-dom-test-8k and AF-test-2k, and TM-align, DALI, KPAX and US-align were omitted on AF-dom-test-8k and AF-test-2k. Full results appear in Supplementary Table 5.

An unlabelled pool of 100,000 models of Swiss-Prot used to size budgets of candidates and ordering of intermediate hits for default indexed search overlapped partially with the AlphaFold test sets. It included 478 of the 2,000 chains of AF-test-2k and parent models of 1,805 of the 8,000 domains of AF-dom-test-8k (1,315 distinct models), plus 6 domains from 5 distinct proteins in the 200 tuning queries (none overlapping the 100,000-model pool; 0 chains of AF-test-2k appeared in the 200 tuning queries). Because tuning measured only retention of hits relative to exhaustive ICARUS2 without structural labels, exhaustive ICARUS2 and competing tools are unaffected, whereas default indexed search on the full AlphaFold sets is not strictly disjoint from unlabelled tuning structures. Re-evaluating strictly disjoint subsets excluding all overlapping structures—$n$ = 1,522 chains of AF-test-2k (1,314 scored queries against the full database; 1,258 when removing overlaps from both queries and targets) and $n$ = 6,195 pool-disjoint / 6,189 strictly disjoint domains of AF-dom-test-8k (5,618 scored queries; 5,475 excluding overlaps from both queries and targets)—confirms zero tuning bias (Supplementary Table 4, Control 1). On AF-dom-test-8k, default `icarus search` reaches 0.7943 on strictly disjoint queries and 0.7959 with overlaps removed from both queries and targets (versus 0.7956 full), maintaining an unchanged +1.96 to +1.97 pp lead over LoL-align (0.7746 and 0.7763; significant across both queries and fold groups). On AF-test-2k, default `icarus search` moves from 0.8215 (full) to 0.8163 (disjoint queries) and 0.8161 (disjoint queries and targets), matching the uniform −0.5 pp shift seen across untouched baselines (`ICARUS2 --exhaustive` 0.8188 to 0.8137; LoL-align 0.8267 to 0.8222; Foldseek 0.7685 to 0.7623; Reseek 0.7762 to 0.7704). Direct two-sample tests comparing the `default − exhaustive` gap between overlapping and strictly disjoint queries are null on both sets (AF-test-2k: +0.06 pp, 95% CI −0.27 to +0.44 pp, Mann-Whitney $P = 0.358$; AF-dom-test-8k: +0.02 pp, 95% CI −0.33 to +0.34 pp, $P = 0.773$).

Searches on PDB-test-5k, AF-dom-test-8k, AF-test-2k and Swiss-Prot evaluate each query against the rest of its collection under fixed parameters. LoL-align realigned candidates from Foldseek (`-e inf --max-seqs 4000` on Swiss-Prot; `-e inf --max-seqs 2000` on AF-dom-test-8k and AF-test-2k), and Foldseek masked residues with pLDDT < 70 via `--mask-bfactor-threshold 70`. Each family tree of a collection was tested identically across ICARUS2 and competing aligners both with queries inside the tree and, on stratified held-out subsets, with queries excluded from the collection and its tree (Supplementary Note 7, Supplementary Fig. 8 and Supplementary Table 11).

#### The consensus metafold rule

SCOP, CATH and DALI often place boundaries of folds differently inside continuous structural superfolds. Ghouzam et al.[1] grouped folds agreed upon across all three classifications into consensus metafolds, including TIM barrels, Rossmann-like folds, β-propellers and immunoglobulin-like β-sandwiches. That mapping left the 4- to 8-bladed β-propellers (SCOP folds b.66-b.70) split across single-fold metafolds (b.66-b.69) and unmapped b.70. Because the HHblits benchmark treats these propellers as probable homologs and cross-blade matches otherwise create artificial low-recall dips in fold-level precision-recall curves, we merged b.66-b.70 into one metafold for every tool.

Under this merged map, 534 of the 1,194 folds of SCOPe40 belong to a metafold, 18 metafolds unite two or more folds of SCOPe40 (5,110 of 11,211 domains), and 2,369 of 3,566 queries have a relative in another fold of their metafold (17 metafolds). Our primary evaluation of SCOP treats hits between distinct folds of the same metafold as neutral at the family, superfamily and fold levels. This matches how the scripts of LoL-align treat cross-superfamily hits inside one fold as neutral at the superfamily level and reproduces published values whenever an empty metafold table is passed. Under standard per-fold boundaries of SCOP (where any hit outside the exact fold of the query is a false positive; Supplementary Table 4), pairwise ICARUS2 reaches 0.923, 0.694 and 0.221 across family, superfamily and fold levels. It exceeds LoL-align at the family level (0.913, +0.9 pp, statistically significant), matches LoL-align at the superfamily (0.694) and fold (0.226) levels while trailing LoL-align probability at the fold level (0.231, −1.0 pp, statistically significant), and under symmetric UPGMA family-tree reranking of the full 11,211-domain SCOPe40 graph, every aligner gains substantially: ICARUS2 + own tree reaches 0.949, 0.807 and 0.391 across family, superfamily and strict fold levels versus 0.934-0.940, 0.769-0.789 and 0.305-0.353 for LoL-align + own tree, 0.940, 0.791 and 0.346 for TM-align + own tree, 0.918, 0.776 and 0.289 for DALI + own tree, and 0.872-0.933, 0.608-0.729 and 0.144-0.205 for Foldseek + own tree (at the strict fold level, ICARUS2 + own tree leads two-stage LoL-align + own tree by +3.9 pp and TM-align + own tree by +4.5 pp per query, both $P \leq 3.7 \times 10^{-17}$, while fold-group cluster tests tie at $P = 0.12$ and $P = 0.11$; Supplementary Fig. 8 and Supplementary Table 4, Control 3).

#### Reproduction of the LoL-align study

Using the original scripts and per-fold boundaries of SCOP from the LoL-align study, our runs of LoL-align exceed DALI by +4.9 pp (+7.5% relative; +7.3% originally) and TM-align by +5.7 pp (+9.0% relative; +9.9% originally) in mean sensitivity at the superfamily level, and by +0.080 (+13.7% relative; +14.5% originally) and +0.022 (+3.4% relative; +2.3% originally) in area under the precision-recall curve.

#### Equal weighting across structural groups

Because populous folds dominate unweighted averages on SCOP (immunoglobulins and TIM barrels supply 230 and 308 of the 3,566 queries of SCOPe40), we also weighted each query by the inverse size of its group across 703 families, 240 superfamilies, 92 folds and 17 metafolds, with bootstrap intervals resampling groups first and queries within groups (Supplementary Fig. 4). Pairwise ICARUS2 reaches group-weighted sensitivities of 0.942, 0.769, 0.280 and 0.105 across the four levels versus 0.933, 0.756, 0.263 and 0.108 for LoL-align. Paired differences (+0.9, +1.3, +1.7 and −0.3 pp) are not statistically significant at any level, whereas pairwise ICARUS2 significantly exceeds Foldseek, Reseek, DALI, TM-align and KPAX across family, superfamily and fold levels (Supplementary Table 4). At the fold level, the group-weighted precision-recall AUC of pairwise ICARUS2 (0.282) exceeds those of LoL-align probability (0.248, +0.034), TM-align (0.234, +0.048) and raw LoL-align (0.162, +0.120). Under symmetric UPGMA family-tree reranking of SCOPe40, group-weighted sensitivity rises across all aligners: ICARUS2 + own tree reaches 0.957, 0.824, 0.415 and 0.164 across family, superfamily, fold and metafold levels, statistically matching TM-align + own tree (0.956, 0.825, 0.409 and 0.166; fold difference +0.6 pp, Wilcoxon $P = 0.73$) while significantly exceeding LoL-align + own tree (group-weighted fold 0.329-0.345; +7.0 to +8.6 pp, all global Benjamini-Hochberg $q \leq 0.0023$), DALI + own tree (0.334;

+8.2 pp, $q = 1.5 \times 10^{-4}$) and Foldseek + own tree (0.170-0.257; Supplementary Fig. 8 and Supplementary Table 4, Control 3). On the 250-query sample of SCOP40, group-weighted sensitivity of pairwise ICARUS2 reaches 0.970, 0.929 and 0.565 versus 0.968, 0.902 and 0.556 for LoL-align. It exceeds LoL-align at the superfamily level (+2.7 pp, statistically significant) with no statistically significant difference at the family and fold levels (Supplementary Fig. 6).

#### Score ties

Because DALI rounds Z-scores to one decimal place, breaking ties of score in favour of the false positive (applied to all tools in the SCOP scripts) lowers superfamily sensitivity of DALI from 0.652 (half-weight ties) to 0.646. Continuous scores of ICARUS2 and LoL-align vary by at most ±0.0001.

#### Independence of the homology-model training pool

All domains of SCOPe40, and all PDB domains sharing ≥40% sequence identity over ≥80% coverage with a domain of SCOPe40, were excluded from the 19,574 PDB domains used to fit the strict, twilight and sequence-fallback models of ICARUS2 (Supplementary Note 5). Even so, distant homologs remained, and 44-59% of domains of the training set share a CATH topology or ECOD X-group with SCOPe40. In addition, the quantile regression of the per-body chance penalty (Online Methods, equation (6)) was fitted on pairs of SCOP40 domains from different folds, and competing search tools also used SCOP40 during development (LoL-align for its homology graph and calibration, Foldseek for training the 3Di alphabet, and Reseek for calibration of significance). PDB-test-5k removes fold-level overlap altogether, and on those unseen folds pairwise ICARUS2 matches LoL-align.

### Supplementary Note 2 | The pairwise engine

This note details the pairwise engine summarized in Online Methods (equations (1)-(7)), which underlies `icarus align`, `icarus pairs`, `icarus search` and the pairwise steps of `icarus msa` (Supplementary Note 9). Constants of the engine appear in Supplementary Table 9.

#### Notation and overview

**Summary of principal mathematical symbols used across Online Methods and Supplementary Notes 2-9.** Local summation indices and equation-specific auxiliary constants are defined inline where introduced.

| Symbol | Meaning | Scope / notes |
| --- | --- | --- |
| $L$; $L_q$, $L_t$ | Chain residue count; moved query and fixed target lengths | Directed pairwise engine (Online Methods, Supplementary Notes 2 and 8) |
| $L_1$, $L_2$; $L_A$, $L_B$ | Undirected pair chain lengths ($L_1 \le L_2$ for symmetric nulls; member and template for `MSA_MODEL`) | E-values and homology model (Online Methods, Supplementary Notes 4 and 5) |
| $L_{\text{min}}$, $L_{\text{max}}$ | Shorter (min) and longer (max) chain lengths of a pair | Standardized across pairwise engine, E-values and homology features |
| $L_{\text{min,eff}}$ | Floored shorter length $\max(L_{\text{min}}, L_{\text{floor}})$ ($L_{\text{floor}} = 33$ | Log-barrier null normalization |

| | | |
|---|---|---|
| | pairwise / `MSA_SEED`, 41 `MSA_MODEL`) | (Online Methods, Supplementary Note 4) |
| $L_{\text{norm}}$ | Active TM-score normalization length ($L_{\min}$ default; $L_{\max}$ for $\text{TM}_{\text{conn}}$; smaller complex in `multimer`) | Kernel scale $d_0(L_{\text{norm}})$ and chance penalty |
| $L_u$; $L_x$, $L_M$ | Residue count of PU node $u$; MSA member $x$ and consensus template $M$ lengths | Pairwise engine (Supplementary Note 2) and MSA (Supplementary Note 9) |
| $x_i$, $y_j \in \mathbb{R}^3$ | 3D Cα coordinates of query residue $i$ and target residue $j$ (Å) | Pairwise engine (Online Methods, Supplementary Note 2) |
| $\psi(x) = Rx + t$ | Proper rigid transformation ($\det R = +1$, $t \in \mathbb{R}^3$) | Superpositions (Supplementary Note 2; distinct from basis $\phi$ and normal PDF $\varphi$) |
| $K(d; a)$ | Lorentzian TM-score kernel $[1 + (d/a)^2]^{-1}$ at distance scale $a$ (Å) | Scales $d_0(L_{\text{norm}})$, DP capture $d_s$ and voxel grid $a_g$ |
| $W$; $S_{\text{rigid}}$, $S_{\text{conn}}$ | Unnormalized kernel sum $W = \sum K(d; d_0)$; final rigid and connected E-value statistics ($S_{\text{rigid}} = W_{\text{rigid}}$, $S_{\text{conn}} = W_{\text{conn}}$) | Pairwise scoring and E-values (Online Methods, Supplementary Notes 2 and 4) |
| $\text{TM}_{\text{rigid}}$, $\text{TM}_{\text{flex}}$, $\text{TM}_{\text{conn}}$ | Rigid, multi-body flexible and chain-continuous connected TM-scores | Normalized by $L_{\min}$ (rigid/flex) or $L_{\max}$ (connected) |
| PI, CI | Protein Peeling partition index and mutual-information compaction index | PU hierarchy construction (Online Methods Eq. 3, Supplementary Eqs. 2-3) |
| $n_{\text{leaf}}$, $\mu_u$, $P$ | Retained PU leaf count (≤10), 10-bit leaf mask of node $u$, count of refined candidate placements | Exact bitmask assembly DP (Online Methods Eq. 7, Supplementary Eq. 12) |
| $c(s, L_{\text{norm}}, L_t)$, $J$ | Per-body chance penalty for an $s$-residue rigid group; penalized multi-body objective $J$ | Assembly objective (Online Methods Eq. 6, Supplementary Eq. 11) |
| $D$ | Target database size (number of structures / search space) | E-values, `.icx` IDF and caps, search quotas, tree complexity (Online Methods, Supplementary Notes 4, 6 and 7) |
| $T(u)$, $Q_k$, $\theta_k$, $\phi(\cdot)$ | Log-barrier transform $-\ln \max(1 - u, \varepsilon)$, conditional raw-score quantiles, regression weights, spline-composition basis | Bounded log-barrier null model (Online Methods Eq. 8, Supplementary Note 4) |
| $\sigma(L_1, L_2)$, $\xi$; $p$, $P$, $E$ | GPD upper-tail scale and shape; raw parametric P-value, recalibrated P-value and E-value ($E = D\,P$) | Statistical significance (Online Methods Eq. 9, Supplementary Note 4) |
| $\ell$, $\ell_s$, $\ell_t$, $\omega(\ell_s)$ | Final, strict (26-feature) and twilight (34-feature) homology log-odds; smooth regime-switch weight | Hit ranking (`prob_logodds`; Online Methods Eqs. 10-11, Supplementary Note 5) |
| $g_{\text{gate}}$, $I_{\text{seq}}$ | Tertiary-contact gate weight (`prob_gate`) and binomial sequence-identity surprise fallback | Low-contact helix and coiled-coil safeguard (Supplementary Notes 5 and 6) |
| $\kappa$, $\text{df}(\kappa)$, $w(\kappa)$, $\Sigma_T$ | 32-bit `.icx` key, document frequency, IDF vote weight | Constellation index (Online |

| | | |
|---|---|---|
| | $\ln[D/\mathrm{df}(\kappa)]$, background-subtracted Stage-1 score | Methods Eq. 12, Supplementary Note 6) |
| $T(q, t)$, $\mathrm{tree}(q, t)$ | UPGMA family-tree clade merge similarity and combined tree-reranking score $[\ell(q, t) + T(q, t)]/2$ | ICARUS2 (sensitive) search (Online Methods, Supplementary Note 7) |
| $n$, $n_{\mathrm{seed}}$, $S_{\mathrm{seed}}$, $\Lambda_{ij}$ | MSA input chain count, seed count (≤64 or 16), retained seed set, 15-Å pair LDDT | Multiple alignment (Online Methods Eq. 13, Supplementary Note 9) |

Each pairwise comparison runs in both directions so hinges in either chain can be partitioned. In a given direction, the moved query ($L_q$ residues with 3D Cα coordinates $x_1, \ldots, x_{L\_q}$) is divided into Protein Units (PUs) that superpose independently onto the fixed target ($L_t$ residues with Cα coordinates $y_1, \ldots, y_{L\_t}$). A proper rigid transformation $\psi$ maps any query point $x$ to $\psi(x) = Rx + t$, where $R$ is a $3 \times 3$ rotation matrix ($\det R = +1$) and $t$ is a 3D translation vector. Aligned pairs of residues at Euclidean distance $d = \|\psi(x_i) - y_j\|$ contribute the Lorentzian kernel $K(d; a) = 1/(1 + d^2/a^2)$ of Online Methods, equation (1), with default normalization length $L_{\min} = \min(L_q, L_t)$ equal to the length of the shorter chain. Three task-specific scales of distance $a$ (in Å) govern final scoring, dynamic-programming (DP) residue pairing and seed ranking on the 3D voxel grid:

$$d_0 = d_0(L_{\min}), \quad d_s = \min(\max(d_0 + 0.8, 4.5), 8), \quad a_g = \min(\max(d_0, 2), 5). \quad (1)$$

The standard TM-score scale $d_0 = \max(0.5, 1.24(L_{\min} - 15)^{1/3} - 1.8)$ Å scores final pairs of residues, weights superpositions and defines every raw kernel sum $W$, so $W/L_{\min}$ is a TM-score[2] whose random background (~0.17) is independent of protein length. The wider search scale $d_s \in [4.5, 8]$ Å of TM-align[3] drives DP selection of residue pairings so homologous residues still 4-8 Å apart under an approximate initial pose exceed the gap-opening penalty. The clamped grid scale $a_g \in [2, 5]$ Å scores fast 3D voxel lookups. Its 2-Å floor absorbs the ≈1.1-Å discretization error of the voxel grid on short peptides, whereas its 5-Å ceiling places the 7.5-Å radius of the grid into the low-weight tail of the kernel ($K(7.5; 5) = 0.31$) so loose background contacts cannot inflate order-free sums. Algorithm 2.1 summarizes one directional comparison.

**Algorithm 2.1 | Pairwise alignment of structures A and B**

```
for each direction (Q, T) in {(A, B), (B, A)}:          ▷ Q is peeled and moved, T fixed
    U ← nodes of the PU hierarchy of Q; build the distance grid of T
    seeds ← superpositions of matching fragment blocks of Q on T (≤ 1,500)
    for each seed Ψ: prefix sums of grid kernels along Ψ(Q); score every u ∈ U (Supp. Eq. 7)
    for each u ∈ U, parents first:
        candidates ← 2 best placements of the parent of u, then the shortlist of u
        refine the first n_u distinct candidates (Algorithm 2.2); prune
        if u is the whole chain: rigid ← finalize(best placement of u)
    selections ← assembly DP (Supp. Eq. 12), then again with each anchor transformation (≤ 3)
    for each selection: attach free residues; one composite-trace alignment; rank by J (Supp. Eq. 11)
    finalize the 2 best; keep the better by J
    refit bodies on free target space; shift hinges; finalize; merge co-moving bodies
    flexible ← that solution if J(flexible) ≥ J(rigid), else rigid
```

```
report the flexible solution of the direction with the larger J,
     the rigid solution with the larger kernel sum, and the best connected run (Supp. Eq. 16)
```

#### Preparation of each structure

Quantities depending on a single structure are computed once per chain and stored by `icarus createdb` in `.icdb`. Coordinates of Cα atoms are rounded deterministically to 32-bit single precision (`f32`) so local structure files and binary records of a compiled database yield identical numerical results. Secondary structure is assigned by a built-in implementation of the Kabsch and Sander DSSP algorithm[4] whenever over half of the residues have complete backbone N, C and O atoms, and otherwise by the five-residue Cα distance rule of TM-align. DSSP states H and G map to helix, E and B map to strand, and all other states map to coil.

*Contacts and cuts.* Protein Peeling[5,6] partitions chains of at least 30 residues into compact contiguous PUs, whereas shorter chains remain one PU. To avoid flip-flopping under small coordinate shifts around a hard cutoff, each pair of residues $(p, q)$ (including $p = q$) at 3D Cα-Cα distance $d_{pq}$ receives a smooth logistic contact weight $c_{pq} = 1/\{1 + \exp[(d_{pq} - 6\ \text{Å})/1.5\ \text{Å}]\}$. A 2D prefix-sum table over the $L \times L$ matrix $(c_{pq})$ returns the total contact sum $C(X, Y) = \sum_{p \in X, q \in Y} c_{pq}$ between any two segments $X$ and $Y$ in $O(1)$ time. A single cut splitting a PU into contiguous segments $X$ and $Y$ is scored by the partition index $PI = (ab - c^2)/[(a + c)(b + c)]$ of Online Methods, equation (3), using internal contact sums $a = C(X, X)$ and $b = C(Y, Y)$ and cross-contact sum $c = C(X, Y)$ (reaching 1 when $c = 0$). To isolate an inserted domain $M$ embedded between N- and C-terminal flanks $F_1$ and $F_2$ of a discontinuous host domain, a candidate double cut pools $\{M, F_1 \cup F_2\}$ and evaluates $PI$ with

$$a = C(M, M), \quad b = C(F_1, F_1) + C(F_2, F_2) + 2C(F_1, F_2), \quad c = C(M, F_1) + C(M, F_2). \quad (2)$$

Here $b = C(F_1 \cup F_2, F_1 \cup F_2)$ combines intra-flank contacts with twice the symmetric cross-flank contacts $C(F_1, F_2)$, so contacts between the two host flanks do not oppose excision of $M$ into three contiguous PUs $(F_1, M, F_2)$. Cuts may not fall strictly inside a helix or strand shorter than 8 residues, whereas cuts inside elements of ≥8 residues and at boundaries of elements are permitted. Single cuts leave ≥15 residues on each side, and double cuts leave ≥15 residues in the N-terminal flank $F_1$ and middle segment $M$ and ≥7 residues in the C-terminal flank $F_2$.

*The hierarchy.* Each iteration applies whichever valid single or double cut maximizes the positive partition index $PI > 0$ across the current partition of PUs $U_x$. Partitioning stops when no positive cut remains, when a cut would exceed 12 PUs, after 63 cuts (64 iterations), or when the mutual-information compaction index CI exceeds 98:

$$\text{CI} = 100 \sqrt{(1 - e^{-2 \max(0, I)})}, \quad I = \sum_{z_{xy} > 10^{-5}} z_{xy} \ln(z_{xy} / (z_x z_y)), \quad z_{xy} = C(U_x, U_y) / \sum_{x', y'} C(U_{x'}, U_{y'}), \quad (3)$$

where $z_{xy}$ in Supplementary Equation (3) is the fraction of total chain-wide contact weight connecting PU $U_x$ to PU $U_y$, and $z_x = \sum_y z_{xy}$ is the marginal share of $U_x$. Mutual information $I \geq 0$ measures how strongly contacts concentrate within PUs ($x = y$) rather than across distinct PUs ($x \neq y$). For $k$ equal isolated PUs ($z_{xx} = 1/k$), $I = \ln k$ and $\text{CI} = 100\sqrt{(1 - 1/k^2)}$, which reaches 98 near six separated units and prevents over-splitting of large chains. Hierarchy levels holding at most $n_{\text{leaf}} \leq 10$ terminal leaf PUs are kept, and distinct residue intervals across kept levels form at most $2n_{\text{leaf}} - 1 \leq 19$ tree nodes. Because Protein Peeling subdivides segments recursively, the finest kept level partitions the chain into $n_{\text{leaf}} \leq 10$ non-overlapping contiguous leaf PUs ordered from N- to C-terminus. Every coarser node higher in the tree is an exact union of the leaves beneath it. Each node $u$ spans contiguous residues $s_u$ to $e_u$ of length $L_u = e_u - s_u + 1$. Leaf $r$ ($0 \leq r < n_{\text{leaf}}$) takes bit position $r$ (`1 << r`) in a 10-bit integer mask $\mu_u$, which sets bit $r$ to `1` if $u$ contains leaf $r$ and `0` otherwise. With four leaves `L0`-`L3`, for example, `L1` alone has mask `0010`, `L2` has `0100`, the parent node spanning `L0-L1` has `0011` and the full-chain root has `1111`. Two nodes overlap on the sequence if and only if they share at least one leaf PU. Sequence overlap therefore reduces to one bitwise AND (`0011 & 0100 = 0000` for disjoint bodies that can coexist, versus `0011 & 0010 = 0010` for overlapping nodes). Whereas comparing residue endpoints $[s_u, e_u]$ tests only a single pair of intervals, the bitwise OR of leaf masks also represents any subset of non-adjacent or circularly permuted bodies during multi-body assembly (Supplementary Equation (12)). Across at most $2^{10} = 1,024$ dynamic-programming mask states, testing whether a new candidate body overlaps any already-selected body still takes one bitwise AND, and adding it updates the state with one bitwise OR. The 28 internal Cα-Cα distances of each 8-residue window are precomputed as `f32` signatures.

#### Seeds

Let $f_i = (f_{i,1}, \ldots, f_{i,28})$ and $g_j = (g_{j,1}, \ldots, g_{j,28})$ denote the 28 pairwise internal Cα-Cα distances within 8-residue window $i$ of the query and window $j$ of the target. Because internal distances are invariant to 3D rotation and translation, local backbone shapes can be compared before computing any superposition. Windows $i$ and $j$ match when four long-span pairs agree within 3 Å and the root-mean-square internal distance difference (distance matrix error, DME, or dRMS)[7,8] across all 28 pairs is at most 1 Å:

$$\max_{k \in \Omega} |f_{ik} - g_{jk}| \leq 3 \text{ Å} \quad \text{and} \quad \left[(1/28) \sum_{k=1}^{28} (f_{ik} - g_{jk})^2\right]^{1/2} \leq 1 \text{ Å}, \quad (4)$$

where $\Omega$ in Supplementary Equation (4) indexes the four long-span intra-window pairs 1-8, 1-5, 4-8 and 3-7. Checking the four pairs of $\Omega$ first rejects most incompatible windows in four subtractions; mirror-image fragments pass Supplementary Equation (4) because internal distances lack chirality, but score poorly under proper rotations ($\det R = +1$). Windows of the query at stride 2 are tested against all windows of the target, and consecutive matches along the same alignment diagonal ($j - i$ constant) merge into one gapless seed block. Above $N_s = 1,500$ blocks, blocks are kept from longest to shortest up to a per-bin quota of

$$q = \max(8, \lfloor 2N_s / (\lfloor L_q/10 \rfloor + 1) \rfloor) \quad (5)$$

blocks starting in each 10-residue bin of the $L_q$-residue query. In Supplementary Equation (5), $\lfloor L_q/10 \rfloor + 1$ is the count of 10-residue bins along the query, and $N_s/(\lfloor L_q/10 \rfloor + 1)$ is the uniform share of the seed budget per bin. Multiplying that share by 2 lets conserved segments keep up to twice the average seed density while stopping tandem repeats or long α-helices from saturating all 1,500 slots, and the floor of 8 preserves local seeds on giant chains. Each kept block is superposed by unweighted least squares via Horn’s unit-quaternion method[9] to define one candidate transformation $\psi(x) = Rx + t$; if no block passes, one fallback translation aligns the centroids of the two chains.

#### Grid scoring of every seed on every PU

To evaluate $N_s$ seed transformations without $O(N_s L_q L_t)$ pairwise distance calculations, the fixed target is embedded once in a 3D cubic lattice of voxel spacing $h = 1.25$ Å padded by 8.75 Å around its bounding box. Each lattice centre $g$ within $r = 7.5$ Å of at least one target Cα atom stores the index of its closest target atom and the quantized distance $\delta(g)$ (0.1-Å steps in one byte), whereas outer points stay empty. Under transformation $\psi$, a query residue placed at $x = \psi(x_k)$ rounds its coordinates to the nearest lattice point $g(x)$. It then reads $\tilde{K}(x) = K(\delta(g(x)); a_g)$ from a 256-entry lookup table (0 at empty points). By the triangle inequality, the error between $\delta(g(x))$ and the exact nearest-atom distance $\min_j \|x - y_j\|$ is bounded by half the body diagonal of an $h$-Å cube plus half the 0.1-Å quantization step:

$$|\delta(g(x)) - \min_j \|x - y_j\|| \leq (\sqrt{3}/2)h + 0.05 \text{ Å} \approx 1.13 \text{ Å}. \quad (6)$$

Voxel lookups ignore sequence order of the target and one-to-one pairing so candidate seeds can be ranked in constant time per residue. For a fixed seed $\psi$, accumulating one running prefix sum $P_k$ along the query ($k = 1, \ldots, L_q$) evaluates the grid score $G_u(\psi)$ of every node $u = [s_u, e_u]$ across the hierarchy of PUs in one pass (Online Methods, equation (4)):

$$P_0 = 0, \quad P_k = P_{k-1} + \tau\, \varepsilon_k\, \tilde{K}(\psi(x_k)), \quad G_u(\psi) = P_{e_u} - P_{s_u-1}, \quad (7)$$

Here the sampling stride $\tau$ equals 1 up to $L_q = 200$ residues and 2 for $L_q > 200$, and the indicator $\varepsilon_k$ equals 1 when $\tau$ divides $k - 1$ (and 0 otherwise), multiplying sampled lookups by $\tau$ so $G_u(\psi)$ stays on a residue-count scale. Because every PU $u$ is a contiguous segment $[s_u, e_u]$ of the query, one scan of $L_q/\tau$ table lookups followed by one subtraction per node scores the full chain and all sub-chain PUs simultaneously. Each node $u$ retains its top $3n_u$ grid-ranked seeds and refines $n_u$ spatially distinct candidates:

$$n_u = \text{round}(\beta_u \min(\max(\sqrt{(L_q/L_u)}, 1), 4)), \quad \beta_u = 4 \text{ for the whole chain, 3 otherwise.} \quad (8)$$

In Supplementary Equation (8), scaling $n_u$ by $\sqrt{(L_q/L_u)}$ (clamped to [1, 4]) gives short PUs ($L_u \ll L_q$) up to fourfold more candidate placements than full domains because small PUs fit more local sites on the target and cost less per DP pass.

#### Refinement of placements

Nodes are refined top-down (parents before children) so accurate domain-level superpositions propagate to their sub-units. The candidate queue of node $u$ begins with the two highest-scoring refined placements of its parent followed by $u$’s own $3n_u$ grid shortlist. Any grid seed that places the first, middle and last residues of $u$ within 3 Å of an already accepted candidate is skipped as redundant, and Algorithm 2.2 refines the inherited placements of the parent plus the first $n_u$ distinct grid candidates.

**Algorithm 2.2 | Refinement of a placement of PU u from superposition ψ**

```
window ← target residues within 7 Å of ψ(u) on the grid, extended by 8 on each side
for round r = 1, …, 4:
    if r = 1 and |u| × |window| ≤ 6,000: π ← gap-opening DP of ψ(u) against window
    else if r = 1: π ← banded DP (±20) around the cleaned nearest-residue path
    else: π ← banded DP (±14) around the pairs of the best round
    if |π| < 3: stop
    repeat 3 times: w ← K(d; d₀)² on π; ψ′ ← weighted Horn-QCP fit of π
        if W(ψ′) > W(ψ): ψ ← ψ′, else leave this loop            ▷ (Supp. Eq. 9)
    if W rose by less than 0.2%: stop
return ψ, W(ψ) and the core interval of the pairs within 4 Å
```

*Correspondence.* At each round of refinement, order-preserving DP finds a one-to-one residue pairing $\pi$ maximizing $\sum K(d; d_s)$ while subtracting 0.6 for each internal gap opened after an aligned pair, with zero cost for gap extensions or terminal gaps (as in TM-align[3]). Free extensions and termini keep long unaligned loops or flanking domains from pulling the superposition off the conserved core. When the round-1 window ($|u|$ times the target span within 7 Å of $\psi(u)$ padded by ±8 residues) exceeds 6,000 cells, the sequence of nearest target voxel indices along $\psi(u)$ is filtered to its longest strictly increasing subsequence, and banded DP runs within ±20 residues of that interpolated path (±14 residues in rounds 2-4).

*Weighted superposition.* For fixed aligned pairs $k \in \pi$, let $z_k(\psi) = \|\psi(x_k) - y_k\|^2$ denote the squared 3D Cα-Cα distance of pair $k$ under transformation $\psi$, and write the kernel as $f(z) = (1 +$

$z/d_0^2)^{-1}$ so $W(\psi) = \sum_{k \in \pi} f(z_k(\psi))$. Because $f(z)$ is convex and strictly decreasing on $z \geq 0$ with derivative $f'(z) = -f(z)^2/d_0^2$, its first-order tangent plane at the current pose $\psi^{(0)}$ minorizes $W(\psi)$ everywhere:

$$W(\psi) \geq W(\psi^{(0)}) - (1/d_0^2) \sum_{k \in \pi} w_k(z_k(\psi) - z_k(\psi^{(0)})), \quad w_k = K(d_k(\psi^{(0)}); d_0)^2. \quad (9)$$

where $d_k(\psi^{(0)}) = \sqrt{z_k(\psi^{(0)})}$ is the 3D pair distance before the update and $w_k = K(d_k(\psi^{(0)}); d_0)^2$ is the squared kernel weight. Maximizing the lower bound in Supplementary Equation (9) drops terms depending only on $\psi^{(0)}$ and yields the weighted least-squares problem $\psi^{(1)} = \mathrm{argmin}_\psi \sum_{k \in \pi} w_k z_k(\psi)$ of Online Methods, equation (5), which guarantees $W(\psi^{(1)}) \geq W(\psi^{(0)})$ on fixed pairs $\pi$. Equivalently, this minorize-maximize step performs iteratively reweighted least squares on the bounded loss $d_0^2[1 - K(d; d_0)]$; because $w_k$ decays as $d_k^{-4}$, outlying loop pairs do not distort the rotation. Because outer rounds update $\pi$ at capture scale $d_s \neq d_0$, each pose update is kept only if $W$ rises strictly. Optimal rotations use Horn’s unit-quaternion method[9], extracting the largest eigenvalue of the symmetric $4 \times 4$ quaternion matrix by Newton iteration on its depressed characteristic polynomial (QCP[10], with adjugate eigenvector extraction and cyclic Jacobi fallback) to guarantee a proper rotation.

*Placement summary.* Refined placement $i$ stores its PU node $u_i$, transformation $\psi_i$, raw kernel sum $w_i$ at $d_0$, and target core interval $[\alpha_i, \beta_i]$ spanning the first to last target residues aligned within 4 Å. Core intervals of ≥11 residues are trimmed inward by two residues at each end so slightly frayed loop boundaries do not block adjacent domains during assembly. Placements lacking a 4-Å pair, duplicates within 2 Å midpoint shift and 0.2 rad rotation of a higher-scoring placement of $u_i$, and placements below half the top score of $u_i$ are discarded. Finalizing the top placement of the whole chain supplies the initial single-body rigid alignment.

#### Assembly and the per-body chance penalty

*Objective.* In a multi-body assembly, rigid body $b$ places query residue segment $B_b$ (of length $|B_b|$ residues) under transformation $\psi_b$ with raw kernel sum $W_b$ at $d_0$. Whenever two selected bodies $b$ and $b'$ displace their combined query coordinates $B_b \cup B_{b'}$ by less than 3 Å root mean square,

$$[(1 / (|B_b| + |B_{b'}|)) \sum_{i \in B_b \cup B_{b'}} \|\psi_b(x_i) - \psi_{b'}(x_i)\|^2]^{1/2} < 3 \text{ Å}, \quad (10)$$

they merge transitively into one rigid group $g$. An assembly is scored by summing raw kernel scores across placed bodies minus one chance penalty per merged rigid group $g$ evaluated at that group’s combined length:

$$J = \sum_b W_b - \sum_g c(\sum_{b \in g} |B_b|, L_{min}, L_t), \quad (11)$$

where $c(s, L_{min}, L_t) = s \min\{0.95, \exp(c_0 + a \ln s + b \ln L_{min} + c \ln L_t)\}$ with $(c_0, a, b, c) = (-1.581, -0.541, 0.222, 0.322)$ is the median random score of an $s$-residue body on an unrelated target of length $L_t$ (Online Methods, equation (6)). Each rigid group $g$ shares one 3D transformation and incurs one penalty for its total residue count $\sum_{b \in g} |B_b|$. Co-moving segments that differ only in sequence order (such as circularly permuted halves of concanavalin A versus pea lectin, or a host domain split by an insertion) therefore pay zero extra penalty for rotational degrees of freedom.

Coefficients of $c$ were fitted by median quantile regression[11] of log per-residue raw score $\ln(W_b/|B_b|)$ on $\ln|B_b|$, $\ln L_{min}$ and $\ln L_t$ across candidate bodies generated with the penalty disabled on 3,000 pairs of SCOP40 domains from different folds. Below the 0.95 per-residue cap, $c$ grows sublinearly with body length as $s \times s^{-0.541} = s^{0.459}$ and is strictly subadditive. Splitting one domain of length $s_1 + s_2$ into two bodies of sizes $s_1$ and $s_2$ increases the penalty by $c(s_1) + c(s_2) - c(s_1 + s_2) > 0$, and is accepted only when independent 3D poses raise $W$ by more than that added cost. For two 230-residue chains, the penalty rises from 48.1 for one body to 70.0 for two equal bodies and

101.8 for four bodies of 57-58 residues, requiring a raw gain above 53.7 in $W$ (+0.23 in TM-score) over a single rigid body.

*Exact assembly.* Under standalone per-body penalties, candidate placements $i = 1, \ldots, P$ are sorted in non-decreasing order of their target core right endpoint $\beta_i$, and $p(i)$ counts earlier placements ending strictly before placement $i$ begins ($\beta_j < \alpha_i$). Let $\mu_{u_i}$ and $L_{u_i}$ denote the 10-bit leaf mask and residue count of placement $i$'s PU $u_i$. The highest standalone-penalized score $f_i(k, M)$ of $k$ non-overlapping placements ($k \leq 6$) from $\{1, \ldots, i\}$ whose leaf masks union to $M$ satisfies (Online Methods, equation (7))

$$f_i(k, M) = \max\{f_{i-1}(k, M), \max\nolimits_{M' \cap \mu_{u_i} = \varnothing,\, M' \cup \mu_{u_i} = M} [f_{p(i)}(k - 1, M') + w_i - c(L_{u_i}, L_{\min}, L_t)]\}, \quad (12)$$

with $f_0(0, \varnothing) = 0$ and other initial states set to $-\infty$. In Supplementary Equation (12), the first term skips placement $i$, whereas the second appends placement $i$ onto the best target-disjoint $(k - 1)$-body state $f_{p(i)}(k - 1, M')$ over any prior leaf mask $M'$ disjoint from $\mu_{u_i}$. Over the at most $2^{n\_leaf} \leq 1{,}024$ mask states, one bitwise AND ($(M' \,\&\, \mu_{u_i}) = 0$) and one bitwise OR ($M = M' \mid \mu_{u_i}$) enforce disjointness along the query in $O(1)$ time. For each body count $k \leq 6$, the highest positive state over all masks traces back one candidate assembly. Because placements are ordered along the target via $p(i)$ while unordered bitmasks $M$ impose no sequence order along the query, Supplementary Equation (12) recovers circular permutations and swaps of domains directly.

*Shared transformations.* Because the grouped penalty $c(\sum |B_b|)$ in Supplementary Equation (11) is smaller than $\sum c(|B_b|)$, two halves of a discontinuous domain can fall below their standalone penalties individually yet improve $J$ once grouped. Up to three anchor transformations chosen from top whole-chain placements and top placements of primary child PUs (separated by ≥3 Å root mean square over the whole chain) are therefore tested in extra passes. Under each anchor, every PU $u$ is evaluated at that fixed pose (one DP pass without refit) and charged only the linear marginal penalty of adding $L_u$ residues to a chain-length ($L_q$-residue) group,

$$L_u[c(L_q, L_{\min}, L_t) - c(L_q - 1, L_{\min}, L_t)], \quad (13)$$

where $c(L_q, L_{\min}, L_t) - c(L_q - 1, L_{\min}, L_t)$ in Supplementary Equation (13) is the per-residue marginal slope of $c$ at chain length $L_q$. Solving Supplementary Equation (12) again per anchor lowers the penalty of a 30-residue PU on 230-residue chains from 18.9 to 2.9, and all resulting assemblies are rescored under the exact grouped objective $J$ of Supplementary Equation (11).

#### Finalization

*Candidates.* Before residue-level finalization, unplaced terminal residues extend to the ends of the query chain, and each unplaced linker between consecutive query bodies splits at the residue index maximizing summed voxel-grid scores under the two flanking transformations.

*Composite-trace alignment.* Placed query bodies (with attached linkers) are concatenated in their order along the target to form one $L_q$-residue composite 3D coordinate trace ($z_1, \ldots, z_{L\_q}$), which is aligned globally to the target ($y_1, \ldots, y_{L\_t}$) by gap-free DP:

$$D_{a,j} = \max(D_{a-1,j-1} + K(\|z_a - y_j\|; d_s), D_{a-1,j}, D_{a,j-1}), \quad D_{0,j} = D_{a,0} = 0, \quad (14)$$

where $D_{a,j}$ in Supplementary Equation (14) is the maximum cumulative kernel sum at capture scale $d_s$ across composite-trace prefix $1, \ldots, a$ and target prefix $1, \ldots, j$. As in the original ICARUS[12], pairs along the optimal traceback are selected at $d_s$ and rescored at $d_0$. Ordering bodies along the target (by core-interval midpoint and then by median target index of pairs within 5 Å) lets one $O(L_q L_t)$ collinear DP extract a global one-to-one correspondence across all bodies simultaneously, including permuted segments. Finalization alternates Supplementary Equation (14) with three weighted refitting steps (Supplementary Equation (9)) per rigid group for up to three passes, stopping when relative gain in $W$ falls below $10^{-5}$.

*Ranking and refits.* Each candidate assembly receives one composite-trace alignment and is ranked by $J$. The better of the top two finalized assemblies enters local body refitting against unoccupied regions of the target (the updated-target step of ICARUS[12]). For each body in turn, target residues within 6 Å of all other placed bodies are masked on the voxel grid so two query domains cannot compete for the same target copy. Previously explored placements of overlapping PUs are rescored on this masked grid, and the top three distinct placements are refined via Algorithm 2.2. A refit is kept whenever it raises the kernel sum of the body by >0.5 and improves both $W$ and $J$, which resolves competition among tandem repeat units.

*Hinges.* Because Protein Peeling sets PU boundaries from the query structure alone before seeing the target, exact hinge positions between sequence-adjacent bodies $a$ and $b$ (with $b$ starting at query residue $s_b$) are refined by testing whether transferring the first $\delta$ residues of $b$ into $a$ raises the $d_0$ kernel sum:

$$\Gamma(\delta) = \sum_{i=s_b}^{s_b+\delta-1} [K(\|\psi_a(x_i) - y_{\pi(i)}\|; d_0) - K(\|\psi_b(x_i) - y_{\pi(i)}\|; d_0)], \quad (15)$$

where $\pi(i)$ in Supplementary Equation (15) is the current target residue paired with query residue $i$ (0 if unpaired), and the reverse transfer from the end of $a$ into $b$ is evaluated symmetrically. The best shift of 1-12 residues leaving ≥8 residues in the shortened body is applied whenever $\Gamma(\delta) > 0.3$ and kept if re-finalizing the composite trace raises $W$. Sequence-adjacent bodies of the same rigid group that remain consecutive along both chains then merge.

*Rigid alternative and directions.* The rigid solution is the best finalized single-body alignment, and the flexible solution is reported only when $J_{\text{flex}} \geq J_{\text{rigid}} = W_{\text{rigid}} - c(L_q, L_{\min}, L_t)$. Both directions of comparison run so hinges in either chain can be partitioned, and flexible ($J$), rigid ($W$) and connected outputs each choose their better direction independently (ties go to forward).

#### Reported scores

The flexible TM-score is $\text{TM}_{\text{flex}} = W_{\text{flex}}/L_{\min}$ (Online Methods, equation (2)), and its pairs are also rescored with the $d_0$ and length of each input chain. The rigid TM-score is $W_{\text{rigid}}/L_{\min}$, while $\text{TM}_{\text{rigid,max}}$ rescores rigid pairs with the $d_0$ and length of the longer chain. Core pairs lie within 5 Å and define core RMSD and sequence identity.

*Connected score.* Disconnected local fragment matches can inflate flexible scores on unrelated folds, whereas domain hinge motions preserve continuity of the polypeptide chain. ICARUS2 captures chain-continuous flexibility via a connected TM-score, $\text{TM}_{\text{conn}}$. Two sequence-ordered query bodies that each contain at least one aligned core pair (≤5 Å) can link sequentially when the 3D distance $d$ on the target between the target Cα atoms paired to the last core anchor $a$ of the first body and the first core anchor $b$ of the second satisfies

$$d \leq \min(6 + 1.5(\max(\sigma_{ab}, 1) - 1), 25) \text{ Å}, \quad (16)$$

where $\sigma_{ab} = b - a$ in Supplementary Equation (16) is the separation in query sequence between the two core anchors (counting missing or masked residues across Cα-Cα chain breaks >4.2 Å; intervening bodies without 5-Å core pairs act as unaligned loop insertions and do not break connectivity). Physically, Supplementary Equation (16) allows 6 Å for adjacent core anchors ($\sigma_{ab} = 1$) plus 1.5 Å of reach per intervening query residue up to a 25-Å ceiling, checking whether an intact loop can bridge the two superposed domains. Each maximal joined chain of bodies across all examined alignments in both directions is rescored at longer-chain scale $d_0(L_{\max})$ ($L_{\max} = \max(L_q, L_t)$) minus $\sum_b c(|B_b|, L_{\max}, L_t)$. Dividing the raw kernel sum of the winning connected chain by $L_{\max}$ (floored at $\text{TM}_{\text{rigid,max}}$) defines $\text{TM}_{\text{conn}}$.

*Kernel sums for E-values.* The reported E-value evaluates $S_{\text{rigid}} = W_{\text{rigid}}$ at $d_0(L_{\min})$. The winning connected run supplies $S_{\text{conn}}$ at $d_0(L_{\max})$, which carries its own null model and E-value (Supplementary Note 4).

#### Complexity and cost

Preparation of a chain costs $O(L^2)$ time. Per comparison direction, fragment screening tests ~$L_qL_t/2$ pairs of 8-residue windows, construction of the voxel grid visits at most 2,197 lattice points per target atom (a 13 × 13 × 13 cube of spacing 1.25 Å enclosing the 7.5-Å cutoff sphere), and prefix-sum scoring of $N_s$ seeds across $N_u \leq 19$ PU nodes takes $N_s(L_q/\tau + N_u)$ constant-time lookups.

Across 60 random pairs of development PDB domains (median lengths 137 and 158 residues), each direction ranked ~500 seeds across 12 nodes (~6,000 combinations), refined ~110 placements (≤4 DPs over ≤6,000 cells or bands of 41 and 29 cells per residue), ran $O(6P\,2^{n\_leaf})$ assembly DP up to four times, and averaged ~38 $O(L_qL_t)$ composite-trace alignments. Callgrind profiling of instructions (excluding I/O and preparation) attributed 48% to refinement of placements, 18% to composite-trace alignments, 7% to local refits, 6% to grid scoring of seeds, 5% each to attachment of gaps and construction of the grid, 2% to assembly DP and 8% to generation of seeds and remaining steps. The light first pass of exhaustive `icarus search` lowers budgets to 750 seeds at stride 2, base shortlist 2, two rounds of refinement, one anchor, no refits and one finalized candidate (Supplementary Note 8).

#### Constants of the pairwise engine

**Supplementary Table 9 | Constants of the pairwise engine.** “Engineering” marks an implementation speed or coverage budget set without parameter search.

| Symbol or name | Value | Role | How it was set |
| --- | --- | --- | --- |
| Contact midpoint, width | 6 Å, 1.5 Å | Soft contacts of Protein Peeling | Inherited from the Peeling settings of ICARUS[12] |
| Minimum PU length | 15 residues (7 for the C-terminal flank of a double cut) | Smallest PU | Inherited |
| Protected element length | < 8 residues | No cut inside shorter helices or strands | Inherited |
| Compaction-index stop | 98 | Ends Peeling | Inherited |
| PUs, cuts, leaves $n_{leaf}$ | ≤ 12 PUs, ≤ 63 cuts; ≤ 10 leaves kept | Bound the hierarchy and the $2^{n\_leaf}$ masks | Engineering |
| Fragment | 8 residues, 28 distances | Seed fragments | Engineering |
| Fragment tolerances | 1 Å (28 distances), 3 Å (four distances) | Supplementary Equation (4) | Engineering |
| Query window stride | 2 | Seed sampling | Engineering |
| $N_s$, bin, minimum quota | 1,500 blocks, 10 residues, 8 | Seed cap and diversity, Supplementary Equation (5) | Engineering |
| $h$, $r$, distance unit | 1.25 Å, 7.5 Å, 0.1 Å | Distance grid | Engineering |
| $a_g$ | min(max($d_0$, 2), 5) Å | Grid ranking scale | Engineering |
| $\tau$ | 2 above 200 residues, else 1 | Grid scoring stride | Engineering |

| | | | |
|---|---|---|---|
| $\beta_u$, shortlist, inherited | 3 (whole chain 4), $3n_u$, 2 | Candidates per node, Supplementary Equation (8) | Engineering |
| Duplicate screens | 3 Å at three residues; 2 Å and 0.2 rad | Before and after refinement | Engineering |
| $d_s$, gap opening | $\min(\max(d_0 + 0.8, 4.5), 8)$ Å, −0.6 | Correspondence DPs | From TM-align[3] |
| Rounds, stop, fits | 4 rounds, gain < 0.2%, 3 fits per round | Algorithm 2.2 | Engineering |
| Window, band | 7 Å + 8 residues, ≤ 6,000 cells; ±20, then ±14 | Extent of the refinement DP | Engineering |
| Core interval | Pairs < 4 Å; 2 trimmed per end if ≥ 11 | Target constraint of the assembly | Engineering |
| Pruning | 0.5 × best of the node | Placements offered to the assembly | Engineering |
| Bodies | ≤ 6 | Assembly | Engineering |
| Chance coefficients, cap | −1.581, −0.541, 0.222, 0.322; per-residue cap 0.95 | Per-body chance penalty (Online Methods, equation (6)) | Fitted: median quantile regression on candidate bodies across 3,000 SCOP40 different-fold pairs (with 0.95 per-residue cap) |
| Group tolerance | 3 Å RMS | Rigid groups, Supplementary Equation (10) | Set before evaluation; 2 and 4 Å examined on the same sets |
| Anchors | 3 | Shared transformations | Engineering |
| Finalization | 3 passes, relative gain < $10^{-5}$; 2 finalized, 1 refined | Finishing budget | Engineering |
| Refit | Mask < 6 Å; 3 polishing fits; 3 candidates (4-Å screen); gain > 0.5; 2 rounds | Refit against free target space | Engineering |
| Hinge | ≤ 12 residues, ≥ 8 kept, $\Gamma > 0.3$, 2 passes | Boundary shifts, Supplementary Equation (15) | Engineering |
| Core pair | ≤ 5 Å | Core statistics, anchors, body order | Convention |
| Junction allowance, chain break | $\min(6 + 1.5(\sigma - 1), 25)$ Å; Cα-Cα > 4.2 Å | Connected score, Supplementary Equation (16) | Engineering |

### Supplementary Note 3 | Why a flexible score must not rank a search

Allowing hinges or independent rigid bodies raises alignment scores on unrelated folds as well as true homologs, because separate fragments can rotate independently to match local secondary-structure elements by chance. On the 250-query sample of SCOP40, switching KPAX from rigid to flexible mode nearly doubles the median G-score of unrelated folds from 21 to 40, and flexible `US-align -mm 7` raises the 99th percentile of unrelated TM-scores from 0.39 (rigid TM-align) to 0.46. Ranking database searches directly by raw flexible scores therefore lowers recall sharply. On SCOPe40, recall of flexible KPAX before the first false positive drops to 0.347, 0.111 and 0.015 across family, superfamily and fold levels (versus 0.872, 0.631 and 0.201 in rigid mode), and on the 250-query SCOP40 sample flexible FATCAT drops to 0.738 at superfamily level and 0.367 at fold level (versus 0.764 and 0.415 in rigid mode).

Disabling the per-body chance penalty in ICARUS2 causes the same inflation: the 40 pairs of RIPC split into 5.6 of 6 allowed bodies on average (versus 2.0 with the penalty), and the median flexible TM-score across 2,000 unrelated pairs of SCOP40 rises from 0.44 to 0.67. ICARUS2 therefore separates three roles: (1) flexible, order-independent alignment models the physical correspondence of domains; (2) E-values assess the rigid superposition under a controlled null distribution; and (3) a learned log-odds of homology ranks hits of a search from coverage, conserved 3D contacts and containment of the core rather than raw scores of superposition. When a family tree of the database (`.ict`) is present, the `tree` column averages this pairwise log-odds with branch height in the tree (Online Methods and Supplementary Note 7).

### Supplementary Note 4 | E-values

For every comparison, ICARUS2 reports an E-value for the rigid superposition: the expected number of unrelated structures in a database of size $D$ reaching at least the observed rigid score by chance. Statistical significance of the rigid superposition and hit ranking by the log-odds of homology (Supplementary Note 5) remain separate. Independently of Edgar and Sahakyan (ref. 13), who showed that mixtures of secondary structure produce heavy non-extreme-value tails requiring empirical calibration, ICARUS2 conditions both bounded log-barrier quantiles and a generalized Pareto tail on the lengths and Cα fractions of helix and strand of both chains.

#### The test statistic

Given the final single-body rigid alignment $A_{\text{rigid}}$ pairing query residue $i$ with target residue $j$ at 3D Cα-Cα distance $d_{ij}$, the primary test statistic for significance is the unnormalized rigid kernel sum

$$S_{\text{rigid}} = \sum_{(i, j) \in A_{\text{rigid}}} K(d_{ij}; d_0(L_{\text{min}})), \quad (17)$$

where $K$ and $d_0$ follow Online Methods, equation (1), $L_{\text{min}} = \min(L_1, L_2)$ is the length of the shorter chain, and every aligned pair in $A_{\text{rigid}}$ contributes without a hard cutoff of distance. A parallel statistic, $S_{\text{conn}}$, sums $K(d_{ij}; d_0(L_{\text{max}}))$ at the scale of the longer chain $L_{\text{max}} = \max(L_1, L_2)$ over the winning connected run of bodies (Supplementary Note 2) and is bounded below by the rigid sum at that scale. Both statistics carry dedicated composition-conditioned null models, while the default `evalue` column always reports the rigid statistic $S_{\text{rigid}}$.

#### Descriptors of a structure

Each null model conditions on chain lengths ($L_1$, $L_2$) and fractions of α-helix and β-strand ($h_1$, $e_1$, $h_2$, $e_2$) computed solely from five-residue Cα distances by the rule of TM-align[3] (never DSSP, so Cα-only records and full-atom files receive identical null distributions). Interior residue $i$ is assigned to helix when the six non-adjacent distances ($d_{i-2,i+2}$, $d_{i-2,i+1}$, $d_{i-1,i+2}$, $d_{i-2,i}$, $d_{i-1,i+1}$, $d_{i,i+2}$) all lie within 2.1 Å of (6.37, 5.18, 5.18, 5.45, 5.45, 5.45) Å, and to strand when all six lie within 1.42 Å of (13.0, 10.4, 10.4, 6.1, 6.1, 6.1) Å. Structure 1 is the shorter chain ($L_1 \leq L_2$) and structure 2 the longer for symmetric pairwise and `MSA_SEED` nulls; for asymmetric `MSA_MODEL`, structure 1 is the member chain and structure 2 is the consensus template.

#### Unrelated pairs

Unrelated pairs are defined solely from curated annotations and never filtered by alignment score. Both structures must carry annotations in at least two of CATH[14], SCOP[15] and ECOD[16], share no fold-level label (SCOP fold, CATH topology or ECOD X-group) in any of the three and no Pfam family or clan[17], belong to distinct clusters at 40% sequence identity and distinct PDB chains and proteins, and have no MMseqs2[18] hit at $E \leq 10^{-3}$. Pairs sharing an architecture across distinct folds stay in the null (14.9% of pairs).

The development population comprised 49,738 PDB structures (30,503 domains and 19,235 parent chains of 30-2,700 residues, one per 40%-identity cluster, pre-January 2025, from the 80% of fold groups not held out for testing) and 11,179 AlphaFold models of Swiss-Prot (6,966 domains and 4,213 chains after removing residues with pLDDT < 70). Pairs were sampled across a $9 \times 9$ grid of lengths (half proportional to abundance, half uniform per cell, ≤200 pairs per structure) with weights restoring proportions of the population. The pairwise null rests on 2,799,984 pairs (Supplementary Table 10). No pair was removed for structural similarity: among 300,000 unrelated pairs from held-out fold groups, the 2.3% with TM-align TM-score ≥ 0.5 generate 46% of false positives at $P \leq 0.01$.

#### Bounded log-barrier conditional quantiles

Because one-to-one residue pairing caps the count of aligned pairs at $\min(L_1, L_2)$ and each pair contributes $K \leq 1$, any raw kernel sum satisfies $0 < S \leq \min(L_1, L_2)$. To map this bounded interval onto $[0, \infty)$ without upper-tail compression, normalized scores $S/L_{\text{min,eff}}$ pass through the log-barrier transform

$$T(S/L_{\text{min,eff}}) = -\ln \max(1 - S/L_{\text{min,eff}}, \varepsilon), \quad \varepsilon = 10^{-4}, \quad (18)$$

where $\varepsilon = 10^{-4}$ keeps $T$ finite as $S$ approaches $L_{\text{min,eff}}$. Here $L_{\text{min,eff}} = \max(\max(\min(L_1, L_2), 1), \exp(\min(\kappa_{1,1}, \kappa_{2,1})))$ equals the exact shorter length inside the fitted range and floors short peptides at the lowest training log-length spline knot $\kappa_{r,1}$: 33.0 residues for pairwise alignments and pairs of MSA seeds, and 41.0 for MSA consensus templates. Without this floor, clamped fractional quantiles on short peptides (<33 residues) would shrink proportionally with $\min(L_1, L_2)$ and assign spurious $P \approx 10^{-11}$ values to short random overlaps.

At 18 fixed survival probabilities $\alpha_0, \ldots, \alpha_{17}$ (0.99, 0.95, 0.9, 0.8, 0.7, 0.6, 0.5, 0.4, 0.3, 0.2, 0.15, 0.1, 0.07, 0.05, 0.03, 0.02, 0.01 and 0.005), conditional quantiles of $\ln T$ follow a linear model in a basis $\phi$ of clamped descriptors and invert back to raw-score quantiles $Q_k$ (Online Methods, equation (8)):

$$\eta_k = \theta_k^{\top} \phi(x_1, x_2, h_1, e_1, h_2, e_2), \quad Q_k = L_{\text{min,eff}}\{1 - \exp[-\exp(\min(\eta_{(k)}, 50))]\}, \quad (19)$$

where $\theta_k$ is the fitted weight vector at survival level $\alpha_k$, and $\eta_{(0)} \leq \ldots \leq \eta_{(17)}$ denotes pointwise sorting of $(\eta_0, \ldots, \eta_{17})$ to prevent quantile crossing[19] so every $Q_k$ lies strictly inside $(0, L_{\text{min,eff}})$. Clamped log-lengths $x_r = \text{clamp}(\ln L_r, \kappa_{r,1}, \kappa_{r,6})$ ($r \in \{1, 2\}$) expand into six-knot natural cubic splines[20] with knots $\kappa_{r,1} < \ldots < \kappa_{r,6}$ placed at the 1st, 20.6th, 40.2nd, 59.8th, 79.4th and 99th training percentiles:

$$B(x) = (1, x, N_1(x), \ldots, N_4(x)), \quad N_j(x) = D_j(x) - D_5(x), \quad D_j(x) = [\max(0, x - \kappa_j)^3 - \max(0, x - \kappa_6)^3] / (\kappa_6 - \kappa_j). \quad (20)$$

In Supplementary Equation (20), the divided cubic differences $N_1(x), \ldots, N_4(x)$ enforce linearity outside the boundary knots $\kappa_1$ and $\kappa_6$, and the 36 tensor products $B_u(x_1)B_v(x_2)$ form the smooth length-interaction block. Clamping $x_1$, $x_2$ and log-length gap $t = \text{clamp}(\max(\ln L_2, \kappa_{1,1}) - \max(\ln L_1, \kappa_{1,1}), 0, \kappa_{2,6} - \kappa_{1,1})$ prevents boundary extrapolation on peptides or giant chains while keeping $t = 0$ when $L_1 = L_2$. Fractions of helix and strand $(h_r, e_r)$ are clamped to the 0.5th-99.5th percentiles of null structures. Symmetric nulls (pairwise and `MSA_SEED`) add eight exchange-symmetric terms of composition $b = (h_1 + h_2, e_1 + e_2, h_1h_2, e_1e_2, h_1e_2 + e_1h_2, h_1^2 + h_2^2, e_1^2 + e_2^2, h_1e_1 + h_2e_2)$ alone and multiplied by centred mean log-length $s$ and centred gap $t - c_t$, plus four antisymmetric gap interactions $((h_1 - h_2)t, (e_1 - e_2)t, (h_1^2 - h_2^2)t, (e_1^2 - e_2^2)t)$ (28 composition columns, 64 total).

Asymmetric `MSA_MODEL` uses 14 directed terms of composition alone and multiplied by each centred log-length (42 composition columns, 78 total).

For each survival probability $\alpha_k$ (target quantile $\tau = 1 - \alpha_k$), weights across the $n$ null training pairs minimize a Gaussian-smoothed pinball quantile loss[21] with ridge penalty $\lambda$ on standardized non-intercept basis columns $z_i$:

$$\hat{\theta}_k = \operatorname{argmin}_\theta \left[(1/n) \sum_{i=1}^{n} \ell_h(y_i - z_i^\top\theta;\, 1 - \alpha_k) + (\lambda/2) \sum_{c \geq 1} \theta_c^2\right], \quad \ell_h(r;\, \tau) = r[\tau - \Phi(-r/h)] + h\varphi(r/h), \quad (21)$$

Here $y_i = \ln T(\max(S_i, 0.5)/L_{\mathrm{min,eff}})$ is the log-barrier response of pair $i$, $r = y_i - z_i^\top\theta$ is the residual, $\Phi$ and $\varphi$ are the standard normal CDF and density, $h = \max\{0.05, [(p + \ln n)/n]^{0.4}\}\hat{s}$ is the smoothing bandwidth for $p$ columns and residual scale $\hat{s}$, and $\lambda = 10^{-3}$ regularizes non-intercept slopes ($c \geq 1$). Gaussian convolution makes the kinked pinball loss twice differentiable so Newton optimization converges rapidly over millions of pairs. Adding fractions of helix and strand halved out-of-group error of calibration relative to lengths alone (1.28 versus 2.79), whereas four extra descriptors of 3D shape gave little further gain (1.24). Cramér-von Mises errors across all four nulls span 0.057-0.558, and $\max(Q_{0.01}/L_{\mathrm{min,eff}}) \leq 1.0$ everywhere (giving $\log_{10} P = -19.58$ on a 38-residue single-helix self-match).

#### From quantiles to a P-value

Scores below the lowest quantile $Q_0$ ($\alpha_0 = 0.99$) return model P-value $p = 1$. Between adjacent fitted quantiles $Q_\mu \leq S < Q_{\mu+1}$ ($\mu \in \{0, \ldots, 15\}$, from $\alpha_0 = 0.99$ down to $\alpha_{16} = 0.01$), $\ln p$ is interpolated linearly in $S$:

$$\ln p = \ln \alpha_\mu + [(S - Q_\mu) / (Q_{\mu+1} - Q_\mu)](\ln \alpha_{\mu+1} - \ln \alpha_\mu). \quad (22)$$

In the upper tail above the 1% quantile $Q_{16}$ ($S \geq Q_{16}$, $\alpha_{16} = 0.01$), excess above $Q_{16}$ on the log-barrier scale is normalized by local upper-tail spread $\Delta$ and modelled by a generalized Pareto distribution[22] (Online Methods, equation (9)):

$$\Delta = \max(T(Q_{16}/L_{\mathrm{min,eff}}) - T(Q_{11}/L_{\mathrm{min,eff}}),\, \rho\, T(Q_{16}/L_{\mathrm{min,eff}}),\, 10^{-6}), \quad y = \max(0, [T(S/L_{\mathrm{min,eff}}) - T(Q_{16}/L_{\mathrm{min,eff}})] / \Delta), \quad (23)$$

$$\ln p = \ln 0.01 - (1/\xi) \ln(1 + \xi\, y/\sigma) \;\; (\xi > 10^{-9}), \quad \ln p = \ln 0.01 - y/\sigma \;\; (\xi \leq 10^{-9}). \quad (24)$$

where $Q_{11}$ in Supplementary Equation (23) is the 10% quantile ($\alpha_{11} = 0.10$), the relative floor $\rho$ (`min_spread`: 0.0958 and 0.1290 for pairwise nulls, 0.0947-0.0991 for MSA nulls) prevents $\Delta$ from collapsing if upper quantiles pinch together, and Supplementary Equation (24) switches to its exact exponential limit when $\xi \leq 10^{-9}$. Shape $\xi \in [0, 0.5]$ (negative estimates clamped to 0 so the tail has no artificial upper cutoff below $L_{\mathrm{min,eff}}$) and log-length scale parameters ($\sigma_0$, $a$, $b$) are fitted jointly by weighted maximum likelihood over exceedances $S > Q_{16}$:

$$\sigma(x_1, x_2) = \max(\sigma_0 + a(x_1 - \bar{x}_1) + b(x_2 - \bar{x}_2),\, 0.1\sigma_0). \quad (25)$$

where $\bar{x}_1$ and $\bar{x}_2$ in Supplementary Equation (25) are the training means of clamped log-lengths $x_1$ and $x_2$, and the $0.1\sigma_0$ floor ensures positivity ($\sigma_0 = 0.5620$, $a = 0.0622$ and $b = 0.0492$ for the pairwise rigid null; Supplementary Table 10 lists all four models).

**Supplementary Table 10 | Fitted parameters of the four bounded log-barrier null models.**

| Null model | Fit / OOG pairs | $L_{\mathrm{min,eff}}$ floor | $\rho$ (min_spread) | Shape $\xi$ | Scale $\sigma_0$ | Slopes ($a$, $b$) | Table end ($\log_{10} p$) | End ratio $e^r$ |
| --- | --- | --- | --- | --- | --- | --- | --- | --- |

| | | | | | | | | |
|---|---|---|---|---|---|---|---|---|
| Pairwise rigid | 2.80M / 6.34M | 33.0 | 0.0958 | 0 | 0.5620 | (0.0622, 0.0492) | −5.03 | 1.15× |
| Pairwise connected | 2.80M / 6.34M | 33.0 | 0.1290 | 0.0118 | 0.4485 | (−0.0653, 0.0949) | −5.06 | 2.10× |
| MSA_SEED rigid | 1.00M / 2.26M | 33.0 | 0.0947 | 0 | 0.5745 | (0.0632, 0.0620) | −4.55 | 1.35× |
| MSA_MODEL rigid | 0.39M / 0.89M | 41.0 | 0.0991 | 0.0238 | 0.5837 | (0, 0) | −4.14 | 1.45× |

#### Recalibration and upper limit

To correct residual tail optimism on unseen fold classes, model P-values $p$ pass through a conservative one-sided table of empirical recalibration derived from out-of-group predictions (ten 5-fold partitions of development fold groups, 50 refits, scoring unrelated pairs with both folds held out). Weighted fractions of empirical survival are stored across 240 uniform log-P thresholds $\zeta_1, \ldots, \zeta_{240}$ down to $\zeta_{\text{end}}$ (where <50 pairs or <30 pairs of fold groups remain):

$$\gamma_j = \ln\left[\sum_r w_r\, 1[\ln p_r \le \zeta_j] / \sum_r w_r\right], \quad j = 1, \ldots, 240. \quad (26)$$

where index $r$ sums over held-out unrelated pairs with population weights $w_r$ and parametric P-values $p_r$. With $g$ denoting the monotone piecewise-linear interpolant of $(\zeta_j, \gamma_j)$ and $r = \max(0, \gamma_{240} - \zeta_{\text{end}})$ the non-negative log-inflation at the boundary $\zeta_{\text{end}}$ of the table, the calibrated P-value $P$ is

$$\ln P = \min(0, \max(\ln p, g(\ln p))) \ \text{ for } \ln p \ge \zeta_{\text{end}}, \quad \ln P = \min(0, \ln p + r) \ \text{ for } \ln p < \zeta_{\text{end}}. \quad (27)$$

Taking $\max(\ln p, g(\ln p))$ in Supplementary Equation (27) lets recalibration raise $p$ where held-out folds show heavier tails, while never lowering $p$ (on the pairwise rigid null, $p$ is multiplied by 1.72 at 0.01 and 1.48 at $10^{-4}$). Boundaries $\exp(\zeta_{\text{end}})$ of the tables reach $10^{-5.03}$ and $10^{-5.06}$ for pairwise rigid and connected nulls ($10^{-4.14}$ and $10^{-4.55}$ for MSA nulls); scores beyond $\zeta_{\text{end}}$ carry flag `tail` and scale $p$ by $e^r$ (1.15× pairwise rigid, 2.10× connected, 1.35× `MSA_SEED` and 1.45× `MSA_MODEL`). Bootstrap 97.5th-percentile upper limits $U$ quantify fold-sampling uncertainty from 1,000 size-stratified resamples of fold groups that jointly refit both the GPD tail and the recalibration table (120 body grid points or 181 tail-excess points in $u = y/\sigma$).

#### Reported quantities

Multiplying calibrated P-values and upper limits by the search space $D$ gives five significance quantities:

$$E = D\,P_{\text{rigid}}, \quad E_{\text{conn}} = D\,P_{\text{conn}}, \quad E_{\text{comb}} = D \min\{1, 2\min(P_{\text{rigid}}, P_{\text{conn}})\}, \quad E_{\text{upper}} = D\,U_{\text{rigid}}, \quad E_{\text{conn,upper}} = D\,U_{\text{conn}}, \quad (28)$$

where $E$ and $E_{\text{conn}}$ in Supplementary Equation (28) are the rigid and connected E-values, $E_{\text{comb}}$ applies a two-test Bonferroni bound over $\min(P_{\text{rigid}}, P_{\text{conn}})$, and $E_{\text{upper}}$ and $E_{\text{conn,upper}}$ are their 97.5% upper confidence limits, reported alongside bit score $-\log_2 P_{\text{rigid}}$ and flags `evalue_basis` and `evalue_conn_basis`. Here $D$ equals the full target database size in `icarus search` (including prefiltered runs), 1 in `icarus align` and `icarus pairs` unless `--db-size` is supplied, and the size of the input set in `icarus msa` (Supplementary Note 9). Basis flags report `range` whenever either structure lies outside the 0.5th-99.5th development percentiles (36-867 residues pairwise, 39-526 for MSA models) on length, fractions of helix and strand, secondary-structure elements per 100 residues, fraction of the longest helix, compactness $\ln[R_g/(2.2L^{0.38})]$ or chain breaks per 100 residues. Inside those bounds, basis flags report `table` for $\ln p \ge \zeta_{\text{end}}$ and *`tail`* for $\ln p < \zeta_{\text{end}}$.

Features 0-1 of the homology classifier (Supplementary Note 5) use a frozen linear-tail null so E-value recalibration never alters rankings of hits.

### Supplementary Note 5 | The probability of homology

Hits of a search are ranked by a log-odds of homology, $\ell$, computed from the flexible alignment. ICARUS2 reports $\ell$ (`prob_logodds`), the logistic transform $1 / (1 + e^{-\ell})$ (`prob`) and the gate weight $g_{gate}$ of a sequence-only fallback model (`prob_gate`). Because each component model reflects the weighted proportions of classes in its training set, $\ell$ is a ranking score rather than a calibrated posterior probability. It is computed for alignments produced under default parameters or the light first pass of a two-pass search (Supplementary Note 8), and omitted under custom alignment settings.

#### Alignment features

Let structures $A$ and $B$ have shorter length $L_{min} = \min(L_A, L_B)$ and longer length $L_{max} = \max(L_A, L_B)$, and let $P$ denote the $n$ residue pairs of their flexible alignment at superposed 3D Cα-Cα distances $d_{ij}$. Core pairs satisfy $d_{ij} \leq 5$ Å. To test conservation of 3D hydrophobic packing beyond backbone geometry, intra-chain contacts within each structure $X \in \{A, B\}$ connect residue pairs separated by ≥6 sequence positions within 8 Å across short-range [6, 12), medium-range [12, 24) and long-range [24, ∞) separation bands $b$. A contact of $X$ is conserved when both of its residues align in $P$ to partner residues that also form an <8-Å, ≥6-separation contact. For structure $X$ and band $b$, $K_b^X$, $N_b^X$ and $T_b^X$ count conserved contacts, contacts with both endpoints aligned in $P$, and all contacts of $X$. Local spatial-neighbourhood burial is measured within 12-Å Cα spheres: $v_i$ is the fraction of <12-Å intra-chain neighbours of aligned residue $i$ that are also aligned in $P$, $m_X$ is the mean of $v_i$ across aligned residues of $X$, and $\lambda_X$ is the fraction with $v_i < 0.5$.

The 34 input features fall into seven groups.

| Features | Definition |
| --- | --- |
| 0-1 | Logarithm of the fixed linear-tail global null-model P-value (before recalibration, decoupled from reported E-values; Supplementary Note 4) of the rigid and connected kernel sums, floored at $\ln 10^{-300}$ |
| 2-3 | Rigid and connected TM-scores normalized by the longer chain |
| 4-5 | Sequence identity of the core pairs and of all aligned pairs |
| 6-14 | Core pairs over $L_{min}$ (entered twice) and over $L_{max}$; RMSD of the core pairs; $\ln L_{min}$ and $\ln L_{max}$; fractions of rigid pairs closer than 1, 2 and 4 Å |
| 15-16 | Number of rigid bodies; number of internal gaps of at least five residues in either structure |
| 17-25 | Conserved contacts and neighbourhoods: per band, $(K_b^A + K_b^B) / (N_b^A + N_b^B)$ and $\min_X K_b^X / T_b^X$; plus $\min(m_A, m_B)$, $\max(m_A, m_B)$ and $\max(\lambda_A, \lambda_B)$ |
| 26-33 | Nested core: rigid and connected TM-scores rescaled to the shorter chain as $\min\{1, TM_{long} \cdot \exp[\mathrm{clamp}(\ln L_{max} - \ln L_{min}, 0, 4)]\}$ (capping the length ratio at $e^4 \approx 54.6$ and the score at 1); connected minus rigid TM-score; per band, $\max_X K_b^X / T_b^X$; kept medium- and long-range contacts averaged per structure per aligned pair, $(K_{m,l}^A + K_{m,l}^B) / [2 \max(1, n)]$; and the fraction of medium- and long-range contacts among aligned residues conserved by the partner |

Features 0 and 1 use a fixed linear-tail null decoupled from recalibration of E-values, and the final group of features detects a compact domain nested inside a larger protein whose contacts of the shorter chain stay conserved despite modest coverage of the longer chain.

#### Spline basis

To model nonlinear feature responses smoothly, each raw feature $x$ expands into a 1D natural cubic spline[20] with $K \le 6$ knots $t_1 < \ldots < t_K$ placed at the 0.5th, 20th, 40th, 60th, 80th and 99.5th percentiles of training rows (duplicate knots on discrete features are merged; linear term only if $K < 3$):

$$h_1(x) = x, \quad h_{r+1}(x) = \delta_r(x) - \delta_{K-1}(x), \quad \delta_r(x) = [\max(0, x - t_r)^3 - \max(0, x - t_K)^3] / (t_K - t_r) \quad (r = 1, \ldots, K - 2). \quad (29)$$

Expanding all 34 features via Supplementary Equation (29) yields 165 basis columns $h_c$ (128 across the first 26 features), each standardized by its training mean $\mu_c$ and standard deviation $\sigma_c$ to $z_c = (h_c - \mu_c)/\sigma_c$ and linear outside $[t_1, t_K]$. Only shorter-chain log-length $\ln L_{min}$ (feature 10) is floored at its first knot (3.6109, ~37 residues) so short peptides do not extrapolate the steep length trend of small folded domains.

#### Strict model

In the high-confidence regime, hits are ordered by a strict ordinal cumulative-logit regression trained on three ordered evolutionary classes, $Y \in \{0, 1, 2\}$ for a different fold ($Y = 0$), a non-homologous same-fold analog ($Y = 1$) and a true homolog ($Y = 2$), using the first 26 features (128 standardized columns):

$$\Pr(Y \ge 1 \mid x) = \sigma_{sig}(u + \alpha_1), \quad \Pr(Y \ge 2 \mid x) = \sigma_{sig}(u + \alpha_2), \quad u = \sum_{c=1}^{128} \beta_c^S z_c, \quad (30)$$

where $\sigma_{sig}(v) = 1/(1 + e^{-v})$ in Supplementary Equation (30) is the logistic function, $u$ is the shared linear predictor with weights $\beta_c^S$, and $\alpha_2 < \alpha_1$ are ordered intercepts. The strict log-odds of homology is $\ell_s = \ln[\Pr(Y = 2 \mid x)/\Pr(Y < 2 \mid x)] = \alpha_2 + u$.

#### Twilight models

In the twilight zone where strict homology signal weakens, hits are ordered by fold-level evidence from a three-class multinomial logistic regression over all 34 features (165 columns, including the 8 partial-domain descriptors) that treats “different fold” ($Y = 0$) as the reference class:

$$\Pr(Y = y \mid x) = \exp(\eta_y) / [1 + \exp(\eta_A) + \exp(\eta_H)], \quad \eta_A = \beta_0^A + \sum_{c=1}^{165} \beta_c^A z_c, \quad \eta_H = \beta_0^H + \sum_{c=1}^{165} \beta_c^H z_c, \quad (31)$$

with $\eta_0 = 0$ for $y = 0$ (different fold), $\eta_1 = \eta_A$ for $y = 1$ (same-fold analog) and $\eta_2 = \eta_H$ for $y = 2$ (remote homolog). Summing the two non-reference probabilities relative to $\Pr(Y = 0 \mid x)$ gives the combined log-odds $s_{fold}$ of sharing at least a common 3D fold:

$$s_{fold} = \ln[\exp(\eta_A) + \exp(\eta_H)] = \ln\{[\Pr(Y = 1 \mid x) + \Pr(Y = 2 \mid x)] / \Pr(Y = 0 \mid x)\}. \quad (32)$$

#### Regime switch

A smooth logistic gate $\omega$ on the strict log-odds $\ell_s$ blends $\ell_s$ into a capped twilight-zone predictor $\ell_t$ (Online Methods, equation (11)):

$$\omega = \{1 + \exp[(\ell_s + 2) / 0.6]\}^{-1}, \quad \ell_t = \min(s_{fold} - 1.2, \ell_s + 1.8), \quad \ell_{feat} = \ell_s + \omega(\ell_t - \ell_s). \quad (33)$$

In Supplementary Equation (33), weight $\omega$ equals 0.5 at $\ell_s = -2$ and falls from 0.9 to 0.1 as $\ell_s$ rises from −3.3 to −0.7, so confident matches retain $\ell_{feat} \approx \ell_s$. In the twilight zone ($\ell_s < -2$), shifting $s_{fold}$ by −1.2 and capping $\ell_t$ at $\ell_s + 1.8$ ranks distant same-fold matches above unrelated folds while preventing analogs from overtaking confident homologs.

#### Contact gate and sequence model

Isolated α-helices and coiled coils lack a globular 3D core and can superpose closely across unrelated families. To downweight alignments that superpose segments of backbone without conserving tertiary contacts, let $Q$ count pairs of aligned residue pairs separated by ≥6 sequence positions in both chains, let $K$ count conserved <8-Å contacts, and let $m_1 = K/\max(1, n)$ be conserved contacts per aligned pair. The tertiary-contact gate

$$g_{\text{gate}} = 1[Q > 0] \cdot \min\{1, \max(0, 1 - m_1 / 0.05)\} \quad (34)$$

turns positive only when the aligned span can hold a tertiary contact ($Q > 0$) yet conserves fewer than one contact per 20 aligned pairs ($m_1 < 0.05$), and blends the structural score $\ell_{\text{feat}}$ into a sequence-only fallback log-odds $s_{\text{seq}}$:

$$\ell = (1 - g_{\text{gate}})\ell_{\text{feat}} + g_{\text{gate}}\, s_{\text{seq}}. \quad (35)$$

Here $s_{\text{seq}}$ is a 16-column ridge-regularized logistic model driven by the binomial surprise of sequence identity, $I_{\text{seq}}(k, n) = \max\{0, -\ln \Pr[X \geq k]\}$ for $X \sim \text{Bin}(n, p_0)$ over $k$ identical pairs out of $n$ aligned pairs above background chance identity $p_0 = 0.07297$ (exact 0.07297112), plus natural cubic splines in $\ln n$, $\ln L_{\text{min}}$ (floored at 3.2581 and 3.4012) and $\ln L_{\text{max}}$. When $Q = 0$ (short peptide alignments of ≤6 residues), the gate stays closed ($g_{\text{gate}} = 0$).

#### Training data and fitting

All three models were fitted on 19,574 PDB domains (one per 40%-identity cluster, 30-2,700 residues, pre-January 2025, outside held-out E-value fold groups) after excluding 10,929 domains belonging to SCOPe40, sharing a PDB entry with SCOPe40, or matching SCOPe40 via MMseqs2 ($E \leq 10^{-3}$ at ≥40% identity over ≥80% coverage). Using SCOPe 2.08, CATH 4.4.0, ECOD v295.2 and Pfam 38.2, homologs share a superfamily or H-group without conflict (1,243,371 pairs); analogs share a fold in ≥2 classifications with no homology label, Pfam family/clan or sequence link (114,950 pairs); and different-fold pairs hold ≥2 classifications with no shared fold, Pfam family/clan or sequence link (123,179,853 pairs). All homologs and analogs (weight 1) plus 400,000 upweighted different-fold pairs formed 1.76 million rows aligned under default settings (weighted shares: 1.0% homologs, 0.09% analogs and 98.9% different folds).

Models were fitted by L-BFGS-B with a ridge penalty of 1,000 on the strict ordinal likelihood and 1,500 on the twilight multinomial likelihood. To focus capacity on borderline search decisions, rows received boundary weights: $1 + 3\sigma_{\text{sig}}(\ell_s + 3)$ (from 1.5 to 4, with logistic sigmoid $\sigma_{\text{sig}}$) on hard different-fold pairs reaching $\ell_s \geq -4.5$, 2.5 on same-fold analogs, 1.5 on sequence-distant homologs without a shared Pfam family, and 0.6 on easy homologs sharing a Pfam family.

Choices of features and hyperparameters were evaluated across five subsets of the training pool formed by randomly assigning fold groups to five splits. Each subset was scored by a model trained without any domain linked to it by fold, homology label, Pfam family/clan or sequence hit. Forward selection over groups of features added conserved contacts and neighbourhood burial and stopped when the next gain (0.0004) fell below 0.002. The ridge penalty of the strict model was chosen from seven values spanning 1 to 30,000, and the nested-core features, twilight formulation, boundary weights and switch constants were evaluated once across the same five splits.

*Group ablation across the five fold-disjoint splits.* To quantify the contribution of each feature group and architectural component without leakage, all 16 cumulative and leave-one-group-out (LOGO) configurations below were re-fitted from scratch inside each of the five training splits (re-estimating spline knots, standardization statistics, $p_0$, the 16-column sequence-fallback spline model, strict ordinal head, focal boundary weights and twilight multinomial head per fold; 22.85 million pairs across 19,039 domains). Starting from raw `tm_rigid_max` alone (three-level mean sensitivity 0.6845; strict recall at 0.1 wrong hits per query, S@0.1 = 0.3479), (a) the 17 global scores raise three-level mean by +5.32 pp (to 0.7377; S@0.1 +13.43 pp to 0.4822), and dropping (a) from the full model causes the largest collapse (−6.60 pp three-level mean, −12.07 pp fold, −18.06 pp S@0.1). Adding (b) the 9 conserved-contact and neighbourhood-burial features lifts fold sensitivity by +6.50 pp (0.4023 to 0.4673: +4.48 pp from conserved contacts and +2.02 pp from burial), and dropping (b) from the full model lowers fold sensitivity by −3.25 pp. Adding (c) the 8 nested-core features to a single bulk-weighted ordinal model gives only +0.10 pp at the fold level (0.4673 to 0.4683, not significant) while reducing S@0.1 (−1.04 pp); pairing (c) with (d) the focal two-head twilight model and strict-to-twilight switch unlocks +2.48 pp at the fold level (0.4683 to 0.4931) while keeping S@0.1 = 0.4816. In LOGO ablation, removing (c) alone lowers fold sensitivity by −1.62 pp (0.4765 to 0.4603, significant), removing the twilight head lowers fold sensitivity by −2.04 pp (to 0.4561, significant), and removing the strict head switch causes S@0.1 to drop by −4.22 pp (0.4816 to 0.4394). Finally, (e) the tertiary-contact sequence-fallback gate opens on 13.96% of held-out globular domain pairs and trades −0.98 pp superfamily and −1.66 pp fold sensitivity on curated globular domains (at unchanged S@0.1 = 0.4816) for complete suppression of high-scoring low-contact structural false positives: across 212 unrelated PDB pairs with rigid TM-score ≥ 0.50 and $g_{\text{gate}} > 0.5$, the gate eliminates 46 of 46 (100%) false positives reaching `prob_logodds` ≥ −2 (lowering the maximum log-odds from +0.67 to −2.68), and on an out-of-distribution 60-residue single α-helix pair (TM-score = 0.85, zero tertiary contacts) it suppresses predicted probability from 0.9545 to 0.0209.

**Five-fold leak-free group ablation of the 34-feature homology classifier.** Every configuration was re-fitted from scratch inside each training fold. Fam, SFam, Fold and 3-Mean report five-fold mean sensitivity up to the first false positive; S@0.1 and S@1.0 report strict homolog recall at 0.1 and 1.0 false positives per query (analogs counted as false positives); PR-AUC (H/F) reports pair-level precision-recall AUC for homologs (H) and same-fold pairs (F).

| Model / ablation | #Feat | Fam | SFam | Fold | 3-Mean | S@0.1 | S@1.0 | PR-AUC (H/F) |
| --- | --- | --- | --- | --- | --- | --- | --- | --- |
| C0: Raw `tm_rigid_max` | 1 | 0.9356 | 0.7509 | 0.3669 | 0.6845 | 0.3479 | 0.5654 | 0.7843 / 0.8053 |
| C1: (a) Global scores (ordinal) | 17 | 0.9794 | 0.8312 | 0.4023 | 0.7377 | 0.4822 | 0.6747 | 0.8616 / 0.8699 |
| C1b: (a)+(b1) + Conserved contacts | 23 | 0.9809 | 0.8382 | 0.4471 | 0.7554 | 0.4743 | 0.6945 | 0.8717 / 0.8811 |
| C2: (a)+(b) + Contacts & burial | 26 | 0.9813 | 0.8424 | 0.4673 | 0.7636 | 0.4840 | 0.6966 | 0.8746 / 0.8851 |
| C3: (a)+(b)+(c) + Nested-core (ord) | 34 | 0.9813 | 0.8430 | 0.4683 | 0.7642 | 0.4736 | 0.6900 | 0.8729 / 0.8854 |
| C4: (a)+(b)+(c)+(d) + Twilight switch | 34 | 0.9811 | 0.8424 | 0.4931 | 0.7722 | 0.4816 | 0.6836 | 0.8682 / 0.8850 |
| **C5: FULL = (a)-(e) (+ gate)** | **34** | **0.9800** | **0.8326** | **0.4765** | **0.7630** | **0.4816** | **0.6825** | **0.8663 / 0.8823** |
| LOGO −(a): Drop 17 global scores | 17 | 0.9629 | 0.7723 | 0.3558 | 0.6970 | 0.3011 | 0.5721 | 0.8216 / 0.8457 |

| | | | | | | | | |
|---|---|---|---|---|---|---|---|---|
| LOGO −(b): Drop 9 contacts & burial | 25 | 0.9800 | 0.8287 | 0.4440 | 0.7509 | 0.4801 | 0.6677 | 0.8590 / 0.8746 |
| LOGO −(b1): Drop 6 contacts only | 28 | 0.9800 | 0.8349 | 0.4696 | 0.7615 | 0.4877 | 0.6754 | 0.8644 / 0.8807 |
| LOGO −(b2): Drop 3 burial only | 31 | 0.9790 | 0.8285 | 0.4602 | 0.7559 | 0.4735 | 0.6789 | 0.8626 / 0.8779 |
| LOGO −(c): Drop 8 nested-core | 26 | 0.9800 | 0.8337 | 0.4603 | 0.7580 | 0.4828 | 0.6920 | 0.8706 / 0.8815 |
| LOGO −(d): Drop twilight (strict-34) | 34 | 0.9802 | 0.8359 | 0.4561 | 0.7574 | 0.4736 | 0.6885 | 0.8716 / 0.8835 |
| LOGO −(c,d): Strict-26 + gate | 26 | 0.9804 | 0.8357 | 0.4558 | 0.7573 | 0.4832 | 0.6949 | 0.8734 / 0.8834 |
| LOGO −(d): Drop strict (twilight-34) | 34 | 0.9788 | 0.8332 | 0.4877 | 0.7666 | 0.4394 | 0.6653 | 0.8632 / 0.8824 |
| LOGO −(e): Drop contact gate | 34 | 0.9811 | 0.8424 | 0.4931 | 0.7722 | 0.4816 | 0.6836 | 0.8682 / 0.8850 |

The sequence-fallback model was fitted on the same pool of 19,574 domains ($p_0 = 0.07297112$ measured on 4,000,000 unrelated pairs; ridge penalty 10 across 535,974 gated pairs comprising 27,633 homologs and 508,341 non-homologs), and compiled weights match training log-odds within $10^{-9}$ relative precision.

### Supplementary Note 6 | The index

`icarus index` builds a two-stage inverted index (`.icx`, Format 3) of a database of structures, and `icarus prefilter` (used by `icarus search --fast` and default search) returns candidate homologs. Stage 1 adapts constellation hashing from audio fingerprinting[23] to the map of Cα distances alongside local-geometry diagonal keys. Unlike 3D geometric hashing of Cartesian frames[24], constellation hashing encodes pairs of close-contact local minima by secondary structure, distances, order along the chain and chirality, and accumulates votes at consistent offsets of residue indices (tolerating insertions and two-offset circular permutations or swaps of domains). Stage 2 then runs a quantized-coordinate verification step directly inside the index.

#### Stage 1: landmarks, constellations and diagonal keys

For a structure of $L$ residues with 3D Cα coordinates $x_0, \ldots, x_{L-1}$ and internal distances $D_{ij} = \|x_i - x_j\|$, Stage 1 extracts tertiary-contact landmarks $\Lambda$ as strict local minima of the distance matrix:

$$\Lambda = \{(i, j) : j - i \geq 6,\ D_{ij} < 9\ \text{Å},\ D_{ij} < D_{i'j'}\ \text{for every grid neighbour}\ (i', j')\}, \quad (36)$$

where $(i', j')$ in Supplementary Equation (36) ranges over the eight adjacent cells $(i \pm 1, j \pm 1)$ of cell $(i, j)$ in the matrix (ties go to the lexicographically earlier cell), which produces ~0.68 contact landmarks per residue on folded AlphaFold models. Secondary structure from DSSP[4] maps to helix (H, G, I), strand (E, B) and coil.

Landmark $a = (i_a, j_a)$ with midpoint $\mu_a = (x_{i_a} + x_{j_a})/2$ pairs with up to 22 nearest landmarks within 18 Å on database targets (32 on queries), excluding landmarks on the same ridge ($|i_a - i_b| \leq 2$ and $|j_a - j_b| \leq 2$). Ordering $(p_0, p_1, p_2, p_3) = (i_a, j_a, i_b, j_b)$ with $p_0 \leq p_2$, the constellation key is an injective mixed-radix code of 13 discrete descriptors:

- the secondary-structure states of the four residues (81 combinations);
- the two contact distances $D_{p_0p_1}$ and $D_{p_2p_3}$, each in three classes (cutoffs 5.5 and 7 Å);
- the four cross-distances $D_{p_0p_2}$, $D_{p_1p_3}$, $D_{p_0p_3}$ and $D_{p_1p_2}$, each in four classes (cutoffs 6.5, 10 and 13.5 Å);
- the sequential order pattern of the four residues along the chain (consecutive, sharing a residue, interleaved or nested; 18 codes);
- the chirality of the tetrahedron of the four Cα atoms from the sign of $V = (1/6)(x_{p_1} - x_{p_0}) \cdot [(x_{p_2} - x_{p_0}) \times (x_{p_3} - x_{p_0})]$ (assigning chirality zero for nearly planar quartets with $|V| \leq 2$ Å$^3$);
- the two sequence separations $p_1 - p_0$ and $p_3 - p_2$, each in three classes (6-7, 8-30 and ≥31 residues);
- the cosines between local chain directions at the two ends of each contact, each in three classes (cutoffs −0.5 and 0.5).

Omitting exact indices and exact separations of sequence makes keys invariant to loop insertions, and all 816,293,376 constellation keys fit below $2^{30}$ with zero hash collisions.

Because short chains, coiled coils and extended helices can lack tertiary landmarks, Stage 1 adds intrinsic diagonal keys tagged in bit 31 (`0x8000_0000`) at weight 0.42 relative to constellation keys. On chains of $L \geq 9$ residues (stride 1 on queries and on targets with $L < 64$; stride 2 on targets with $L \geq 64$), each sampled position emits two local keys: a four-residue pattern on one face of an α-helix ($i - 4$, $i - 1$, $i$, $i + 3$) or one side of a β-strand ($i - 3$, $i - 1$, $i + 1$, $i + 3$) pairing a 9-class alphabet of amino acids with a 486-state 9-residue geometry code, and a contiguous 5-mer pairing an 8-class alphabet with a 27-state backbone code. On short chains of $3 \leq L < 9$ residues, each position emits a 3-mer pairing a 21-class alphabet of residues with an 81-state geometry code.

#### Inverted index storage and weights

Each occurrence of 32-bit key $\kappa$ in target $T$ at anchor $(i, j)$ is stored in `.icx` as a 4-byte posting $(T, i, j)$ packing a 14-bit slice-local model identifier with two 9-bit coarse anchor coordinates clamped at 511, $(\min(\lfloor i/8 \rfloor, 511), \min(\lfloor j/8 \rfloor, 511))$ (`POST_COORD_MAX = 511`), while `.icdb` and Stage-2 quantized coordinates store full unclamped chains up to 65,535 residues (`MAX_RESIDUES = 65,535`; AFDB v6 already tiles chains exceeding 2,700 residues into 1,400-residue fragments). Consequently, on single chains longer than 4,096 residues (such as giant experimental chains up to 4,534 residues), target landmarks beyond residue 4,096 clamp onto coarse bin 511 and smear Stage-1 offset votes against unclamped query indices (producing an empirical 7.0-fold drop in Stage-1 votes across residues 4,096-4,534 of `9T8H` chain B). Stage-2 coordinate verification and Stage-3 full alignment operate on unclamped 3D coordinates, and Stage 2 supplements offset-peak poses with a global 8-mer seed fallback across the top 240 Stage-1 candidates, preserving retrieval whenever N-terminal landmarks or 8-mer seeds advance the target to Stage 2. Ubiquitous keys whose document frequency $\mathrm{df}(\kappa)$ (count of distinct database structures containing $\kappa$) exceeds

$$c_{\mathrm{max}}(D) = \max(\mathrm{round}(0.025\ D), 100) \quad (37)$$

in a database of $D$ structures (~2.5% of the database) are omitted from the index because non-specific local motifs add posting traffic without fold discrimination. Every retained key $\kappa$ carries an inverse-document-frequency (IDF) voting weight[25]

$$w(\kappa) = \ln[D / \mathrm{df}(\kappa)], \quad (38)$$

multiplied by 0.42 when $\kappa$ is a single-position diagonal key (bit 31 set). Format 3 `.icx` files split databases into memory-mapped slices of $\leq 2^{26}$ postings (256 MiB) and ≤16,384 models while embedding the quantized coordinates of Stage 2 for cache-local verification, and `--shard-size` optionally splits large collections across shard files (`X.icx`, `X.icx.0001`, …) with identical outputs. For the 546,223 models of Swiss-Prot, `.icx` occupies 8.95 GB alongside 4.46 GB for `.icdb`.

#### Stage 1 voting and background subtraction

At query time, query keys absent from `.icx` are skipped, and each match of key $\kappa$ between query anchor $(i, j)$ and target posting $(T, i', j')$ adds weight $w(\kappa)$ to one coarse bin $b$ in the 2D plane of residue-index offsets:

$$b = (\lfloor (i' - i) / 8 \rfloor, \lfloor (j' - j) / 8 \rfloor). \quad (39)$$

Voting in the 2D offset plane $(i' - i, j' - j)$ rather than along a 1D diagonal $i' - i$ makes prefiltering tolerant to loop insertions: if a long insertion separates two contacting core elements near $i$ and $j$, all contacts bridging those two elements share the same offset pair $(i' - i, j' - j)$ and reinforce one 2D bin $b$. Each bin sums distinct keys $W_T(b) = \sum_{\kappa \to b} w(\kappa)$ once per target so tandem repeats cannot inflate a single cell, and 3 × 3 neighbourhood sums $\Phi_T(c) = \sum_{\delta \in \{-1, 0, 1\}^2} W_T(c + \delta)$ absorb ≤8-residue local shifts.

To suppress diffuse chance collisions on large or repetitive proteins, Stage 1 extracts the four top non-overlapping 3 × 3 blocks on target $T$ ($w_1 \geq w_2 \geq w_3 \geq w_4$, centres at Chebyshev distance ≥3 bins), estimates target-specific background clutter from the third and fourth peaks as $b_{bg} = (w_3 + w_4)/2$, and scores $T$ by

$$\Sigma_T = \max(w_1 - 0.75\, b_{bg}, 0.01\, w_1) + \max(w_2 - b_{bg}, 0) \quad (40)$$

(Online Methods, equation (12)), where $w_1$ captures collinear or loop-inserted homologs, $w_2$ retains the second offset regime of a circular permutation or domain swap, and random clutter cancels against $b_{bg}$. Targets whose total raw weight of votes across the entire plane cannot reach the admission cutoff of the Stage-2 pool are pruned by an exact upper-bound check before allocating an offset histogram.

#### Stage 2 coordinate verification and sequence deduplication

When $k$ candidates are requested from a database of $D$ structures, Stage 1 forwards an expanded shortlist of $P(k, D) = \min\{D, k + 1{,}800, \max[k + \min(\lfloor k/2 \rfloor, 700) + 250, k + \mathrm{clamp}(\lfloor D/140 \rfloor, 350, 1{,}650)]\}$ targets (adding 350 to 1,800 extra buffer candidates so 3D verification can rescue borderline Stage-1 hits). Stage 2 reads 16-bit quantized $C\alpha$ coordinates (1/16-Å resolution), 1-byte residue codes and 16-bit fractions of helix and strand directly from `.icx`. Up to six fast rigid Horn-Jacobi superpositions are seeded from the top Stage-1 offset peaks (testing up to two peaks within a ±5-residue band on the top 500 targets, plus a global 8-mer fallback). Each seed pose undergoes two strided Kabsch updates followed by sparse Fenwick-tree dynamic programming (maximum-weight longest increasing subsequence, LIS) chaining 3D-close residue pairs with weight $K(d; d_0(L_{min})) + 0.04 \max(\mathrm{BLOSUM62}, 0)$. Mutually exclusive branches also test one circular permutation (≥12 pairs, weight ≥4.2, penalty 1.4) or one two-body hinge split (≥15 pairs, weight ≥4.8, penalty 2.2).

Each verified target receives a strictly positive composite Stage-2 score combining 3D structural evidence ($\mathrm{struct}_{ev}$), sequence evidence ($\mathrm{seq}_{ev}$) and Stage-1 excess ($\mathrm{s1}_{ev}$) above the query’s median Stage-1 background $s_{1,bg}$:

$$\mathrm{score}_{S2} = \max(\mathrm{struct}_{ev} + \mathrm{seq}_{ev} + \mathrm{s1}_{ev} + 0.002 \ln[1 + \max(\Sigma_T, 0)] + 10^{-6}, 10^{-6}), \quad (41)$$

where $\mathrm{struct}_{ev}$ in Supplementary Equation (41) combines the standardized rigid score above null expectation, longer-chain TM-score and conserved-contact fraction damped by $(1 - 0.65\, g_{gate})$. In parallel, $\mathrm{seq}_{ev}$ combines binomial sequence-identity surprise and positive BLOSUM62 sum amplified by $(1 + 1.2\, g_{gate})$ when the contact gate $g_{gate}$ (Supplementary Equation (34)) opens on contact-poor helices, $s1_{ev} = 0.38 \ln\{1 + \max[(\Sigma_T - s_{1,bg})/\max(s_{1,bg}, 1), 0]\}$, and $0.002 \ln[1 + \max(\Sigma_T, 0)] + 10^{-6}$ breaks low-score ties deterministically.

Before returning $k$ candidates, an 8-hash amino-acid 4-mer MinHash filter (four 2-hash bands, 20% tolerance on chain length; bypassed when $L < 16$, >50% unknown residues or <4 distinct 4-mers) deduplicates the top $k/2$ prefix by admitting at most 16 near-identical copies per sequence cluster while preserving exact self-hits. Retained $k$ candidates are then sorted by $\text{score}_{S2}$. In `icarus search --fast`, each query aligns a guaranteed top quota of $\max(550, \min(1{,}100, \text{round}(800\, D / 10^5)))$ Stage-2 candidates (scaling linearly from 550 up to 1,100 around $D = 10^5$) plus any additional candidate reaching $\text{score}_{S2} \geq 0.62$ up to 1,800 (default-level budgets appear in Supplementary Note 7).

#### Choice of index constants

The cutoff of contact distance (9 Å) and minimum separation in sequence (6 residues) were fixed prior to tuning. Partner radius (18 Å), query partner count (32), bin width (8 residues), classes of chain direction, two-block voting, IDF weights and the 2.5% posting cap (smallest cap within 0.005 of peak retention) were chosen on the first 100 queries of the AlphaFold candidate-reranking set against 99,204 models of Swiss-Prot. The remaining 99 queries provided the evaluation set for main-text retention, prefilter timings in Extended Data Fig. 8 and the full search of Swiss-Prot in Fig. 3d.

### Supplementary Note 7 | Default search level and database family tree

Because remote homologs can share few index keys directly with the query while sharing many with an intermediate relative, default `icarus search` runs two rounds of iterative neighbour expansion (controlled by the `--lender-*` CLI options), a structural analogue of intermediate-sequence search[26,27]. Separately, `icarus cluster` builds a UPGMA family tree (`.ict`) of a database (or directly from any aligner’s pairwise similarity table via `icarus cluster --from-scores`, with `icarus rerank` applying the resulting tree to any search output). Fast mode (`--fast`, single-pass index; Supplementary Note 6), default search (index plus two-round neighbour expansion) and sensitive mode (default search reranked with `.ict`, matching the web server) form the three search modes alongside the unfiltered `--exhaustive` reference.

#### Default search level

To maintain high recall on small benchmarks while keeping runtime sublinear on multi-proteome repositories, every per-query budget at the default search level scales with database size $D$ via $f(D; a_{100k}, a_{min})$, parameterized by a small-database floor $a_{min}$ and a 100,000-structure reference budget $a_{100k}$:

$$f(D; a_{100k}, a_{min}) = \max(a_{min}, \text{round}(a_{100k}\, D / 10^5)) \text{ for } D \leq 10^5, \quad \text{and } \text{round}(a_{100k} \sqrt{(D / 10^5)}) \text{ for } D > 10^5. \quad (42)$$

Four budgets derive from Supplementary Equation (42):

- **Round-0 floor and cap:** $N_{floor}(D) = f(D; 800, 260)$ and $N_{max}(D) = f(D; 1{,}500, 360)$. Round 0 aligns the top $N_{floor}$ Stage-2 candidates of query $q$ plus further candidates with $\text{score}_{S2} \geq 0.58$ up to $N_{max}$.
- **Intermediate hits per round:** $M(D) = f(D; 85, 40)$, each contributing up to 100 index candidates (`--lender-candidates 100`) when its longer-chain rigid TM-score with $q$ exceeds 0.4 (`--lender-tm 0.4`).

- **Round expansion cap:** $C_1(D) = f(D; 750, 300)$ candidates added in round 1 and $C_2(D) = \text{round}(0.65\ C_1(D))$ in round 2.

On SCOPe40 (11,211 domains), these formulas give $N_{\text{floor}} = 260$, $N_{\text{max}} = 360$, $M = 40$ and $C_1 = 300$; on 100,000 models, 800, 1,500, 85 and 750; and on 546,223 Swiss-Prot models, 1,870, 3,506, 199 and 1,753.

*Selection of diverse intermediates.* To avoid spending all $M$ stepping-stone slots on near-identical paralogs, newly aligned hits with longer-chain rigid TM-score > 0.4 are stratified into four bands of rigid TM-score (bands 0-3 cut at 0.50, 0.62 and 0.78 for `--lender-tm 0.4`) and filtered into a diverse pool of at most $3M$ candidates (`select_bridge_lenders`). Candidates with >1.5-fold mismatch in chain length are downweighted, and candidates are drawn round-robin in band order [1, 0, 1, 2, 0, 3] (sampling mid-similarity bands 0 and 1 twice as often as >0.78 copies in band 3 because moderately diverged relatives bridge further into the superfamily) while preferring distinct 4-hash 4-mer MinHash sketches and assigning near-duplicate discount $d_m = 1/(1 + \text{dups}_m)$.

*Weighted greedy coverage and voting.* Up to $M$ intermediates $m$ are selected from the $3M$ pool by weighted maximum coverage[28], greedily picking the hit maximizing $|\text{new}(m)| \cdot [0.45 + 0.55 \min(\text{tm}_{q,m}, 0.85)] \cdot d_m$, where $|\text{new}(m)|$ counts unaligned targets in the cached top-100 Stage-2 list of $m$ and $\text{tm}_{q,m}$ is the longer-chain rigid TM-score between query $q$ and $m$. Each unaligned target $t$ proposed by one or more selected intermediates ($m \rightarrow t$) accumulates vote weight

$$V(t) = \sum_{m \rightarrow t} b_w(m) \cdot [0.5 + \max(\text{score}_{S2}(m, t), 0)] / (8 + \text{rank}_m(t)), \quad (43)$$

where the bridge weight $b_w(m)$ in Supplementary Equation (43) equals $\text{tm}_{q,m} \cdot d_m$ for $\text{tm}_{q,m} \leq 0.75$ and tapers to $[0.75 + 0.30(\text{tm}_{q,m} - 0.75)] \cdot d_m$ above 0.75 so near-identical paralogs do not drown out mid-distance bridges, $\text{score}_{S2}(m, t)$ is the Stage-2 score between $m$ and $t$, and $1/(8 + \text{rank}_m(t))$ prioritizes top-ranked neighbours (zero-based $\text{rank}_m(t) \in \{0, \ldots, 99\}$). Proposed candidates are sorted by $V(t)$ descending and truncated at $C_r(D)$ in round $r \in \{1, 2\}$.

*Two-pass alignment of lower-confidence candidates.* High-confidence candidates run full four-round alignment directly, whereas lower-confidence candidates ($\text{score}_{S2} < 0.50$ in round 0, or <3 supporting intermediates and $V(t) < 0.22$ in rounds 1 and 2) run the light first pass of Supplementary Note 8 and undergo full realignment when pass-1 log-odds reaches $\geq -5.0$ (or is unavailable). Algorithm 7.1 summarizes default search.

**Algorithm 7.1 | Default-level search of query q against D structures**

```
P ← Stage-2 index candidates of q (up to N_max(D))
C ← top N_floor(D) of P, plus further hits in P with score_S2 ≥ 0.58
F ← {(t, sure = [score_S2(q, t) ≥ 0.50]) : t ∈ C};   I ← C
for round r = 0, 1, 2:
    align q with every (t, sure) ∈ F (full pass if sure, else two-pass)
    if r = 2: stop
    E ← newly aligned t with rigid TM-score(q, t) > 0.4, not yet used for expansion
    Pool ← ≤ 3M(D) diverse intermediates from E across 4 TM bands with discounts d_m
    for m ∈ Pool without cached list: Nbrs[m] ← top 100 Stage-2 candidates of m
    L ← ≤ M(D) intermediates from Pool by weighted greedy coverage outside I
    rank targets in ⋃_{m ∈ L} Nbrs[m] \ I by vote V(t) (Supp. Eq. 43); keep top C_r(D)
    F ← {(t, sure = [votes(t) ≥ 3 or V(t) ≥ 0.22])};   I ← I ∪ {t}
report every aligned pair once (E-values count all D structures; tree score if .ict present)
```

Lists of neighbours are cached across queries, self-searches align each unordered pair once, E-values count all $D$ structures, and `--parts` partitioning applies to `--fast`, `--exhaustive` and `--pairs`. On the 546,223 models of Swiss-Prot, default `icarus search` aligned 3,528.3 structures per query on average (median 3,309; 0.65% of the database) in 186.9 CPU-seconds per query (584.6 s wall-clock, 4.08 GB peak RAM on 32 threads; Supplementary Note 8), compared with 3,972.5 candidates per query (median 4,000, 3,999 non-self) in 192.7 CPU-seconds per query (639.8 s wall-clock, 6.50 GB peak RAM) for LoL-align realigning Foldseek `-s 9.5 -e inf --max-seqs 4000` candidates. Across the 99 queries over 99,204 annotated targets in Swiss-Prot, default `icarus search` retains 75.35% of true homologs per query, significantly exceeding both Foldseek `-s 9.5 -e inf --max-seqs 4000` at 65.52% (+9.83 pp, 95% query CI +6.15 to +13.95 pp, fold-group CI +6.26 to +15.28 pp, Benjamini-Hochberg $q = 2.3 \times 10^{-7}$) and default Foldseek `-e 10 --max-seqs 2000` at 59.87% (+15.48 pp, $q = 2.4 \times 10^{-10}$), and reaches 0.7211 sensitivity on `other folds` (+8.40 pp over LoL-align at 0.6371, query CI +4.30 to +12.70 pp, fold-group CI +3.56 to +13.30 pp, $q = 1.4 \times 10^{-5}$; +4,870 more homologs before the first false positive, 18,185 versus 13,315, Wilcoxon $P = 4.8 \times 10^{-7}$) and 0.6858 on `look-alikes` (+5.51 pp over 0.6307, query CI +1.29 to +9.83 pp, fold-group CI +1.00 to +10.99 pp, $q = 0.0098$) at 3.0% lower CPU time, 8.6% shorter wall time and 37.2% less peak memory. Meanwhile, `--fast` (mean 1,404.9, median 1,221 candidates; 30.7 CPU-seconds per query, 96.9 s wall-clock, 3.64 GB RAM) retains 67.11% and reaches 0.6607 (`other folds`) and 0.6398 (`look-alikes`), statistically matching LoL-align across retention (+1.58 pp, $q = 0.50$), `other folds` (+2.36 pp, $q = 0.27$), `look-alikes` (+0.91 pp, $q = 0.94$) and homolog count (13,187 versus 13,315, $P = 0.39$) at 6.27-fold lower CPU cost while significantly exceeding default Foldseek (+7.24 pp retention, $q = 6.3 \times 10^{-4}$). In a candidate-cap sensitivity comparison, halving LoL-align’s cap to `--max-seqs 2000` (1,992.7 mean candidates) lowers its cost 2.075-fold to 92.9 CPU-seconds per query (315.0 s wall-clock, 6.45 GB RAM) while reducing retention to 60.35% and sensitivity to 0.5968 (`other folds`) and 0.5931 (`look-alikes`; Supplementary Table 4, Control 2).

#### Scaling and retention across database sizes

Floors for small databases and the 0.4 threshold on rigid TM-score were selected on 5,500 domains from the training pool of Supplementary Note 5, while round count, list length (100) and greedy ordering of coverage were chosen on 100,000 unlabelled models of Swiss-Prot outside the 200-query AlphaFold benchmark (see Supplementary Note 1 for partial unlabelled overlap with the AlphaFold test sets).

For exhaustive hits with probability of homology ≥ 0.5 at 100,000 models, greedy ordering of intermediates retained +1.3 pp more hits than ordering by TM-score (0.909 versus 0.896). Across nested databases of Swiss-Prot of 100,000, 200,000 and 446,620 models, neighbour expansion retained 0.909, 0.902 and 0.898 of exhaustive hits while aligning 2.6%, 2.3% and 2.2% of the database, versus 0.844, 0.841 and 0.837 for the index alone at equal budgets and 0.64, 0.56 and 0.47 for Foldseek (≤2,000 hits).

#### Database family tree (icarus cluster)

`icarus cluster DB.icdb` builds a hierarchical family tree `DB.ict` and table `DB.clusters.tsv` in three steps with four constants: family log-odds threshold $h_{\text{fam}} = 8.0$, mutual flexible coverage 0.5 (`min(tm_flex_q, tm_flex_t)`), 100 index candidates per structure (`101` requested to allow for the self-hit) and 3,000 fixed-seed random pairs. Because the UPGMA tree engine consumes only sparse pairwise similarities and a background floor, `icarus cluster --from-scores <FILE>` exposes the exact same builder directly on any aligner’s tab-separated similarity file (plain or `.gz`, headered or `--no-header`, selecting columns by name or 0-based index via `--query-col`,

`--target-col`, `--score-col`, optional `--names` subsetting, directed symmetrization `--sym avg|max|min` [default `avg`], per-node cap `--top-k` [default `200`], automatic 3,000-pair deterministic random floor or explicit `--floor`, and automatic filtering of `NaN`/infinite/Foldseek `INT32_MIN` sentinels $\leq -10^8$). By default `--from-scores` builds a one-stage UPGMA tree and writes a standard `icarus-tree-2 .ict` file (`db_hash = 0`, optional `--clusters <FILE>`); supplying `--fam-thresh <SCORE>` with optional single or comma-separated `--cov-col` and `--cov-min` (default `0.5`) enables two-stage family-then-representative clustering.

1. **Step 1 (alignments of neighbours and background floor).** Every structure is aligned to its top 100 index candidates plus the 3,000 random pairs in breadth-first order for cache locality. The background floor $f_0$ is set to the median `prob_logodds` of those 3,000 random pairs.

2. **Step 2 (within-family UPGMA).** Edges meeting $\min(\mathrm{tm}_{\mathrm{flex,q}}, \mathrm{tm}_{\mathrm{flex,t}}) \geq 0.5$ and $\ell \geq 8.0$ undergo unimputed unweighted average-linkage (UPGMA) merging within connected components down to mean log-odds 8.0. Each finalized family selects as representative the member maximizing mean internal log-odds over measured intra-family pairs.

3. **Step 3 (monotone upper tree over representatives).** Representatives are indexed and aligned to their 100 nearest representatives with cross-family edge weights $|F_a| \cdot |F_b|$ and unmeasured pairs imputed at $f_0$. Weighted UPGMA merges families down to $f_0$ and joins any remaining roots sequentially at exact height $f_0$ in decreasing order of size. This rule guarantees monotone heights within Step 2 and Step 3 (0.55-1.44% of merges at the boundary between Steps 2 and 3 can sit above a lower intra-family merge).

*Query placement and tree ranking.* When `DB.ict` is present, `icarus search` leaves every coordinate alignment, TM-score and E-value untouched and appends a ranking column averaging direct pairwise log-odds $\ell(q, t)$ with hierarchical clade similarity $T(q, t)$; identically, `icarus rerank <HITS> <TREE>` reads pairwise hits from any aligner (plain, `.gz` or stdin `-`) and any `.ict` file (built from `.icdb` or `--from-scores`, without needing `.icdb`), applies external placement (`Tree::place`, default) or exact in-tree merge height (`Tree::joined`, `--in-tree`), appends the six-decimal `tree` score column (`NA` on sentinel rows) and sorts each query’s hits descending by `tree` (`--no-sort` preserves input order):

$$\mathrm{tree}(q, t) = [\ell(q, t) + T(q, t)] / 2. \quad (44)$$

For an indexed query $q$ already present as a leaf of `DB.ict`, $T(q, t)$ equals the log-odds merge height of the lowest common ancestor $\mathrm{LCA}(q, t)$. An external query $q$ absent from `DB.ict` is placed virtually where UPGMA average linkage would graft it onto the fixed tree. Unaligned database leaves take conservative fill score $s_{\mathrm{fill}} = \min(\min_{\mathrm{t\ aligned}} \ell(q, t), f_0)$, and one prefix-sum array in tree leaf order computes the exact mean log-odds $\bar{s}(q, x)$ across the $n_x$ leaves of every subtree $x$ in $O(D)$ total time. Query $q$ attaches to node $home$ maximizing $\theta(x) = \min(\bar{s}(q, x), \mathrm{height}(x))$ subject to $\theta(x) > \mathrm{height}(\mathrm{parent}(x))$: targets $t$ inside $home$ receive $T(q, t) = \bar{s}(q, home)$, and walking upward through each ancestor $a$ and sibling clade $sib$ assigns targets $t \in sib$ the exact size-weighted average-linkage similarity of $\{q\} \cup x$ to $sib$:

$$T(q, t) = [\bar{s}(q, sib) + n_x \cdot \mathrm{height}(a)] / (n_x + 1), \quad (45)$$

where $n_x$ in Supplementary Equation (45) is the leaf count of child clade $x$ below $a$, combining the direct mean score $\bar{s}(q, sib)$ of $q$ (weight 1) with the precomputed merge $\mathrm{height}(a)$ of $x$ and $sib$ (weight $n_x$).

*Selection on development data and leave-out evaluation.* The budget of 100 candidates and cutoff of 8.0 were chosen on a 3,203-domain split of a 14,800-domain collection. To evaluate unseen external queries excluded from the database and its tree, we held out 15%, 15% and 25% of PDB-test-5k, AF-dom-test-8k and AF-test-2k within each CATH fold group plus 20% of

SCOPe40 queries within each SCOP fold: 829 domains of PDB-test-5k (726 queries with a remaining homolog against 4,715 targets), 1,200 of AF-dom-test-8k (1,083 against 6,800), 503 of AF-test-2k (437 against 1,497) 712 of SCOPe40 (689 queries and 450 metafold queries against 10,499 targets), plus 20% of post-2025 PDB-2025 (365 ECOD X-group and 359 agreed-label queries against 1,489 targets). Each reduced database and `.ict` tree was rebuilt from scratch identically for ICARUS2 and every competing aligner (Supplementary Table 11, Supplementary Fig. 8 and Supplementary Table 4, Control 3).

**Supplementary Table 11 | Symmetric true leave-out evaluation of UPGMA family-tree reranking across ICARUS2 and competing aligners.** Mean per-query sensitivity up to the first false positive on stratified held-out queries searched against reduced databases whose UPGMA trees exclude all query structures (external placement via `Tree::place`). For each competing aligner, the best-performing own-tree configuration is shown (`FS bits`: exhaustive Foldseek ranked by bit score; `FS E`: exhaustive Foldseek ranked by $-\log_{10} E$; full 1-stage and 2-stage configurations plus post-2025 PDB-2025 leave-out appear in Supplementary Table 4, Control 3 and Supplementary Fig. 8). Paired differences show 95% bootstrap confidence intervals across queries (`q CI`) and across fold groups (`g CI`; 2,000 bootstrap draws; full symmetric leave-out *P*- and FDR *q*-values in `Paired_Pvalues_FDR`). Raw leave-out and full-database averages are not directly comparable because evaluating the held-out query subset against a 15-25% smaller target and decoy pool shifts baseline pairwise sensitivity by the same amount (for example, +2.1, +0.8 and +5.2 pp on PDB-test-5k, AF-dom-test-8k and PDB-2025), whereas matched comparisons on identical queries and reduced targets show that out-of-tree placement trails in-tree reranking by 0.3 to 0.7 pp across superfamily sets (2.4 pp exhaustive and 2.6 pp default on SCOPe40 consensus-metafold folds).

| Benchmark (*n* scored) | Level | ICARUS2 pairw. (def / exh) | ICARUS2 + own tree (LO; def / exh) | ICARUS2 + own tree (in tree; def) | LoL-align (pairw. → + own tree LO) | Other competitors + own tree (LO) | ICARUS2 LO minus def [q CI] / [g CI] | ICARUS2 LO minus in-tree [q CI] / [g CI] |
|---|---|---|---|---|---|---|---|---|
| PDB-test-5k (726) | Main | 0.862 / 0.865 | 0.920 / 0.928 | 0.926 | 0.865 → 0.914 | FS bits 0.905; FS E 0.889; Reseek 0.797 | +0.058 [+0.049, +0.068] / [+0.035, +0.074] | −0.006 [−0.013, −0.0002] / [−0.015, +0.001] |
| AF-dom-test-8k (1,083) | Main | 0.805 / 0.804 | 0.859 / 0.860 | 0.866 | 0.780 → 0.820 | FS bits 0.829; FS E 0.812; Reseek 0.751 | +0.054 [+0.046, +0.063] / [+0.033, +0.074] | −0.007 [−0.013, −0.001] / [−0.016, +0.003] |
| AF-test-2k (437) | Main | 0.816 / 0.814 | 0.831 / 0.832 | 0.835 | 0.815 → 0.836 | FS bits 0.826; FS E 0.806; Reseek 0.788 | +0.015 [+0.003, +0.026] / [+0.0003, +0.027] | −0.003 [−0.011, +0.003] / [−0.011, +0.005] |
| SCOPe40 (689) | Family (metafold) | 0.934 / 0.935 | 0.950 / 0.950 | 0.950 | 0.925 → 0.952 | TM-align 0.952; FS bits 0.939; DALI 0.919 | +0.016 [+0.009, +0.024] / [+0.007, +0.027] | +0.0001 [−0.005, +0.006] / [−0.007, +0.007] |

| | | | | | | | | |
|---|---|---|---|---|---|---|---|---|
| SCOPe40 (689) | Superfamily (metafold) | 0.755 / 0.747 | 0.829 / 0.833 | 0.830 | 0.744 → 0.816 | TM-align 0.826; DALI 0.795; FS bits 0.749 | +0.074 [+0.061, +0.087] / [+0.045, +0.102] | −0.001 [−0.010, +0.009] / [−0.013, +0.011] |
| SCOPe40 (689) | Fold (metafold) | 0.349 / 0.337 | 0.460 / 0.473 | 0.486 | 0.320 → 0.437 | TM-align 0.446; DALI 0.364; FS bits 0.285 | +0.111 [+0.095, +0.127] / [+0.072, +0.153] | −0.026 [−0.037, −0.015] / [−0.063, −0.003] |
| SCOPe40 (450) | Metafold | 0.111 / 0.106 | 0.183 / 0.187 | 0.183 | 0.092 → 0.162 | TM-align 0.178; DALI 0.134; FS bits 0.063 | +0.072 [+0.056, +0.091] / [+0.004, +0.178] | +0.0002 [−0.003, +0.003] / [−0.006, +0.006] |
| SCOPe40 (689) | Fold (per-fold SCOP) | 0.229 / 0.218 | 0.341 / 0.351 | 0.383 | 0.230 → 0.354 | TM-align 0.314; DALI 0.278; FS bits 0.207 | +0.112 [+0.096, +0.128] / [+0.069, +0.156] | −0.041 [−0.055, −0.029] / [−0.086, −0.009] |

External placement recovers in-tree sensitivity within 0.7 pp (≤0.007 absolute) across PDB-test-5k, AF-dom-test-8k, AF-test-2k and the family, superfamily and metafold levels of SCOPe40. Only fold-level sensitivity on SCOPe40 drops significantly when queries are excluded: −2.6 pp under consensus metafolds (0.486 to 0.460 for default; 0.503 to 0.473 for exhaustive) and −4.1 pp under per-fold boundaries of SCOP (0.383 to 0.341; 0.391 to 0.351 for exhaustive), while still exceeding pairwise search alone by +11.1 to +13.6 pp. Applying the identical UPGMA tree-reranking algorithm across all five all-against-all benchmarks (`icarus cluster --from-scores` and `icarus rerank`; verified to 5-6 decimal parity on PDB-2025) yields strictly positive lifts on 412 of 412 within-method tests (397 of 412 significant at global FDR $q \leq 0.05$; Supplementary Fig. 8, Supplementary Table 4 Control 3, and `Paired_Pvalues_FDR`). Under strictly symmetric tree-versus-tree comparison (both in-tree and canonical external leave-out), ICARUS2 + own tree ranks first on four of five all-against-all benchmarks: PDB-test-5k (0.912 in-tree / 0.928 leave-out versus 0.894 / 0.914 for two-stage LoL-align + own tree, +1.8 / +1.4 pp, significant across both queries and fold-group clusters, $P \leq 0.014$; 0.891 / 0.905 for exhaustive bit-score Foldseek + own tree), AF-dom-test-8k (0.855 / 0.860 versus 0.827 / 0.829 for exhaustive bit-score Foldseek + own tree and 0.818 / 0.820 for LoL-align + own tree; all +2.8 to +10.9 pp significant across queries and fold groups, cluster $P \leq 0.0030$), post-2025 PDB-2025 (0.483 in-tree / 0.531 leave-out ECOD X-group versus 0.470 / 0.522 for KPAX + own tree, 0.465 / 0.507-0.512 for LoL-align + own tree, 0.429 / 0.473 for DALI + own tree, 0.417 / 0.469 for exhaustive bit-score Foldseek + own tree, 0.408 / 0.462 for TM-align + own tree, 0.351 / 0.397 for Reseek + own tree and 0.273 / 0.306 for mirrored `US-align -mm 7` + own tree), and full 11,211-domain SCOPe40 under consensus metafolds (0.503 in-tree / 0.473 leave-out fold, group-weighted fold 0.415 / 0.397, beating LoL-align + own tree at 0.441 / 0.437 and DALI + own tree at 0.383 / 0.364 across queries and group weighting, while matching TM-align + own tree at 0.482 / 0.446 and weighted fold 0.409 / 0.391 at the fold-group cluster and group-weighted levels, $P = 0.20$ and 0.73). On AF-test-2k full-length chains, where pairwise LoL-align slightly exceeds pairwise ICARUS2, symmetric tree reranking preserves that ordering: LoL-align (logit probability) + own tree (0.854) edges ahead of ICARUS2 + own tree (0.844; query $P = 1.8 \times 10^{-4}$, fold-group cluster tie $P = 0.22$), while raw LoL-align + own tree (0.847), exhaustive bit-score Foldseek + own tree (0.847) and all canonical leave-out arms (0.826-0.839) are statistically tied ($P \geq 0.11$). On

Swiss-Prot (546,223 models), transferring ICARUS2’s precomputed `afdb-swissprot.ict` to unsupervised quantile-mapped competitor scores adds modest +0.3 to +1.6 pp gains comparable to ICARUS2’s +1.1 to +1.8 pp lift (leaving ICARUS2 default + tree at 0.732 ahead of cross-tree LoL-align at 0.640 by +9.2 pp, $q = 3.3 \times 10^{-6}$, cluster $P = 0.0010$), confirming that ICARUS2’s proteome-scale lead is driven by its pairwise 3D index and homology score.

### Supplementary Note 8 | Speed, GPUs and distributed execution

#### Pairwise alignment runtime

We timed 108 structure pairs from RIPC (40 pairs) and SISY of Mayr et al. (68 pairs, distinct from SISYPHUS) as one process per pair on a single core of an idle Intel Xeon w5-3435X node, including process start-up and I/O. Medians of the two sets were 0.017-0.020 s per pair for ICARUS2 versus 0.027-0.028 s for TM-align, 0.030-0.032 s for US-align, 0.044-0.061 s for rigid KPAX (0.055-0.067 s flexible), 0.050 s for Foldseek TM-align mode, and 0.174-0.193 s for FATCAT 2.0. Across 16,680 candidate pairs of the AlphaFold search on 32 threads, per-pair CPU time was 27.5 ms for ICARUS2, 11.7 ms for Reseek (reporting only hits above its threshold), 49.4 ms for LoL-align, 292 ms for TM-align, 369 and 422 ms for rigid and flexible KPAX, 636 ms for US-align, 1,077 ms for DALI, and 1,080 and 1,097 ms for flexible and rigid FATCAT 2.0 (11- to 40-fold slower than ICARUS2 across TM-align, KPAX, US-align, DALI and FATCAT 2.0; single-process peak RSS 310 and 347 MiB across the 32-worker pool, matching the multi-process accounting used for TM-align, US-align and KPAX).

#### Database search runtime

On SCOPe40 (119 queries from two chunks of the LoL-align benchmark against 11,211 domains on 4 threads), unfiltered `--exhaustive` search took 38.7 CPU-seconds per query for ICARUS2 versus 35.1 for LoL-align; default `icarus search` took 5.9, `--fast` took 4.2 and Foldseek took 0.095 CPU-seconds.

Searching all 546,223 models of Swiss-Prot with 99 queries on 32 threads took 186.9 CPU-seconds per query (584.6 s wall-clock, 4.08 GB peak RAM) for default `icarus search` (3,528 aligned candidates on average, 0.65% of the database), versus 192.7 CPU-seconds per query (639.8 s wall-clock, 6.50 GB peak RAM) for LoL-align (3,973 candidates on average, Foldseek included; 92.9 CPU-seconds and 6.45 GB at `--max-seqs 2000`; 62.0 on Foldseek hits at $E \leq 10$, ~1,140 candidates), and 3.1 CPU-seconds (2.98 GB) for Foldseek alone. One-time indexing of Swiss-Prot took 1,767 CPU-seconds (90 s wall-clock).

Prefiltering all 99 queries against Swiss-Prot on 32 threads took 3.2 s wall-clock (70.1 CPU-seconds, 1.47 GB in-memory index; 9.7 s from disk) versus 5.1 s (121.1 CPU-seconds, 3.03 GB; 5.15 s and 3.04 GB from disk) for the Foldseek `-s 9.5 --max-seqs 4000` prefilter (unchanged within 0.2% from `--max-seqs 2000`), so pairwise alignment of candidates dominates runtime (23.1 CPU-ms per pair on one thread across 1,000 candidates versus 35.8 CPU-ms for LoL-align in domain mode). On the same node, `--fast` aligned 1,405 candidates per query (1,100 to 1,800) in 30.7 CPU-seconds, and exhaustive search on ten sampled queries took 5,456 versus 193.4 CPU-seconds at default (a 28-fold speedup). Across 200 queries of PDB-test-5k against 5,544 domains, two-pass exhaustive search took 37.4 CPU-seconds per query versus 33.3 for exhaustive LoL-align, while default search (641 candidates, with two-pass screening on lower-confidence candidates) and `--fast` took 8.8 and 8.1 CPU-seconds (0.24 and 0.22 of exhaustive runtime).

*Tree construction time.* Building the family tree of SCOPe40 with `icarus cluster` aligned 1,276,433 pairs (114 per domain) in 5.0 CPU-hours on 32 threads, and building the 546,223-model Swiss-Prot tree aligned 43,307,262 pairs (~227 CPU-hours of alignment; comparable in order of magnitude to running Foldseek-prefiltered LoL-align on the same neighbor graph, while Foldseek alone builds an all-against-all neighbor graph even faster). Query-time reranking with `.ict` adds <0.5 s across 99 Swiss-Prot queries.

#### Two-pass exhaustive search

In `--exhaustive` searches, a light first pass (two rounds of refinement, ≤750 seeds, stride-2 scoring on the grid, base shortlist 2, no refits and one finalized assembly) screens every pair with the existing model of homology and forwards only pairs with log-odds ≥ −5 (0.7% probability) or lacking a score to full four-round alignment (5.5% on the 200-query subset of Supplementary Fig. 3 and 5.7% across full SCOPe40, with 4.60% of the 39,974,860 non-self ordered pairs retaining final log-odds ≥ −5). Because the −5 cutoff was chosen after inspecting relatives of SCOPe40, SCOPe40 is not an independent test of that threshold.

On 200 random queries of SCOPe40 against 11,211 domains (2,242,200 pairs, two alternating runs per mode on an exclusive 16-core, 32-thread Intel Xeon w5-3435X; Supplementary Fig. 3), two passes took 8.8 CPU-hours (998 s wall-clock) versus 15.8 CPU-hours (1,787 s) for one full pass, a 1.79-fold speedup on SCOPe40 (and 1.56-fold across all 19,840,800 pairs of the 200-query AlphaFold search at an identical $E \leq 1$ false-positive ratio of 0.883), and repeated runs wrote identical outputs. Under consensus metafolds, sensitivity stayed at 0.955 at the family level, shifted by −0.2 pp at the superfamily level (0.775 to 0.773 across 12 changing queries of 200; exact Wilcoxon $P = 0.021$, within-level Benjamini-Hochberg $q = 0.042$, table-wide 8-test $q = 0.103$) and changed by −0.3 pp at the fold level (0.370 to 0.367, not statistically significant), whereas the light pass alone lowered fold sensitivity by 1.8 pp (0.370 to 0.352). Explicit lists of pairs and high-confidence prefiltered hits execute a single full pass directly.

#### GPU acceleration

Compiled with `--features gpu` and `ICARUS_GPU=1`, grid scoring of seeds and refinement of placements run on NVIDIA GPUs through custom Rust kernels (`cuda-oxide`). Device kernels follow the exact order of CPU floating-point operations without fused multiply-add instructions so every placement and row of output matches the CPU path identically. On one quarter of an HPC node (24 physical Intel Xeon Platinum 8468 cores, 48 threads via 2× SMT, and one NVIDIA H100 80 GB GPU), GPU offloading raises throughput 1.69-fold at 1 thread (244 to 414 pairs per second), 1.50-fold at 24 threads (4,168 to 6,270) and 1.15-fold at 48 threads (6,602 to 7,606; Fig. 4c), and reduces host CPU time at 48 threads to 59% of the CPU-only run (226 versus 381 CPU-seconds).

#### Distributed execution across machines

With `--parts N`, `icarus search` splits the sorted list of pairs into $N$ contiguous slices of equal estimated CPU cost under the pair-cost formula $10 + 0.05(L_q + L_t) + 0.0005L_qL_t$ (combining fixed per-pair overhead, linear grid work in chain lengths $L_q$ and $L_t$, and quadratic DP work $L_qL_t$; fitted on 12,000 pairs of SCOPe40). Workers sharing a filesystem claim slices lock-free via atomic creation of directories, rewrite a 30-s heartbeat with exponential-backoff retries, and release their claim if stalled >300 s on `CLOCK_BOOTTIME`. Slices whose heartbeat ages past 10 min or whose local process exited are reclaimed automatically from checkpoints written every 20,000 pairs.

The worker completing the final slice concatenates all parts in order, so the merged output matches a single-process run in both content and order of rows. On the Jean Zay cluster (96 physical cores, 192 threads via 2× SMT and four NVIDIA H100 GPUs per node; one process per GPU with 24 cores and 48 threads across 256 parts), a search of 400 queries of SCOPe40 against 11,211 domains (4.48 million pairs) finished in 171, 92 and 51 s on 1, 2 and 4 nodes (26,163, 48,725 and 88,594 pairs per second, or 93% and 85% of linear scaling), versus 213, 111 and 57 s on CPU alone (21,021, 40,279 and 78,703 pairs per second, or 96% and 94% scaling). All six multi-node runs and all 38 outputs of the thread-count series in Fig. 4c wrote identical non-timing rows. On 40-core Intel Cascade Lake CPU nodes of Jean Zay, we also verified sharded indexing and clustering at multi-million scale. All 5,776,417 viral models of BFVD v3 (5,402,308 keeping ≥10 residues at pLDDT ≥ 70) were indexed into 11 shards of 500,000 and clustered with sharded `icarus cluster` in 11h03m wall-clock (6,573 physical core-hours: 31 for creation and indexing, and 6,542 for clustering). Clustering produced 445,078 families (328,672 singletons; largest family 604,590 models) from 461,036,490 alignments (85 per structure; 49.8 GB peak RAM on the largest component of 1.91 million models). The web portal at https://www.dsimb.inserm.fr/ICARUS2/ deploys ICARUS2 v2.21.0 on Slurm across pairwise, batch (up to 20 targets), monomer search (49 indexed and tree-clustered databases of 7,022,165 structures, including BFVD v3), MSA (up to 500 chains) and complex search (250,651 assemblies) with PDBe Mol* 3D views, RCSB/UniProt lookup, an HTTP REST API (`/api/v1`) and a stateless Streamable HTTP Model Context Protocol (MCP) endpoint (`POST /api/mcp`, 2025-11-25 specification) exposing 12 tools (`service_info`, `list_databases`, `search_structures`, `lookup_structure`, `submit_job`, `get_job`, `cancel_job`, `get_result`, `get_hits`, `list_files`, `read_file` and `list_downloads`). It also serves instant precomputed all-against-all searches within the PDB (549,380 chains), AFDB v6 Swiss-Prot (546,223 models) and 46 reference proteomes (524,254 models), plus cross-database searches of those proteomes against the PDB and Swiss-Prot. These 140 downloadable BGZF archives cover 2,556,640 unique query-database searches (>5 billion unique protein pairs and >7 billion stored alignments).

### Supplementary Note 9 | Multiple alignment

#### Overview

`icarus msa` aligns $n$ protein structures using either consensus mode (default) or star mode (`--method star`, or whenever `--center` is set). Consensus mode aligns a diverse set of seeds pairwise, builds a 3D consensus template whose positions define the output columns, and aligns each remaining chain once onto that template so cost scales linearly with $n$ without a guide tree while keeping every row in sequential order of residues (sets of two chains return their profile-refined pairwise alignment directly). Star mode aligns all chains onto one central structure with the order-independent pairwise engine to accommodate circular permutations and swaps of domains.

Outputs cover 11 formats: a summary `report`, column alignments (`fasta`, core-only `core`, `a3m`, `clustal`, `stockholm` and residue-to-column `json`), superposed coordinates in a shared frame (`pdb`, PyMOL `pml` and ChimeraX `cxc`), and a per-member `members` TSV table of TM-scores, rigid bodies and E-values. Alignment quality is summarized by MSA-LDDT[29,30], mean pairwise TM-score in the shared frame, and core columns where at least half of all chains place a residue within 5 Å of the template or medoid position.

**Algorithm 9.1 | Consensus multiple alignment of structures S_1 … S_n**

```
1  if n = 2: return the profile-refined pairwise alignment of S_1 and S_2 (line 15)
2  seeds ← all structures if n ≤ 64, else 16 farthest-first on MinHash sketches (Supp. Eqs. 46, 47)
3  align every seed pair once, longer seed partitioned, and refine correspondences (line 15)
```

```
4  if n > 64: group the seeds by fold (TM-score ≥ 0.5); keep the largest group of ≥ 2
5  c ← the seed covering the other seeds best (Supp. Eq. 48);   M ← one position per residue of c
6  for each other seed s, by decreasing coverage:
7      place s on M (line 14); paired residues join their positions (Supp. Eqs. 49, 50) and
       unpaired residues become new positions after the position of their predecessor
8  if n > 64: keep only the positions held by at least half of the seeds
9  refine once: place the seeds on M, correct by votes (Supp. Eq. 51), rebuild M from columns
10 place every seed on M and correct its pairs by votes through the other seeds (Supp. Eq. 51)
11 place every other structure on M (line 14)
12 if n > 64: structures with fit < 0.5 seed secondary templates, grouped by fold;
       structures with fit < 0.8 reassign to the template of highest net score (Supp. Eq. 52)
13 columns ← positions of M, insertions stacked; E-value of every structure (Supp. Eq. 57)
14 place(x, M): x partitioned, M rigid, one direction; both if TM-score < 0.6; refine DP (line 15)
15 refine DP: three passes of (Supp. Eqs. 53-55); keep flexible solution only if (Supp. Eq. 56) holds
```

#### Seeds

For families of $n \le 64$ chains, every structure is used as a seed ($n_{\text{seed}} = n$). Above 64 chains, $n_{\text{seed}} = 16$ sequence-diverse seeds are chosen in $O(nn_{\text{seed}})$ time from 64-hash MinHash[31] sketches over each chain’s set $W(a)$ of overlapping amino-acid 3-mers (upper 32 bits of 64 salted SplitMix64 hashes $h_1, \ldots, h_{64}$), where the fraction of matching hash minima estimates the Jaccard similarity of 3-mer sets:

$$\hat{J}(a, b) = (1/64) \sum_{k=1}^{64} 1[\min_{u \in W(a)} h_k(u) = \min_{u \in W(b)} h_k(u)]. \quad (46)$$

Here $1[\cdot]$ in Supplementary Equation (46) denotes the indicator function. Farthest-first traversal picks as first seed $s_1$ the structure maximizing mean sketch similarity to a deterministic sample $Q$ of up to 256 input chains, and each subsequent step $t = 1, \ldots, n_{\text{seed}} - 1$ adds the unchosen chain $s_{t+1}$ minimizing its maximum similarity to the current seed set $S_{\text{seed},t} = \{s_1, \ldots, s_t\}$ (ties broken by input order):

$$s_1 = \operatorname{argmax}_i \sum_{q \in Q} \hat{J}(i, q), \quad s_{t+1} = \operatorname{argmin}_{i \notin S_{\text{seed},t}} \max_{s \in S_{\text{seed},t}} \hat{J}(i, s). \quad (47)$$

Sketching costs $O(nn_{\text{seed}})$ comparisons across the diversity of the family; because sequences at 40% identity share ~6% of 3-mers (~2 of 64 minima), chains poorly fitted by the primary template trigger secondary templates below.

Each pair of seeds runs `icarus align` (Online Methods) with four modifications: (1) one direction only with the longer seed partitioned onto the shorter, which halves runtime without loss of accuracy on development families; (2) early acceptance of the rigid superposition at TM-score ≥ 0.85, or ≥ 0.5 when no PU gains at least one quarter of its split penalty (Online Methods, equation (6)); (3) thorough rigid search testing the eight best placements of PUs as whole-chain superpositions for Supplementary Equation (56); and (4) construction of the distance grid in the principal-axes frame of the fixed chain for invariance to input orientation. Correspondences of each pair of seeds are then refined with BLOSUM62[32] via Supplementary Equations (53)-(56). For $n > 64$, seeds link at pairwise TM-score ≥ 0.5 (normalized by either seed), and only the largest single-linkage cluster (when holding ≥2 seeds) builds the primary template.

#### The three-dimensional consensus model

*Central seed and growth.* Writing $S_{seed}$ for the retained seed set and $T_{a \to b}$ for the TM-score of the profile-refined alignment of seeds $a$ and $b$ normalized by the residue length of partner $b$, template construction starts from the central seed $c \in S_{seed}$ maximizing summed partner-normalized coverage:

$$c = \text{argmax}_{a \in S\_seed} \sum_{b \in S\_seed \setminus \{a\}} T_{a \to b}. \quad (48)$$

Normalizing each term $T_{a \to b}$ in Supplementary Equation (48) by the length of partner $b$ disfavours truncated central chains that omit domains present in full-length family members. Starting from one template column per residue of $c$ in the coordinate frame of $c$, remaining seeds in $S_{seed} \setminus \{c\}$ are partitioned, placed onto the rigid template and profile-refined in decreasing order of $\sum_b T_{s \to b}$. Paired seed residues merge into their matched columns, whereas unpaired seed residues insert new columns immediately after their preceding aligned column.

*Positions.* Each column $p$ of the consensus template summarizes the $n_p$ seed residues $(s, i) \to p$ assigned to it (residue $i$ of seed $s$, with raw Cα coordinate $x_i^{(s)}$ and amino acid $a_i^{(s)}$) by storing their 3D centroid $c_p$ after applying each residue’s rigid-body transformation ($R_{s,b(i)}$, $t_{s,b(i)}$):

$$c_p = (1/n_p) \sum_{(s, i) \to p} (R_{s, b(i)} x_i^{(s)} + t_{s, b(i)}), \quad (49)$$

(matching Online Methods, equation (13), where $b(i)$ identifies the rigid body of seed $s$ containing residue $i$) and scores any amino acid $a$ by its unweighted mean BLOSUM62 substitution score across the $n_p$ occupying seed residues:

$$\bar{B}_p(a) = (1/n_p) \sum_{(s, i) \to p} B(a, a_i^{(s)}). \quad (50)$$

Pseudocounts are omitted because they lowered accuracy on development families. All positions are kept for $n \leq 64$; for $n > 64$, only positions occupied by $\geq \lceil n_{seed}/2 \rceil$ seeds survive (falling back to $c$ if <10 positions survive) so variable loops do not split incoming chains across redundant columns.

*Refinement and consistency voting.* Once all seeds have joined the template, one polish pass realigns every seed to the model, adjusts pairings by triplet consistency votes, and rebuilds column centroids while merging insertion runs by 3D proximity (Supplementary Equation (59)). For seed $a$ with direct seed-to-template map $A_a$ and pairwise seed-to-seed maps $A_{ab}$ to every intermediate seed $b \in S_{seed} \setminus \{a\}$, the relational composition $A_{ab} \circ A_b$ links residue $i$ of $a$ to column $j$ whenever $A_{ab}$ pairs $i$ with some residue $r$ of $b$ and $A_b$ places $r$ in column $j$:

$$v_{ij} = 2 \cdot 1[(i, j) \in A_a] + \sum_{b \in S\_seed \setminus \{a\}} 1[(i, j) \in A_{ab} \circ A_b], \quad \hat{A}_a = \text{argmax}_P \sum_{(i, j) \in P} (v_{ij} + 4), \quad (51)$$

where $v_{ij}$ in Supplementary Equation (51) counts weighted support votes and $\hat{A}_a$ is extracted by gap-free monotone DP restricted to positively supported cells ($v_{ij} > 0$). Weight 2 on the direct map $A_a$ requires at least three dissenting seeds to overturn a direct pairing, while the +4 bonus per aligned pair favours complete core paths and keeps weakly supported residues out of isolated singleton columns.

*Multiple folds.* On heterogeneous inputs of $n > 64$ structures, chains poorly fitted by primary template $M$ (of length $L_M$ columns) can nucleate secondary templates. For structure $x$ (length $L_x$) aligned to template $M$ by residue-column map $A$ at transformed-to-centroid distances $d_{ij}$ across rigid groups $g$ of $s_g$ residues, member-normalized fit $f(x, M)$ and chance-penalized net score $v(x, M)$ (Online Methods, equation (6), with $L_{min} = \min(L_x, L_M)$) are

$$f(x, M) = (1/L_x) \sum_{(i, j) \in A} K(d_{ij}; d_0(L_x)), \quad v(x, M) = (1/L_x) [\sum_{(i, j) \in A} K(d_{ij}; d_0(L_{min})) - \sum_g c(s_g, L_{min}, L_M)], \quad (52)$$

with transformed-to-template distance $d_{ij}$ and $L_{min} = \min(L_x, L_M)$. Up to 32 founders with $f < 0.5$ (chosen by Supplementary Equation (47)) are aligned pairwise and grouped by fold; each group of ≥2 founders builds a secondary template aligned in both directions to the primary template over ≥50%-occupancy positions. Templates sharing a fold (TM-score ≥ 0.5) merge matched positions, whereas unrelated templates append columns shifted by +100 Å along $+X$ for visualization. Founders join their secondary template, and remaining chains with $f < 0.8$ are tested worst-first in batches of 32 (stopping once a batch switches no chain) and reassigned to whichever secondary template raises $v$ above their primary $v$.

#### Aligning every structure to the model

Every non-seed chain is partitioned onto the rigid template in one direction under seed-pair settings, and is realigned in both directions with a partitioned template whenever the profile-refined shorter-chain TM-score falls below 0.6.

Because initial pairwise engine search uses wide capture scale $d_s$ and gap-free finalization, every seed-pair and member-to-template alignment sharpens residue pairings across three monotone DP passes on the fixed rigid-body poses ($R_{b(i)}$, $t_{b(i)}$) to maximize

$$\hat{A} = \mathrm{argmax}_P \{\sum_{(i,j) \in P} [K(\|\tilde{x}_i - y_j\|; d_0(L_{norm})) + (w/4)\, \bar{B}_j(a_i) + 3\, \Lambda_{ij}] - 0.6\, g(P)\}, \quad (53)$$

where $\tilde{x}_i = R_{b(i)}\, x_i + t_{b(i)}$ in Supplementary Equation (53) is the transformed Cα coordinate of residue $i$ (amino acid $a_i$), $y_j$ is partner residue or template centroid $c_j$, $L_{norm} = L_{min}$ sets $d_0(L_{norm})$, and $\bar{B}_j(a_i)$ is the column BLOSUM62 profile score of Supplementary Equation (50) (or pairwise BLOSUM62 entry). Each of the $g(P)$ internal alignment breaks along path $P$ incurs a 0.6 gap-opening penalty with free terminal gaps and two affine DP states per cell (as in TM-align[3]). Pass 1 sets $w = 0.1$ and $\Lambda_{ij} = 0$, and pass 2 updates $w \in [0.1, 0.2]$ from the mean profile score $\bar{\beta}$ observed along the pass-1 alignment:

$$w = 0.1\, (1 + \min\{1, \max(0, \bar{\beta})\}). \quad (54)$$

Scaling $w/4$ between 0.025 and 0.05 in Supplementary Equation (54) resolves local geometric ties between adjacent residue pairings without overriding 3D superposition when sequence identity is low ($\bar{\beta} \leq 0$). Pass 3 adds superposition-free 15-Å pair LDDT[29] $\Lambda_{ij}$ within a ±32-residue band around the pass-2 map $A'$ (denoting forward and inverse pass-2 partners by $\pi(k)$ and $\pi^{-1}(l)$):

$$\Lambda_{ij} = (1/2)\, [(1/|N_i|) \sum_{k \in N_i} I_{LDDT}(|d_{ik}^x - d_{j\pi(k)}^y|) + (1/|N'_j|) \sum_{l \in N'_\square} I_{LDDT}(|d_{jl}^y - d_{i\pi^{-1}(l)}^x|)], \quad I_{LDDT}(\delta) = (1/4) \sum_{\tau \in \{0.5, 1, 2, 4\}\,Å} 1[\delta < \tau], \quad (55)$$

where $N_i = \{k \neq i : d_{ik}^x \leq 15\ Å\}$ and $N'_j = \{l \neq j : d_{jl}^y \leq 15\ Å\}$ in Supplementary Equation (55) are the intramolecular 15-Å neighbour sets around residue $i$ and position $j$ (unpaired neighbours contribute 0, and empty $N_i$ contributes 0), and $I_{LDDT}(\delta)$ averages internal-distance conservation across the four standard LDDT cutoffs (0.5, 1, 2 and 4 Å). Because $\Lambda_{ij}$ depends solely on internal distances, it preserves local residue pairings across hinged domains even where global 3D superpositions drift, akin to DALI[33].

*Rigid or flexible.* Both the single-body rigid solution and the multi-body flexible solution of the pairwise engine run passes 1 and 2 to obtain objective totals $F_{rigid}$ and $F_{flex}$ under Supplementary Equation (53) (with $\Lambda_{ij} = 0$). To prevent spurious splits against an averaged consensus template, the flexible solution supersedes the rigid one only if

$$F_{flex} - F_{rigid} > 1.3 \max(0, C_{flex} - C_{rigid}), \quad (56)$$

where $C_{rigid}$ and $C_{flex}$ sum per-body chance penalties $c(s_g, L_{min}, L_M)$ across rigid groups (Online Methods, equation (6)). Only the chosen solution runs pass 3, which blocks unjustified multi-body splits on remote pairs.

*Order and insertions.* Monotone DP drops out-of-order bodies, so consensus mode does not emit circular permutations or swaps of domains. Unaligned segments stack between columns of the template: the first half of each internal insertion is left-justified and the second half right-justified, while N-terminal runs are right-justified and C-terminal runs left-justified. Merging insertions by 3D proximity added columns without improving accuracy on development families, and the template itself is not emitted as a row.

#### Significance of members

To avoid circularity from testing member $k$ against a consensus template built using $k$, the E-value of member $k \in \{1, \ldots, n\}$ evaluates only the set $T_k$ of leave-self-out rigid alignments already computed for $k$ during MSA construction (pairs of seeds or founders involving $k$, plus templates built without $k$):

$$P_k = \min(1, |T_k| \min_{t \in T_□} P_t), \quad E_k = n\, P_k, \quad (57)$$

where $P_t$ in Supplementary Equation (57) is the recalibrated rigid P-value of test $t \in T_k$, $|T_k|$ applies a Bonferroni bound valid under arbitrary dependence among tests, and $E_k = nP_k$ scales by family size $n$ alongside the witness partner attaining min $P_t$. Bounded log-barrier nulls (Supplementary Note 4, Supplementary Table 10) cover `MSA_SEED` (1,000,000 unrelated pairs of development seeds) and `MSA_MODEL` (390 consensus templates of development groups each aligned to 1,000 unrelated chains, reverting to `MSA_SEED` when a template has <10 positions); two-chain inputs use `icarus align` and star mode uses the pairwise rigid null against the medoid. A small $E_k$ certifies significant homology to at least one other chain in the input set rather than across every row.

#### The star method

Unless `--center` specifies a reference chain explicitly, star mode selects as medoid $c^*$ the structure maximizing summed partner-normalized flexible TM-score across all other chains:

$$c^* = \mathrm{argmax}_a \sum_{b \neq a} T_{a \rightarrow b}^{\mathrm{flex}}. \quad (58)$$

Selection of the medoid uses a fast one-way budget (800 seed blocks, two placements per PU, and a deterministic 1,000-chain sample when $n > 1{,}000$). Every chain is then partitioned and aligned onto the rigid medoid in one direction with default settings (no correspondence refinement, weighting of sequence or voting) so order-independent correspondences stay intact in the frame of the medoid, whose residues define columns.

Unaligned insertion runs occurring between the same two consecutive medoid columns are consolidated from longest to shortest onto existing insertion columns in that gap by gap-free monotone DP maximizing

$$\sum_{(r,\, q)} K(\|z_r - \bar{z}_q\|; 4\ \text{Å}), \quad (59)$$

where $z_r$ in Supplementary Equation (59) is the superposed Cα coordinate of insertion residue $r$ in the frame of the medoid and $\bar{z}_q$ is the running mean 3D position of insertion column $q$ at a local 4-Å kernel scale, subject to $\|z_r - \bar{z}_q\| \leq 10.0$ Å (`merge_dist = 10.0 Å`). This 10-Å cutoff raised mean MSA-LDDT across 150 development families of HOMSTRAD from 0.658 to 0.712 at unchanged recovery of reference pairs (above 10,000 rows, insertions stack directly). Out-of-order bodies retain exact residue-to-column maps in JSON output and appear in medoid column order in FASTA.

#### Large families and parallel execution

With $n_{\mathrm{seed}}$ seeds on an $n$-chain family, consensus alignment executes

$$N_{\mathrm{aln}} = n_{\mathrm{seed}}(n_{\mathrm{seed}} - 1)/2 + (n_{\mathrm{seed}} - 1) + n_{\mathrm{seed}} + n \quad (60)$$

directional pairwise alignments in Supplementary Equation (60): $n_{\text{seed}}(n_{\text{seed}} - 1)/2$ seed pairs, $(n_{\text{seed}} - 1)$ progressive seed placements during template growth, $n_{\text{seed}}$ seed realignments during the polish and consistency-voting pass, and $n$ member-to-template placements (plus reverse retries below TM-score 0.6). For $n \leq 64$ ($n_{\text{seed}} = n$), this count equals $n(n - 1)/2 + 3n - 1$ and explains why guide-tree FoldMason can run faster on small sets (Fig. 5d), whereas capping $n_{\text{seed}} = 16$ above $n = 64$ gives linear scaling (100,151 alignments at $n = 100{,}000$, plus ≤496 founder pairs, $3g - 1$ alignments per $g$-seed secondary model, one join of templates and candidate placements). All steps except the $(n_{\text{seed}} - 1)$ sequential growth steps run deterministically in parallel.

Above 10,000 structures, `icarus msa` streams batches of 4,096 from names and 256-byte MinHash sketches. Full coordinates stay in memory only for seeds, templates, the active batch and ≤800 sampled rows (MSA-LDDT and mean pairwise TM-score are exact up to 400 rows and averaged over four 200-row samples above) alongside ~1 byte per chain per column. For cluster runs, `--split N` writes a version-checked plan and template on one node, `--part K` aligns slice $K$, and `--join` merges all slices identically to a single-process run.

#### Evaluation splits

HOMSTRAD[34] (1,032 families), MALIDUP[35] (241 pairs) and MALISAM[36] (130 pairs) were split by family name before evaluating any test family: pairs and the 630 two-member families of HOMSTRAD by parity of the 32-bit FNV-1a hash of their names (development: 127, 67 and 306; test: 114, 63 and 324), and the 402 multi-member families of HOMSTRAD into 150 fixed-seed development and 252 test families (576 test families, 2,016 structures). SISYPHUS[37] (106 families, 1,355 structures) was evaluated in full. Every pre-superposed structure of HOMSTRAD received an independent random rotation and translation.

*Protein-level overlaps.* Splitting by family leaves shared proteins across splits: 23 of 114 MALIDUP and 14 of 63 MALISAM test pairs share a PDB entry with development pairs. Among the 576 test families of HOMSTRAD, 151 share a name stem with a development family (120 share a PDB entry, 85 a chain, and 30 share >50% of chain-and-residue identifiers), and among the other 425 test families, 31 share a PDB entry and 3 overlap in residues (`toxin_2` and `neurotox`, `HATPase_c` within `DNA_mis_repair_NM`, and `DEAD` within `helicase_NC`).

*Overlap with the pairwise engine.* The per-body chance penalty and 3-Å merging threshold (Online Methods) were calibrated on pairwise splits of MALIDUP, MALISAM and SISYPHUS, so the multiple-alignment evaluation sets share structures with those pairwise calibration sets (Supplementary Table 8).

*Large-family tuning.* The 64-structure seed cutoff and large-family settings were tuned on development families enlarged with chains of the AlphaFold Database[38] and two expanded sets of HOMSTRAD, affecting only the 7 families of SISYPHUS exceeding 32 members.

#### Constants

| Constant | Value | Role | How set |
| --- | --- | --- | --- |
| Every structure a seed | $n \leq 64$ | Seeds and positions of small sets | Development families enlarged with AlphaFold structures (17 sets of 33-64 structures) |
| Seeds above 64 structures | 16 | Model of large sets | Same data (8, 16 and 32 seeds compared) |

| | | | |
|---|---|---|---|
| Sketch | 64 hash functions, 32-bit minima, amino-acid 3-mers | Seed diversity (Supplementary Equation (46)) | Engineering (cost) |
| First-seed sample | ≤ 256 structures | First seed (Supplementary Equation (47)) | Engineering |
| Same-fold threshold | TM-score 0.5 | Groups of seeds and founders, joins of models, $f < 0.5$ | Conventional; not tuned |
| Occupancy | $\lceil n_{\text{seed}}/2 \rceil$ seeds, only for $n > 64$ | Positions kept | Development families enlarged with AlphaFold structures |
| Minimum model | 10 positions | Otherwise the central seed is the model | Engineering |
| Refinement rounds | 1 | Order independence of growth | Development (0, 1 and 2 equivalent) |
| Votes | direct 2, intermediate 1, bonus 4 per pair | Supplementary Equation (51) | Development (HOMSTRAD families of ≥ 5 structures) |
| Sequence weight | 0.1 rising to 0.2 | Supplementary Equations (53) and (54) | Development (0 to 0.4 compared) |
| Gap penalty | 0.6 per gap, no extension | Supplementary Equation (53) | TM-align[3] |
| Local agreement | weight 3; radius 15 Å; thresholds 0.5, 1, 2, 4 Å; band 32 residues | Supplementary Equations (53) and (55) | Weight: development; radius and thresholds: LDDT[29]; band: cost |
| Flexibility margin | 1.3 | Supplementary Equation (56) | Development (1.6 equivalent) |
| Thorough rigid search | 8 placements, best 3 finalized | Rigid solutions | Development |
| Early exit | TM-score 0.85, or 0.5 with a 25% screen | Speed | Development (half the time for −0.08 points of reference pairs) |
| Two-way search | TM-score < 0.6 | Weak alignments | Development (small effect) |
| Founders | 32 | Secondary models | Engineering (quadratic cost) |
| Reassignment threshold | $f < 0.8$ | Candidates for other models | Development (recovery of reference pairs by non-seed structures, by fit) |
| Reassignment batch | 32 structures | Stopping rule | Engineering |
| Separation of unrelated models | 100 Å | Superposition output only | Engineering |
| Per-body chance penalty, merging threshold | Full chance score, 3 Å | Pairwise engine | Online Methods |
| Medoid sample, budget | 1,000 structures; one direction, 800 seed blocks, 2 placements per Protein Unit | Star medoid | Engineering |
| Insertion alignment | kernel scale 4 Å, merge cutoff 10.0 Å (merge_dist) | Supplementary Equation (59) | Scale and 10.0 Å merge limit set at design |
| Core columns | half of the structures within 5 Å | Reported score only | Set at design |

| | | | |
|---|---|---|---|
| In-memory limit | 10,000 structures; batches of 4,096 | Memory | Engineering |
| Exact alignment scores | ≤ 400 rows, else 4 samples of 200 | MSA-LDDT, mean pairwise TM-score | Engineering (cost) |
| Null models of members | $10^6$ seed pairs; 390 models × 1,000 structures | Supplementary Equation (57) | Engineering (sample sizes) |

### Supplementary Note 10 | Worked pairs and proteome-scale screen

Across eight pairs of proteins spanning distinct classes of structural rearrangement (Extended Data Fig. 2), no single program leads on all eight. ICARUS2 leads on three pairs. First, on DNA methyltransferases linked by a circular permutation with long insertions, it recovers all 13 of 13 pairs of the reference alignment versus ≤6 of 13 for any other method (0 of 13 for `TM-align -cp`, and 6 of 13 for flexible KPAX and FATCAT despite deformed TM-scores of 0.69 and 0.64 versus 0.59). Second, on domain-swapped SH3-SH2 tandems of ABL1 and CRKL, it recovers 91 of 96 pairs of the reference alignment (95%) versus 48 of 96 (50%) for single-superposition or sequential tools. Third, on a hemopexin domain split into ten shuffled segments, it recovers 80% of pairs of the reference alignment versus ≤27% for all other tools.

On the remaining five pairs, ICARUS2 matches or trails specialized methods: `TM-align -cp` matches or exceeds it on circular permutations of concanavalin A/pea lectin and saposins; flexible KPAX reaches higher TM-scores on hinges of NarL/RcsB (0.93 versus 0.84, where flexible FATCAT also exceeds ICARUS2) and adenylate kinase (0.97 versus 0.94); and across 20 free NMR conformers of BCL11A ZF4-6 aligned to the DNA-bound crystal structure, ICARUS2 keeps sequential order of fingers in 12 of 20 conformers versus 20 of 20 for flexible KPAX and FATCAT. Two of the three wins of ICARUS2 come from RIPC and MALIDUP-ns (standard sets), whereas ABL1-CRKL comes from held-out BAliBASE reference 8.

#### Proteome-scale screen of red-cell and membrane proteins against Swiss-Prot

We screened 48 AlphaFold models of Swiss-Prot against all 546,223 models of Swiss-Prot: 40 proteins studied in our unit (red-cell membrane and cytoskeleton proteins, blood-group antigens, *Plasmodium* invasion factors, solute transporters and Piezo1) plus 8 reference proteins, running default `icarus search`, Foldseek (`-s 9.5 -e 10 --max-seqs 2000`, plus `--exhaustive-search` on the four Rh and UT-B queries) and LoL-align, alongside ICARUS2, TM-align, rigid and `-mm 7` US-align, DALI and Foldseek on experimental conformational pairs.

Every high-ranking hit was already documented in ECOD, Gene3D or the literature, or reflected a generic local motif such as a helical hairpin. One sequence-distant homology cleanly separated coordinate search from 1D-alphabet screening: human Rh blood-group proteins (RhAG, RhCE, RhD) and Kidd urea transporter (UT-B) versus prokaryotic $Na^+$-translocating NqrB/RnfD subunits (Pfam PF03116; ECOD 5049.1, absent from Pfam clans, InterPro, Gene3D and SUPERFAMILY). At default settings, `icarus search` ranked all 152 NqrB/RnfD proteins in Swiss-Prot (150 of 152 for RhD) above every protein outside Amt/Rh/UT/NqrB across 1,902-1,920 aligned targets per query (median $E$ = 0.38-2.85, best 0.029-0.369, none <0.01; experimental RhAG-NqrB rigid $E$ = 4.76, bootstrap upper limit 131). By contrast, default Foldseek returned only 16, 3, 3 and 75 NqrB/RnfD hits for RhAG, RhD, RhCE and UT-B, and exhaustive Foldseek placed 4, 384, 446 and 0 unrelated proteins above the first NqrB/RnfD hit, whereas exhaustive Foldseek TM-align mode recovered the ordering on RhAG and RhD.

Across three experimental conformational pairs, ICARUS2 reached shorter-chain flexible TM-scores of 0.988 on open versus closed PGK1 (PDB 2XE7 versus 2WZB; $TM_{conn} = 0.955$ versus 0.820 for longer-chain TM-align, and 0.834 for both rigid TM-align and `US-align -mm 7`), 0.970 with two bodies on inward-open GLUT1 versus outward-occluded GLUT3 (4PYP versus 4ZW9; $TM_{conn} = 0.924$ versus 0.827 rigid, a gain of 0.097 just below the 0.1 hinge cutoff, versus 0.865 for rigid TM-align and flexible US-align), and 0.882 on curved versus flattened Piezo1 (7WLT versus 7WLU, matching `US-align -mm 7` at 0.876 versus 0.665 rigid).

#### Supplementary Note 11 | Reproducibility and benchmark separation

*Deterministic execution and code availability.* Every data figure (excluding live web-server screenshots in Supplementary Fig. 7) and table in this study is generated programmatically from raw outputs by scripts in the public repository. Pairwise alignments, database searches, GPU runs and multi-node distributed runs are deterministic across counts of threads, devices and processes. Assignment of secondary structure uses a built-in implementation of the Kabsch and Sander DSSP algorithm distributed under the GNU GPLv3 licence.

*Separation of training and evaluation data.* No design choice or parameter was tuned on held-out pairwise benchmarks (BAliBASE reference 8, alternative conformations, HOMSTRAD-cp, CP-seq, RepeatsDB analogs and giant single-chain proteins) or held-out search sets (PDB-test-5k, AF-dom-test-8k and AF-test-2k). Models of the probability of homology were trained exclusively on PDB domains sharing <40% sequence identity with SCOPe40 under fold-disjoint cross-validation.

*Shared evaluation conventions.* All competing tools were evaluated with identical ground-truth labels, tie rules, 2,000-replicate bootstraps and unified scoring of coordinates (`icarus score`). Minor overlaps of unlabelled Swiss-Prot tuning models and large-family MSA settings are documented in Supplementary Notes 1 and 9 and Supplementary Table 8.

#### Supplementary Note 12 | Limitations

*Computational cost.* Alignment of 3D coordinates costs more than 1D-alphabet screening: exhaustive search of SCOPe40 took 38.7 CPU-seconds per query for ICARUS2 versus 35.1 for LoL-align (though ICARUS2 is faster per pair than TM-align, KPAX, FATCAT and DALI; Supplementary Note 8). Across all 546,223 models of Swiss-Prot, default `icarus search` took 187 CPU-seconds per query and 4.08 GB peak RAM (~5,500 exhaustive) versus 193 CPU-seconds and 6.50 GB for LoL-align (93 at ≤2,000 candidates; 62 at $E \leq 10$) and 3.1 CPU-seconds for Foldseek, which remains faster for initial screening of hundreds of millions of models.

*Database tree cost and scope.* Building a family tree of a database costs 80-115 alignments per structure (5.0 CPU-hours on 11,211 domains of SCOPe40; ~227 CPU-hours of alignment across 546,223 Swiss-Prot models) and operates solely on sparse pairwise scores and a random-pair background floor; it is therefore a general database-level post-processing layer (accessible for any structural aligner via `icarus cluster --from-scores` and `icarus rerank`) rather than an ICARUS2-exclusive score. Applying the identical UPGMA tree-reranking algorithm across all five all-against-all benchmarks lifts every tested aligner by +2 to +18 pp both in-tree and on held-out external queries (Supplementary Fig. 8, Supplementary Table 11 and Supplementary Table 4, Control 3). Under strictly symmetric tree-versus-tree comparison, ICARUS2 + own tree ranks first on PDB-test-5k (+1.8 pp in-tree and +1.4 pp leave-out over two-stage LoL-align + own tree, both cluster-significant), AF-dom-test-8k (+2.8 to +10.9 pp over all tree-reranked competitors, all cluster-significant), PDB-2025 (+1.9 pp in-tree and +2.4 pp leave-out over LoL-align + own tree; +1.3 pp query-significant and cluster-tied with KPAX + own tree) and SCOPe40 under consensus metafolds (+6.2 pp unweighted and +7.0 to +8.6 pp group-weighted fold over LoL-align + own tree). Three caveats remain: first, on AF-test-2k full-length chains, LoL-align (logit probability) + own tree (0.854) edges ahead of ICARUS2 + own tree (0.844; query $P = 1.8 \times 10^{-4}$, fold-group cluster tie $P = 0.22$), while canonical leave-out ties closely across tools (0.826-0.839, $P \geq 0.11$); second, on SCOPe40, TM-align + own tree (0.482 fold; group-weighted fold 0.409 versus 0.415 for ICARUS2 + own tree) is statistically indistinguishable from ICARUS2 + own tree at the fold-group cluster ($P = 0.20$) and equal-group-weighted ($P = 0.73$; leave-out $P = 0.65$) levels, and two-stage LoL-align (logit probability) + own tree matches ICARUS2 + own tree on strict per-fold leave-out (0.354 versus 0.351, $P = 0.37$); third, excluding queries lowers SCOPe40 fold sensitivity by 2.6 pp under consensus metafolds (0.486 to 0.460) and 4.1 pp under per-fold SCOP boundaries (0.383 to 0.341), and tree ranking trails pairwise ICARUS2 by 4.8 pp on Top-1 recognition of metafolds in SCOPe40 (53.4% versus 58.2%).

*Margins relative to LoL-align without the tree.* Without `.ict`, pairwise ICARUS2 matches LoL-align on PDB-test-5k (0.844 versus 0.843) and AF-test-2k across fold groups (0.819 versus 0.827; 0.821 for default search), and exceeds LoL-align on AF-dom-test-8k (+2.1 pp, 0.797 versus 0.776, statistically significant), where `icarus search` evaluates a broader pool of candidates than the prefilter of Foldseek supplies to LoL-align. On SCOPe40, its unweighted lead across family, superfamily and fold levels (+1.3, +1.2 and +1.6 pp) reflects consensus metafolds: under per-fold boundaries of SCOP it leads at the family level (+0.9 pp, 0.923 versus 0.913), matches LoL-align at superfamily (0.694) and fold (0.221 versus 0.226) levels, and trails LoL-align probability at the fold level by 1.0 pp (0.221 versus 0.231, statistically significant), with no significant difference under equal weights of groups.

*Indexed search at the default level.* Default search matches exhaustive ICARUS2 on PDB-test-5k (0.845 versus 0.844) and AF-dom-test-8k (0.796 versus 0.797), and sits 3.4 pp lower on full Swiss-Prot (0.721 versus 0.755; statistically significant across queries, not across fold groups) while running 28-fold faster. Combining constellation hashes and diagonal keys eliminates zero-candidate queries across both benchmarks (0 of 5,544 on PDB-test-5k and 0 of 99 on Swiss-Prot; the 37-residue query `AF-P59087-F1` receives 4,763 default and 1,100 `--fast` candidates and reaches probability 1.000). Queries shorter than 80 residues still yield fewer contact landmarks and lower index recall, and retention of exhaustive hits declines gradually across nested databases of Swiss-Prot from 100,000 to 446,620 models (0.909, 0.902 and 0.898).

*Sub-domain fragment matches.* A short single-domain target matching a local motif inside a large multi-domain query such as talin or mTOR can reach probability of homology 0.99 at a low global rigid TM-score, and transmembrane helical bundles can attract unrelated helical targets at probabilities of 0.7-0.9. Because local containment is not penalized (preserving genuine hits of spectrin and HEAT repeats), matches of fragments can occupy top hit ranks.

*Whole-domain rigid-body shifts.* On the band 3 anion exchanger in inward- versus outward-facing states (PDB 9MND), ICARUS2 kept a single rigid body and shifted residue pairings by 1-7 positions across ~100 of 442 aligned pairs in two segments instead of splitting the core and gate domains. Rigid TM-align produced the same shift in residue pairing on this pair.

*Regime-specific trade-offs.* On pure circular permutations, `TM-align -cp` leads by +2.3 pp on synthetic HOMSTRAD-cp (89.6% versus 87.3%, statistically significant), whereas its +4.8 pp lead on natural CP-seq (84.4% versus 79.6%) is not statistically significant. Cross-fold analogous repeats of RepeatsDB favour sequential flexible FATCAT and KPAX by +7.8 to +11.6 pp under sequential scoring (90.8% and 87.0% versus 79.2%, statistically significant), whereas same-fold repeats show no overall significant difference across ICARUS2 (89.4%), flexible FATCAT (89.7%) and flexible KPAX (89.3%); ICARUS2 leads on TIM barrels, trails flexible FATCAT by 6.6 pp on non-TIM pairs (86.8% versus 93.4%), and places repeat units out of order on 88 of 1,189 pairs versus ≤18 for sequential tools. On ordered domain pairs, ICARUS2 ranks first among all 14 tools on HOMSTRAD (91.3%) and shows no significant difference from rigid KPAX on MALIDUP (84.2% versus 85.9%, −1.7 pp) or MALISAM (57.7% versus 62.0%, −4.3 pp).

*Multiple alignment.* Default consensus mode enforces sequential residue order, so permuted or domain-swapped families require `--method star`. FoldMason ran faster only on the 41-globin family, and refined FoldMason attained higher mean MSA-LDDT on SISYPHUS (0.479 versus 0.453). Lower MSA-LDDT score of ICARUS2 can be explained by the fact that it tries to better align reference/curated residues compared to FoldMason that focuses on aligning more residues.

*Statistical accuracy.* The log-odds of homology is an uncalibrated ranking score, and calibration of E-values varies across queries: across 200 AlphaFold queries against 99,204 models of Swiss-Prot, the 0.88 ratio of observed to expected false positives at $E \leq 1$ splits into 1.66 on the 99 benchmark queries of Swiss-Prot (79 observed versus 47.7 expected) and 0.12 on the other 101, with two short chains (37 and 54 residues) generating 68 of 85 false positives.

### Supplementary Figures

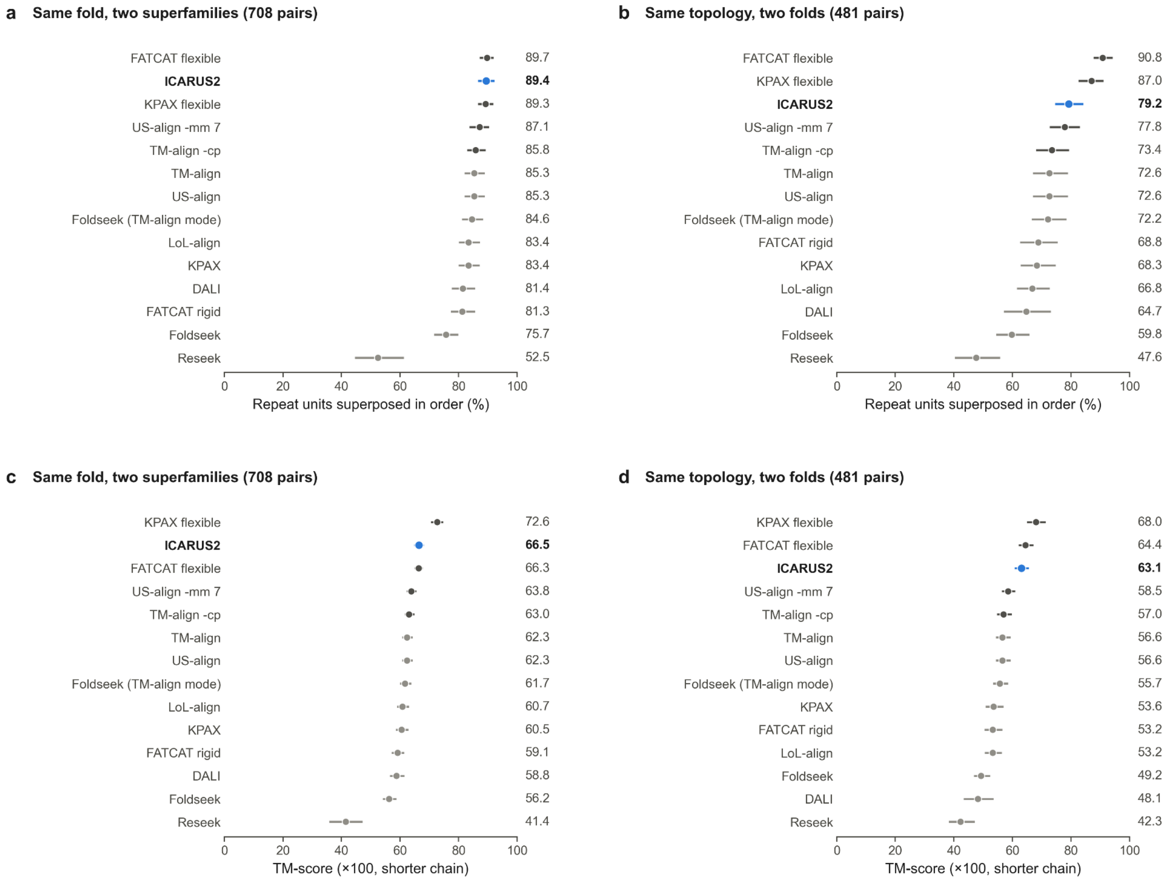

**Supplementary Fig. 1 | Benchmark on analogous repeat proteins.** Evaluation across 1,189 pairs of repeat regions sharing a RepeatsDB topology from distinct superfamilies of SCOPe 2.08 (one representative per superfamily; Supplementary Table 2), split into pairs in the same fold (708 pairs, **a**,**c**) and pairs across distinct folds (481 pairs, **b**,**d**). **a**,**b**, Percentage of repeat units of the shorter array superposed one-to-one onto distinct units of the partner (≥50% of residues within 5 Å) in sequential order. **c**,**d**, Superposition TM-scores normalized by the shorter chain (from deformed coordinates for flexible tools). Horizontal bars show 95% bootstrap CIs resampling structures within topologies on this held-out set.

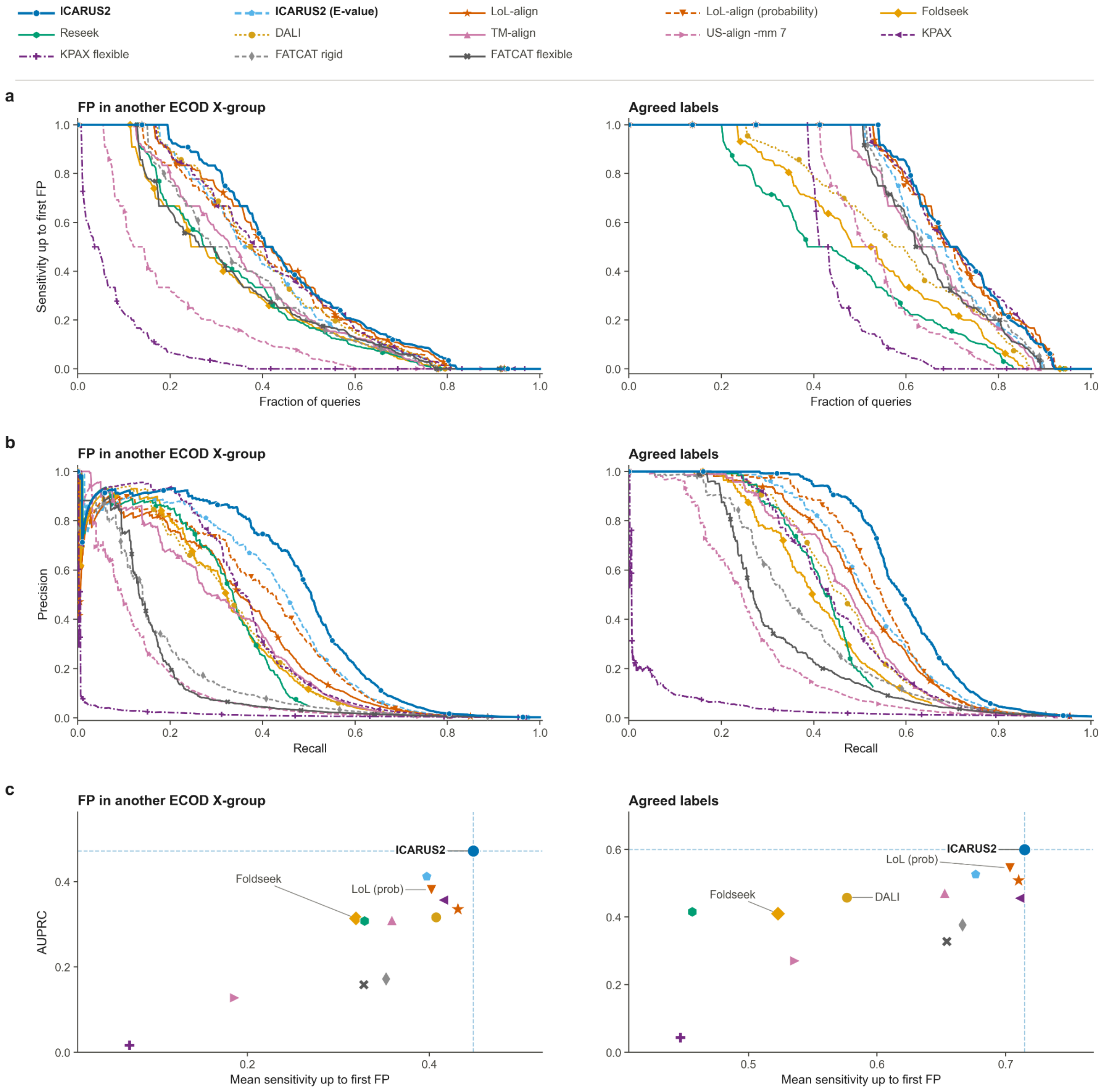

**Supplementary Fig. 2 | Post-2025 PDB domains on the 300-query subset including FATCAT.** Evaluation of Extended Data Fig. 6 on 300 randomly drawn queries ($n$ = 274 with a relative; $n$ = 270 with agreed labels) including rigid and flexible FATCAT. **a**, Sorted per-query sensitivity up to the first false positive defining false positives outside the ECOD X-group (left) and under agreed labels (right). **b**, Precision-recall curves under both definitions. **c**, Stacked scatter panels of AUPRC against mean sensitivity, with dashed crosshairs marking pairwise ICARUS2 (all methods compared strictly pairwise-versus-pairwise; symmetric tree-reranking comparisons appear in Supplementary Fig. 8). Mean sensitivity across all labels reaches 0.449 for pairwise ICARUS2 (0.715 on agreed labels), versus 0.431 for LoL-align (+1.8 pp, not statistically significant on 300 queries), 0.415 for KPAX (+3.4 pp), 0.408 for DALI (+4.1 pp), 0.352 for rigid FATCAT (+9.6 pp) and 0.328 for flexible FATCAT (+12.1 pp).

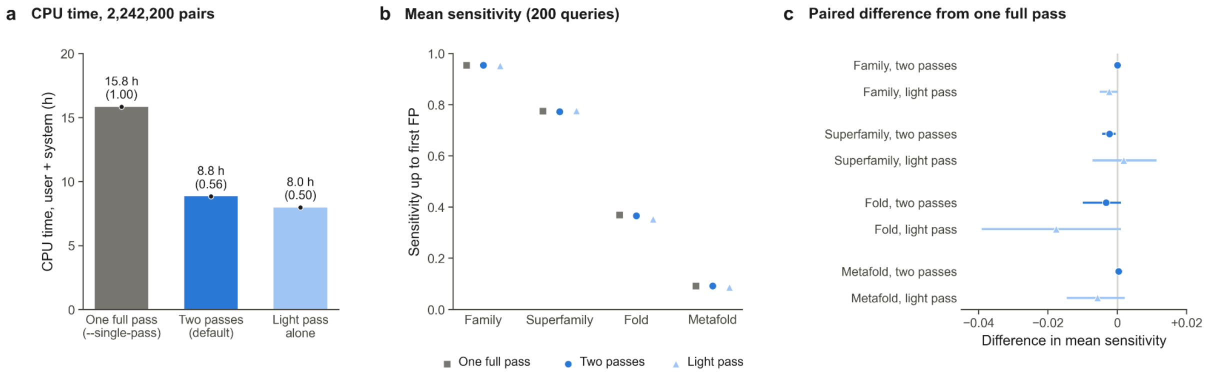

**Supplementary Fig. 3 | Cost and sensitivity of the two-pass exhaustive search.** Two hundred random queries of SCOPe40 were searched against 11,211 domains (2,242,200 pairs) on an exclusive Intel Xeon w5-3435X node (16 cores, 32 threads). **a**, Total CPU time (user plus system) of one full pass (`--single-pass`), default two-pass search and the light pass alone. Bars show means and dots show individual runs (two alternating runs with identical outputs for one and two passes, and one run for the light pass), with ratios to `--single-pass` in parentheses. **b**, Mean sensitivity up to the first false positive under consensus metafolds (139 queries with a metafold relative). **c**, Paired difference in sensitivity relative to `--single-pass` with 95% bootstrap CIs (2,000 resamples). The light pass alone lowers fold sensitivity by 1.8 pp (0.370 to 0.352), whereas realigning the 5.5% of pairs with pass-1 log-odds $\geq -5$ stays within 0.33 pp ($\leq 0.0033$) of one full pass across all levels.

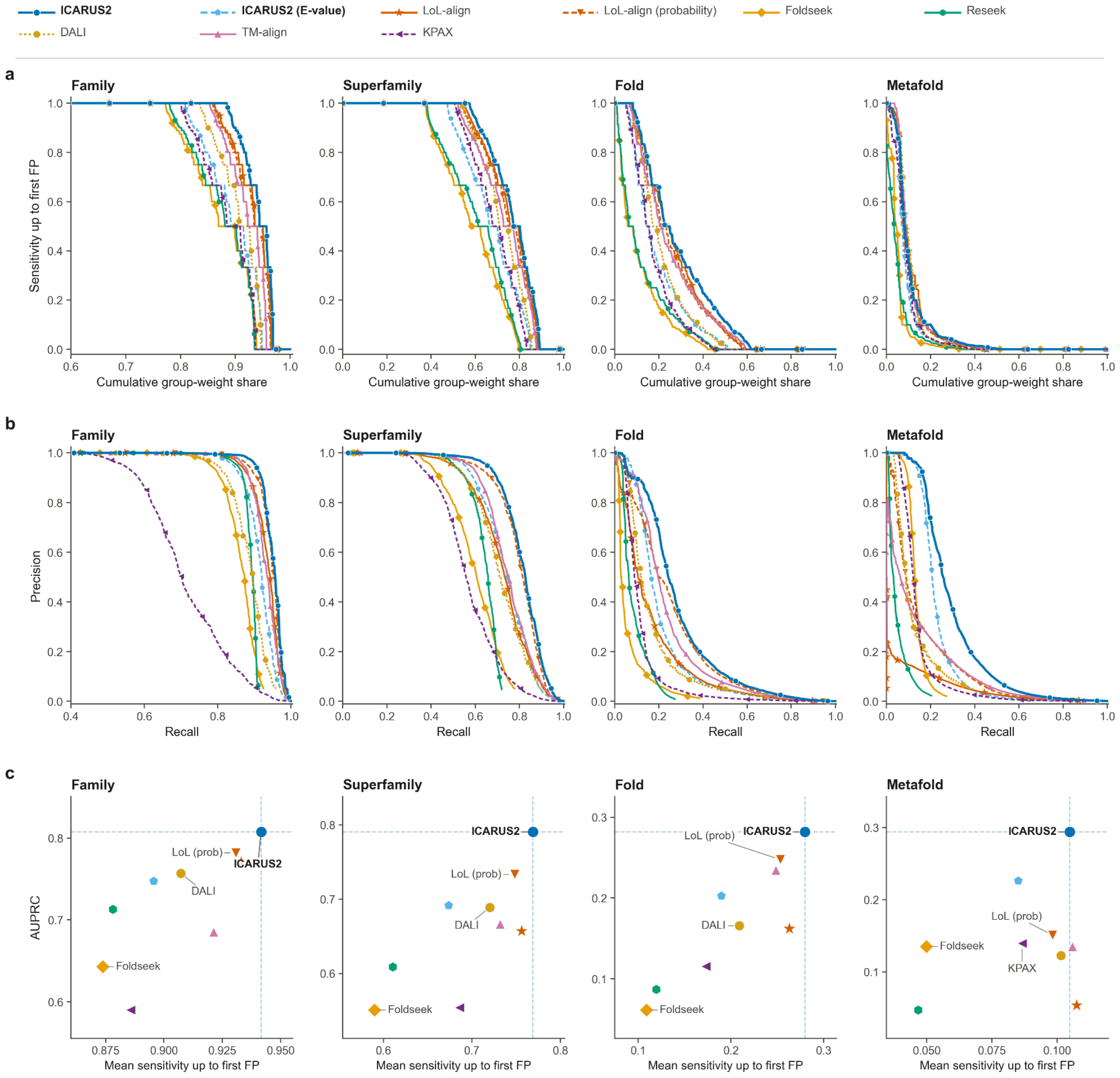

**Supplementary Fig. 4 | SCOPe40 with each structural group weighted equally.** Evaluation of Extended Data Fig. 9 ($n$ = 3,566 queries; $n$ = 2,369 at the metafold level) weighting each query by the inverse size of its group across family (703 groups), superfamily (240), fold (92) and metafold (17, with 4- to 8-bladed β-propellers of SCOP folds b.66-b.70 merged). **a**, Sensitivity up to the first false positive against cumulative share of group weight (family axis from 0.60). **b**, Group-weighted precision-recall curves (family recall axis from 0.40). **c**, Per-level scatter panels of AUPRC against mean group-weighted sensitivity with dashed crosshairs marking pairwise ICARUS2 (all methods compared strictly pairwise-versus-pairwise; `KPAX flexible` omitted for scale; Supplementary Table 4); 95% bootstrap CIs (2,000 resamples) resample groups first and queries within groups. Pairwise ICARUS2 reaches 0.942, 0.769, 0.280 and 0.105 versus 0.933, 0.756, 0.263 and 0.108 for LoL-align (+0.9, +1.3, +1.7 and −0.3 pp, none statistically significant, while significantly exceeding Foldseek, Reseek, DALI, TM-align and KPAX across family, superfamily and fold levels). Symmetric group-weighted UPGMA tree-reranking comparisons across ICARUS2, TM-align, LoL-align, DALI and Foldseek appear in Supplementary Fig. 8 and Supplementary Table 4, Control 3.

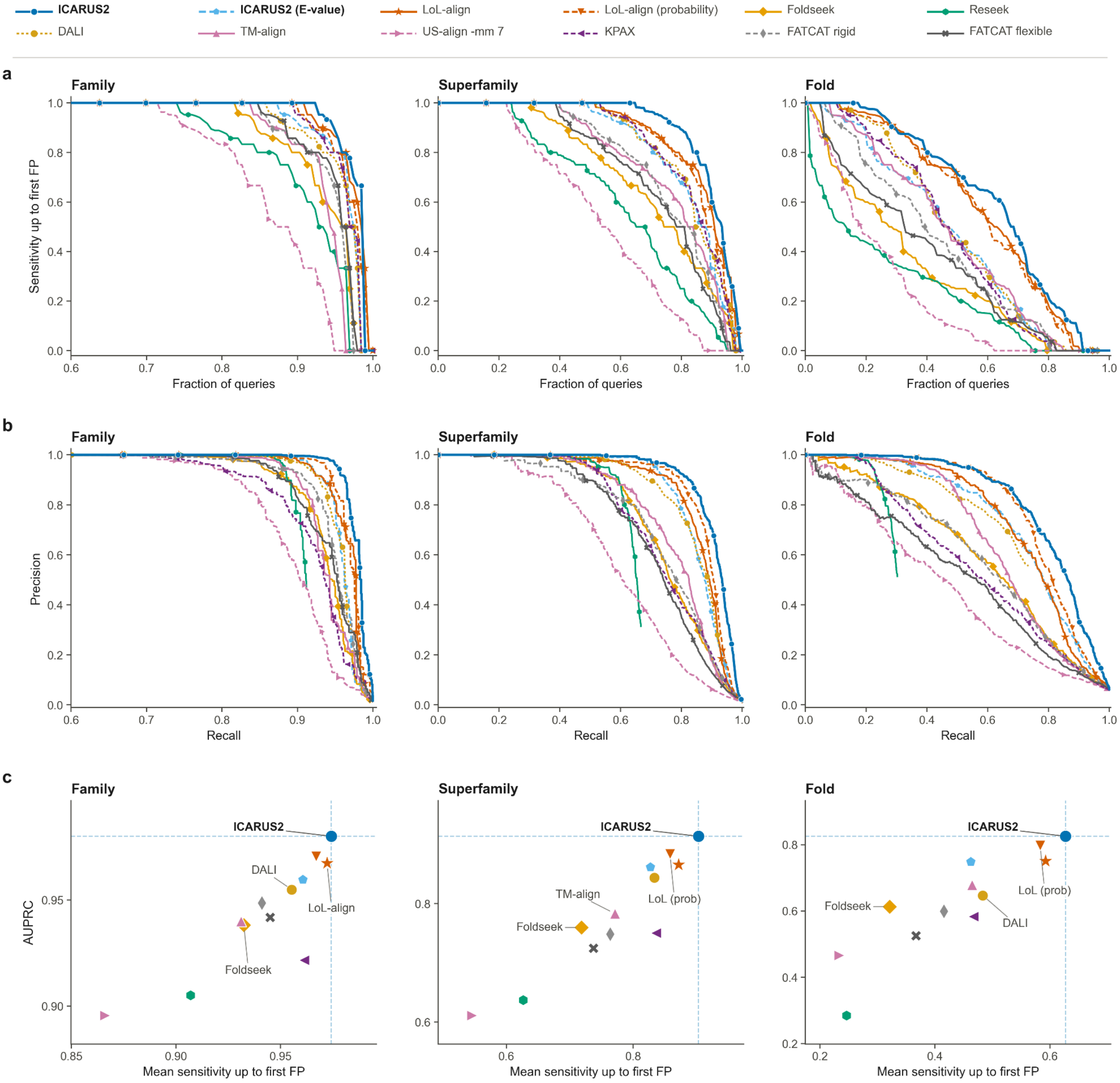

**Supplementary Fig. 5 | Evaluation on the 250-query SCOP40 sample including slower flexible aligners.** A random sample of 250 queries of SCOP classes a-d ($n$ = 197, 242 and 128 at family, superfamily and fold levels) was searched against ≤60 same-fold plus 250 other-fold domains (72,111 pairs, with higher absolute sensitivity than ~11,000 distractors in Extended Data Fig. 9) under consensus metafolds with merged b.66-b.70 β-propellers. Layout follows Extended Data Fig. 9, with family axes starting at 0.60 in **a**,**b**, and three stacked scatter plots in **c** with crosshairs on pairwise ICARUS2 (all methods compared strictly pairwise-versus-pairwise; flexible KPAX at 0.657, 0.297 and 0.086 omitted for scale; Supplementary Table 4). Pairwise ICARUS2 (single-pass over the 72,111 pairs) reaches 0.974, 0.903 and 0.627 versus 0.972, 0.872 and 0.593 for LoL-align; it exceeds LoL-align at the superfamily level (+3.1 pp, statistically significant, and +3.6 pp under two-pass database search in Supplementary Table 4) with no statistically significant difference at family (+0.2 pp) or fold (+3.4 pp) levels. Group-weighted curves appear in Supplementary Fig. 6, and symmetric full-graph tree-reranking comparisons appear in Supplementary Fig. 8.

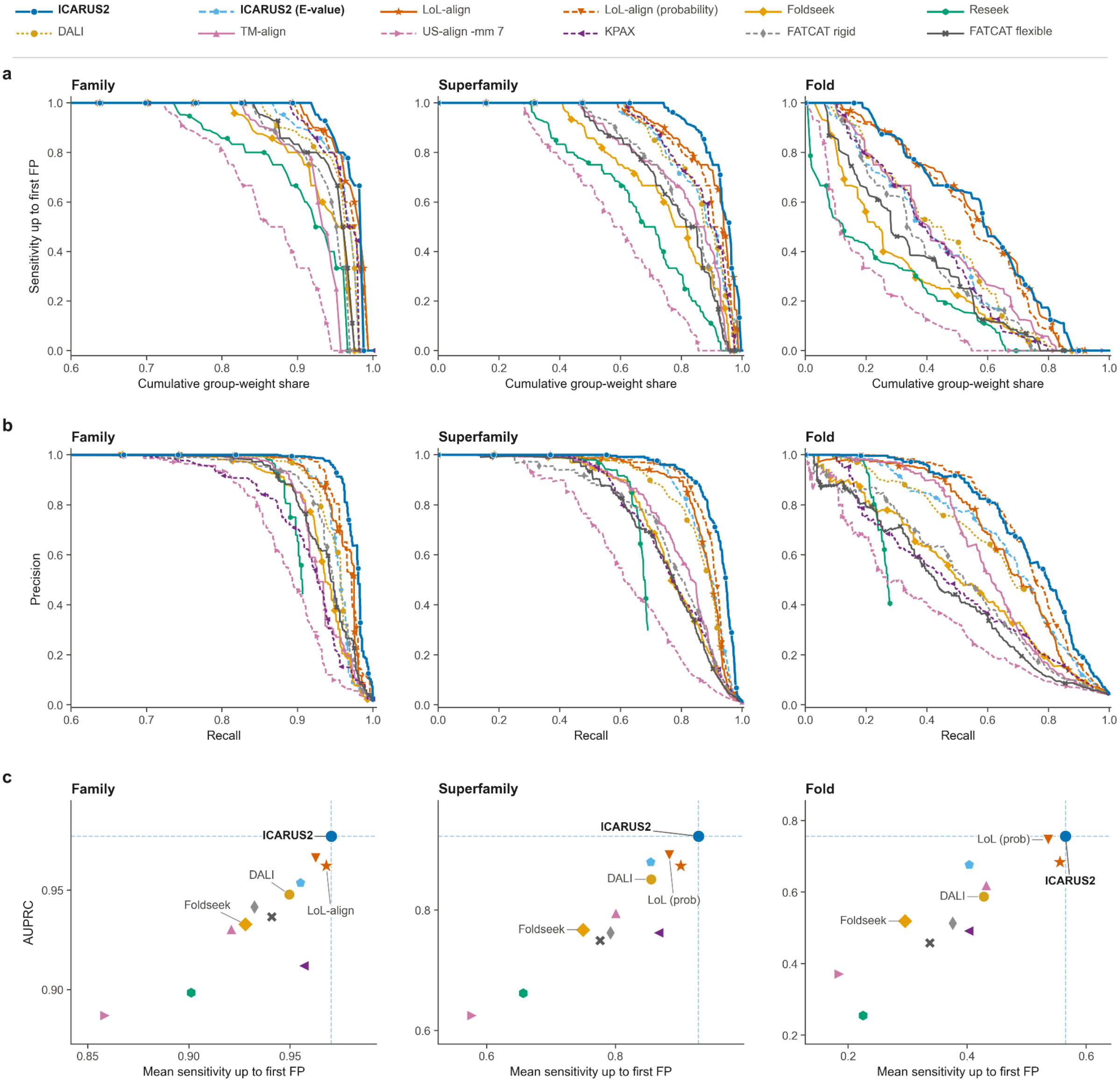

**Supplementary Fig. 6 | 250-query SCOP40 sample with each structural group weighted equally.** Evaluation of Supplementary Fig. 5 ($n$ = 197, 242 and 128 at family, superfamily and fold levels) weighted by inverse size of each group as in Supplementary Fig. 4, with two-stage group and query bootstrap CIs. Family axes start at 0.60, panels **a** (sensitivity against cumulative share of group weight) and **b** (group-weighted precision-recall) follow Supplementary Fig. 5, and **c** shows stacked per-level plots of AUPRC against mean sensitivity with crosshairs on pairwise ICARUS2 (all methods compared strictly pairwise-versus-pairwise; `KPAX flexible` omitted for scale; Supplementary Table 4). Pairwise ICARUS2 reaches 0.970, 0.929 and 0.565 versus 0.968, 0.902 and 0.556 for LoL-align; it exceeds LoL-align at the superfamily level (+2.7 pp, statistically significant) with no statistically significant difference at family and fold levels.

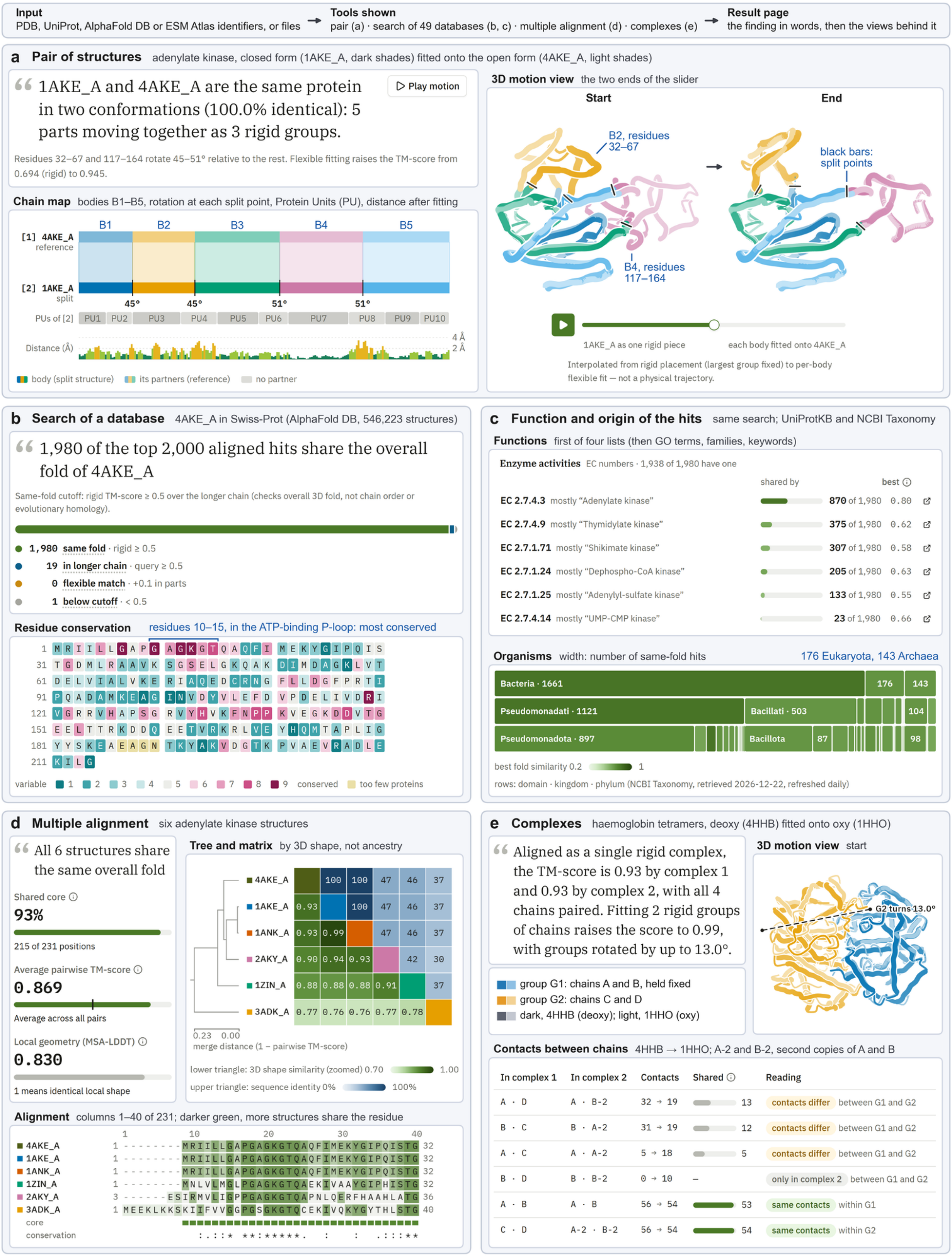

| | shared by | best |
|---|---|---|
| **EC 2.7.4.3** mostly “Adenylate kinase” | **870** of 1,980 | 0.80 |
| **EC 2.7.4.9** mostly “Thymidylate kinase” | **375** of 1,980 | 0.62 |
| **EC 2.7.1.71** mostly “Shikimate kinase” | **307** of 1,980 | 0.58 |
| **EC 2.7.1.24** mostly “Dephospho-CoA kinase” | **205** of 1,980 | 0.63 |
| **EC 2.7.1.25** mostly “Adenylyl-sulfate kinase” | **133** of 1,980 | 0.55 |
| **EC 2.7.4.14** mostly “UMP-CMP kinase” | **23** of 1,980 | 0.66 |

| | | | | | | |
|---|---|---|---|---|---|---|
| 4AKE_A | | 100 | 100 | 47 | 46 | 37 |
| 1AKE_A | 0.93 | | 100 | 47 | 46 | 37 |
| 1ANK_A | 0.93 | 0.99 | | 47 | 46 | 37 |
| 2AKY_A | 0.90 | 0.94 | 0.93 | | 42 | 30 |
| 1ZIN_A | 0.88 | 0.88 | 0.88 | 0.91 | | 37 |
| 3ADK_A | 0.77 | 0.76 | 0.76 | 0.77 | 0.78 | |

| In complex 1 | In complex 2 | Contacts | Shared | Reading |
|---|---|---|---|---|
| A · D | A · B-2 | 32 → 19 | 13 | **contacts differ** between G1 and G2 |
| B · C | B · A-2 | 31 → 19 | 12 | **contacts differ** between G1 and G2 |
| A · C | A · A-2 | 5 → 18 | 5 | **contacts differ** between G1 and G2 |
| B · D | B · B-2 | 0 → 10 | – | only in complex 2 between G1 and G2 |
| A · B | A · B | 56 → 54 | 53 | **same contacts** within G1 |
| C · D | A-2 · B-2 | 56 → 54 | 54 | **same contacts** within G2 |

**Supplementary Fig. 7 | The ICARUS2 web server.** Parts of result pages of the public server (https://dsimb.inserm.fr/ICARUS2, version 2.21.0). Headings, blue notes and the colour key of **e** were added. **a**, Flexible alignment of closed (1AKE_A) and open (4AKE_A) *Escherichia coli* adenylate kinase. The motion view goes from 1AKE_A placed as one rigid piece on its largest rigid group (start) to each body fitted separately (end). Distances between paired Cα atoms: dark green, ≤1 Å; light green, ≤2 Å; orange, ≤4 Å. **b**, Search with the server’s default settings (sensitive mode, hits ranked by family tree). Of 6,124 structures aligned, the first 2,000 are listed. Conservation is graded by Shannon entropy over the 1,980 same-fold proteins. **c**, Annotations of these proteins; ‘best’ and the green shades give the highest rigid TM-score in each group. **d**, TM-scores are measured after every structure is fitted onto the consensus model, so `4AKE_A` and `1AKE_A` score 0.93 here and 0.945 when fitted directly in **a**. Shared core, positions where at least half of the structures lie within 5 Å. **e**, Contacts, Cα atoms of two chains within 8 Å; ‘same contacts’, at least 70% shared.

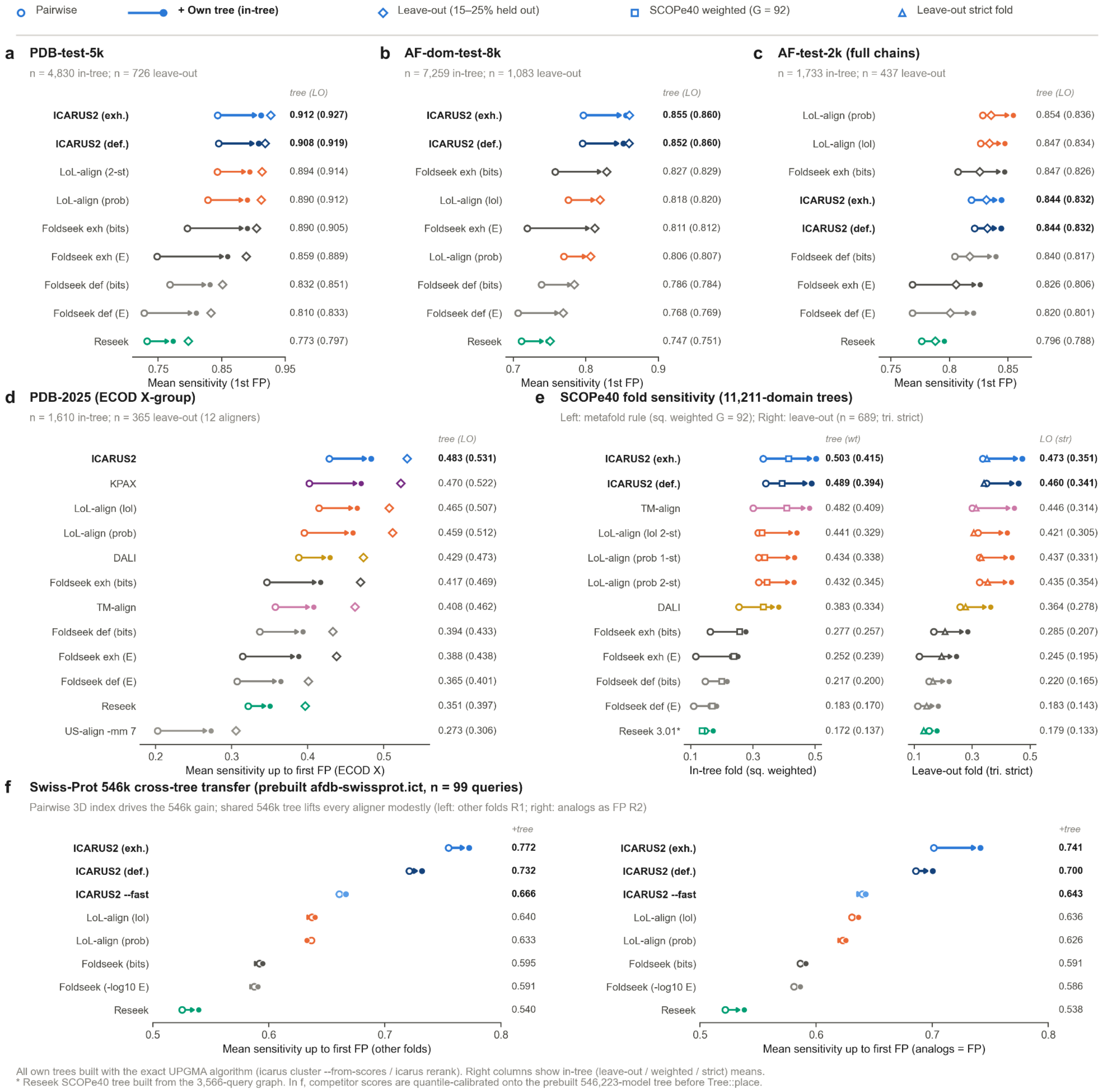

**Supplementary Fig. 8 | Symmetric evaluation of general UPGMA family-tree reranking across all six search benchmarks.** Every structural aligner is compared strictly pairwise-versus-pairwise (open circles) and with its own hierarchical UPGMA tree built from its own all-versus-all score matrix via `icarus cluster --from-scores` and rescored via `icarus rerank` (filled circles and arrows for in-tree searches; open diamonds for canonical leave-out queries held out from tree construction and placed using pairwise scores alone; full tables and paired tests in Supplementary Tables 4, 5 and Paired_Pvalues_FDR). Right-hand numeric columns show in-tree means followed by auxiliary means in parentheses as labelled above each sub-panel. **a**, Independent unseen-fold experimental domains (PDB-test-5k; $n$ = 4,830 in-tree; $n$ = 726 leave-out, 15% held out). Own-tree reranking lifts every aligner (+4.1 to +11.1 pp in-tree;

global BH $q \leq 4.0 \times 10^{-89}$); exhaustive ICARUS2 reaches 0.912 (0.927 leave-out) versus 0.894 (0.914) for LoL-align (+1.8 pp in-tree, $P = 4.4 \times 10^{-39}$, fold-group cluster $P = 0.0007$; +1.4 pp leave-out, cluster $P = 0.014$) and 0.890 (0.905) for exhaustive Foldseek bit score (query $P = 1.8 \times 10^{-63}$, cluster $P = 0.237$). **b**, Independent unseen-fold AlphaFold domains (AF-dom-test-8k; $n = 7{,}259$ in-tree; $n = 1{,}083$ leave-out, 15% held out). Exhaustive ICARUS2 + own tree reaches 0.855 (0.860 leave-out), significantly exceeding every competitor + own tree across both queries and fold-group clusters (+2.8 to +10.8 pp in-tree, +3.1 to +10.9 pp leave-out; all cluster $P \leq 0.003$). **c**, Independent full-length AlphaFold chains (AF-test-2k; $n = 1{,}733$ in-tree; $n = 437$ leave-out, 25% held out). Every aligner gains from its own tree (+1.9 to +5.8 pp in-tree); LoL-align (logit probability) + own tree reaches 0.854 in-tree versus 0.844 for ICARUS2 + own tree (−1.0 pp, query $P = 0.00018$, fold-group cluster $P = 0.215$, tie across fold groups), while LoL-align (lolscore, 0.847) and exhaustive Foldseek (bit score, 0.847) tie ICARUS2 at both levels ($P \geq 0.135$); under leave-out, all four top methods tie statistically (0.826–0.836; $P \geq 0.106$, cluster $P \geq 0.497$). **d**, Post-2025 PDB domains under the ECOD X-group rule (PDB-2025; $n = 1{,}610$ in-tree; $n = 365$ leave-out, 20% held out; 12 aligner configurations including mirrored US-align `-mm 7`). ICARUS2 + own tree reaches 0.483 (0.531 leave-out), exceeding LoL-align (0.459–0.465; +1.9 to +2.4 pp in-tree, cluster $P \leq 0.023$), DALI, Foldseek, TM-align, Reseek and US-align `-mm 7` across queries and X-groups, and exceeding KPAX (0.470 / 0.522) per query in-tree ($P = 0.0040$; cluster $P = 0.137$; leave-out tie $P = 0.418$). **e**, Full SCOPe40 fold sensitivity across 11,211-domain UPGMA trees (*Reseek 3.01 tree built from its 3,566-query score graph). Left: in-tree fold sensitivity ($n = 3{,}566$) under consensus metafolds with equal-group weighted fold means overlaid (open squares, $G = 92$ fold groups; parentheses). Right: canonical 20% leave-out fold sensitivity ($n = 689$) under consensus metafolds with strict per-fold means overlaid (open triangles; parentheses). Exhaustive ICARUS2 + own tree reaches 0.503 unweighted (0.415 group-weighted; 0.473 leave-out metafold, 0.351 leave-out strict), exceeding LoL-align (+6.2 to +7.2 pp unweighted, +7.0 to +8.6 pp weighted, $P \leq 0.0018$), DALI, Foldseek and Reseek, whereas TM-align + own tree (0.482 unweighted, 0.409 weighted) trails ICARUS2 per query (+2.2 pp, $P = 3.9 \times 10^{-15}$) but ties ICARUS2 at the fold-group cluster ($P = 0.198$) and equal-group weighted fold levels ($P = 0.725$; leave-out $P = 0.648$), and two-stage LoL-align (probability) ties ICARUS2 on leave-out strict folds (0.354 versus 0.351, $P = 0.367$). **f**, Cross-tree transfer on the 546,223-model AFDB v6 Swiss-Prot database ($n = 99$ queries; left, other-folds rule R1; right, look-alikes = FP rule R2). Competitor pairwise scores are quantile-calibrated onto the prebuilt `afdb-swissprot.ict` tree before rescoring; the shared tree gives modest lifts across aligners (up to +4.0 pp for exhaustive ICARUS2 and +0.5 to +1.6 pp for competitors under R2), confirming that the 546k margin is driven primarily by the pairwise 3D index (ICARUS2 default + tree 0.732 R1 / 0.700 R2 and exhaustive 0.772 / 0.741 versus 0.640 / 0.636 for LoL-align, 0.595 / 0.591 for Foldseek bit score and 0.540 / 0.538 for Reseek; +6.4 to +19.2 pp, cluster $P \leq 0.019$).

#### Supplementary Tables

Single-page tables appear inline below (Supplementary Tables 6, 8 and 12) or within their corresponding notes (Supplementary Tables 9-11 in Supplementary Notes 2, 4 and 7). Multi-page tables exceeding one A4 page (Supplementary Tables 1-5 and 7) are provided in full as dedicated worksheets in the accompanying Excel workbook (`Supplementary_Tables.xlsx`), together with a companion `Paired_Pvalues_FDR` worksheet reporting exact two-sided paired Wilcoxon signed-rank, permutation, fold-cluster and McNemar *P*-values plus Benjamini-Hochberg FDR *q*-values and Holm-Bonferroni adjusted *P*-values across all 1,762 paired benchmark comparisons. Titles and legends appear below in numerical order.

**Supplementary Table 1 | Aligning two structures: reference residue pairs recovered (%) by every program.** Mean over the independent unit of each set and 95% bootstrap interval; own pairs: the program’s own residue alignment, for programs whose output is an alignment. Held-out sets first, then the standard sets on which the per-body penalty weight of ICARUS2 was selected. On classical ordered HOMSTRAD (held out; 135 families, one unpermuted domain pair each; Fig. 2a), mean 3D-superposition recoveries [95% interval] are 91.32% [89.75, 92.86] for ICARUS2, 91.01% [88.80, 92.87] for FATCAT flexible, 90.91% [89.35, 92.36] for KPAX flexible, 90.47% [88.67, 92.19] for LoL-align, 90.45% [88.70, 92.19] for US-align -mm 7 (own pairs 90.14%), 90.35% [88.55, 92.10] for Foldseek (TM-align mode), 90.18% [88.35, 91.95] for KPAX, 90.16% [88.29, 91.96] for TM-align and US-align, 90.00% [88.07, 91.84] for Foldseek (3Di+AA), 89.96% [88.04, 91.82] for TM-align -cp (own pairs 89.69%), 89.64% [86.78, 92.06] for FATCAT rigid, 87.81% [84.45, 91.01] for DALI (own pairs 88.14%) and 86.45% [82.93, 89.50] for Reseek (own pairs 86.20%). Provided in full in `Supplementary_Tables.xlsx` (worksheet `Supp_Table_1`).

**Supplementary Table 2 | Analogous repeat proteins (RepeatsDB topology shared, SCOPe superfamilies different).** Repeat units superposed in order (%) and TM-score (×100); ICARUS2 minus the program, paired over pairs, with a 95% interval resampling structures within topologies. Provided in full in `Supplementary_Tables.xlsx` (worksheet `Supp_Table_2`).

**Supplementary Table 3 | Pairwise alignment of five exceptionally large single-chain experimental protein pairs (1,498 to 4,534 resolved Cα residues) across 13 methods on one dedicated physical CPU core.** All structures were converted from RCSB mmCIF to clean single-chain standard PDB files (chain A, canonical amino acids, zero UNK residues, fewer than 37,000 heavy atoms). Every method ran single-threaded (taskset, /usr/bin/time -v, 600-s per-pair process-group timeout; KPAX v5.1.3, FATCAT 2.0 (C++, rigid -r and default flexible modes), DaliLite.v5 with relative --dat ./DAT paths, and all other binaries as in Supplementary Table 12). Unified TM-score, residue pairs within 5 Å, and core RMSD were evaluated identically on each program's superposed coordinates via icarus score --len min(L_q, L_t). For flexible KPAX, raw TM-scores marked with an asterisk reflect partitioning giant chains into 15 to 78 short segments. Provided in full in `Supplementary_Tables.xlsx` (worksheet `Supp_Table_3`).

**Supplementary Table 4 | Remote homology search on the reused benchmarks and full symmetric UPGMA family-tree evaluation.** Main sub-tables compare all programs strictly pairwise-versus-pairwise: mean sensitivity up to the first false positive with its 95% interval (queries; groups, then queries, when weighted), area under the precision-recall curve, and the share of all relatives found at 0.1, 1 and 10 false positives per query where measured. The metafold rule counts the 4- to 8-bladed β-propellers (SCOP folds b.66-b.70) as one metafold identically for every program (Supplementary Note 1); standard per-fold SCOP boundaries do not use the metafold map and count any match outside the query's exact SCOP fold as a false positive. On the SCOP40 sample, the row ICARUS2 (every pair of the database) comes from a two-pass search of every pair of the database, whereas the row ICARUS2 aligned each listed pair in one full pass. Every stacked sub-table carries its explicit parent benchmark, false-positive rule and weighting header; additional control blocks appended at the bottom of `Supp_Table_4` (Controls 1-3) report (1) strictly disjoint AlphaFold test subsets (`AF-test-2k` and `AF-dom-test-8k`), (2) Swiss-Prot 546,223 candidate retention, candidate-cap sensitivity and native 32-thread runtime comparison (LoL-align, reduced 2,000-candidate cap check, Foldseek, Reseek and ICARUS2), and (3) full six-benchmark symmetric UPGMA family-tree reranking (`Pairwise` versus `+ Own Tree`, both in-tree and canonical external leave-out, plus Swiss-Prot cross-tree transfer via `afdb-swissprot.ict`). Provided in full in `Supplementary_Tables.xlsx` (worksheet `Supp_Table_4`, with full paired *P*- and FDR *q*-values in `Paired_Pvalues_FDR`).

**Supplementary Table 5 | Independent test datasets and the whole of Swiss-Prot.** Main per-dataset tables compare all methods strictly pairwise-versus-pairwise on equal footing. Main measure: mean sensitivity up to the first false positive (a false positive is placed in another superfamily by at least two classifications; for Swiss-Prot, another fold), with its 95% interval over queries. Alternative definition: any pair the labels call related counts as a relative and a false positive is another fold by one classification (for Swiss-Prot: same-fold analogs count as false positives). PR area: area under the precision-recall curve, each query weighted equally. Found: share of all relatives ranked above one score threshold set, over all queries, at 0.1, 1 and 10 false positives per query. Below each dataset, paired-difference blocks report (i) strictly pairwise comparisons (ICARUS2 and ICARUS2 (default level) minus each pairwise competitor), (ii) within-method UPGMA family-tree lifts (Method + own tree minus Method pairwise), and (iii) strictly symmetric tree-versus-tree comparisons (ICARUS2 + own tree minus Competitor + own tree; cross-tree transfer via `afdb-swissprot.ict` on Swiss-Prot), with 95% intervals resampling queries and whole fold groups. All rows use ICARUS2, with LoL-align realigning candidates of Foldseek `-s 9.5 -e inf --max-seqs 4000` on Swiss-Prot and `--max-seqs 2000` on AF-dom-test-8k and AF-test-2k, and Foldseek masking pLDDT < 70 with its own option. On Swiss-Prot, ICARUS2 `--fast` statistically matches LoL-align (+2.4 pp; 95% CI −1.6 to +6.2 pp across queries and −2.6 to +6.5 pp across fold groups; Wilcoxon $P = 0.27$) at 6.3-fold lower CPU cost. All paired-differences blocks carry explicit dataset headers; full exact paired *P*- and FDR *q*-values appear in worksheet `Paired_Pvalues_FDR`. Provided in full in `Supplementary_Tables.xlsx` (worksheet `Supp_Table_5`).

**Supplementary Table 6 | Ratio of observed to expected false positives at nominal E-value and P-value thresholds.** A ratio of 1 matches expectation; values above 1 indicate optimistic E-values and values below 1 indicate conservative ones. 95% bootstrap intervals over queries appear in brackets; all rows report ICARUS2. Top: database searches. On SCOP40 (1,000 queries of Fig. 4a, roughly half of whose domains contributed unrelated pairs to the null model; Supplementary Note 4), ICARUS2 ran two-pass --exhaustive (1,877 false positives at E ≤ 1 and 12,647 at E ≤ 10); re-aligning all 46,882 light-pass wrong-fold pairs with E ≤ 200 in single-pass mode gave nearly identical ratios of 1.90 [1.36, 2.55] at E ≤ 1 (1,881 hits) and 1.28 [1.04, 1.54] at E ≤ 10 (12,691 hits), agreeing within 0.004. On the same 1,000 SCOP40 queries, Reseek (-sensitive -stats fold, E = pvalue × 11,211; 12 queries shorter than 32 residues skipped by Reseek’s default minimum length) gave ratios of 0.53 [0.36, 0.74] at E ≤ 1 (526 false positives) and 0.45 [0.37, 0.54] at E ≤ 10 (4,460 false positives). On AlphaFold models (--exhaustive, 200 queries against 99,204 targets; --single-pass gives identical ratios at E ≤ 1, 0.1 and 0.01 and 0.50 at E ≤ 10), the overall ratio at E ≤ 1 (0.88) pools two distinct halves: 1.66 across the 99 Swiss-Prot benchmark queries (79 observed against 47.7 expected) and 0.12 across the other 101 queries, with two short chains (AF-P59087, 37 residues; AF-B0S1L9, 54 residues) generating 68 of 85 false positives. Bottom: held-out single-pass pairwise validation sets (weighted observed-to-expected ratios across nominal P-value thresholds for both rigid and connected null models).

#### Database searches

| set | E ≤ | ICARUS2 | Foldseek | Reseek |
| --- | --- | --- | --- | --- |
| PDB entries released from 2025 | 1 | 1.39 [1.17, 1.64] | 13.17 | 0.56 |
| PDB entries released from 2025 | 10 | 0.70 [0.64, 0.76] | 13.77 | 0.25 |
| AlphaFold models (ICARUS2: every pair) | 0.01 | 1.04 [0.00, 3.13] | 61.29 | 0.00 |

| | | | | |
|---|---|---|---|---|
| AlphaFold models (ICARUS2: every pair) | 0.1 | 0.73 [0.00, 2.08] | 53.81 | 0.00 |
| AlphaFold models (ICARUS2: every pair) | 1 | 0.88 [0.10, 2.14] | 36.16 | 0.00 |
| AlphaFold models (ICARUS2: every pair) | 10 | 0.49 [0.09, 1.16] | 18.39 | 0.003 |
| SCOP40 | 1 | 1.89 [1.36, 2.55] | 81.0 | 0.53 [0.36, 0.74] |
| SCOP40 | 10 | 1.28 [1.04, 1.53] | 60.0 | 0.45 [0.37, 0.54] |

##### Held-out single-pass pairwise validation sets (ICARUS2, weighted O/E)

| Validation set (unrelated pairs) | Score | $P \le 10^{-2}$ | $P \le 10^{-3}$ | $P \le 10^{-4}$ | $P \le 10^{-5}$ |
|---|---|---|---|---|---|
| T1: unseen PDB folds (1,499,973) | rigid | 0.523 | 0.271 | 0.317 | 0.742 |
| T1: unseen PDB folds (1,499,973) | connected | 1.089 | 1.037 | 0.776 | 0.330 |
| T2: post-2025 PDB proteins (434,147) | rigid | 0.474 | 0.293 | 0.350 | 1.511 |
| T2: post-2025 PDB proteins (434,147) | connected | 0.869 | 0.779 | 0.658 | 0.812 |
| T3: AlphaFold models (999,948) | rigid | 0.561 | 0.313 | 0.463 | 0.507 |
| T3: AlphaFold models (999,948) | connected | 1.108 | 1.149 | 0.949 | 0.652 |

**Supplementary Table 7 | Multiple alignment.** Sum-of-pairs score (SP, %) and MSA-LDDT (×100) with 95% bootstrap intervals over families (a family on which a program fails scores zero); capability sets: share of the reference pairs involving the rearranged member that are recovered (%). Provided in full in `Supplementary_Tables.xlsx` (worksheet `Supp_Table_7`).

**Supplementary Table 8 | Benchmark datasets and their role in method development.** Roles for competing methods are reported as documented in their respective publications.

| Benchmark set | What it evaluates | Role in development / parameters tuned |
|---|---|---|
| PDB-test-5k, AF-dom-test-8k, AF-test-2k | Remote homology search (independent test datasets) | Held out: excluded from all parameter fitting and model selection (including database family trees, whose constants were set on development data only, and leave-out tree evaluations with queries excluded). For default indexed search only: 478 of 2,000 AF-test-2k chains and parent models of 1,805 of 8,000 AF-dom-test-8k domains (1,315 models) appeared in the 100,000-model unlabelled pool used to size candidate budgets and neighbour-expansion lender ordering (--lender-*) (plus 6 domains from 5 tuning-query proteins; no structural labels used; strictly disjoint subsets of 1,522 chains and 6,189 domains confirm unchanged rankings and margins in Supplementary Table 4, Control 1) |
| Full Swiss-Prot (546,223 models, 99 queries) | Proteome-scale homology search | Development queries: evaluated against the 99,204 annotated models; candidate budgets and neighbour-expansion lender ordering (--lender-*) were chosen on separate development data (100,000 Swiss-Prot models outside the AlphaFold search benchmark; see the independent test datasets row) |

| | | |
|---|---|---|
| Ordered HOMSTRAD, BAliBASE reference 8, 39 conformations, HOMSTRAD-cp (constructed in-house), CP-seq | Pairwise alignment: classical ordered domains, swapped domain orders, conformational changes, circular permutations | Held out (no parameters tuned) |
| Giant single-chain proteins (5 experimental PDB pairs, 1,498-4,534 resolved Cα residues) | Pairwise alignment accuracy, domain flexibility, 1-core runtime and peak memory on giant single-chain proteins | Held out (curated for this study; no parameters tuned; evaluated identically across all 13 methods) |
| RepeatsDB analogs (1,189 pairs) | Pairwise alignment: analogous repeat proteins | Held out (curated for this study; no parameters tuned; evaluated identically across all methods) |
| Test halves of HOMSTRAD, MALIDUP and MALISAM; SISYPHUS | Multiple structural alignment | Held out from consensus-mode development; large-family settings (>32 structures) were tuned on development data and expanded HOMSTRAD sets, and the pairwise per-body chance penalty was calibrated on overlapping pairwise sets (Supplementary Note 9) |
| RIPC, SISYPHUS, MALIDUP, MALISAM and their non-sequential (MALIDUP-ns, MALISAM-ns from Minami et al.) and hinge-bent (constructed in-house) variants | Pairwise alignment | Used to select the per-body chance penalty and 3-Å body-merging threshold of ICARUS2 |
| SCOP40 and SCOPe40 (11,211 domains) | Remote homology search | ICARUS2: quantile regression for the per-body chance penalty and part of the E-value null population (about half of SCOP40 domains; the sequence-fallback model was fitted exclusively on the SCOPe40-free 19,574-domain pool); LoL-align: homology network and thresholds; Foldseek: 3Di alphabet training; Reseek: significance calibration; metafold rule: SCOP folds b.66-b.70 (4- to 8-bladed β-propellers) counted as one metafold identically for every program |
| Post-2025 PDB entries (1,877 ECOD domains) | Remote homology search | No parameters fitted; used to select among candidate homology-probability models |
| AlphaFold candidate reranking (200 queries, 99,204 models) | Remote homology search | No parameters fitted; first 100 queries used to select the partner radius, query partner count, chain-direction classes, offset bin width, two-block voting structure, inverse-document-frequency weighting and 2.5% posting cap of the constellation index |
| Training pool of 19,574 PDB domains (disjoint from SCOPe40 at 40% sequence identity) | Probability of homology | Used to fit and cross-validate the strict, twilight and sequence-fallback homology models (five fold-disjoint splits) |
| Development Swiss-Prot subsets (up to 446,620 models, disjoint from the AlphaFold search benchmark; not from | Constellation index and default-level search | Used to select candidate budgets and expansion parameters on development data only |

| |
|---|
| AF-dom-test-8k or AF-test-2k, see the independent test datasets row) |

**Supplementary Tables 9-11 | Constants of the pairwise engine, fitted parameters of the four bounded log-barrier null models, and symmetric true leave-out evaluation of the database family tree across ICARUS2 and competing aligners.** Presented inline in Supplementary Note 2 (Supplementary Table 9), Supplementary Note 4 (Supplementary Table 10) and Supplementary Note 7 (Supplementary Table 11).

**Supplementary Table 12 | Evaluated programs, versions and command-line options.** Each method ranks database searches by its recommended score.

| Program | Version | Command / mode | Search ranking metric |
|---|---|---|---|
| ICARUS2 | 2.21.0 | icarus createdb (--min-plddt 70 on AlphaFold models), index, prefilter, align, pairs, search (--fast: index only; default: index + 2 lending rounds; sensitive: default + family tree; --exhaustive: unfiltered two-pass all-pairs reference), msa (default consensus mode; --method star), cluster (UPGMA family tree from .icdb or --from-scores TSV), rerank (UPGMA tree reranking of any aligner’s hit TSV) | Homology log-odds; ICARUS2 (sensitive): column tree; E-value also reported |
| LoL-align | Foldseek commit 463739e | foldseek lolalign (--alignment-type 3), realigning candidates of foldseek search -s 9.5 -e inf --max-seqs 4000 on Swiss-Prot and --max-seqs 2000 on AF-dom-test-8k and AF-test-2k (--mask-bfactor-threshold 70 on AlphaFold models) | LoL-score; calibrated probability also evaluated |
| Foldseek | commit 463739e | Default 3Di+AA (-s 9.5 -e 10 --max-seqs 2000; --mask-bfactor-threshold 70 on AlphaFold models); TM-align mode (--alignment-type 1); exhaustive (--exhaustive-search) | E-value |
| Reseek | 3.01 | -search -sensitive -stats fold | P-value |
| DALI | DaliLite v5 | pairwise | Z-score |
| TM-align | 20220412 | default; -cp | TM-score (normalized by the longer chain; by query length on AlphaFold search) |
| US-align | 20260920 | default rigid; -mm 7 (flexible); -mm 4 (multiple) | TM-score (as TM-align) |
| KPAX | 5.1.3 (executable `kpax5.1.3.x64`) | default rigid; -flex | G-score |
| FATCAT 2.0 | 2.0 (C++, GodzikLab/FATCAT-dist commit ef787fe)[39] | FATCAT -p1 <target> -p2 <query> -q (default flexible; -t added when writing superposed PDB coordinates); -r for rigid mode. On the 300-query post-2025 PDB subset, 48 cryo-EM domains with coordinates ≥1,000 Å were rigidly translated to the | P-value |

| | | | |
|---|---|---|---|
| | | coordinate origin (an exact Euclidean isometry) to avoid whitespace-delimited sscanf field fusion in unmodified Prot.C | |
| FoldMason | commit dd3c235 | easy-msa; pre-clustered; refined (--refine-iters 1000) | - |
| mTM-align | 20220104 | default | - |

### Supplementary References

1. Ghouzam, Y., Postic, G., de Brevern, A. G. & Gelly, J.-C. Improving protein fold recognition with hybrid profiles combining sequence and structure evolution. *Bioinformatics* **31**, 3782-3789 (2015).

2. Zhang, Y. & Skolnick, J. Scoring function for automated assessment of protein structure template quality. *Proteins* **57**, 702-710 (2004).

3. Zhang, Y. & Skolnick, J. TM-align: a protein structure alignment algorithm based on the TM-score. *Nucleic Acids Res.* **33**, 2302-2309 (2005).

4. Kabsch, W. & Sander, C. Dictionary of protein secondary structure: pattern recognition of hydrogen-bonded and geometrical features. *Biopolymers* **22**, 2577-2637 (1983).

5. Gelly, J.-C., de Brevern, A. G. & Hazout, S. ‘Protein Peeling’: an approach for splitting a 3D protein structure into compact fragments. *Bioinformatics* **22**, 129-133 (2006).

6. Gelly, J.-C. & de Brevern, A. G. Protein Peeling 3D: new tools for analyzing protein structures. *Bioinformatics* **27**, 132-133 (2011).

7. Levitt, M. Molecular dynamics of native protein. II. Analysis and nature of motion. *J. Mol. Biol.* **168**, 621-657 (1983).

8. Havel, T. F. The sampling properties of some distance geometry algorithms applied to unconstrained polypeptide chains: a study of 1830 independently computed conformations. *Biopolymers* **29**, 1565-1585 (1990).

9. Horn, B. K. P. Closed-form solution of absolute orientation using unit quaternions. *J. Opt. Soc. Am. A* **4**, 629-642 (1987).

10. Theobald, D. L. Rapid calculation of RMSDs using a quaternion-based characteristic polynomial. *Acta Crystallogr. A* **61**, 478-480 (2005).

11. Koenker, R. & Bassett, G. Regression quantiles. *Econometrica* **46**, 33-50 (1978).

12. Cretin, G. et al. ICARUS: flexible protein structural alignment based on Protein Units. *Bioinformatics* **39**, btad459 (2023).

13. Edgar, R. C. & Sahakyan, H. Statistical significance of protein structure alignments. *Nat. Commun.* https://doi.org/10.1038/s41467-026-79924-5 (2026).

14. Sillitoe, I. et al. CATH: increased structural coverage of functional space. *Nucleic Acids Res.* **49**, D266-D273 (2021).

15. Fox, N. K., Brenner, S. E. & Chandonia, J.-M. SCOPe: Structural Classification of Proteins - extended, integrating SCOP and ASTRAL data and classification of new structures. *Nucleic Acids Res.* **42**, D304-D309 (2014).

16. Cheng, H. et al. ECOD: an evolutionary classification of protein domains. *PLoS Comput. Biol.* **10**, e1003926 (2014).

17. Paysan-Lafosse, T. et al. InterPro in 2022. *Nucleic Acids Res.* **51**, D418-D427 (2023).

18. Steinegger, M. & Söding, J. MMseqs2 enables sensitive protein sequence searching for the analysis of massive data sets. *Nat. Biotechnol.* **35**, 1026-1028 (2017).

19. Chernozhukov, V., Fernández-Val, I. & Galichon, A. Quantile and probability curves without crossing. *Econometrica* **78**, 1093-1125 (2010).

20. Hastie, T., Tibshirani, R. & Friedman, J. *The Elements of Statistical Learning* 2nd edn (Springer, 2009).

21. He, X., Pan, X., Tan, K. M. & Zhou, W.-X. Smoothed quantile regression with large-scale inference. *J. Econom.* **232**, 367-388 (2023).

22. Pickands, J. Statistical inference using extreme order statistics. *Ann. Stat.* **3**, 119-131 (1975).

23. Wang, A. An industrial-strength audio search algorithm. In *Proc. 4th International Conference on Music Information Retrieval* 7-13 (ISMIR, 2003).

24. Nussinov, R. & Wolfson, H. J. Efficient detection of three-dimensional structural motifs in biological macromolecules by computer vision techniques. *Proc. Natl Acad. Sci. USA* **88**, 10495-10499 (1991).

25. Spärck Jones, K. A statistical interpretation of term specificity and its application in retrieval. *J. Doc.* **28**, 11-21 (1972).

26. Park, J., Teichmann, S. A., Hubbard, T. & Chothia, C. Intermediate sequences increase the detection of homology between sequences. *J. Mol. Biol.* **273**, 349-354 (1997).

27. Altschul, S. F. et al. Gapped BLAST and PSI-BLAST: a new generation of protein database search programs. *Nucleic Acids Res.* **25**, 3389-3402 (1997).

28. Nemhauser, G. L., Wolsey, L. A. & Fisher, M. L. An analysis of approximations for maximizing submodular set functions - I. *Math. Program.* **14**, 265-294 (1978).

29. Mariani, V., Biasini, M., Barbato, A. & Schwede, T. lDDT: a local superposition-free score for comparing protein structures and models using distance difference tests. *Bioinformatics* **29**, 2722-2728 (2013).

30. Gilchrist, C. L. M., Mirdita, M. & Steinegger, M. Multiple protein structure alignment at scale with FoldMason. *Science* **391**, 485-488 (2026).

31. Broder, A. Z. On the resemblance and containment of documents. In *Proc. Compression and Complexity of Sequences* 21-29 (IEEE, 1997).

32. Henikoff, S. & Henikoff, J. G. Amino acid substitution matrices from protein blocks. *Proc. Natl Acad. Sci. USA* **89**, 10915-10919 (1992).

33. Holm, L. Dali server: structural unification of protein families. *Nucleic Acids Res.* **50**, W210-W215 (2022).

34. Mizuguchi, K., Deane, C. M., Blundell, T. L. & Overington, J. P. HOMSTRAD: a database of protein structure alignments for homologous families. *Protein Sci.* **7**, 2469-2471 (1998).

35. Cheng, H., Kim, B.-H. & Grishin, N. V. MALIDUP: a database of manually constructed structure alignments for duplicated domain pairs. *Proteins* **70**, 1162-1166 (2008).

36. Cheng, H., Kim, B.-H. & Grishin, N. V. MALISAM: a database of structurally analogous motifs in proteins. *Nucleic Acids Res.* **36**, D211-D217 (2008).

37. Andreeva, A., Prlić, A., Hubbard, T. J. P. & Murzin, A. G. SISYPHUS: structural alignments for proteins with non-trivial relationships. *Nucleic Acids Res.* **35**, D253-D259 (2007).

38. Varadi, M. et al. AlphaFold Protein Structure Database in 2024: providing structure coverage for over 214 million protein sequences. *Nucleic Acids Res.* **52**, D368-D375 (2024).

39. Li, Z., Jaroszewski, L., Iyer, M., Sedova, M. & Godzik, A. FATCAT 2.0: towards a better understanding of the structural diversity of proteins. *Nucleic Acids Res.* **48**, W60-W64 (2020).
